# Tracing genetic risk loci to spatially resolved ligand–receptor hypotheses

**DOI:** 10.64898/2026.12.17.773848

**Authors:** Hao Xiong, Yuxin Lv, Xuan Wang, Li Zhong, Shuanghe Yang, Jing Yan, Zhengzheng Wu

**Author notes:** Correspondence: Jing Yan ∙ Zhengzheng Wu.

## Abstract

Translating inherited genetic risk into specific, spatially resolved hypotheses about multicellular disease mechanisms remains a central challenge. Here we present LUCENT, a statistical framework that traces genome-wide association loci to ligand–receptor interfaces in intact tissue. Retaining variant-level provenance at each endpoint, LUCENT reveals how genetic risk converges on shared signalling partners and branches across competing sender–receiver contexts. Through conditional spatial modelling, it distinguishes local expression coordination from the spatial and cellular background—including abundance, autocorrelation, tissue gradients and receiver co-expression. It further enables identical genetically anchored hypotheses to be tracked and prioritized across independent tissues. Across simulations and multi-donor benchmarks, LUCENT controls spatial false positives and improves cross-sample interface coverage over abundance-based and uncalibrated rankings. Across four human diseases on Visium and Xenium, LUCENT delineates multi-locus coronary *ITGB1* convergence, colorectal *LAMC2*–integrin boundaries linked to epithelial–mesenchymal transition, distinct macular *APOE* macrophage environments and locally robust cortical *APP* candidates. LUCENT thus opens a new multicellular perspective for interpreting genetic loci underlying human complex traits.

## Introduction

A genome-wide association study (GWAS) risk locus does not, by itself, define an intercellular mechanism. Although fine-mapping and functional genomics have prioritized thousands of trait-associated variants and candidate genes [1,2], many of these genes encode secreted ligands, cell-surface receptors or extracellular-matrix components whose functions depend on neighbouring cells in intact tissue. Translating a risk locus into a testable multicellular hypothesis therefore requires answering three coupled questions: which molecular endpoint a locus nominates, where the corresponding sender–receiver interface is organized in tissue, and whether the observed spatial coordination exceeds baseline expression and tissue architecture.

Spatial transcriptomics tools—including SpatialDM, COMMOT, LIANA+, CellChat, NicheNet, Spacia and CellNEST—characterize spatial co-expression, optimal transport, relay networks and downstream receiver programmes [3–9]. Built for transcriptome-wide communication discovery, however, they neither preserve variant-to-endpoint genetic provenance nor test individual locus-linked interfaces against conditional tissue-background references. In parallel, genetics-integration frameworks connect complex traits to tissue biology at the polygenic or domain level: scDRS and gsMap localize trait-associated cells and regions through polygenic enrichment [10,11]; EdgeMap tests whether spatial ligand–receptor gene annotations carry conditional trait heritability [12]; and Spatial2GWAS pairs trait-associated spatial domains with gene-level GWAS-guided communication profiling [13]. While complementary, these frameworks evaluate heritability across gene sets or exploratory communication profiles across domains rather than tracing specific risk variants to ordered sender–receiver interfaces and testing whether those candidates withstand explicit tissue-background controls.

Moving from a risk locus to a testable intercellular hypothesis confronts three coupled bottlenecks that neither candidate gene lists nor standard spatial rankings resolve. First, genetic mapping is inherently many-to-many: independent loci can converge on a shared receptor while a single locus can nominate co-localized ligands or branch across multiple receptor niches, requiring explicit endpoint provenance without duplicating spatial tests. Second, spatial co-localization alone cannot separate local intercellular coordination from baseline abundance, spatial autocorrelation, tissue-composition and depth gradients or receiver-side ligand co-expression—distinct sources of signal that point to different follow-up experiments. Third, even candidates that recur across independent tissues can diverge sharply once tissue background is accounted for, so genetic origin, conditional spatial attribution and cross-sample tracking must be evaluated jointly on the same ordered hypothesis.

Here we present LUCENT (Locus-traceable and Uncertainty-calibrated Cell–cell communication Evidence in Native Tissue), a statistical framework that traces inherited risk loci to competing ligand–receptor partners and ordered tissue interfaces, and clarifies the spatial evidence supporting each candidate (Fig. 1). LUCENT integrates three evidence layers on each ordered channel–interface hypothesis—variant-level endpoint provenance (G), spatial calibration against tissue-dependent references (A) and matched cross-sample tracking (C)—while keeping genetic anchoring strictly separate from the spatial null. First, it maps how risk loci converge on shared signalling partners, branch into competing intercellular hypotheses and distinguish the tissue-interface profiles of co-localized locus genes. Second, through conditional spatial modelling, it resolves genetically linked associations into locally robust within-stratum candidates, reproducible tissue transitions and receiver-co-expressed signals requiring protein-level validation. Third, it enables identical genetically anchored hypotheses to be tracked and prioritized across independent tissues. Applied across four human diseases on Visium and Xenium—and scalable to large single-cell atlases on standard CPU hardware—LUCENT links prioritized tissue boundaries to receiver programmes and clarifies which genetically implicated interfaces merit targeted follow-up.

**Figure 1:**
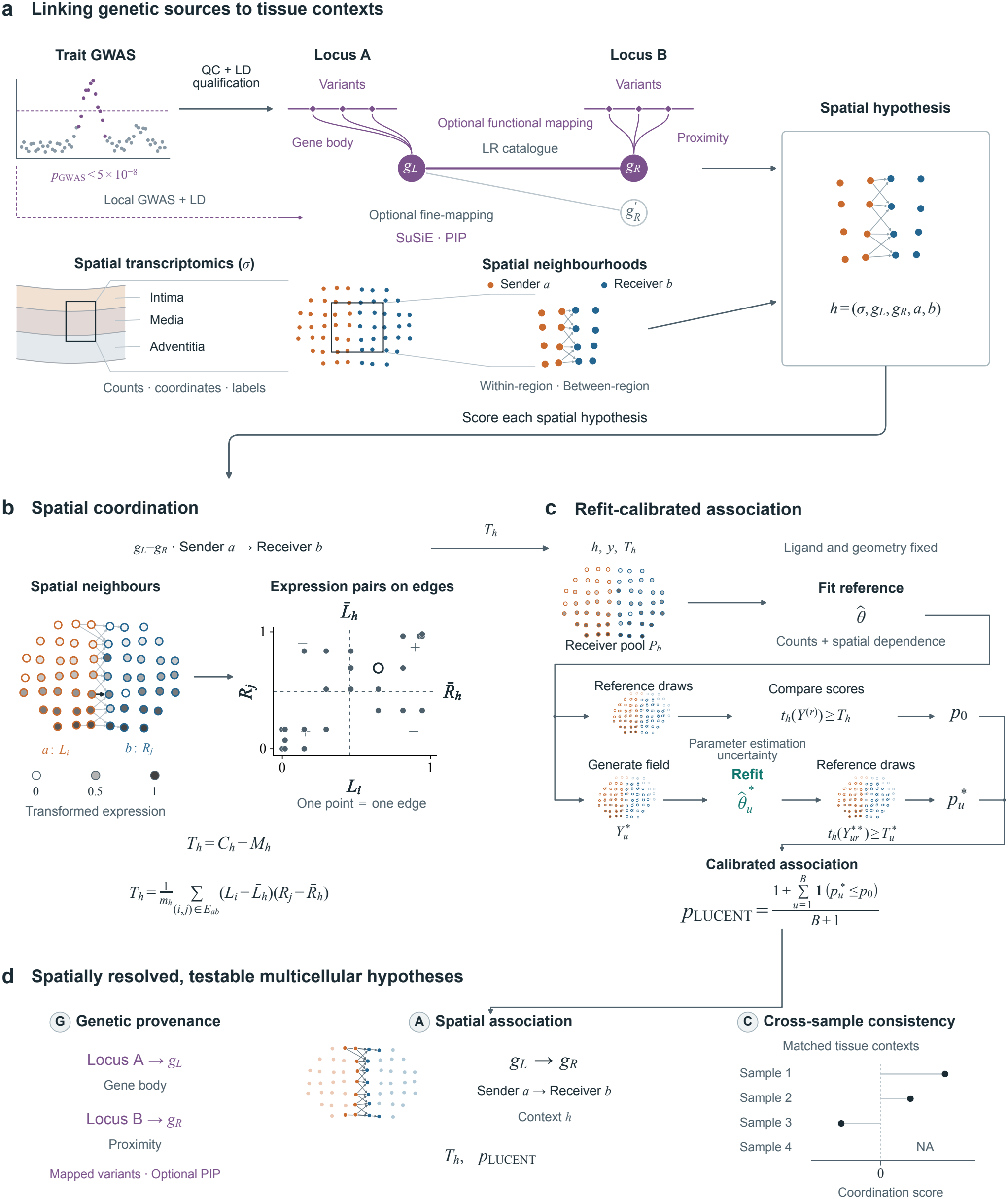
Tracing genetic risk from variants to competing intercellular hypotheses. **a**, Genome-wide significant variants (*p*_GWAS_ < 5 × 10^−8^) that pass quality control and linkage disequilibrium (LD) qualification nominate ligand (*g*_*L*_) or receptor (*g*_*R*_) genes by gene-body overlap, proximity or optional functional mapping; Sum of Single Effects (SuSiE) posterior inclusion probabilities (PIPs), when available, annotate individual variants. Each ligand–receptor pair, tissue section and ordered sender–receiver label pair (*a* → *b*) defines one spatial hypothesis *h*. **b**, The centred coordination score *T*_*h*_ = *C*_*h*_ − *M*_*h*_ subtracts the marginal-abundance term (*M*_*h*_) from the mean edge expression product (*C*_*h*_) to quantify co-variation between sender ligand (*L*_*i*_) and neighbouring receiver receptor (*R*_*j*_) expression on a zero-preserving rank scale. **c**, With the ligand field and spatial graph fixed, LUCENT fits a discrete spatial Gaussian-copula reference to receiver pool *P*_*b*_ to obtain the plug-in probability *p*_0_, and refits the reference in outer bootstrap samples to yield the calibrated *p*_LUCENT_. **d**, Each hypothesis integrates genetic provenance (G), calibrated spatial association (A) and cross-sample consistency (C). Together, this structure maps convergent and branching genetic entries onto ordered interfaces, separates local coordination from tissue background and distinguishes competing intercellular hypotheses across independent tissues.

## Results

### Overview of LUCENT

LUCENT binds each ordered channel–interface hypothesis to both its genetic entry points and its spatial null reference across tissues. It maps genome-wide significant variants passing quality control and linkage-disequilibrium (LD) qualification to ligand–receptor channels, recording the supporting loci, variants and available Sum of Single Effects (SuSiE) posteriors as genetic provenance (G; Fig. 1a). Along directed neighbour edges, it subtracts marginal abundance (*M*_*h*_) from the uncentred expression product (*C*_*h*_) to obtain the centred coordination score *T*_*h*_ (Fig. 1b and Table 1). With the ligand field fixed, nested bootstrap refitting calibrates *T*_*h*_ against a spatial Gaussian-copula receiver reference to yield the calibrated spatial association *p* value *p*_LUCENT_ (A; Fig. 1c). An interactive tissue report integrates these results with cross-sample tracking (C), letting readers trace a locus to its coordinated interfaces or a channel back to its genetic sources (Fig. 1d).

**Table 1.**
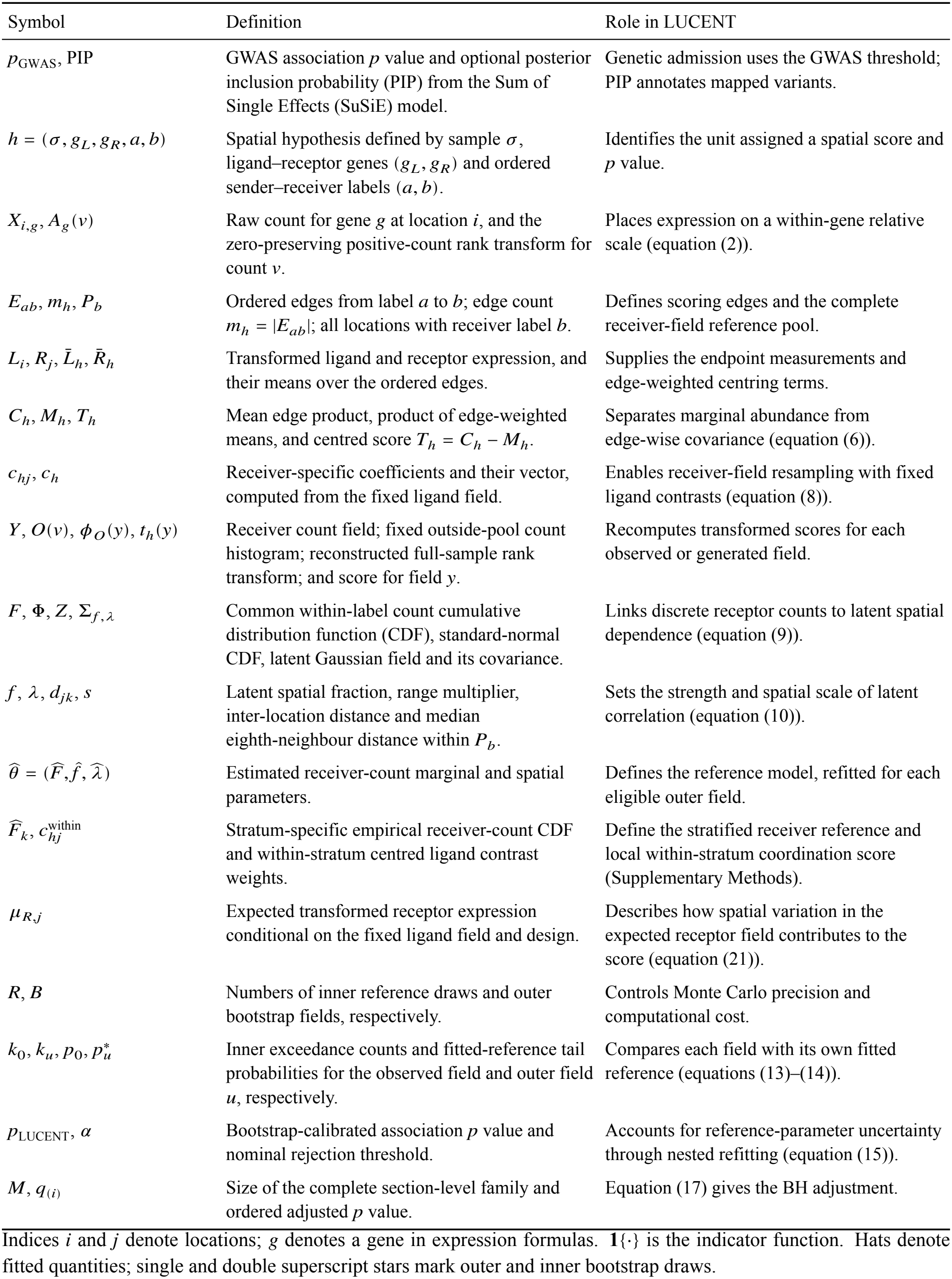
Summary of core mathematical notation.

| Symbol | Definition | Role in LUCENT |
|---|---|---|
| *p*<sub>GWAS</sub>, PIP | GWAS association *p* value and optional posterior inclusion probability (PIP) from the Sum of Single Effects (SuSiE) model. | Genetic admission uses the GWAS threshold; PIP annotates mapped variants. |
| *h* = (*σ*, *g*<sub>*L*</sub>, *g*<sub>*R*</sub>, *a*, *b*) | Spatial hypothesis defined by sample *σ*, ligand–receptor genes (*g*<sub>*L*</sub>, *g*<sub>*R*</sub>) and ordered sender–receiver labels (*a*, *b*). | Identifies the unit assigned a spatial score and *p* value. |
| *X*<sub>*i*,*g*</sub>, *A*<sub>*g*</sub>(*v*) | Raw count for gene *g* at location *i*, and the zero-preserving positive-count rank transform for count *v*. | Places expression on a within-gene relative scale (equation (2)). |
| *E*<sub>*ab*</sub>, *m*<sub>*h*</sub>, *P*<sub>*b*</sub> | Ordered edges from label *a* to *b*; edge count *m*<sub>*h*</sub> = \|*E*<sub>*ab*</sub>\|; all locations with receiver label *b*. | Defines scoring edges and the complete receiver-field reference pool. |
| *L*<sub>*i*</sub>, *R*<sub>*j*</sub>, *L̄*<sub>*h*</sub>, *R̄*<sub>*h*</sub> | Transformed ligand and receptor expression, and their means over the ordered edges. | Supplies the endpoint measurements and edge-weighted centring terms. |
| *C*<sub>*h*</sub>, *M*<sub>*h*</sub>, *T*<sub>*h*</sub> | Mean edge product, product of edge-weighted means, and centred score *T*<sub>*h*</sub> = *C*<sub>*h*</sub> − *M*<sub>*h*</sub>. | Separates marginal abundance from edge-wise covariance (equation (6)). |
| *c*<sub>*hj*</sub>, *c*<sub>*h*</sub> | Receiver-specific coefficients and their vector, computed from the fixed ligand field. | Enables receiver-field resampling with fixed ligand contrasts (equation (8)). |
| *Y*, *O*(*v*), *ϕ*<sub>*O*</sub>(*y*), *t*<sub>*h*</sub>(*y*) | Receiver count field; fixed outside-pool count histogram; reconstructed full-sample rank transform; and score for field *y*. | Recomputes transformed scores for each observed or generated field. |
| *F*, Φ, *Z*, Σ<sub>*f*,*λ*</sub> | Common within-label count cumulative distribution function (CDF), standard-normal CDF, latent Gaussian field and its covariance. | Links discrete receptor counts to latent spatial dependence (equation (9)). |
| *f*, *λ*, *d*<sub>*jk*</sub>, *s* | Latent spatial fraction, range multiplier, inter-location distance and median eighth-neighbour distance within *P*<sub>*b*</sub>. | Sets the strength and spatial scale of latent correlation (equation (10)). |
| *θ̂* = (*F̂*, *f̂*, *λ̂*) | Estimated receiver-count marginal and spatial parameters. | Defines the reference model, refitted for each eligible outer field. |
| *F̂*<sub>*k*</sub>, *c*<sub>*hj*</sub><sup>within</sup> | Stratum-specific empirical receiver-count CDF and within-stratum centred ligand contrast weights. | Define the stratified receiver reference and local within-stratum coordination score (Supplementary Methods). |
| *μ*<sub>*R*,*j*</sub> | Expected transformed receptor expression conditional on the fixed ligand field and design. | Describes how spatial variation in the expected receptor field contributes to the score (equation (21)). |
| *R*, *B* | Numbers of inner reference draws and outer bootstrap fields, respectively. | Controls Monte Carlo precision and computational cost. |
| *k*<sub>0</sub>, *k*<sub>*u*</sub>, *p*<sub>0</sub>, *p*<sub>*u*</sub><sup>\*</sup> | Inner exceedance counts and fitted-reference tail probabilities for the observed field and outer field *u*, respectively. | Compares each field with its own fitted reference (equations (13)–(14)). |
| *p*<sub>LUCENT</sub>, *α* | Bootstrap-calibrated association *p* value and nominal rejection threshold. | Accounts for reference-parameter uncertainty through nested refitting (equation (15)). |
| *M*, *q*<sub>(*i*)</sub> | Size of the complete section-level family and ordered adjusted *p* value. | Equation (17) gives the BH adjustment. |

Indices *i* and *j* denote locations; *g* denotes a gene in expression formulas. **1**{·} is the indicator function. Hats denote fitted quantities; single and double superscript stars mark outer and inner bootstrap draws.

### Conditional spatial modelling separates local coordination from autocorrelated counts and tissue gradients

Because a genetically nominated ligand–receptor pair can appear spatially coordinated through shared tissue architecture alone, we benchmarked LUCENT across simulated and empirical Visium and Xenium tissues (Fig. 2). First, on human embryonic geometries (CS23 sections E1S3 and E2S10 [14]) spanning sparse independent, ordinary and strong spatial-dependence, and heterogeneous-marginal null regimes, nested bootstrap refitting tightened ordinary-null rejection at *α* = 0.05 over a plug-in spatial reference (*p*_0_) from 7.34% to 5.94% across 64 initial worlds and from 7.50% to 5.31% across 32 confirmation worlds while preserving nominal control across all other regimes (Supplementary Fig. S1 and Supplementary Table S1). Across 10,240 extreme-tail queries (1,024 null worlds), refitted rejection tracked strict thresholds at 1.035% (*α* = 1%) and 0.488% (*α* = 0.5%; Fig. 2a), while maintaining signal-injection power comparable to plug-in calibration (27.73% versus 29.69% at *η* = 0.50; Supplementary Fig. S1d,e and Supplementary Table S2).

**Figure 2:**
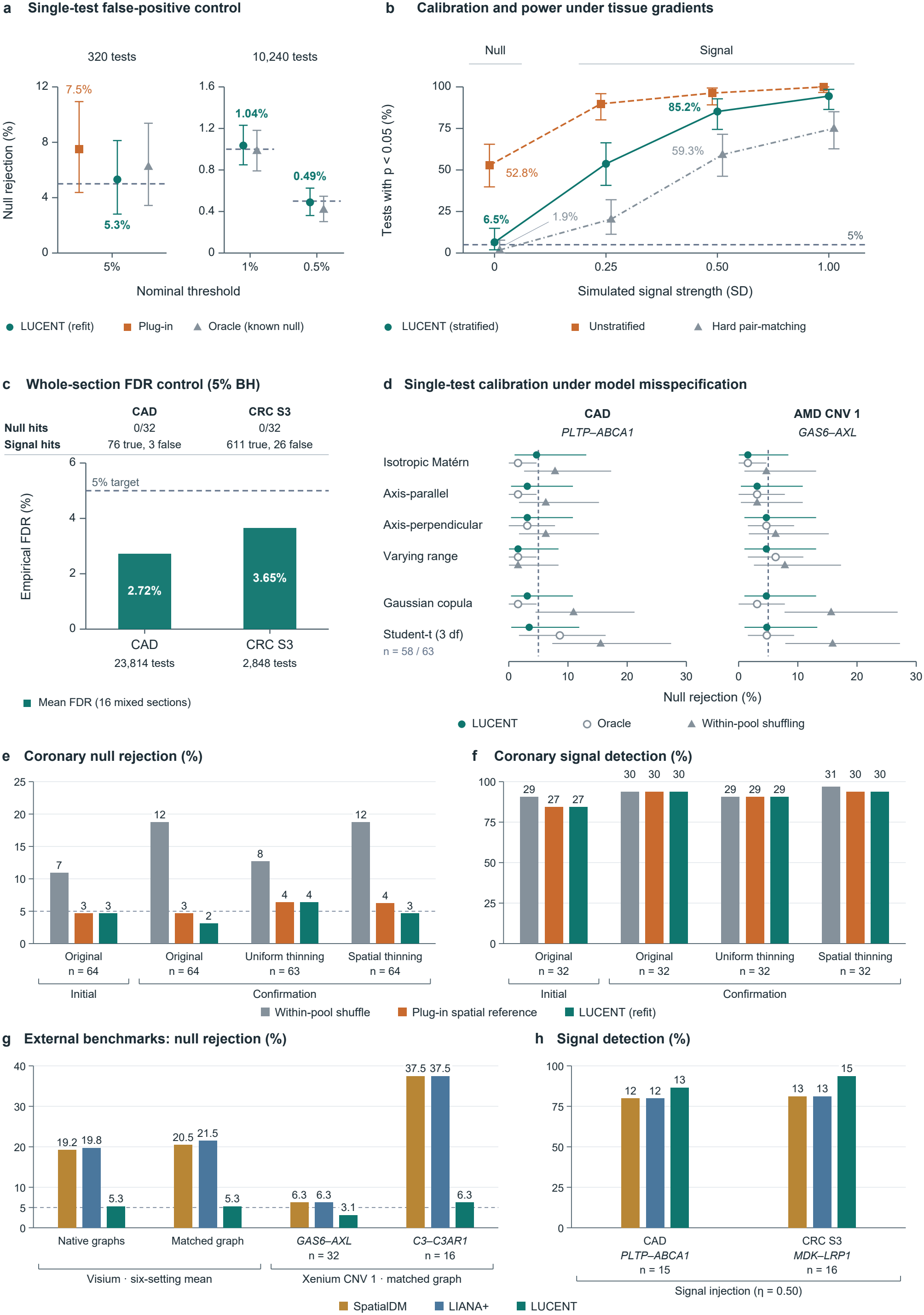
Conditional spatial references separate local coordination from tissue background. **a**, Single-test null rejection at 5% (320 tests, 32 worlds; plug-in, LUCENT and known-null oracle) and at 1% and 0.5% (10,240 tests, 1,024 worlds; LUCENT and oracle; plug-in tail counts in Supplementary Results). Error bars, world-resampling 95% intervals. **b**, Rejection at *p* < 0.05 across nine coronary interfaces with composition and depth gradients (12 fields per interface per signal strength), comparing unstratified, four-stratum full-pool LUCENT and hard pair-matching references at zero (null) and positive simulated signal strengths (s.d.). Error bars, binomial Chernoff 95% intervals. **c**, Whole-section Benjamini–Hochberg (BH) control (*q* < 0.05) on fixed-geometry coronary artery disease (CAD; 23,814 benchmark tests per section) and colorectal cancer (CRC S3; 2,848 tests per section) region-homogeneous simulations: mean false discovery proportion across 16 mixed-signal sections (zero-discovery sections scored as zero), all-null false-discovery counts (of 32) and total true/false discoveries. **d**, Null rejection at 5% for the centred score under LUCENT, within-pool shuffling and a known-generator oracle across four Poisson–lognormal Matérn settings (varying range or direction) and empirical-margin Gaussian and Student-*t*_3_ copulas (*n* = 64 worlds per setting, except Student-*t*_3_: 58 CAD *PLTP–ABCA1*, 63 AMD CNV 1 *GAS6–AXL*). Error bars, exact binomial 95% intervals (LUCENT, shuffling) or bootstrap intervals across eight reference banks (oracle). **e,f**, Null rejection at *α* = 0.05 (dashed line, **e**) and signal detection at the fixed injected dose (**f**) across initial and confirmation coronary geometries under shuffling, plug-in and nested refitting, with or without uniform or spatial count thinning (*n* = 64 per condition in **e**, except *n* = 63 uniform thinning; *n* = 32 in **f**). **g**, One-sided 5% null rejection comparing SpatialDM global permutation, LIANA+ global Moran and LUCENT across six equally weighted Visium settings (CAD, CRC S3; native or matched loopless directed *k* = 8 graphs) and Xenium CNV 1 macrophages (matched graph; *n* = 32 *GAS6–AXL, n* = 16 *C3–C3AR1*). **h**, Native-graph signal detection (*η* = 0.50, one-sided *α* = 0.05) for CAD *PLTP–ABCA1* (*n* = 15) and CRC S3 *MDK–LRP1* (*n* = 16). Bar labels show counts (**e,f,h**) or percentages (**g**); see Supplementary Fig. S1 and Supplementary Table S13. Source data are provided with this paper and in Supplementary Data 2.

Under simulated measured composition and depth gradients across nine coronary interfaces, LUCENT’s four-stratum full-pool reference held null rejection near the nominal level (7/108, 6.5% at *α* = 0.05, versus 57/108, 52.8% without stratification) while recovering 85.2% of injected signals at 0.50 latent standard deviations— well above hard pair-matching (59.3%; Fig. 2b and Supplementary Results). On the observed coronary section, the same four-stratum reference calibrated nominal hits across 492 matched background gene pairs from 13.4% (66/492) to 5.5% (27/492; Supplementary Table S8). At the whole-section scale under region-homogeneous simulations, multistage Benjamini–Hochberg (BH) adjustment (*q* < 0.05) produced zero false discoveries across 32 all-null sections per geometry on coronary artery disease (CAD) and colorectal cancer (CRC; donor S3) tissues, and recovered 76 CAD and 611 CRC S3 injected signals across 16 mixed-signal sections per geometry with mean false discovery proportions of 2.72% and 3.65% (Fig. 2c, Supplementary Fig. S1f and Supplementary Table S3).

Testing departures from the fitted spatial model on CAD Visium and age-related macular degeneration (AMD) choroidal neovascularization (CNV) donor 1 Xenium geometries across six anisotropic, spatially varying and heavy-tailed settings yielded only 1–3 rejections out of 58–64 evaluable null fields per setting (Fig. 2d). Under heavy-tailed Student-*t*_3_ copulas, LUCENT rejected 2/58 CAD and 3/63 AMD fields versus 9/58 and 10/63 for within-pool shuffling. In coronary thinning tests, refitting rejected 2/64 unthinned and 3/64 spatially thinned null fields (versus 12/64 for shuffling in both) while detecting 30/32 injected signals in each condition (Fig. 2e,f and Supplementary Table S13).

We next compared LUCENT against established spatial tests on spatially correlated receptor fields simulated without ligand coupling across three ligand–receptor pairs in CAD and CRC donor S3 Visium sections. At a one-sided 5% threshold, mean null rejection across the six settings was 5.30% for LUCENT, 19.25% for SpatialDM global permutation [3] and 19.77% for LIANA+ global Moran tests [5] on native graphs, and 5.30%, 20.49% and 21.54% on matched loopless *k* = 8 graphs (Fig. 2g).

On matched Xenium CNV donor 1 macrophage graphs, LUCENT rejected 1/32 *GAS6–AXL* and 1/16 *C3– C3AR1* null fields versus 2/32 and 6/16 for both external tests (Fig. 2g). On a weakly autocorrelated Poisson– lognormal panel (mean receptor Moran’s *I* = 0.03–0.05 in three of four settings versus 0.21–0.48 above), native-graph rejections were comparable across LUCENT, SpatialDM and LIANA+ (5, 4 and 5 of 122 joint cases), as was signal detection at *η* = 0.50 (13/15 CAD *PLTP–ABCA1* and 15/16 CRC S3 *MDK–LRP1* versus 12/15 and 13/16; Fig. 2h and Supplementary Table S13).

Holding the centred score, ligand field and interface fixed in two homogeneous-margin coronary settings, within-pool shuffling rejected 7/64 and 11/64 null fields, whereas rank-matched Moran spectral randomization (2/64 and 4/64) and nested refitting (2/64 and 3/64) performed comparably (Supplementary Results and Supplementary Table S13). Unlike homogeneous-marginal spatial surrogates, however, LUCENT’s parametric framework additionally supplies the stratified gradient, depth-conditioned and own-ligand references evaluated below.

### Endpoint-resolved genetic mapping links CAD loci to convergent and branching channels

To examine how risk loci enter intercellular pathways beyond one-to-one gene lists—spanning multi-locus convergence, single-variant receptor branching and distal regulatory links—we integrated the CAD GWAS [1] with the human coronary-artery Visium section FW106005_v2 [15]. Positionally, 54 of 196 qualified CAD loci nominated 296 ligand–receptor channels via 318 locus–channel links spanning 2,143 allele-aware variants (Fig. 3a and Supplementary Tables S4 and S5). Across nine vascular regions (23,976 ordered hypotheses), 12,108 hypotheses were evaluable and 1,124 reached nominal spatial coordination (*p*_LUCENT_ < 0.05), spanning 208 channels and 42 loci.

**Figure 3:**
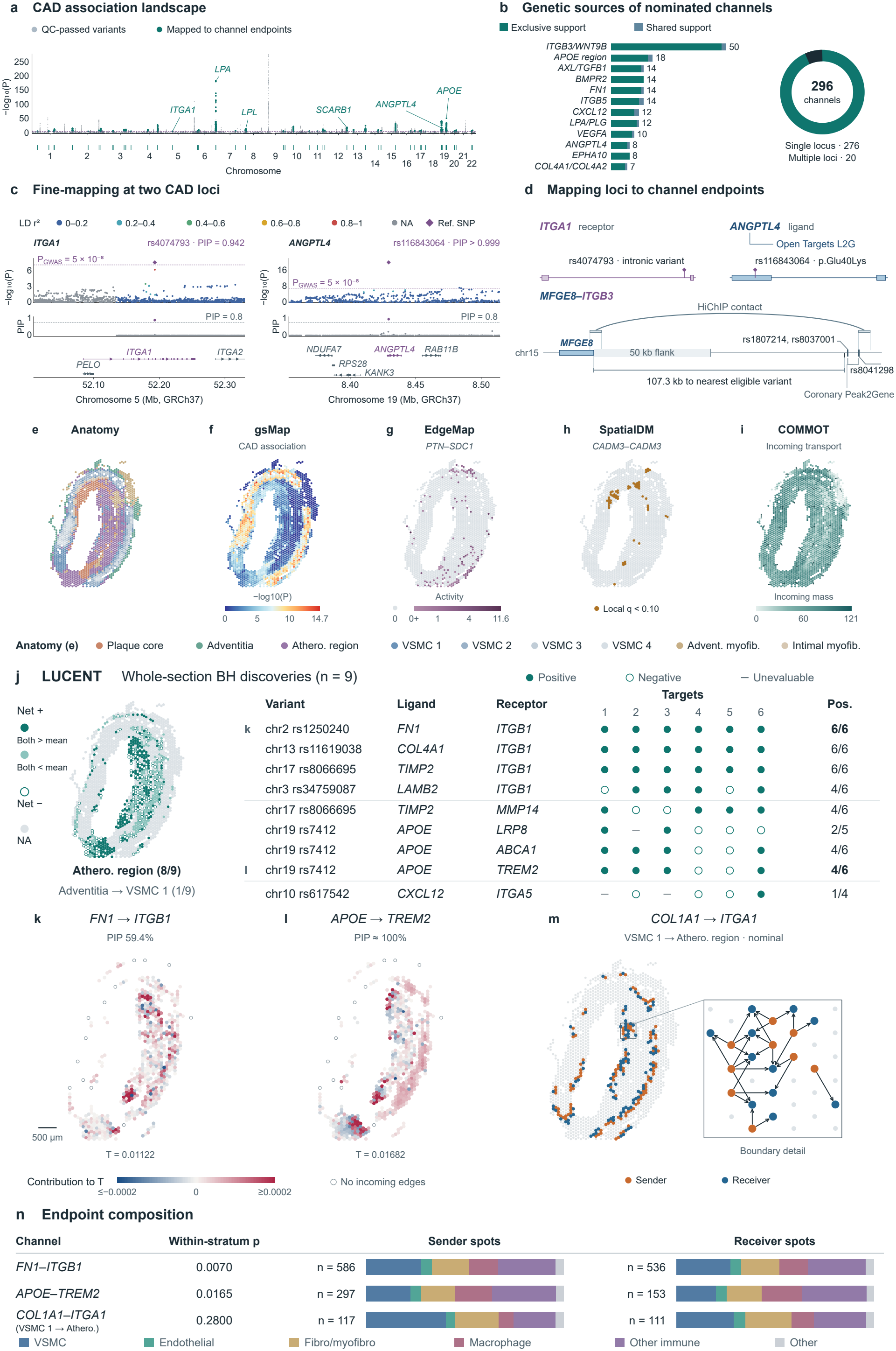
Convergent coronary risk loci resolve distinct vascular environments for shared receptors. **a**, CAD genome-wide associations highlighting 2,143 endpoint-mapped variants across 54 loci. **b**, Channel counts for the 12 leading loci (split by exclusive single-locus versus shared multi-locus support) and loci nominating each of the 296 channels. **c**, Regional association, UKB LD and SuSiE PIP at *ITGA1* and *ANGPTL4* (GRCh37); purple diamonds mark LD reference variants and grey denotes unavailable LD. **d**, Schematic summary of variant-to-gene mappings and distal functional links to *MFGE8*, with the nearest eligible variant 107.3 kb from the gene. Evidence includes expression-correlated coronary accessibility peaks and a smooth-muscle-cell HiChIP contact connecting the rs8041298 bin to the promoter (*q* = 0.00979; Supplementary Tables S4 and S5). **e**, Anatomical annotations of the coronary Visium section (1,746 spots); “Athero. region” abbreviates “VMSC - Atherosclerosis” [sic]. **f–i**, Native comparator outputs on the same section: gsMap CAD association (**f**), top EdgeMap annotation (*PTN–SDC1*, 1,049 tested; piecewise colour scale, **g**), top SpatialDM pair (*CADM3–CADM3*, 54 spots at local *q* < 0.10 among 1,207 tested, **h**) and COMMOT incoming transport across 496 pairs in 86 pathways, including self-transport (**i**). **j**, Receiver contributions within BH-supported interfaces. Nine of 23,976 CAD hypotheses passed whole-section BH (*q* = 0.02664, all at the ultra-deep *p* = 10^−5^ floor, five with mapped-variant PIP ≥ 0.5). For each receiver spot, we summed signed contributions to *T*_*h*_ over all eligible incoming edges and BH-supported channels within each interface. For positive sums, dark teal indicates a larger contribution from edges with both endpoints above their respective edge-weighted means and light teal indicates a larger contribution from edges with both below. Open circles denote negative sums and grey marks spots without eligible incoming edges. BH significance applies only to channel–interface hypotheses. The table shows coordination direction across six targets, grouping four *ITGB1* channels, four other within-region channels and one cross-region channel. Tags **k,l** identify the maps below. **k–m**, Receiver-spot contributions to *T*_*h*_ within the Athero. region for *FN1–ITGB1* (rs1250240, PIP 59.4%, **k**) and *APOE–TREM2* (rs7412, PIP ≈ 100%, **l**), and the exploratory VSMC 1-to-Athero. *COL1A1–ITGA1* boundary (rs4074793, PIP 94.2%, nominal *p* = 0.0030, **m**). Scale bar, 500 µm (**k**, shared across spatial maps). **n**, Within-stratum *p* values and mean sender/receiver cell2location compositions for **k–m** (3,139, 774 and 219 co-detected edges; Supplementary Tables S7, S8 and S10–S12, including composition in S11d and marker detection in S11e). Source data are provided with this paper.

Of the 296 channels, 276 traced to a single locus and 20 received convergent support from multiple loci (Fig. 3b). Leave-one-locus-out checks confirmed that genetic support was not dominated by a single region: removing the *APOE* locus still retained genetic links for 280 of 296 channels and 1,034 of 1,124 nominal hypotheses (92.0%), with *APOE–SCARB1* and *APOE–LDLR* remaining anchored through their receptor loci *SCARB1* and *LDLR*, respectively (Supplementary Table S4).

SuSiE-RSS fine-mapping using UK Biobank (UKB) LD [16,17] identified 19 directly mapped variants with posterior inclusion probability (PIP) ≥ 0.8 across nine CAD loci linked to nominal spatial associations, annotating 53 channels and 332 nominal associations (20 variants across ten loci and 62 channels across all nominated candidates; Supplementary Fig. S2 and Supplementary Table S4). These included the intronic *ITGA1* variant rs4074793, shared by two collagen channels, and the coding *ANGPTL4* variant rs116843064 (p.Glu40Lys), shared by *CLDN5* and *CDH5* branches (Supplementary Fig. S3), consistent with Open Targets prioritization [18] (Fig. 3c,d).

Functional annotations supported 27 existing locus–endpoint assignments (138 of 296 CAD channels) and expanded the set to 306 channels, including four nominated via distal endpoints beyond 50 kb (Supplementary Table S5). For example, while positional mapping anchored *MFGE8–ITGB3* to a chromosome 17 *ITGB3* locus, three variants 108.6–113.4 kb from *MFGE8* on chromosome 15 overlapped two coronary chromatin-accessibility peaks correlated with *MFGE8* expression (*r* = 0.775 and 0.711) [19], placing a second CAD locus on the ligand side (Fig. 3d). Supplementary Table S6 records the corresponding CRC, AMD and Alzheimer disease (AD) locus–endpoint mappings and functional evidence.

### Convergent CAD risk loci resolve distinct vascular environments and spatial regimes

On the coronary source section, gsMap, EdgeMap, SpatialDM and COMMOT provided complementary polygenic or transcriptome-wide views without anchoring individual risk variants to ordered sender–receiver interfaces (Fig. 3e–i). Across the 23,976 ordered tests on the same section, LUCENT identified nine whole-section BH discoveries (*q* < 0.05): eight within the atherosclerosis-associated vascular smooth muscle cell (VSMC) region (hereafter Athero. region) and one crossing from adventitial *CXCL12* to *ITGA5* in VSMC 1, with positive receiver contributions arising from both jointly above-mean and jointly below-mean edges (Fig. 3j and Supplementary Table S7). All nine retained nominal depth-conditioned support (*p* = 0.0005–0.0015), and eight retained four-stratum full-pool support (Supplementary Table S8).

Within the Athero. region, four independent CAD loci mapped to the *ITGB1* extracellular-matrix ligands *FN1, COL4A1, TIMP2* and *LAMB2*, while rs7412 in *APOE* (PIP ≈ 1) nominated three receptor branches in the same compartment (Fig. 3j). Even across the same 3,403 directed adjacencies, *FN1–ITGB1* (mapped via rs1250240, PIP = 0.594) and *APOE–TREM2* exhibited distinct local spatial footprints (Spearman *ρ* = 0.080 across 584 receiver spots; Fig. 3k,l). Across the six atherosclerotic target sections, *FN1–ITGB1* maintained positive coordination in all six (four at nominal *p* < 0.05) and *APOE–TREM2* remained directionally positive in four (Fig. 3j and Supplementary Table S9).

Two genetically distinct channels converging on *ITGB1* diverged in spatial attribution despite identical whole-section discovery significance (*p* = 10^−5^, BH *q* = 0.0266) and positive coordination across all six target sections. *FN1–ITGB1* and *TIMP2–ITGB1* shared the same 3,403 Athero.-region edges, with *FN1–ITGB1* recurring nominally in four targets compared with two for *TIMP2–ITGB1*. After conditioning on receiver-spot ligand expression in the source section, however, *FN1–ITGB1* weakened (*p* = 0.0070 to 0.1515, retaining 30.5% of its within-stratum score), whereas *TIMP2–ITGB1* slightly increased its within-stratum score (104.4% of baseline, *p* = 0.0005; *APOE–TREM2* likewise retained 60.0%, *p* = 0.0175; Supplementary Tables S10 and S14). These results favour *FN1–ITGB1* for tracking regional plaque organization and *TIMP2–ITGB1* for investigating residual coordination within comparable tissue strata.

Beyond whole-section BH discoveries, LUCENT prioritized reproducible cross-boundary interfaces. Receptor-side *ITGA1* rs4074793 (PIP = 0.942) anchored *COL1A1–ITGA1* from VSMC 1 into the Athero. region (source *p* = 0.0030), scoring positively in all six target sections across 219 co-detected edges (117 sender and 111 receiver spots, with heterodimeric partner *ITGB1* co-detected in 107 receivers [20]; Fig. 3m and Supplementary Table S11e). Composition-and-depth stratification separated this smooth-muscle-to-plaque boundary transition (*T* = 0.01433) from within-stratum variation (*T* = 0.00147, *p* = 0.2800; Fig. 3n and Supplementary Table S10). Receiver compositions also differed across the three footprints, including higher macrophage enrichment in *APOE–TREM2* than *FN1–ITGB1* (20.3% versus 14.5%; Fig. 3n and Supplementary Tables S10–S12).

### Genes at a shared CRC risk locus show distinct spatial associations at tumour boundaries

Integrating European CRC GWAS summary statistics with pathologically annotated Visium sections (Fig. 4a) [21,22] nominated 178 channels and 918 and 1,063 nominal associations across discovery donors S3 and S5 (Supplementary Table S9). At the 1q25.3 locus led by rs8179460, positional rules mapped both *LAMC1* (six channels, with ABC and Micro-C annotations in Supplementary Table S6) and laminin-332 subunit *LAMC2* (four channels, including *LAMC2–ITGA6* and *LAMC2–ITGB4*; Fig. 4b) [23]. Across 2,848 donor S3 hypotheses, whole-section BH yielded 375 common-marginal and 164 four-stratum discoveries (118 shared, 46 stratification-unique; 273/375, 72.8%, of common-marginal discoveries retaining nominal stratified support), showing that background modelling reshapes rather than merely prunes candidates.

**Figure 4:**
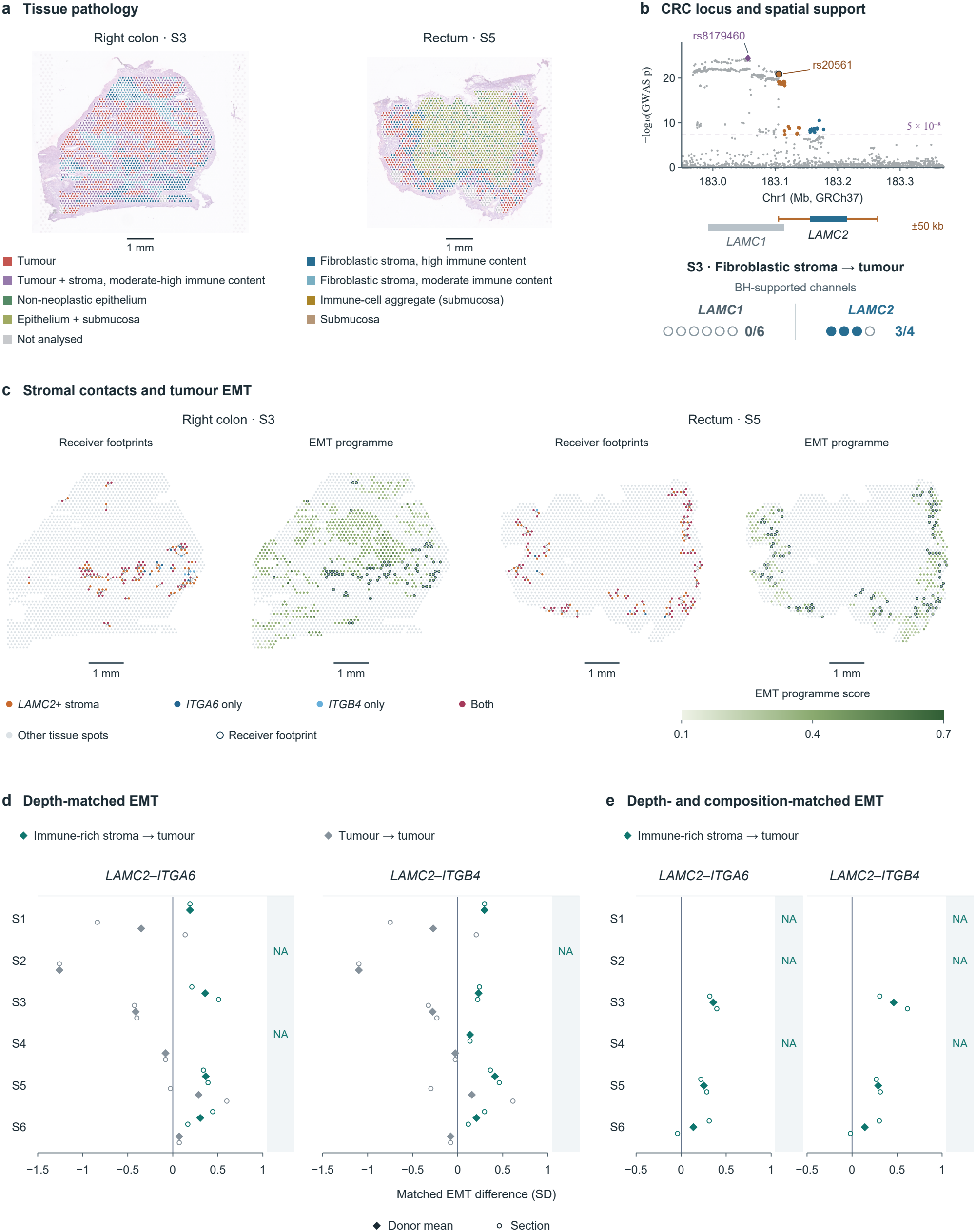
Risk-linked laminin channels connect stromal–tumour boundaries to receiver programmes. **a**, Haematoxylin and eosin staining and pathology annotations for the colorectal cancer (CRC) Visium discovery sections from donors S3 (right colon) and S5 (rectum); “fibroblastic stroma, high immune content” defines the immune-rich stroma compartment in **d,e. b**, Regional GWAS associations at 1q25.3 (GRCh37). Purple marks the lead variant rs8179460. Blue and brown mark *LAMC2* gene-body and proximity variants, respectively. Each dot represents one *LAMC1* or *LAMC2* channel, filled if at least one fibroblastic-stroma-to-tumour interface in S3 passed whole-section deep BH adjustment (*q* < 0.05). **c**, Stromal *LAMC2* contacts, integrin-positive tumour receiver footprints and Hallmark epithelial–mesenchymal transition (EMT) programme scores computed after excluding channel endpoints in donors S3 and S5. Rings mark receiver spots and lines connect co-detected neighbours. Scale bars, 1 mm (**a,c**). **d**, Mean EMT score in footprint receivers minus the mean in depth-matched, receptor-positive tumour spots without *LAMC2*-positive contact, expressed in receiver-region standard deviations across six donors (S1–S6). Blue marks immune-rich fibroblastic stroma-to-tumour interfaces and grey marks homotypic tumour-to-tumour interfaces. **e**, Immune-rich fibroblastic stroma-to-tumour comparisons after additional matching on cell2location composition. In **d,e**, open circles mark section estimates, diamonds mark donor means weighting evaluable sections equally, and NA indicates fewer than ten matched spot pairs. These are descriptive comparisons (Supplementary Table S9).

In donor S3, spatial calibration separated these co-localized ligands at the fibroblastic-stroma-to-tumour boundary: none of the six *LAMC1* channels passed whole-section deep BH across stromal-to-tumour interfaces (falling instead in homotypic or mixed tumour compartments), whereas three *LAMC2* channels passed— *LAMC2–ITGB4* (*p* = 0.00251, *q* = 0.0216; deep stratified *p* = 0.02045) and *LAMC2–ITGA3* (*q* = 0.0156) at the immune-rich boundary, and *LAMC2–ITGA6* at the medium-immune boundary (*q* = 0.0045; immune-rich *p* = 0.0050). At the matched S5 immune-rich boundary, *LAMC2–ITGB4* and *LAMC2–ITGA6* remained positive (*p* = 0.0630 and 0.2195; Supplementary Tables S7 and S9 and Supplementary Results).

Following the 50 nominal source contexts for these two channels across six tumour-bearing donors, we compared integrin-positive tumour spots contacting *LAMC2*-positive stromal neighbours against depth-matched, receptor-positive tumour spots with stromal adjacency but no ligand-positive contact (Fig. 4c). Contacting tumour spots exhibited higher mean Hallmark epithelial–mesenchymal transition (EMT) scores (excluding channel endpoints) [24] in every evaluable donor—four of four for *LAMC2–ITGA6* and five of five for *LAMC2–ITGB4*, including independent donors beyond S3 and S5 (Fig. 4d). These positive donor-level shifts persisted across all three evaluable donors (donors S3, S5 and S6) after additional cell-composition matching (Fig. 4e and Supplementary Table S9), whereas homotypic tumour-to-tumour interfaces showed no consistent elevation (2/6 donors for *LAMC2–ITGA6* and 1/6 for *LAMC2–ITGB4*; Fig. 4d).

### Calibrated interface prioritization reduces abundance bias and improves cross-sample target coverage

Evaluating a nominated channel across cohorts requires identifying which tissue interfaces merit tracking in independent samples. Because the uncentred product combines coordination with marginal abundance (*C*_*h*_ = *M*_*h*_ + *T*_*h*_), we first evaluated how abundance affected tissue-context rankings. Across five sections spanning four diseases, 78.6–97.5% of channels with both correlations defined showed a weaker absolute Spearman correlation with marginal abundance under calibrated ranking than under product scoring. Median absolute correlations remained lower after adjustment for edge-count tertiles (Fig. 5a). Where the top three changed, newly selected contexts had lower mean abundance percentiles (34.5–64.0 across sections) than those they displaced (79.7–94.8, Fig. 5b and Supplementary Data 1).

**Figure 5:**
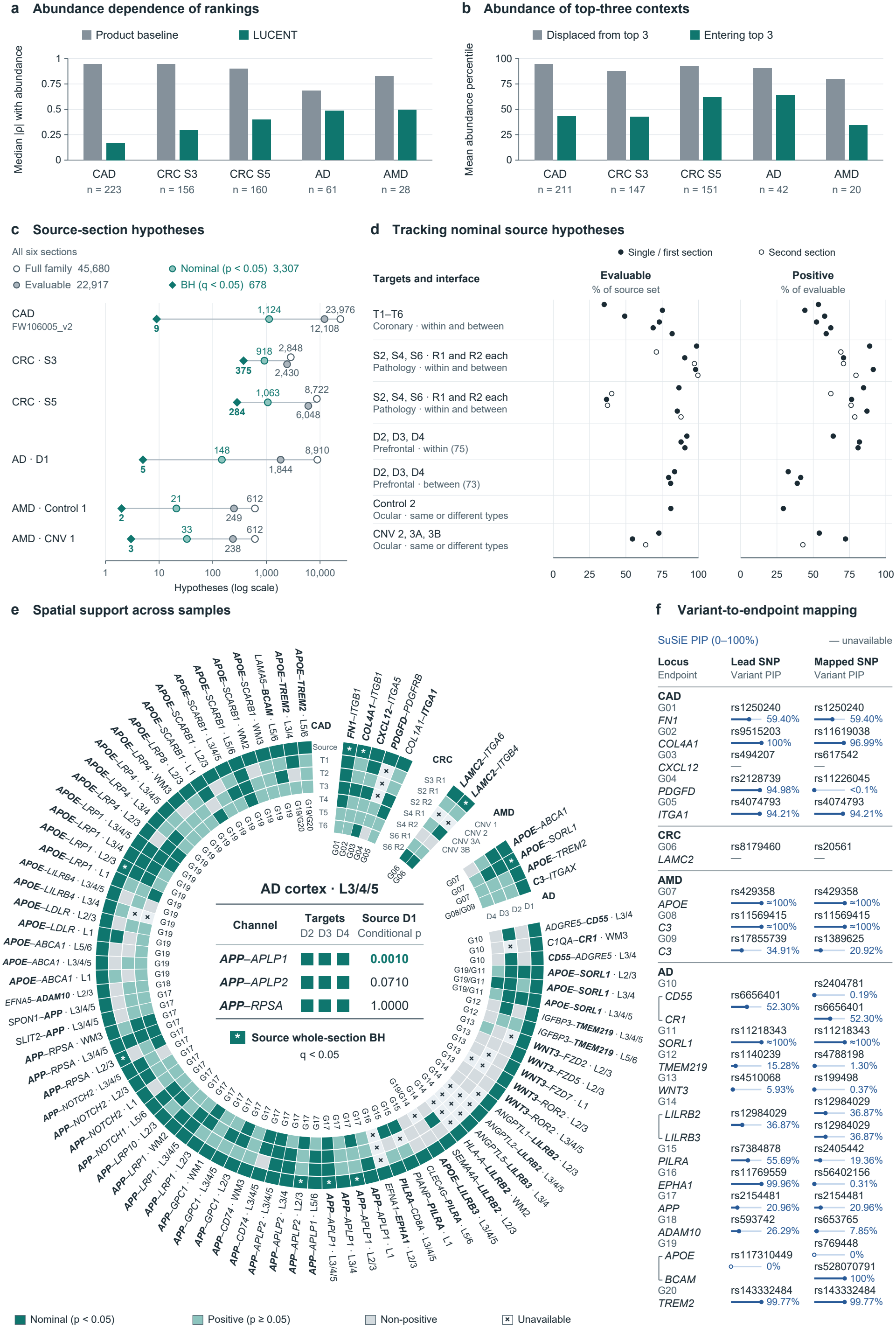
Calibrated ranking reduces abundance dependence and tracks locus-linked hypotheses across donors. **a**, Median absolute within-channel Spearman correlation between tissue-context ranking and marginal abundance across five source sections (CAD FW106005_v2, CRC S3, CRC S5, AD D1 and AMD CNV donor 1). **b**, Mean abundance percentiles of contexts displaced from or entering the top three when calibrated ranking replaces product scoring. Numbers below bars give eligible channels (**a**) or channels with top-three changes (**b**). **c**, Hypothesis counts (logarithmic axis) across six source sections: 45,680 registered hypotheses yielded 22,917 evaluable tests, 3,307 nominal associations (*p* < 0.05) and 678 common-marginal whole-section BH discoveries (*q* < 0.05, Supplementary Table S7). **d**, Target-section tracking of nominal source hypotheses, showing evaluable coverage (% of nominal source set) and directional consistency (% of evaluable contexts with positive target scores). Dots follow the listed target order top to bottom; open dots denote second sections (for example, R2 and CNV 3B). **e**, Sector-level tracking of fixed ligand–receptor pairs and ordered interfaces from source (outer ring) through target sections (inner rings) for five CAD, two CRC and four AMD examples plus all 75 nominal within-region AD hypotheses (86 sectors total). Dark teal, positive score with one-sided *p* < 0.05; light teal, positive score with *p* ≥ 0.05; grey, non-positive score; cross, unevaluable; white asterisk, source whole-section BH discovery (*q* < 0.05; five in AD including layer 2/3 *APOE–LRP1*); bold italic, genetically mapped endpoint. The inset highlights the matched same-ligand, same-layer cortical *APP* subset among the five AD hypotheses with nominal support in all three target donors (D2–D4, teal squares; alongside *APOE–LRP1* in layers 3/4/5 and *APOE–SCARB1* in layers 5/6). Conditional *p* values (teal boldface, *p* < 0.05) are for cortical layers 3/4/5 in the source donor (D1) after stratification by tissue composition, sequencing depth and receiver-spot *APP* expression (Supplementary Tables S10 and S15). **f**, G codes map sectors to 20 loci and 23 locus–endpoint combinations, listing the locus lead SNP and lowest-*p* mapped SNP per endpoint alongside variant-specific UKB SuSiE-RSS PIPs in blue (distinct credible sets at one locus, such as G02 *COL4A1*, can each reach high PIP; open dot, PIP displayed as zero; dash, unavailable or non-converged). In AD, *APP* rs2154481 carries 20.96% PIP within a 95% credible set, whereas *APOE* rs769448 (G19, 0%) provides a positional endpoint anchor. Source data are provided with this paper and in Supplementary Data 1.

We asked whether ranking by spatial *p* value improved target coverage beyond centring alone. For each of 234 CAD channels, we selected three interfaces from the same source candidates. Across six target sections, ranking by LUCENT spatial *p* value increased the fraction of evaluable nominations from 32.90% with centred covariance to 48.93% and the fraction yielding a positive target score from 15.50% to 25.34%. Both readouts were higher in all six sections; the corresponding fractions for expression-product ranking were 29.77% and 15.03% (Supplementary Fig. S4a,b, Supplementary Table S14 and Supplementary Data 1).

For *COL1A1–ITGA1*, the VSMC 1-to-atherosclerosis interface ranked 44th by expression product, seventh by centred covariance and first by spatial *p* value (Fig. 3m). Only spatial *p* value ranking selected this interface within the top three, and it scored positively in all six target sections. Across all three nominations and six targets, product, covariance and spatial *p* value rankings yielded 3, 4 and 9 positive scores out of 18 opportunities, respectively (Supplementary Tables S9 and S14).

Calibrated ranking recovered more cross-boundary associations under a fixed nomination budget, whereas edge count and detection favoured readily measurable within-region interfaces. Across three competing slots, LUCENT averaged 2.38 cross-boundary nominal target hits (*p*_target_ < 0.05) per 100 nominations, beating edge count and detection (0.21) in all six targets and expression product (1.60) in five of six (Supplementary Table S14k,l). Despite allocating fewer boundary slots than product ranking (67.0% versus 79.1%), LUCENT kept more evaluable (41.8% versus 25.0%), reaching 8.49% nominal support among evaluable boundary nominations versus 8.12% and 5.96%. Conversely, edge count and detection placed 88.9% of nominations and 98.0% (446/455) of nominal hits within regions, maximizing pooled coverage (65.86%), positive yield (39.36%) and total nominal hits (10.80 versus 5.45 per 100 nominations; Supplementary Table S14).

Among the 24 of 234 CAD channels shared with SpatialDM’s singleton catalogue, LUCENT showed higher pooled target coverage and positive-score yield at both *K* = 3 (40.56% and 17.93% versus 32.41% and 15.74%) and *K* = 5 (40.43% and 17.65% versus 32.36% and 15.14%), exceeding SpatialDM in positive yield on three of six target sections at *K* = 3 (Supplementary Fig. S4e,f and Supplementary Table S14).

### Equally reproducible genetic candidates diverge under conditional spatial attribution

We tracked all 3,307 nominal source hypotheses across four traits for directional consistency in matched targets (Fig. 5c,d) and calibrated target *p* values in a focused subset (Fig. 5e). Across three AD target donors [25,26], 63.8–81.8% of evaluable within-region hypotheses stayed positive versus 32.8–41.4% between regions, with 118 positive in all four donors (60 from *APP*; pairwise within-region concordance stayed positive excluding *APP, ρ* = 0.106–0.325; Supplementary Fig. S5 and Supplementary Table S15). Source donor D1 yielded 75 nominal within-region and 73 between-region hypotheses; five passed ultra-deep BH (*q* = 0.0356: four *APP* hypotheses and layer 2/3 *APOE–LRP1, p* = 10^−5^, nominal in two targets; Supplementary Table S7 and Supplementary Data 3). Among the 75 within-region hypotheses, 20 recurred nominally in ≥ 2 targets and five in all three: three layer 3/4/5 *APP* channels—anchored via rs2154481 (UKB PIP = 20.96% in a 23-variant 95% credible set; Open Targets score 0.778; astrocyte eQTL *P* = 2.8 × 10^−8^; Supplementary Table S6)—plus layer 3/4/5 *APOE–LRP1* and layer 5/6 *APOE–SCARB1* (Fig. 5e,f and Supplementary Table S15).

Among the five uniformly recurrent AD channels, the three cortical layer 3/4/5 *APP* channels provided a matched same-ligand, same-layer benchmark for conditional spatial attribution, in which only *APP–APLP1* retained nominal local coordination support after accounting for tissue background and receiver-side *APP* expression. In D1, *APP–RPSA* had the largest overall coordination score (*T* = 0.01218), ahead of *APP–APLP1* (0.01102) and *APP–APLP2* (0.01078). Within composition and depth strata, however, the *APP–RPSA* score turned negative (*T* = −0.00154) and remained negative after further conditioning on receiver-spot *APP* expression (*T* = −0.00133, *p* = 1.0000). By contrast, *APP–APLP1* retained nominal support under both conditional references (*p* = 0.0015 and 0.0010, compared with 0.0740 and 0.0710 for *APP–APLP2*), alongside passing ultra-deep whole-section BH adjustment under the common-marginal reference (*p* = 0.00002, *q* = 0.0356; Supplementary Tables S7 and S10 and Supplementary Data 3).

Endpoint provenance also distinguishes dual-endpoint entry in AD from single-locus ligand branching in AMD. Under UKB LD, AD chromosome 19 *APOE* coverage reached 99.66% (588/590), admitting gene-body variant rs769448 (*p*_GWAS_ = 7.81 × 10^−14^; positional anchor, UKB PIP = 0%) and nominating 12 *APOE* channels (nine newly added). Thus, *APOE–SORL1, APOE–TREM2* and *APOE–LILRB3* gained dual-endpoint provenance in AD, pairing positional *APOE* entry with fine-mapped *SORL1* (rs11218343, PIP ≈ 100%; positive in layers 2/3 across all four donors, nominal in two targets) and *TREM2* (rs143332484, PIP = 99.8%; Supplementary Tables S6 and S15). In neovascular AMD, by contrast, *APOE* (rs429358, PIP ≈ 100%) branched from one ligand into multiple macrophage receptors, with *APOE–SORL1* nominal in two of three targets (Fig. 5e,f).

### Single-locus branching in AMD partitions competing macrophage environments

In contrast to multi-locus convergence onto *ITGB1* in coronary plaques, neovascular AMD provided a single-cell setting to test how a single risk locus branches into competing cellular microenvironments. We analysed macular Xenium profiles from Control donor 1 and CNV donor 1 (GSE318037) [27] integrated with European AMD GWAS summary statistics [28] (Fig. 6a,b). Across retinal pigment epithelial (RPE) cells, choriocapillaris cells and macrophages, 68 genetically nominated channels defined 612 ordered contexts per sample. Of 249 evaluable control contexts and 238 evaluable CNV contexts, 21 and 33 reached nominal *p*_LUCENT_ < 0.05, respectively (Supplementary Table S16). At the *APOE* locus, the same 33 mapped variants, including rs429358 (PIP ≈ 1), nominated 12 channels through their shared ligand (Fig. 6c and Supplementary Table S17), providing a setting to examine experimental links between macrophage cholesterol handling and CNV [29].

**Figure 6:**
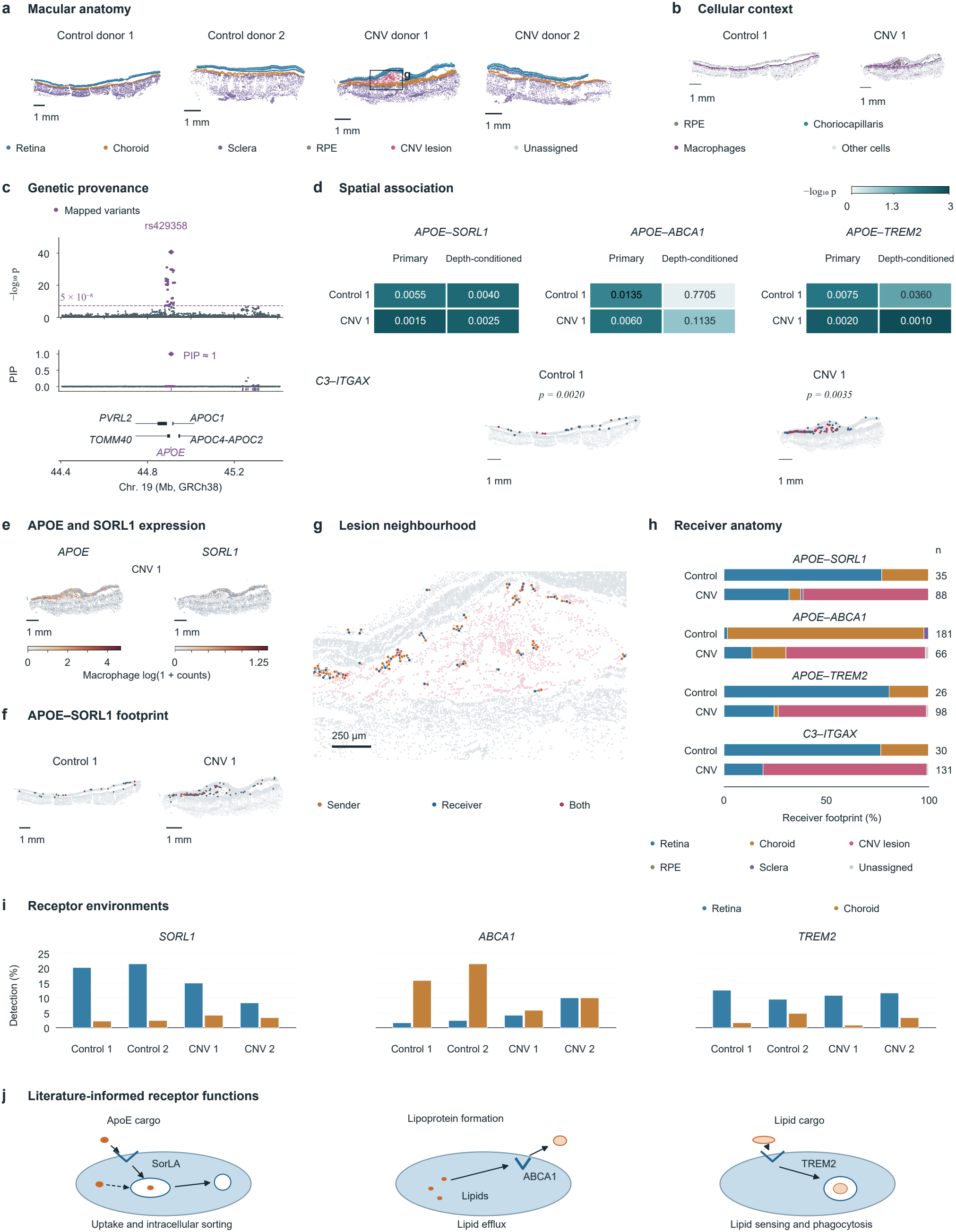
A single *APOE* risk locus branches into distinct macular macrophage environments. **a,b**, Human macular Xenium sections from control donors 1–2 and choroidal neovascularization (CNV) donors 1–2 coloured by anatomy (**a**), and representative donor 1 sections (Control 1 and CNV 1) coloured by annotated cell type (**b**); analysis spans retinal pigment epithelial (RPE) cells, choriocapillaris cells and macrophages. **c**, Regional GWAS association, UKB SuSiE PIPs (matched from GRCh37 LD blocks to GRCh38 display coordinates) and gene models at the *APOE* locus (GRCh38), highlighting 33 mapped variants led by rs429358 (PIP ≈ 1). **d**, Fixed-budget (*B* = 1,999) primary and depth-conditioned *p*_LUCENT_ values for macrophage-to-macrophage channels in Control 1 and CNV 1 (top; deep calibration yields whole-section BH *q* = 0.0102, *p* = 0.00005 for *APOE–SORL1* in CNV 1) and primary *C3–ITGAX* spatial footprints (bottom). **e**, Macrophage *APOE* and *SORL1* expression in CNV 1, shown as log(1 + count). **f,g**, *APOE–SORL1* spatial footprints across whole Control 1 and CNV 1 sections (**f**) and in an enlarged CNV 1 lesion view (**g**), with pink shading marking the CNV lesion and grey lines connecting co-detected neighbours. **h**, Anatomical distribution and counts of receiver macrophages per receptor footprint in Control 1 and CNV 1. **i**, Receptor detection in depth-matched retinal and choroidal Macrophage-3 cells across four donors. **j**, Literature-informed functions of *SORL1*-encoded SorLA, ABCA1 and TREM2 framing the hypothesis that lesion macrophages handle both locally synthesized and neighbour-derived ApoE. Scale bars, 1 mm (**a,b,d–f**) and 250 µm (**g**). Supplementary Tables S16–S18 provide source data.

Four macrophage-to-macrophage channels had nominal support in both donors: *APOE–SORL1, APOE–ABCA1, APOE–TREM2* and *C3–ITGAX* (Fig. 6d). In CNV donor 1, *APOE–SORL1* met whole-section BH significance after deep calibration (*p* = 0.00005, *q* = 0.0102, versus *p* = 0.00095, *q* = 0.145 in Control donor 1), and both *APOE–SORL1* and *APOE–TREM2* retained nominal whole-section support under the depth-conditioned reference in Control donor 1 and CNV donor 1 (*p* = 0.0040 and 0.0025 for *SORL1*; *p* = 0.0360 and 0.0010 for *TREM2*), with positive residual scores after two-endpoint depth decomposition (Fig. 6d and Supplementary Tables S7, S8 and S18). Moreover, *APOE–TREM2* retained nominal support even when restricted strictly within the CNV lesion (*p* = 0.0025, depth-conditioned *p* = 0.0265; Supplementary Table S17i). By contrast, LUCENT’s diagnostic decomposition distinguished *APOE–ABCA1* as largely driven by anatomical mean differences (91.42% of its CNV donor 1 score), consistent with its attenuation under depth conditioning (Fig. 6d and Supplementary Tables S8 and S18).

In CNV donor 1, the single *APOE* locus partitioned into minimally overlapping macrophage footprints while defining the boundary of RNA-level inference. *APOE–SORL1* spanned 312 edges and 88 *SORL1*-positive receiving macrophages—54 within the CNV lesion and 81 also assigned *APOE* transcripts (Fig. 6e–g). The *SORL1, ABCA1* and *TREM2* receiver footprints overlapped minimally (pairwise Jaccard 7.69–10.07%), showing distinct anatomical distributions and Macrophage-7 subcluster enrichment (42.05%, 51.52% and 66.33%; Fig. 6h), mirrored across depth-matched retinal and choroidal macrophages in four donors (Fig. 6i). Because 81/88 *SORL1*-positive receivers also expressed *APOE*, conditioning on receiver-side *APOE* separated the tissue-level footprint from own-cell co-expression (*p* = 0.4878 in CNV 1; *p* = 0.1835 in CNV 2; Supplementary Table S10), pinpointing the need to resolve locally synthesized versus neighbour-derived ApoE at the protein level (Fig. 6j).

### Conditional spatial diagnostics are robust to perturbations and scale to large single-cell pools

Across perturbations and cohorts, LUCENT’s conditional diagnostics remained stable to graph choice, sequencing depth and symmetry checks. Across 23,976 CAD hypotheses, scores were highly consistent when varying neighbourhood degree (*k* = 6 or 10; *ρ* = 0.795–0.859) or downsampling counts to 75% (*ρ* = 0.765–0.775), with all five vascular examples in Supplementary Fig. S3 retaining nominal support (Supplementary Figs. S6 and S7 and Supplementary Table S18). Resampling ligand counts with receptor fields fixed preserved nominal support for 23/24 focal associations across four diseases (Supplementary Table S10). Likewise, 9/11 focal CAD and AMD contexts retained depth-conditioned support, anatomical stratification calibrated AMD variance ratios from 1.30–2.23 to 0.99–1.02, and 6/8 same-region CAD BH discoveries remained nominal after three-level stratification by receiver-side ligand expression (Supplementary Results and Supplementary Tables S8, S10 and S18). Further adjusting for continuous receiver-side ligand variation within strata retained nominal support for 5/8 same-region CAD discoveries (including *TIMP2–ITGB1* and *APOE– TREM2*) and AD *APP–APLP1*, while trading off weak-signal detection power (Supplementary Results and Supplementary Table S10).

An independent Linux/CPython 3.11 installation reproduced the workflow end to end (Supplementary Table S19), and eight CPU workers calibrated the initial 23,814-hypothesis CAD benchmark family in approximately two hours (Supplementary Table S20b). For large single-cell pools, an optional checkpointed nearest-neighbour Gaussian process backend (NNGP64; exact sampling remains default) matched exact Cholesky across the 603-hypothesis AMD CNV 1 benchmark on all 96 advancement decisions, deep and ultra-deep *p* values (zero BH *q* difference) and all three BH discoveries while cutting staged compute by 30.1%. On a 14,281-cell retina pool 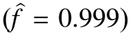, single-thread NNGP64 screened in 74.8 s (217 MiB RAM) versus 656.5 s (8,168 MiB) for eight-thread exact CPU (8.78× faster, 2.66% memory), matching exact CUDA across screen and deep stages. Across 100,000 pooled SEA-AD middle temporal gyrus (MTG) MERFISH receivers (632,316 within-section edges, 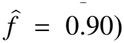, 16 CPU threads completed screen-to-ultra calibration (5.26 million fields) in 4 h 53 min using 4.64 GiB peak RAM versus approximately 74.5 GiB merely to store a dense 100,000 × 100,000 covariance matrix (Supplementary Results and Supplementary Table S20d,e).

## Discussion

Genetic convergence, spatial recurrence and local expression coordination capture distinct facets of multicellular disease biology. In coronary plaques, two channels sharing *ITGB1* and identical discovery significance (*FN1–ITGB1* and *TIMP2–ITGB1*) showed sharply different sensitivity to receiver-side ligand expression. In Alzheimer cortex, only *APP–APLP1* among three uniformly recurrent *APP* channels retained conditional spatial support. Across four human diseases, LUCENT shows that translating a risk locus into a testable multicellular hypothesis requires pairing endpoint-specific genetic provenance with explicit spatial reference models and cross-sample tracking. Rather than collapsing diverse associations into a single ranking, this diagnostic hierarchy separates genetically linked hypotheses into three interpretable regimes: locally robust within-stratum candidates (coronary *TIMP2–ITGB1, APOE–TREM2* and cortical *APP–APLP1*), reproducible anatomical or cross-boundary transitions (*FN1–ITGB1, COL1A1–ITGA1* and *APP–RPSA*, alongside boundary-enriched *LAMC2* versus interior *LAMC1* channels in CRC), and RNA-inseparable autocrine– paracrine candidates requiring protein-level resolution (macular *APOE–SORL1*).

Our coronary and colorectal analyses show how tissue architecture exposes local vascular and invasive-margin hypotheses. Pleiotropic lipid-risk genes act both systemically and within the arterial wall: macrophage-derived ApoE modulates atherogenesis locally independent of plasma cholesterol [30] and engages TREM2 [31], while ANGPTL4 binds VE-cadherin (*CDH5*) and claudin-5 (*CLDN5*) to regulate vascular integrity [32,33]. Mapping *ITGB1*-convergent, *APOE–TREM2* and *ANGPTL4* branches onto distinct plaque and endothelial footprints alongside the smooth-muscle-to-plaque *COL1A1–ITGA1* transition [34] (Fig. 3) surfaces local arterial-wall interfaces alongside known systemic pathways. Likewise, in colorectal cancer—where laminin-332–integrin signalling promotes invasion [23,35]—tumour spots bordering *LAMC2*-positive stroma exhibited elevated invasive-front EMT scores across donors whereas homotypic tumour interfaces did not (Fig. 4), highlighting the biological specificity of the stromal–tumour boundary.

Our Alzheimer disease and macular degeneration applications illustrate how conditional diagnostics sharpen mechanistic interpretation within a single genetic signal. In Alzheimer cortex, stratification reversed the highest-scoring recurrent *APP* channel (*APP–RPSA*) while preserving *APP–APLP1*—consistent with APP–APLP1 heterodimerization mediating intercellular adhesion [36]—for local follow-up, alongside broader UKB-recovered cross-donor recurrence in *APOE–LRP1* and *APOE–SCARB1* (Fig. 5e,f). In macular degeneration, single-locus *APOE* branching separated depth-robust *APOE–SORL1* and lesion-localized *APOE–TREM2* footprints from anatomically driven *APOE–ABCA1* variation (Fig. 6). Given the roles of *SORL1*-encoded SorLA in extracellular ApoE uptake [37], intracellular lipid homeostasis [38,39] and microglial lysosomal function [40], co-detection of *APOE* transcripts in *SORL1*-positive receivers and their neighbours motivates testing locally synthesized versus neighbour-derived ApoE alongside ABCA1-mediated efflux [29] and TREM2 recognition [31] (Fig. 6j).

Methodologically, LUCENT complements polygenic enrichment tools [10–12] and spatial communication methods [3–9] by pairing calibrated single-channel testing with explicit endpoint provenance. Matched-catalogue negative controls confirm that genetically nominated channels share baseline spatial hit rates with matched non-GWAS ConnectomeDB2025 pairs, verifying that genetic provenance anchors the hypothesis space without biasing the spatial null while remaining compatible with optional downstream genetic weighting (Supplementary Table S8 and Supplementary Data 2). Within the spatial engine, reference modelling re-ranks covariance across tissue geometries while nested bootstrap refitting calibrates finite-sample tail probabilities— curbing permutation and plug-in inflation across autocorrelated, non-stationary and heavy-tailed counts and holding region-homogeneous whole-section false discovery proportions below 5% (Fig. 2). Hierarchical conditioning keeps whole-section screening efficient before stratified, depth-conditioned and own-ligand references isolate locally persistent signals (Supplementary Tables S8 and S10).

Several modelling and measurement boundaries motivate natural extensions. Because anchoring operates on RNA-level spatial profiles—where mixed Visium spots, shared cell states and Xenium transcript assignment can contribute to neighbour co-variation—establishing causal directionality, systemic versus local effects and protein origin requires tissue-matched QTL colocalization, protein imaging or perturbation. Scoring individual gene pairs preserves unambiguous endpoint attribution while partner-subunit co-detection (*ITGB1* in *COL1A1– ITGA1* receivers; Supplementary Table S11e) contextualizes heteromeric complexes; similarly, external UKB LD fine-mapping and segmented multi-megabase windows are paired with ridge and 1000 Genomes sensitivity checks. Computationally, exact sampling remains default for primary analyses, whereas parallel NNGP64 removes dense factorization and memory bottlenecks for large atlases (Supplementary Table S20d,e). Extending NNGP64 to multi-receptor atlas sweeps, accelerating the one-time *O*(*n*^2^) distance-pair scan via approximate spatial indexing, and modelling discrete detection variance in ultra-sparse fields (1–2 positive receivers; Supplementary Table S20f) represent straightforward engineering refinements.

As population-scale human genetics and single-cell spatial atlases continue to expand across diseased organs, bridging variant discovery with tissue-level biology will increasingly depend on statistical frameworks that preserve both genetic provenance and anatomical context. By uniting endpoint-specific risk tracing, conditional spatial calibration and cross-tissue prioritization within a single scalable workflow, LUCENT provides a general foundation for translating genetic loci into experimentally testable multicellular hypotheses across complex human diseases.

## Methods

LUCENT traces genetic risk loci to spatially resolved ligand–receptor hypotheses by unifying explicit variant-to-endpoint provenance with calibrated tests of spatial expression coordination. Starting from genome-wide significant variants, the framework nominates candidate ligand–receptor channels, quantifies centred expression covariance across ordered sender–receiver tissue boundaries, and calibrates association significance against a conditional receiver-field reference model via nested parametric bootstrap refitting. The statistical formulation applies generally across complex traits and spatial transcriptomics platforms, whether observations correspond to multi-cellular capture spots (for example, Visium) or segmented single cells (for example, Xenium). Core mathematical notation is summarized in Table 1; study accessions, sample relationships and application-specific preprocessing rules are detailed in Supplementary Methods and Supplementary Tables S9, S16, S20 and S21.

### Genetic qualification, variant-to-gene mapping and provenance ledger

Candidate channel nomination begins with genome-wide significant variants (*p*_GWAS_ < 5 × 10^−8^ [41]) that pass quality control (QC) and linkage disequilibrium (LD)-based locus qualification. Variant coordinates and alleles are harmonized against the target genome assembly and an ancestry-matched LD reference panel. In the primary European-ancestry configuration, autosomal biallelic variants aligned to GRCh37 (via round-trip liftOver for GRCh38 summary statistics such as AD and AMD) with minor allele frequency (MAF) ≥ 0.01 are matched by position and unordered alleles to precomputed UK Biobank (UKB) British LD indices released through PolyFun [42,43], with Pan-UK Biobank European allele frequencies [44] supplying MAF filtering where source GWAS lacks allele frequencies (CRC), excluding palindromic variants from LD-dependent steps and omitting loci overlapping the extended major histocompatibility complex (MHC) region (chromosome 6:25–34 Mb) where appropriate; the 503-person 1000 Genomes Project European reference [45] is retained as a reference-panel sensitivity check. A genomic locus qualifies for downstream mapping when its lead variant and at least 80% of its QC-passed genome-wide significant variants have valid reference matches (application-specific locus definitions are provided in Supplementary Methods).

LUCENT uses physical proximity to nominate candidate genes, an established approach to GWAS annotation [46]. Its default positional rule retains both direct gene-body overlaps and cis-positional links within ±50 kb of transcribed gene intervals. For qualified loci lacking either link, a fallback rule maps eligible variants to their nearest gene(s), preserving all tied shortest distances. Users can select qualified loci and supplement these links with functional assignments filtered by evidence source, tissue or score, then export the selection rule for reuse (Supplementary Methods).

Mapped genes are matched to the ligand and receptor endpoints of a curated interaction catalogue (Direct ConnectomeDB2025) [47]. The primary spatial analyses admitted a channel (*g*_*L*_ → *g*_*R*_) when at least one endpoint had a positional link. LUCENT scores each channel once per ordered tissue interface and retains every qualifying genetic link to either endpoint. Each record identifies the locus, mapped gene, mapping basis and channel, together with the allele-aware variant for a variant-specific link or the GWAS signal for a signal-level assignment. To assess alternative genetic sources, we removed each locus in turn and counted the channels and spatial hypotheses that retained a link through another locus.

### Fine-mapping annotations

To refine variant-level prioritization within genetically nominated channels without restricting initial GWS and QC admission, LUCENT incorporates optional Bayesian fine-mapping annotations using Sum of Single Effects regression with summary statistics (SuSiE-RSS) [16,17]. Across all qualified channel-linked loci in the four diseases (113 disease–locus combinations spanning 114 raw intervals, partitioned into 123 windows including nine two-window overlapping splits for intervals exceeding single published matrix blocks),

SuSiE-RSS is fitted across all QC-passed, non-palindromic variants aligned to the UKB British LD reference, including variants below the genome-wide significance threshold (in CAD, fine-mapping background QC permitted positive non-integer effective case counts, adding 188 fitted variants across the nine displayed regions with maximum PIP 0.00684; Supplementary Methods). Precomputed UKB correlation matrices are oriented to GWAS effect alleles, with negative eigenvalues truncated to zero and diagonals renormalized to unity for primary fits, alongside diagonal ridge regularization as a matrix-processing sensitivity analysis.

Models allow up to *L* = 10 signals per window with iterative refinement and report 95% credible sets (minimum absolute within-set correlation ≥ 0.5); fits use an initial 200-iteration limit extended to 1,000 iterations for non-converged windows (114/123 primary windows converged; 123/123 ridge), leaving non-converged primary windows (9/123) unavailable rather than substituting ridge estimates, and retaining two AD MHC windows strictly as exploratory per PolyFun long-range LD guidance (Supplementary Methods). For case–control GWAS summary statistics, the primary effective sample size is set to the locus median of variant-specific effective sample sizes:

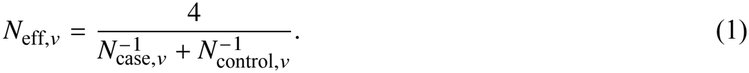

Qualified posterior inclusion probabilities (PIPs) and 95% credible-set memberships from converged primary fits (112 non-MHC windows, 222 credible sets, 3,400/4,522 directly mapped variants) are joined directly to the mapped variants in the provenance ledger, keeping external published fine-mapping and functional annotations separate from local SuSiE-RSS posteriors (Supplementary Tables S4, S6 and S16).

### Spatial preprocessing, expression transformation and graph construction

Inputs comprise a raw non-negative count matrix *X*, 2D physical coordinates, and registered histological or cell-type annotations for all measured locations (sequencing spots or segmented cells). To place expression levels on a comparable relative scale while preserving measurement sparsity, positive counts are normalized by their within-gene relative rank:

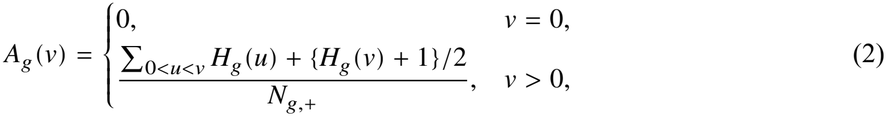

where *H*_*g*_(*v*) counts locations with expression count *v, N*_*g*,+_ = ∑_*v*>0_ *H*_*g*_(*v*) is the total number of expressing locations, and ties receive average fractional ranks. Ranks are computed among positive counts across all measured locations within each sample, separately for each gene; zeros remain zero. Genes without positive counts have an all-zero transformed vector. We denote the transformed ligand and receptor fields by 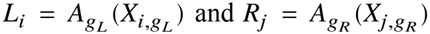. A directed spatial neighbour graph connects each location to its *k*-nearest spatial neighbours based on Euclidean distance (default *k* = 8, with equal edge weights, self-loops excluded and deterministic KD-tree tie-breaking on regular grids). We used the same neighbour count across platforms and assessed graph sensitivity using *k* = 6 and *k* = 10 in CAD and a 30 *µ*m edge-length cap in the AMD Xenium sections (Supplementary Methods and Supplementary Results). For any ordered sender label *a* and receiver label *b*, the edge subset *E*_*ab*_ contains all directed edges originating at a location with label *a* and terminating at a location with label *b*. The receiver pool *P*_*b*_ comprises every location carrying label *b*, regardless of edge connectivity.

### Spatial hypothesis identity and coordination statistic

Each candidate spatial hypothesis evaluates a genetically nominated channel within a sample and an ordered sender–receiver context, uniquely identified by the 5-tuple:

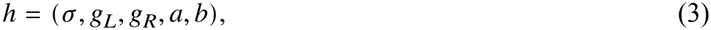

where *σ* denotes the sample, (*g*_*L*_, *g*_*R*_) the ligand–receptor channel, and (*a, b*) the ordered tissue labels. While linked variants and loci provide genetic provenance, spatial evidence is calculated once per distinct hypothesis *h*. For sender–receiver contexts with non-empty spatial neighbour edges (*m*_*h*_ = |*E*_*ab*_| > 0), the edge-weighted mean expression levels are given by:

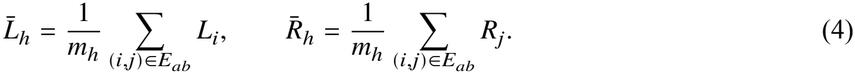

Uncentred expression products combine baseline expression abundance with coordination across spatial neighbours. On the same spatial graph and rank-transformed inputs, we define the uncentred spatial ligand–receptor product score (*C*_*h*_) as the mean of products across edges, and *M*_*h*_ as the product of the edge-weighted marginal means:

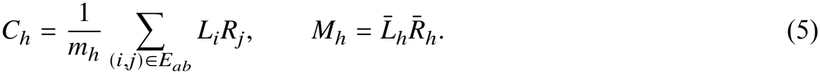

Subtracting the baseline abundance term yields the centred spatial coordination score:

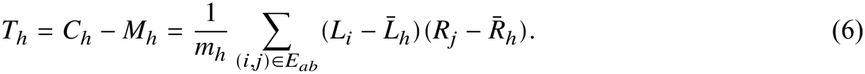

The statistic *T*_*h*_ is covariance under the empirical edge distribution. Positive values indicate that neighbouring ligand and receptor measurements tend to deviate from their respective edge-weighted means in the same direction. Locations connected by multiple edges contribute in proportion to their edge multiplicity.

To generate reference scores with the ligand field fixed, we collect the centred ligand contributions from all sending neighbours of each receiver location *j* ∈ *P*_*b*_:

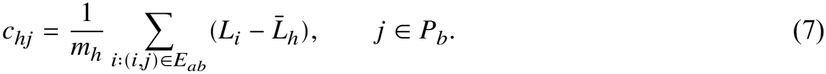

Because 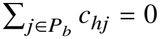, the same centred score has the equivalent receiver-pool representation:

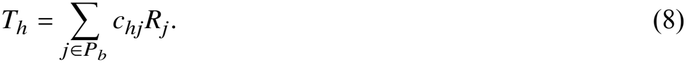

This linear representation allows calibration to proceed by generating stochastic receptor fields over *P*_*b*_ while keeping the ligand field, edge graph, and contrast weights fixed. Even receiver locations without incoming edges in *E*_*ab*_ (*c*_*hj*_ = 0) enter the estimation of the receptor-count marginal, spatial correlation parameters, and the full-sample rank transformation.

### Conditional receiver-field reference model

Receptor expression often varies smoothly across tissue architecture. To evaluate whether *T*_*h*_ exceeds chance expectation given the fixed upstream ligand field, the null reference models both the discrete receptor-count distribution and intrinsic spatial autocorrelation within the receiver pool *P*_*b*_. Let *Y* = (*Y*_*j*_ ∶ *j* ∈ *P*_*b*_) denote the receptor count vector over *P*_*b*_ and *O*(*v*) the observed receptor-count histogram across all locations outside *P*_*b*_.

Conditional on the tissue geometry, region labels, neighbour graph, ligand contrast *c*_*h*_ and outside histogram *O*, the reference distribution is formulated as a spatial Gaussian copula:

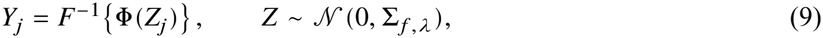

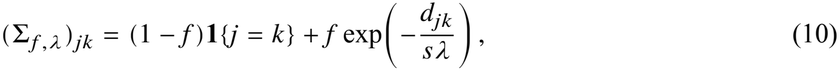

where *F* is the common discrete count cumulative distribution function (CDF) within receiver label *b*, Φ is the standard-normal CDF, *d*_*jk*_ is the Euclidean distance between locations *j* and *k*, and *s* is the median eighth-neighbour distance within *P*_*b*_. The latent Gaussian field *Z* induces stationary, isotropic spatial dependence governed by the spatial variance fraction *f* and range multiplier *λ* (reducing to the independent model Σ = *I* when *f* = 0), while the generalized inverse CDF *F*^−1^ maps latent variables back to the discrete count scale.

Because the relative rank transformation in equation (2) depends on the whole-sample expression distribution, each observed or simulated receiver field *y* is combined with the fixed outside-pool histogram *O*(*v*) to reconstruct the full-sample count histogram:

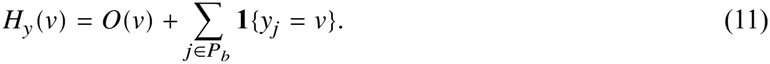

Applying equation (2) to *H*_*y*_ recomputes positive-count totals and tied ranks to yield the field-specific transformed vector *ϕ*_*O*_(*y*) and corresponding coordination statistic 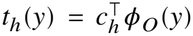. Because the centred coordination score *T*_*h*_ is algebraically symmetric in *L* and *R*, LUCENT also supports a dual symmetry check that holds the receptor field fixed and resamples ligand counts over the sender pool *P*_*a*_ using the same conditional spatial copula and nested refitting (Supplementary Table S10).

For section-wide screening of regional coordination, we used a common-marginal reference that assigns one receiver count distribution to each annotated receiver pool. Under this reference, a gradient shared by ligand and receptor expression within a region can contribute to a discovery. To assess coordination beyond measured tissue gradients, we used a stratified receiver reference that retains the full receiver pool and estimates a separate count distribution 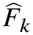 within each stratum *k*, with shared residual spatial dependence. In CRC S3, we evaluated the same full-interface score under both references and applied BH separately to the full family under each. The stratified test asks whether observed coordination exceeds that expected given the measured gradients. A second score centres ligand expression within each ordered sender–receiver stratum pair 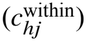 and uses the same receiver strata in its reference, measuring local coordination within comparable tissue environments. Both analyses refit the stratum marginals and shared spatial parameters in each outer bootstrap fit (Supplementary Methods, “Stratum-specific receiver distributions and ligand contrasts”).

The stratified analysis for Visium uses the full-interface score. Within each tissue region, we form up to four strata from the first three cell-composition principal components and log depth after removing the tested endpoints. The stratified analysis for Xenium measures within-stratum coordination across annotated anatomical compartments. Same-type interfaces also admit a sensitivity analysis stratified by the receiving location’s own ligand expression (zero, low or high, split at the median positive count; an optional continuous within-stratum sensitivity check is detailed in Supplementary Methods). Where physical coordinates are available, the difference between near-neighbour and opportunity-matched annular scores characterizes the spatial scale of coordination (see “Choosing a spatial analysis” in Supplementary Methods).

### Parameter estimation and nested bootstrap calibration

For a given receiver field, we estimate the marginal count distribution empirically, including zeros, across the complete receiver pool *P*_*b*_ under the common-marginal reference or within each receiver stratum under the stratified reference. For either reference, the spatial dependence parameters (*f, λ*) are estimated by maximizing a pairwise composite log-likelihood [48] over a candidate grid *G*:

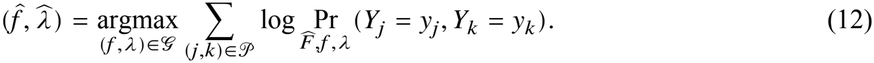

The grid includes independent and spatially correlated models. Pairwise probabilities are computed from bivariate-normal rectangles defined by the count-marginal cutpoints. Pair selection and geometry are fixed across refits; grid values and pair-sampling settings are given in Supplementary Methods.

Evaluating significance directly against the fitted reference 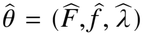 treats estimated parameters as known, which can inflate type I error when 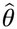 is estimated from a finite spatial field. To propagate parameter estimation uncertainty, LUCENT performs a nested parametric bootstrap [49] with user-specified numbers of inner reference draws (*R*) and outer bootstrap fields (*B*). The fixed-budget analyses used *R* = 999 and *B* = 1,999. For any hypothesis with *T*_*h*_ = *t*_*h*_(*y*) > 10^−12^, calibration proceeds in three steps:

1. **Observed reference tail**. Generate *R* reference fields 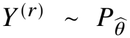, evaluate each transformed score *t*_*h*_(*Y* ^(*r*)^), and compute the initial plug-in tail probability:

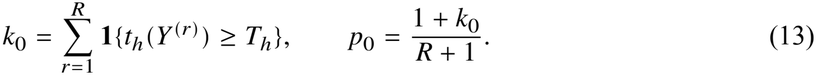
2. **Outer refitting**. Generate *B* independent outer fields 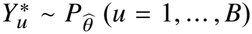 and compute 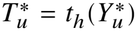. If the transformed field is constant or 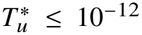, set 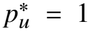. Otherwise, re-estimate the marginal and spatial parameters from 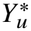 to obtain 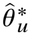, draw *R* inner reference fields 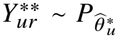, and compute the refitted tail probability:

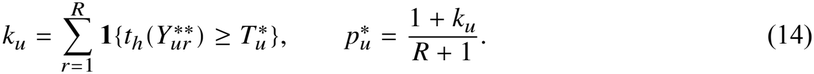
3. **Calibrated** *p* **value**. Compute the empirical frequency with which outer fields produce a refitted tail probability at least as extreme as *p*_0_:

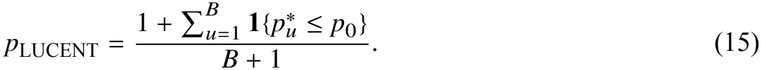

With a fixed budget, all outer realizations enter the denominator, giving a minimum attainable *p*_LUCENT_ of 1/(*B* + 1) (1/2,000 in the discovery analyses), and statistical rejection uses the strict inequality *p*_LUCENT_ < *α*. Because the outer indicator 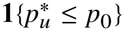 is equivalent to 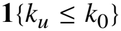, inner simulation loops terminate early as soon as *k*_*u*_ exceeds *k*_0_ without altering the exact Monte Carlo outcome. In simulation benchmarks evaluating binary rejection decisions at fixed thresholds (*α* = 0.05 and 0.01), after *q* completed outer fields with 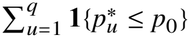 hits, the final calibrated *p* value is bounded by:

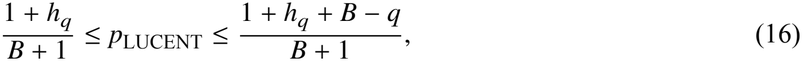

allowing outer evaluation to stop once these bounds lie strictly on one side of both target thresholds.

For deeper calibration on six source sections, we screened positive-scoring hypotheses and allocated fresh simulations to those with the smallest tail probabilities. At each stage, the Monte Carlo *p* value used the draws up to the 20th outer hit or the specified maximum [50]. The stage-specific budgets, advancement thresholds and stopping formula are given in Supplementary Methods.

### Evaluability and evidence reporting

A spatial hypothesis *h* is unavailable if an endpoint gene is unmeasured, both endpoints are the same gene, the receiver pool has fewer than nine locations, no ordered edges exist, or the ligand contrast or transformed receptor field is degenerate (Supplementary Methods). Evaluable hypotheses with *T*_*h*_ ≤ 10^−12^ receive *p*_LUCENT_ = 1; those with *T*_*h*_ > 10^−12^ undergo nested bootstrap calibration.

We used *p* < 0.05 to identify nominal associations. Multiple-testing adjustment used the complete channel–interface family for each section. We report Benjamini–Hochberg (BH) adjusted *p* values for deeper calibration [51]. For ordered values *p*_(1)_ ≤ ⋯ ≤ *p*_(*M*)_ in a section with *M* hypotheses, the adjusted values are

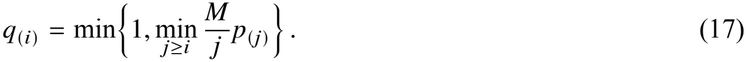

Outputs are organized into genetic provenance (G), spatial association (A) and cross-sample consistency (C): G links risk variants and loci to specific channel endpoints; A records the ordered tissue context, evaluability, centred coordination score and calibrated *p* value; and C summarizes both fixed-budget cohort readouts and candidate-level tracking across samples. To track individual hypotheses across sections, each channel and its ordered sender–receiver label pair were matched in target tissues. Across all hypotheses with nominal source support, we quantified the fraction evaluable in each target and, among evaluable contexts, the fraction retaining positive coordination (Fig. 5d). For individually tracked hypotheses, we retained each target section’s coordination score and calibrated association result alongside the originating locus-to-endpoint mapping (Fig. 5e,f; candidate selection, exported fields and full-family adjustment rules are detailed in Supplementary Methods).

### Simulation studies and calibration assessment

To evaluate type I error control and statistical power under realistic tissue geometries, count-field simulations generate synthetic receptor fields over observed spatial receiver pools while holding upstream ligand contrasts fixed. Null scenarios span sparse independent counts, ordinary and strong spatial autocorrelation, and empirical gene-by-state count marginals. To evaluate power, positive coordination alternatives shift the latent Gaussian mean of the receiver field proportionally to the standardized ligand contrast:

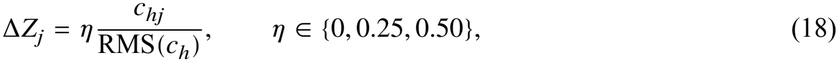

under either a detection-mask-preserving ordinary alternative or a heterogeneous alternative (allowing detection rates to shift). Calibration performance compares the initial plug-in tail probability (*p*_0_), the refit-calibrated *p* value (*p*_LUCENT_) and a known-parameter simulation oracle at nominal thresholds down to *α* = 0.005 using world-block bootstrap confidence intervals and paired non-inferiority bounds.

To assess spatial non-stationarity within annotated regions, additional simulations on coronary interface geometries compare common-marginal, stratified full-pool and matched-pair contrasts under empirical composition- and depth-stratified receiver margins. Whole-section family benchmarks generate joint gene-level count fields across the observed CAD and CRC S3 geometries, preserving shared-gene and overlapping-interface dependence under all-null and mixed-signal scenarios to evaluate empirical false discovery rate (FDR) and signal recovery under the complete multistage BH reporting rules (full specifications are provided in Supplementary Methods and Supplementary Tables S1, S2, S3 and S8).

### Cross-sample prioritization and comparator evaluation

To evaluate the utility of spatial prioritization across samples, we fixed source-array nominations and measured their evaluability and positive-score yield in target arrays. Within a discovery (source) array, sender–receiver contexts for each eligible channel are ranked by calibrated significance (*p*_LUCENT_), centred score (*T*_*h*_), or the product-score baseline (*C*_*h*_), holding genetic candidates, expression transformation and the spatial graph fixed to evaluate the contribution of centring and calibration. A budget of *K* top contexts per channel (primary budget *K* = 3; secondary budgets *K* = 1, 5) is fixed before reading out the nominated contexts in target arrays (comparison chronology in Supplementary Methods). Boundary ties receive fractional inclusion weights *w*_*mgh*_ summing to *K*.

For the supplementary context-prioritization comparison with SpatialDM (v0.3.1) [3] on shared singleton channels, native local interaction statistics (*I*_*i*_ and *I*_*R,j*_) and annotation-specific spatial weights (*W*_*ij*_) are projected onto ordered sender–receiver region pairs as:

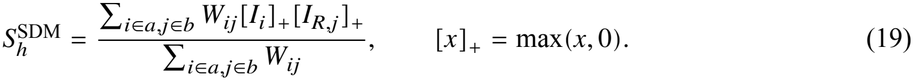

Across ranking method *m*, channel *g* and target array *d*, let *A*_*dgh*_ ∈ {0, 1} indicate target evaluability and *T*_*dgh*_ denote the target centred score. Evaluable coverage and positive-readout yield are defined over the full nomination budget *K* (with unavailable target contexts retained in the denominator and contributing zero yield):

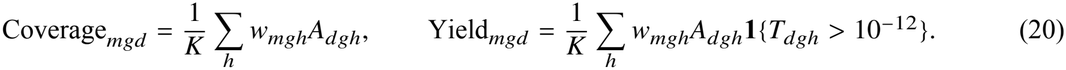

Metrics are averaged equally across eligible channels and subsequently across target arrays (complete conditional readouts and tie-handling rules are detailed in Supplementary Methods and Supplementary Table S14).

Within each source section, we compared rankings for channels with at least four evaluable contexts. We calculated within-channel Spearman correlations with marginal abundance (*M*_*h*_), repeated the calculation after subtracting mean ranks within edge-count tertiles, and compared the abundance percentiles of contexts entering and leaving the calibrated top three relative to product scoring. We also ranked contexts by edge count and by edge count multiplied by the ligand and receptor detection fractions in their respective labels. Supplementary Data 1 includes comparisons of endpoint-excluded measurement depth and of plug-in and refitted *p* values. For Fig. 2e,f, we compared the plug-in and refitted references with shuffling receptor counts within the receiver pool on the same simulated fields (Supplementary Methods). For Fig. 2g,h, we benchmarked LUCENT against SpatialDM (v0.3.1) global permutation and LIANA+ global Moran tests on the same simulated spatially autocorrelated receptor fields (fixed observed ligand counts, 32 worlds per setting) across Visium (CAD and CRC S3) and single-cell Xenium (AMD CNV 1 macrophages) geometries under one-sided 5% rejection, evaluating both each tool’s native spatial graph and a matched loopless *k* = 8 directed graph (Supplementary Methods and Supplementary Table S13).

### Biological evidence integration

To connect prioritized spatial interfaces to downstream biological processes, LUCENT links candidate contexts to their variant-level provenance, endpoint cellular compositions, local receiver transcriptional states and primary functional literature, drawing on receiver-state interpretation in COMMOT and LIANA+ [4,5]. Within spatial footprints—defined by directed neighbour edges with co-detected ligand and receptor counts— endpoint cellular mixtures are summarized from spot-level deconvolution weights or single-cell subtype labels alongside canonical marker co-expression. To evaluate whether ligand-contacting receivers exhibit altered functional programme activity relative to the surrounding tissue environment, footprint receiver units are compared against background receiver-positive units from the same anatomical label that share sender-label adjacency opportunities but lack ligand-positive contact. Programme scores (computed after excluding candidate endpoint genes) are compared using one-to-one matching without replacement to control for local transcript depth and cellular composition (matching tolerances, fixed gene sets and application-specific strata for CAD, CRC and AMD are detailed in Supplementary Methods and Supplementary Tables S9, S11 and S17).

### Neighbourhood and reference-model sensitivity

Sensitivity to neighbourhood size and observation depth is evaluated by varying neighbourhood degree (*k* ∈{6, 8, 10}) and applying binomial transcript-count thinning (75% and 50% retention), tracking score correlations, top-*K* context overlap and changes in refitted *p*_LUCENT_ values (panel specifications in Supplementary Methods). Furthermore, because spatial gradients in measurement depth or tissue cellularity can induce non-stationary variation in expected receptor expression *µ*_*R,j*_ = E(*R*_*j*_ ∣ *L*), equation (8) implies that the conditional expectation of the coordination statistic is:

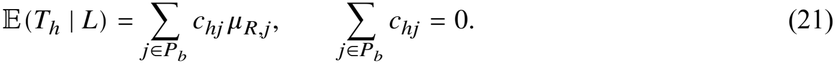

While a spatially uniform expected receptor field contributes zero, background variation aligned with the ligand contrast *c*_*hj*_ can contribute to *T*_*h*_. To diagnose this effect, LUCENT provides a supplementary two-endpoint linear depth decomposition alongside a depth-conditioned logistic-copula receiver reference that models detection probability as a function of standardized log-library size (Supplementary Methods; Supplementary Table S18).

### Empirical applications and computational reproducibility

We applied LUCENT to four complex diseases spanning distinct genetic architectures and spatial transcriptomic technologies (full accession numbers, cohort QC, sample crosswalks and application-specific analyses are provided in Supplementary Methods and Supplementary Tables S4, S9, S11, S14, S15, S16, S17, S18, S19, S20 and S21):

Coronary artery disease (CAD; Visium): European GWAS summary statistics [1] were integrated with human coronary atherosclerosis Visium arrays [15] (source array FW106005_v2 and six additional atherosclerotic target arrays; nine anatomical regions; 296 × 9 × 9 hypothesis family; sample crosswalk in Supplementary Table S21). We use “Athero. region” for the original anatomical label “VMSC - Atherosclerosis” [sic]. Endpoint footprints were contextualized using normalized cell2location cellular deconvolution components [52], marker co-detection and single-nucleus chromatin accessibility peaks [19] (Supplementary Tables S4, S11 and S14). On the source section, we mapped the native outputs of gsMap, EdgeMap, SpatialDM and COMMOT alongside the complete set of whole-section BH discoveries and a cross-boundary collagen example (Fig. 3 and Supplementary Methods).

Alzheimer disease (AD; Visium): We evaluated 110 genetically nominated channels derived from published GWAS summary statistics [25] across four human prefrontal cortex Visium sections [26] matched across nine author-defined cortical-layer and white-matter labels. Pairwise score concordance across 81 ordered region pairs quantified global agreement, while focused cross-sample tracking followed all 75 within-region nominal candidates from one source AD donor across the other three donors, retaining evaluability, score direction and calibrated *p*_LUCENT_ values alongside their original genetic provenance (Supplementary Table S15).

Age-related macular degeneration (AMD; Xenium): Single-cell Xenium profiles from adult human macular control and choroidal neovascularization (CNV) donors (GSE318037) [27] were paired with European AMD GWAS [28] and UKB SuSiE-RSS fine-mapping (68 channels across retinal pigment epithelial, choriocapillaris and macrophage contexts; 612 hypotheses per sample). Shared *APOE*-provenance channels were further dissected across macrophage subpopulations, depth-matched retinal/choroidal compartments and within-lesion boundaries via total-covariance decomposition (Supplementary Methods; Supplementary Tables S16 and S17).

Colorectal cancer (CRC; Visium): European GWAS GCST90255675 [21] (using Pan-UKB EUR allele frequencies [44] for GWS MAF admission) was integrated with author-annotated colorectal Visium sections [22] (Zenodo 7760264). Complete inference used S3_Col_R_Rep1 and S5_Rec_Rep1, with 178 channels across four and seven valid pathology labels, respectively (2,848 and 8,722 hypotheses). Receiver-state analysis used profiles from S1–S6; two S7 sections were retained separately as non-neoplastic background (Supplementary Tables S9, S20 and S21).

For reproducible simulation, LUCENT uses candidate- and draw-indexed pseudorandom streams with hash-derived seeds, caches shared receiver-pool geometries across compatible queries, and exports a self-contained interactive HTML tissue atlas linking spatial footprints directly to their G–A–C evidence tables. Exact eigen-decomposition/Cholesky sampling remains the default and underlies all primary discovery analyses. For large receiver pools, an optional nearest-neighbour Gaussian process backend (`nngp64`) [53] orders unique receiver locations under a fixed deterministic permutation, conditions each site on up to 64 preceding spatial neighbours, shares precomputed geometric weights across worker threads, and uses order-independent random streams with dynamic multi-threaded scheduling and checkpoint resumption across screening, deep and ultra-deep stages. Scalability stress testing up to 100,000 receiver locations used two single-cell SEA-AD middle temporal gyrus MERFISH sections [54] (50,000 distinct cells sampled without replacement per section, separate within-section *k* = 8 directed graphs with no cross-section edges, evaluated on a single technical query). Staged calibration timings, NNGP64 concordance and scaling benchmarks, and an isolated Linux/CPython 3.11 reproduction package are documented in Supplementary Results, Supplementary Tables S19 and S20 and the Reproducibility Instructions.

## Supporting information

Supplementary Information (Methods, Results and Figures S1-S7)

## Data Availability Statement

GWAS summary statistics are available from the GWAS Catalog for CAD (GCST90132314), CRC (GCST90255675) and AD (GCST90027158), and from IAMDGC 2.0 (https://eaglep.case.edu/iamdgc_web/?page_id=978) for European-ancestry AMD [1,21,25,28]. Precomputed UK Biobank British LD matrices are available via the PolyFun AWS Open Data registry (https://registry.opendata.aws/ukbb-ld/) [42,43], European allele-frequency metrics via Pan-UK Biobank (https://pan.ukbb.broadinstitute.org/) [44], and the 1000 Genomes Project European sensitivity reference via the IGSR portal [45]. Spatial profiles are available from the original Zenodo records for coronary artery and colorectal tissue (14007461 and 7760264, respectively) and from GEO for prefrontal cortex and macular tissue (GSE233208 and GSE318037, respectively) [15,22,26,27]; the SEA-AD MTG MERFISH profiles used solely for the 100,000-cell scalability stress test are publicly available through the Seattle Alzheimer’s Disease Brain Cell Atlas [54]. Supplementary Table S21 summarizes all source datasets and accessions. Supplementary Data 1–3 contain the derived rankings, sensitivity and simulation records, and complete staged-calibration families. Selected GWAS and spatial inputs, supplementary results and figure source data are archived on Zenodo.

## Code Availability Statement

The core LUCENT software package (including exact and NNGP64 calibration backends with checkpointing) is available under the MIT License in the LUCENT GitHub repository. The Zenodo archive contains the software snapshot (commit 19e0829) and a CAD tutorial. The Supplementary Package includes selected simulation and benchmark scripts and fine-mapping results.

## Author Contributions

H.X. conceived and designed the study, developed the methodology and software, performed the formal analyses and drafted the original manuscript. L.Z. and Y.L. curated the data. X.W. and S.Y. contributed to data visualization and critical review of the manuscript. J.Y. and Z.W. supervised the study. All authors reviewed and approved the final manuscript.

## Acknowledgments

We thank the consortia, investigators and study participants who made the publicly available GWAS summary statistics (CAD, CRC, AD and IAMDGC 2.0), human spatial transcriptomics datasets (coronary artery, colorectal cancer, prefrontal cortex, adult macula and the SEA-AD middle temporal gyrus MERFISH atlas) and linkage disequilibrium and allele-frequency reference resources (UK Biobank via PolyFun, Pan-UK Biobank and the 1000 Genomes Project) openly accessible.

## Funding Statement

This work was supported by the Scientific and Technological Innovation Project of China Academy of Chinese Medical Sciences (Major Research Project, grant no. CI2026A02604) and the Beijing Traditional Chinese Medicine Science and Technology Development Fund Project of the Beijing Municipal Administration of Traditional Chinese Medicine (grant no. BJZYZD-2027-06). The funders had no role in study design, data collection and analysis, decision to publish or preparation of the manuscript.

## Declaration of Competing Interests

The authors declare no competing interests.

## Consent for Publication

Not applicable. This study uses only publicly available, de-identified genetic summary statistics and spatial transcriptomics datasets.

## Abbreviations

AD: Alzheimer disease;
AMD: age-related macular degeneration;
BH: Benjamini–Hochberg;
CAD: coronary artery disease;
CDF: cumulative distribution function;
CNV: choroidal neovascularization;
CRC: colorectal cancer;
EMT: epithelial–mesenchymal transition;
FDR: false discovery rate;
GWS: genome-wide significance;
GWAS: genome-wide association studies;
IAMDGC: International AMD Genomics Consortium;
LD: linkage disequilibrium;
MAF: minor allele frequency;
MHC: major histocompatibility complex;
MTG: middle temporal gyrus;
NNGP: nearest-neighbour Gaussian process;
PIP: posterior inclusion probability;
QC: quality control;
RPE: retinal pigment epithelial;
SuSiE: Sum of Single Effects;
SuSiE-RSS: SuSiE regression with summary statistics;
UKB: UK Biobank;
VSMC: vascular smooth muscle cell.

## Notes

https://zenodo.org/records/25295626

### Competing Interest Statement

The authors have declared no competing interest.

