## Supplementary Information (Methods, Results and Figures S1-S7) for "Tracing genetic risk loci to spatially resolved ligand–receptor hypotheses"


#### Contents



- Supplementary Methods
- Supplementary Results
- Supplementary Figures (Supplementary Figs. S1–S7)
- Supplementary Tables (Supplementary Tables S1–S21)
- Supplementary Data (Supplementary Data 1–3)
- Reproducibility Instructions
- Supplementary References



#### Supplementary Methods

##### Choosing a spatial analysis

| Scientific question | Analysis | Reported readout |
| --- | --- | --- |
| Which channel–interface hypotheses show regional coordination? | Section-wide discovery with the common-marginal receiver reference | Interface score, calibrated $p$ and full-family BH $q$ at the reported stage (S7) |
| Does coordination persist beyond measured tissue gradients? | Stratified full-pool reference. Visium retains the full interface and conditions on composition and depth. Xenium centres the contrast within ordered anatomical stratum pairs. | Stratified score and $p$ for individual interfaces (S8). For section-wide testing, report the full-family BH $q$ under this reference (CRC S3, Supplementary Results). |
| How sensitive is a candidate to sequencing depth? | Depth-conditioned logistic–copula reference for receptor detection | Depth-conditioned $p$ alongside the primary $p$ (S8 and S18) |
| On a same-type interface, does coordination persist after accounting for the receiver's own ligand expression? | Further stratify receivers by their own ligand level (zero, low or high) and centre the contrast within the corresponding strata; optionally add continuous within-stratum linear projection and conditional margins as a sensitivity check | Within-stratum coordination, with receiver and edge counts by stratum and optional continuous-adjustment $p$ values (S8 and S10) |
| Is coordination stronger between near neighbours? | Compare near and annular neighbourhoods with matched receiver opportunities | Near-minus-annular score (S8) |

##### GWAS input processing and locus qualification

Candidate admission required genome-wide significance (GWS), $p_{\mathrm{GWAS}} < 5 \times 10^{-8}$, followed by application-specific quality control (QC) and locus qualification against a linkage disequilibrium (LD) reference. Variant records retained genome assembly, chromosome, position, alleles, association statistics and source identifiers.

CAD inputs comprised autosomal biallelic single-nucleotide variants (SNVs) on GRCh37. QC required valid alleles and coordinates, finite association statistics, positive standard errors, representable $0 < p \leq 1$, valid effect-allele frequency and minor-allele frequency $\geq 0.01$. All records with a repeated chromosome–position–unordered-allele identity were excluded. Palindromic A/T and C/G records were flagged and omitted from

LD-facing inputs; source case and control counts were retained. Primary alignment across all four empirical applications used the UK Biobank (UKB) British precomputed LD matrices released through PolyFun [1,2] by GRCh37 position and both alleles, allowing allele swaps and strand complements, with the 503-person 1000 Genomes Project Phase 3 European reference [3] retained as a reference-panel sensitivity analysis. Ambiguous matches, duplicate reference identities, and constant or insufficiently observed reference genotypes were unavailable.

CAD loci followed GRCh37 European LDetect blocks [4]. A locus qualified when its lead GWS variant and at least 80% of its pre-LD QC-passed GWS variants had usable reference genotypes. The smallest source $p$ value defined the lead, with variant identity breaking ties. Blocks overlapping chromosome 6:25–34 Mb were excluded. Effect-allele-oriented LD matrices were checked for finite entries, symmetry and unit diagonal.

We lifted biallelic AD GWS SNVs from GRCh38 to GRCh37. Of 5,405 lifted records, 4,470 had GWAS MAF $\geq 0.01$ and non-palindromic alleles (excluding A/T and C/G pairs in either order). As in CAD, these filters preceded lead selection and estimation of LD coverage. We grouped retained SNVs transitively when consecutive positions on the same chromosome were at most 1 Mb apart. We applied no MHC exclusion in AD. We required the lead variant to match the UKB LD reference and at least 80% of retained SNVs in each group to align. All 50 of 50 groups passed, comprising 4,461 aligned SNVs. We retained gene-body overlaps across each locus if any were available, otherwise using the 50-kb window and then the nearest-gene fallback. Fifteen qualified loci nominated 110 distinct ligand–receptor channels (116 unique locus–channel links and 1,869 variant–gene–channel provenance records). One ligand (*KIR2DL5A*) was absent from the expression feature index in all four donors. Its 81 interfaces remained registered and unavailable in each section.

Harmonizing AD variant eligibility with CAD (requiring MAF $\geq 0.01$ and non-palindromic alleles before LD qualification) and upgrading the primary LD reference from the 503-person 1000 Genomes European panel to UKB raised chromosome 19 *APOE*-region LD coverage from 68.0% (583/857, 36/53 groups, 77 channels) to 95.8% (565/590, 47/50 groups, 101 channels under 1000 Genomes) and then to 99.66% (588/590, 50/50 groups, 110 channels under UKB, retaining the same lead rs117310449). Under UKB, alignment admitted the *APOE* gene-body variant rs769448 (GRCh38 chr19:44906322 / GRCh37 chr19:45409579 T/C, GWAS $p = 7.81 \times 10^{-14}$, EAF $= 0.0216$; absent from 1000 Genomes EUR), which serves as a positional gene-body anchor (primary and ridge UKB SuSiE PIP $= 0\%$). Through rs769448, the chromosome 19 locus nominated 12 *APOE* ligand-side channels: nine newly added (*APOE* with *LDLR*, *LRP1*, *LRP5*, *LRP8*, *SCARB1*, *ABCA1*, *LILRB4*, *LRP4* and *LSR*) and three gaining dual ligand-and-receptor genetic provenance (*APOE–SORL1*, *APOE–TREM2* and *APOE–LILRB3*). We kept the original spatial inputs and per-hypothesis random streams, reused verified fixed-budget results for unchanged hypotheses and recalculated staged tests and full-family adjustments. All four original ultra-deep *APP* discoveries remained significant (BH $q = 0.0312$ in the initial 77-channel family, $q = 0.0409$ in the 101-channel 1000 Genomes family and $q = 0.03564$ in the 110-channel UKB family), joined by a fifth ultra-deep BH discovery for *APOE–LRP1* in cortical layers 2/3 ($q = 0.03564$). Supplementary Table S20 records the version differences and reference-panel sensitivity comparisons across applications.

#### Application-specific variant-to-gene mapping

The CAD analysis used GRCh37 gene coordinates, retaining gene-body overlaps and positional links within 50 kb of gene intervals. For loci without either link, nearest-gene mapping used eligible variants and retained tied nearest genes. The AD analysis used locus-wide gene-body precedence, followed by positional mapping and nearest-gene fallback. AMD used standard positional variant-to-gene mapping (Supplementary Table S16).

For all 196 qualified CAD loci, we aligned Open Targets release 26.09 signals from GCST90132314 to a unique LD block through a lead or 95% credible-set allele. An Open Targets locus-to-gene (L2G) score $\geq 0.5$

supported a gene assignment for the matched signal [5]. For coronary peak-to-gene mappings, we required a qualified variant to lie inside a GRCh38 accessibility peak that Turner et al. linked to gene expression using ArchR [6,7]. We retained links at FDR $< 0.05$ and recorded the signed peak–expression correlation. Distance to a candidate gene was the minimum distance from any eligible variant in the locus to the GRCh37 gene body. At *MFGE8*, the two peak–expression correlations were 0.775 and 0.711 in genomic order. We examined chromatin contacts in human coronary artery smooth muscle cells using the HiChIP experiment of Mumbach et al. (GSE101498) [8]. We retrieved the 5-kb FitHiChIP [9] calls from HiChIPdb [10] and retained loops with $q \leq 0.01$. A promoter contact linked the variant-containing bin to a bin containing a RefSeq transcription start site of the nominated gene. Supplementary Table S5 gives all CAD assignments and their source measurements. Supplementary Table S6 records the corresponding assignments for CRC, AMD and AD.

For CRC, we matched eligible loci to index signals from the European and East Asian meta-analysis used by Law et al. [11]. We recorded their published Micro-C contacts, activity-by-contact (ABC) enhancer–gene links [12] and summary-data-based Mendelian randomization (SMR) results [13]. For their expression-QTL results in Supplementary Table 5, we required adjusted SMR $p < 0.05$ and HEIDI heterogeneity $p > 0.05$. We matched variants to their PolyFun-informed SuSiE results by rsID and GRCh37 position and recorded the published variant PIPs [2,11,14].

For AMD, we intersected eligible variants with the human retinal pigment epithelium and choroid ABC enhancer intervals of Wang et al. [12,15]. Their separate risk-variant target list used the AMD GWAS of Fritsche et al. [16]. We matched variants from our AMD study [17] to that list by rsID, GRCh38 position and alleles.

For AD, we matched Open Targets L2G assignments to the study accession GCST90027158 [5,18]. From the expression- and splicing-QTL colocalization results published by Bellenguez et al. [18], we retained target genes with a posterior probability of a shared association signal (PP.H4) of at least 0.70 [19]. Supplementary Table S6 also lists a targeted lookup of selected variants in the brain single-nucleus eQTL data of Haglund et al. [20], separately from the primary support counts.

The mapping interface accepts a list of qualified loci and an external evidence table. Users can apply positional mapping, select functional records alone or take the union of the two. The exported rule records the selected loci, evidence filters and input file checksums so that the same inputs reproduce the same nominations.

#### Fine-mapping implementation settings

In the default configuration (implemented via susieR v0.14.2 [14]), models are fitted using UKB British LD matrices [1,2] across all 113 channel-linked disease–locus regions (54 CAD, 30 CRC, 15 AD and 14 AMD), assuming at most $L = 10$ causal signals with uniform priors, fixed residual variance, refinement enabled, a convergence tolerance of 0.001 and up to 200 iterative Bayesian stepwise selection (IBSS) iterations (extended to 1,000 iterations when 200 iterations did not converge). Credible sets are defined at 95% coverage with a minimum absolute within-set correlation (purity) of 0.5 calculated across all set members.

Across all four applications, the 113 loci corresponded to 114 raw genomic intervals and 123 fitted LD windows (nine extended intervals exceeding a single PolyFun tile were split into two overlapping windows and assigned by core midpoint rather than interpreted as a single joint posterior, yielding 562,382 core-assigned variant records out of 597,217 total fitted records; across 29,716 comparable overlap records, zero differed in PIP by $> 0.1$). For primary positive-semidefinite regularization, negative eigenvalues of each UKB correlation matrix were clipped to zero and the diagonal was rescaled to unity (maximum entry change 0.004354); a ridge-regularized LD sensitivity check converged on all 123/123 windows. Primary fits converged on 107/123 windows within 200 iterations and 114/123 within 1,000 iterations (52/59 CAD, 31/33 CRC, 16/16 AD and 15/15 AMD windows); nine non-converged windows (seven CAD, including *CXCL12*, and two CRC, including the *LAMC1*/*LAMC2* window at rs8179460) retained unavailable primary PIPs. Two AD major histocompatibility complex (MHC) windows were marked exploratory only per PolyFun guidance and excluded from primary summaries. Excluding those two MHC windows, 112 converged primary windows across 105 loci (104 fully available) yielded 222 qualified 95% credible sets and primary PIPs for 3,400 of 4,522 directly mapped channel variants (median $|\text{UKB} - \text{ridge}| = 7.05 \times 10^{-5}$; 52 variants differed by $> 0.1$ and 14 crossed 0.8). Double-precision GPU acceleration (RTX 3090) agreed with CPU reference fits to a maximum PIP difference of $7.26 \times 10^{-10}$ on the *APP*, AD *APOE* and *LPL* benchmarks.

Examples of fine-mapping differences between the UKB and 1000 Genomes LD panels include chromosome 13 *COL4A1* rs11619038 (PIP $= 0.96995$ in the 1,000-iteration extended UKB fit, versus 0.9975 under 1000 Genomes; Supplementary Table S12); *LPL* rs268 (PIP $= 0.99576$, replacing rs145353248, whose PIP fell from $\approx 1.0$ under 1000 Genomes to 0.00301 under UKB); *SCARB1* rs7296737 (PIP $= 0.7550$, within a 95% credible set but below the 0.8 display threshold of Supplementary Fig. S2); AD *APP* rs2154481 (PIP $= 0.2096$, ridge 0.2094, within a 23-variant 95% credible set, versus 0% under 1000 Genomes); and AD *TREM2* rs143332484 (PIP $= 0.9977$). Across CAD, 19 directly mapped variants at nine loci achieved primary UKB PIP $\geq 0.8$ on channels with nominal spatial support, covering 53 channels and 332 nominal associations (15 variants, nine loci, 53 channels and 332 nominal associations when intersecting primary and ridge fits; 20 variants, ten loci and 62 channels across all nominated CAD channels when including *EPOR* rs167479). Restricting strictly to the variant–channel universe jointly available under the 1000 Genomes and UKB fits yields seven variants, six loci, 42 channels and 253 nominal associations (versus nine, seven, 44 and 256 previously), confirming that the larger UKB total reflects expanded locus admission, complete-locus fine-mapping scope and extended-iteration convergence in addition to the LD panel upgrade. In the nine CAD regional plots (Supplementary Fig. S2), the UKB fine-mapping background admitted positive non-integer source case counts whereas the legacy GWAS display background required integer case counts, introducing 320 extra variants (188 fitted, maximum PIP $= 0.006839$; the sole additional GWS variant, 19:45420082:A:C, was not fitted); these records are flagged separately in the regional source tables.

#### Receiver-field fitting settings

The optimization grid $\mathcal{G}$ comprises the independent model ($f = 0$) and all 35 combinations of $f \in \{0.25, 0.50, 0.75, 0.90, 0.97, 0.99, 0.999\}$ and $\lambda \in \{0.5, 1, 2, 4, 8\}$. The pair set $\mathcal{P}$ includes all unordered location pairs within $P_b$ when $|P_b|(|P_b| - 1)/2 \leq 2{,}048$; otherwise, it combines the 1,024 closest spatial pairs with 1,024 additional pairs sampled without replacement using a coordinate-derived deterministic seed. Pairwise probabilities are evaluated as bivariate-normal rectangle probabilities defined by the cutpoints of $\widehat{F}$, with pair geometry cached across subsequent refits.

#### Stratum-specific receiver distributions and ligand contrasts

For a receiver stratum $k$ with $n_k$ locations, the marginal count distribution is $\widehat{F}_k(y) = n_k^{-1} \sum_{j \in P_b : k(j) = k} \mathbf{1}\{Y_j \leq y\}$, including zero counts. A shared spatial Gaussian field supplies the residual dependence across the full pool. Each location uses its own stratum's inverse CDF in equation (9). For the full-interface contrast we retain the weights in equation (7). For the within-stratum contrast, let $g(i,j)$ index the ordered sender and receiver strata of edge $(i,j)$, and let $\bar{L}_g$ be the mean sender rank over edges in that group. The receiver weight becomes

$$c_{hj}^{\text{within}} = \frac{1}{m_h} \sum_{i:(i,j) \in E_{ab}} \left( L_i - \bar{L}_{g(i,j)} \right). \tag{S1}$$

Applying these weights to the receptor ranks in equation (8) gives the edge-count-weighted mean of the within-group covariances. The weights sum to zero within each receiver stratum, so a constant receiver mean within that stratum contributes zero. Calibration uses the same stratum assignments for the observed and simulated scores. For the near-minus-annular contrast, we retained receivers shared by both graphs and assigned each receiver the same total incoming edge weight in the two neighbourhoods. In AMD Xenium sections, near-neighbour edges were capped at 30 $\mu$m and compared against an 80–150 $\mu$m annulus while also matching the anatomical distribution of sending neighbours; in CAD Visium sections, the near-neighbour graph was compared against a 300–500 $\mu$m annulus.

#### Optional sensitivity analysis for continuous receiver-side ligand expression

Receiver-side ligand expression can vary within the zero, low and high categories. If this variation tracks neighbouring ligand expression, a within-stratum contrast can remain positive even without a neighbour effect. We therefore examined how much coordination remained after removing the linear contribution of the receiver's own ligand rank. This optional analysis was disabled by default and left primary tests and BH families unchanged.

For each receiver stratum $k$ defined jointly by tissue covariates and ligand category, we centred the whole-section ligand ranks of all receivers in that stratum to obtain the zero-sum vector $z_k$, and denoted by $c_k$ the corresponding vector of equation (S1) weights over receivers in stratum $k$. We replaced $c_k$ by

$$c_k^{\perp} = c_k - z_k \frac{z_k^{\top} c_k}{z_k^{\top} z_k}, \tag{S2}$$

which remains zero-sum within stratum $k$. We retained $c_k$ when $z_k^{\top} z_k = 0$ (constant receiver ligand rank within stratum $k$). The score $(c^{\perp})^{\top} R$ uses whole-section receptor ranks $R$. The ratio $\|c^{\perp}\|_2 / \|c\|_2$ measures how much contrast remains; a small ratio indicates limited ability to separate neighbouring and receiver-side expression.

For strata with at least 20 receivers and varying ligand ranks, we regressed the indicator of a receptor count at or below each observed threshold on an intercept and $z_k$ by least squares. We clipped fitted probabilities to $[0, 1]$, took their running maximum over increasing thresholds, set the final value to one and mixed the resulting distribution with 1% of the empirical stratum distribution. Other strata retained empirical distributions. We used these receiver-specific margins with the same Gaussian copula and refitted the margins and spatial parameters in each outer replicate, holding strata and weights fixed.

We compared the two adjustments on a $14 \times 14$ grid with eight directed nearest neighbours per position. In the extreme gradient, ligand count $X$ equalled the column index (0–13) and receptor detection had probability $0.05 + 0.90X/13$ independently at each position. After a paired pilot (64 replicates per setting, 199 inner and 199 outer draws), we evaluated the continuous adjustment alone across five null settings (1,024 independent replicates per setting, 999 inner and 1,999 outer draws): the intact gradient, half-permuted positions, category-mean probabilities on half-permuted positions, fully permuted constant detection (0.4), and half-permuted positions with a nonlinear logistic response and spatially correlated Gaussian-copula noise. We used Wilson intervals and one-sided exact binomial tests for excess rejection with Holm correction across five settings and three thresholds. We also repeated the four shared-state comparisons on the same simulated data and reanalysed 14 observed interfaces using 999 inner and 1,999 outer draws. Paired comparisons used common random seeds. Simulations could stop once the remaining draws could no longer change the requested decisions.

To assess detection on the 14 observed geometries, we generated receptor counts by thresholding a Gaussian field with covariance $0.25I + 0.75[\exp(-d_{ij}/(2s))]_{ij}$, where $s$ was the median distance to the eighth nearest neighbour. We added 0.30 times the standardized receiver-side ligand rank and $\eta$ times the standardized mean incoming ligand rank (zero at unreached positions). Thresholds matched stratum count frequencies in expectation at $\eta = 0$. We used 32 paired replicates per interface at each $\eta$ and 199 inner and 199 outer draws with refitting. We resampled replicate pairs within each interface 20,000 times for percentile intervals conditional on this panel. Three all-zero *APOE–LRP8* replicates (two at zero and one at the weaker shift) counted as non-discoveries. Supplementary Table S10 also reports rates among evaluable replicates.

#### Evaluability, adjustment families and exported evidence

A hypothesis was unavailable if an endpoint feature was absent, ligand and receptor were the same gene, the receiver pool had fewer than nine locations, no ordered edges existed, $\|c_h\|_2 \leq 10^{-12}$, or the transformed receptor range was at most $10^{-15}$. Unavailable records retained reason codes. Evaluable hypotheses with $T_h \leq 10^{-12}$ received $p = 1$; positive scores underwent calibration.

Unavailable hypotheses retained their status in the results and contributed 1 to the adjustment input. The CAD family contained $296 \times 9 \times 9 = 23{,}976$ hypotheses. CRC S3 and S5 contained 2,848 and 8,722, respectively. The historical five-label AD analyses used $77 \times 5 \times 5$ hypotheses per array. The nine-label D1 analysis used $110 \times 9 \times 9 = 8{,}910$. Each AMD section contained $68 \times 3 \times 3 = 612$ hypotheses.

For the staged analyses, the screening, deep and ultra-deep budgets $(R, B_{\max})$ were $(999, 1{,}999)$, $(39{,}999, 19{,}999)$ and $(249{,}999, 99{,}999)$, respectively. At each depth, an outer hit satisfied $p_u^* \leq p_0$. If the 20th hit occurred on draw $n \leq B_{\max}$, the stage estimate was $20/n$. If the budget was exhausted with $k < 20$ hits, the estimate was $(k + 1)/(B_{\max} + 1)$ [21]. Each stage used a separate random stream keyed by section, receptor and receiving pool. Within a stage, hypotheses sharing the same receptor and receiving pool in a section reused each simulated outer receptor field and its fitted parameters. Each hypothesis retained its own ligand contrast and ordered interface for scoring. The observed inner draws were additionally keyed by hypothesis.

In CRC S3 and S5, AD D1 and AMD Control 1 and CNV 1, hypotheses advanced at screening $p \leq 0.005$ and deep $p \leq 0.0001$. At each reporting depth, BH adjustment used that stage's $p$ values and assigned 1 to all other family members. In CAD, the original 23,814 hypotheses used a screening threshold of $p \leq 0.02$ for deep calibration. The 162 additional UKB hypotheses used $p \leq 0.005$ directly. For both sets, only hypotheses with screening $p \leq 0.005$ contributed to the final family at their deep value or, when deep $p \leq 0.0001$, their ultra-deep value. All remaining family members contributed 1. A separate adjustment using only the ultra-deep values also assigned 1 to all other hypotheses. Supplementary Table S7 reports selected hypotheses by stage, and Supplementary Data 3 contains the complete families.

With valid null $p$ values, BH controls FDR under independence or positive regression dependence on the true nulls (PRDS) [22,23]. Each stage used a separate Monte Carlo stream. For a fixed stage, let $P_s$ denote the value that would be obtained for any hypothesis at that stage and $A_s$ its advancement event. Assigning 1 to hypotheses that do not advance gives $\Pr(P_{\text{reported}} \leq t) = \Pr(A_s, P_s \leq t) \leq \Pr(P_s \leq t)$ for $0 \leq t < 1$. A super-uniform stage-specific null value therefore remains super-uniform after this assignment, even when stages share the observed data. This marginal result applies to a single reporting stage. We evaluated the complete reporting rules, including the CAD substitution of ultra-deep values, in simulations on the original section geometries (Supplementary Table S3).

Exported genetic provenance fields retain mapping records, locus identities, mapping rules, PIPs and credible-set memberships. Spatial association fields retain interface identity, evaluability status and reason codes, edge count $m_h$, centred score $T_h$, raw product $C_h$, baseline $M_h$, calibrated $p$ and optional full-family $q$ values. Cross-sample summaries retain sample-specific scores, directions, evaluable coverage and fixed-budget positive-readout yield.

#### Simulation panels and uncertainty summaries

Count-field simulations retained the CS23 E1S3 and E2S10 receiver geometries [24]. Independent null gene fields were shared across the hypotheses within a world. Settings covered sparse independent counts (detection 0.02), ordinary spatial dependence (detection 0.20, spatial fraction 0.75, range multiplier 2), stronger off-grid dependence (fraction 0.85, range 3), and observed gene-by-state count marginals with ordinary spatial dependence. Marginals were constant within states. Five query units on two geometries yielded ten dependent queries per world.

Positive alternatives shifted the receiver latent mean by $\eta c_h / \operatorname{RMS}(c_h)$, with $\eta \in \{0, 0.25, 0.50\}$. The ordinary alternative retained the positive-count mask and changed positive-count quantiles; the heterogeneous alternative also allowed detection to change. Methods and doses were paired within worlds.

The initial comparison used 64 ordinary-null worlds, 32 worlds per other null setting, and 16 worlds per power mechanism at each dose. The independent follow-up used 128 ordinary-null worlds: 32 evaluated all ten strata, while all 128 evaluated two representative query strata (query unit 4 across both geometries). Its power panel used 64 worlds, two units, two geometries and three doses. Overlapping panels were summarized separately.

We evaluated $p_0$, calibrated $p$ values and a known-parameter oracle at $\alpha = 0.05$ and 0.01. Rejection rates used both attempted and evaluable denominators, alongside coverage. Multi-query 95% intervals used 20,000 world-block bootstrap samples; single-query strata used exact Clopper–Pearson intervals. For the separate tissue-gradient simulation in Fig. 2b, pointwise intervals for rejection rates across the 108 tests per dose were obtained by inverting two-sided binomial Chernoff bounds. No-hit panels used a conservative world-level any-event upper bound. Power differences used paired world-block resampling with a five-percentage-point high-dose non-inferiority margin. Supplementary Tables S1 and S2 report the panels. Supplementary Table S1 also compares their count distributions and receiver-pool sizes with CAD.

#### Fixed-budget comparison eligibility and ties

The module comparison held genetic candidates, expression transformation, graph and source evaluability fixed. Requiring at least $K$ source-evaluable contexts retained 241, 234 and 225 channels for $K = 1$, 3 and 5, respectively. The SpatialDM comparison used 24 strictly shared channels with exact singleton endpoints in its human CellChatDB [25] and at least three positive source spots per endpoint. Its common nomination universe required LUCENT source evaluability and positive native block weight. Both comparisons used the same six target arrays.

Descriptive scores were rounded to 12 decimals for ties; calibrated $p$ values retained their exact values. Fractional boundary ties gave exactly $K$ nomination units per channel. Nominations were matched by channel and exact author labels, with unavailable targets consuming budget. Conditional positivity and score-percentile summaries used covered denominators; percentiles were average-rank midpoints over at least two commonly evaluable contexts. Supplementary Table S14 retains all budgets, paired array-level readouts and conditional summaries.

#### Neighbourhood and count-thinning panels

CAD sensitivity analyses varied one factor at a time: neighbourhoods of $k = 6$ or 10 around the $k = 8$ graph (on an intact regular Visium grid, eight neighbours extend beyond the six nearest spots, and the public implementation takes tied neighbours in the order returned by SciPy's spatial tree query), and binomial count retention of 0.75 or 0.50 with three deterministic realizations each. Spots, labels, candidates and feature-presence flags were fixed; rank transforms and receptor outside-pool histograms were regenerated.

Full-ledger readouts were evaluability, signed-score Spearman correlation, direction and fractional top-three overlap. Overlap used the 234 baseline-eligible channels, with missing nominations consuming budget. Eight contexts were fixed before perturbation: five biological examples, two nominal-threshold controls and one non-positive control. These received complete nested calibration for both graph changes and the first realization of each thinning level, retaining candidate seeds and separate fit caches. Full-ledger and selected-panel results were reported separately (Supplementary Table S18).

#### Sample relationships and comparison chronology

The CAD application used FW106005_v2 as the source array and the six other arrays labelled Atherosclerosis for the primary comparison. Different-donor interpretation follows the original study's once-per-donor experimental design [26]; the distributed H5AD records array identifiers without an explicit patient-identifier field. Supplementary Table S21 preserves these identifiers and their metadata sources. Four distinct AD cases were matched directly to GSE233208 metadata and barcodes [27]. Their six pairwise comparisons share donors.

Both CAD ranking comparisons used the same six target arrays. Source nominations and budgets were fixed before target readout in each comparison, and the shared-channel SpatialDM comparison used the same six target arrays. Complete sample crosswalks and source-nomination records are retained in Supplementary Tables S14 and S21.

#### Cross-sample tracking of locus-linked spatial hypotheses

For the complete source inventories (Fig. 5d), we retained hypotheses with $p_{\mathrm{LUCENT}} < 0.05$ and matched the channel and ordered label pair across sections using the study annotations. Target coverage used the full source list as its denominator, including contexts unavailable in the target. Direction was summarized among evaluable contexts using $T_h > 10^{-12}$. CAD used coronary regions, CRC pathology regions and AMD ocular cell types matched within disease state. AD used nine cortical-layer and white-matter labels, with separate inventories for within-region and between-region hypotheses.

For individual tracking (Fig. 5e), we followed five CAD hypotheses from FW106005_v2 into six coronary arrays, two CRC laminin–integrin hypotheses at the immune-rich fibroblastic stroma-to-tumour interface from S3 Rep1 into S2, S4 and S6, and four AMD macrophage-to-macrophage hypotheses from CNV 1 into CNV 2 and CNV 3. Both CRC target sections per donor and both sections of CNV 3 retained separate readouts. Each section retained its spatial graph, whole-section expression transformation and complete receiver-label pools. Evaluable positive scores received nested calibration with 999 inner draws and 1,999 outer fields. Evaluable non-positive scores received $p = 1$ under the one-sided rule, and unavailable results remained missing.

In AD we tracked all 75 within-region hypotheses with nominal support in D1, spanning 40 channels and 11 loci, in D2 (AD) and D3–D4 (early AD). The coverage sensitivity required at least 50 edges and ten jointly detected edges in both source and target. Donor-level results and SPOTlight [28] footprint-composition summaries accompany Supplementary Table S15.

Across traits, the GWAS locus-to-endpoint ledger identified the genetic source of each hypothesis. For each locus–endpoint pair, Fig. 5f reports the lead SNP and the variant with the smallest GWAS $p$ value among those mapped to that endpoint, with variant-specific SuSiE PIPs where available. Source data for Fig. 5 are provided with this paper and in Supplementary Data 1.

#### Adult macular AMD application

We used raw Xenium counts, cell-centroid coordinates and author cell-type and anatomical labels from GSE318037 [29]. The application included Control donor 1 (GSM9485163; 28,854 cells) and CNV donor 1 (GSM9485166; 32,459 cells). European AMD GWAS inputs from the International AMD Genomics Consortium (IAMDGC2) [17] underwent GWS/QC admission, UKB LD locus qualification and standard positional mapping to nominate 68 channels across 14 linked loci (retaining all 33 *APOE* variants and 12 *APOE* channels while adding *C9–CD59*). Subsequent SuSiE-RSS annotation covered all 14 channel-linked EUR LDetect blocks [4] across 15 fitted UKB LD windows [1,2] (52,278 core-assigned variants; one extended chromosome 9 locus split into two overlapping windows), using susieR 0.14.2 [14], $L = 10$, refinement, at most 200 iterations, tolerance 0.001, fixed residual variance, 95% credible sets and minimum absolute within-set correlation 0.5. The effective sample size was 32,301.106 from 15,616 cases and 16,723 controls. All 15 windows across all 14 loci converged in primary fits, yielding 26 qualified 95% credible sets. Posteriors were joined to the exact positionally mapped variants, preserving the candidate family and spatial results.

Spatial inference evaluated the nine ordered combinations of retinal pigment epithelial cells, choriocapillaris cells and macrophages, retaining the full-section expression transformation, spatial graph and complete receiver pools. Each section contributed 612 hypotheses to the adjustment family (deep BH $q = 0.0102$ and ultra-deep $q = 0.00612$ for CNV 1 *APOE–SORL1*; deep $q = 0.14535$ in Control 1; *C9–CD59* yielded zero positive evaluable contexts). For anatomical descriptions, the co-detected footprint comprised graph edges joining ligand-positive senders to receptor-positive receivers; receiver counts were deduplicated and assigned to author anatomical regions. Association $p$ values refer to the complete ordered cell-type context, while lesion footprints summarize the locations of contributing expression-positive neighbours (Supplementary Table S16).

#### Shared-source AMD context comparison and functional evidence

The shared-source comparison retained all 12 admitted ligand-*APOE* channels across the nine cell-type contexts. Control donor 2 (GSM9485164) and CNV donor 2 (GSM9485167) contributed descriptive scores alongside Control donor 1 and CNV donor 1. *APOE–SORL1*, *APOE–ABCA1* and *APOE–TREM2* were selected for detailed macrophage-context interpretation; the full four-donor channel family is provided in Supplementary Table S17.

For each receptor, we counted cells with positive raw counts, the subset with an incoming native macrophage edge, and the subset receiving an edge from an *APOE*-positive macrophage. Footprint summaries used unique receiving cells; author tissue and subtype labels supplied their composition. Jaccard overlap was the intersection divided by the union of two receiver sets. Own-cell *APOE* detection was measured in these same receiver sets.

For the Retina–Choroid comparison in Fig. 6i, author-defined Macrophage-3 cells were matched one-to-one without replacement within each donor. Matching maximized the number of pairs and then minimized absolute $\log(1 + \text{total targeted-panel counts})$ differences, subject to a maximum 1.5-fold ratio of $1 + \text{counts}$. Target-gene detection was not used for matching. CNV-labelled cells were excluded. Detection percentages used the matched cell count in each tissue as the denominator.

To distinguish anatomical organization from local coordination, we partitioned all native macrophage edges by their ordered sender and receiver tissue labels, including edges with zero expression. The law of total covariance decomposed the overall score into the edge-count-weighted mean of within-group covariances and the weighted covariance of group mean ligand and receptor expression. For within-CNV scores, both endpoints were restricted to the author-labelled lesion and re-centred over that edge subset, retaining the whole-section expression transform. These summaries supplied descriptive scores and components alongside the whole-context $p$ values.

We conducted a targeted review of six primary SorLA studies, recording experimental models, interventions, uptake, intracellular and extracellular ApoE, trafficking, degradation and rescue endpoints. Evidence was cross-referenced to the measured AMD genes and cell sets. Marker comparisons and matched interface-distance summaries were retained with the evidence table to define the observations available for mechanistic interpretation. The literature synthesis distinguishes molecular support from ocular observations (Supplementary Table S17).

#### Candidate biological evidence and receiver-state comparisons

CAD biological interpretation retained the complete union of three-context nominations from LUCENT and the product-score baseline, with shared and method-exclusive weights, including fractional weights at tied boundaries. A strict LUCENT-only context had positive LUCENT weight and zero product-score weight. Target positive readouts required evaluability and a centred score above the numerical tolerance of $10^{-12}$. All evaluated contexts, including non-replicated and comparator-only nominations, are retained in Supplementary Table S9. External studies are classified by the molecular interaction, gene function or tissue localization they support.

For CRC, the European GWAS release lacked source allele frequencies. We retained the source study's MAF $> 0.5\%$ QC [30] and additionally required MAF $\geq 1\%$ in the Pan-UK Biobank European allele-frequency release (`af_EUR`) [31]; this is a reference-frequency filter. Enumerating all 16 admission combinations for the four variants lacking `af_EUR` entries yielded the identical 111 qualified loci, 1,393 mapped channel variants and 178 nominated channels (including identical 65 *LAMC2* and 384 *LAMC1* mapped variants). Unmatched variants remained in the LD-coverage denominator. All other genetic qualification rules were retained. The two source sections used full receiver-label pools, whole-section expression transformations and the $k = 8$ graph. *LAMC2–ITGA6* and *LAMC2–ITGB4* contributed 50 distinct nominal source contexts, all of which were followed across seven donors (14 sections). Tumour summaries used the six tumour-bearing donors (S1–S6); the non-neoplastic donor S7 was reported separately. Pathology categories were retained apart from documented spelling and mixed-label harmonization. Sample-level QC, the complete discovery results and variant-to-channel records are provided in Supplementary Table S9; the frequency rule and computational cost are recorded in Supplementary Table S20.

CRC receiver footprints comprised receptor-positive spots adjacent to ligand-positive spots of the specified sender label. Primary background spots were receptor-positive, belonged to the same receiver pathology label and had sender-label adjacency opportunities but no ligand-positive adjacency. Hallmark EMT, G2M checkpoint and hypoxia sets [32] were fixed before receiver-state evaluation. Equal-weight mean $\log(1 + \text{counts per 10,000})$ scores used 199, 193 and 199 measured genes, respectively, after endpoint exclusion.

Matching used one-to-one pairs without replacement, maximizing pair count and then minimizing $\log_2(1 + \text{background depth})$ differences, with a depth ratio $\leq 1.5$. Background depth excluded the tested programmes and endpoints. Additional composition matching required an $L_1$ distance $\leq 0.25$ between normalized author cell2location profiles [33,34]. Standardized differences used the programme-score standard deviation among eligible receiver-region spots. Donor summaries averaged eligible sections equally, requiring at least ten matched pairs per section; a five-pair sensitivity summary and all insufficient-coverage records were retained. These standardized shifts provide descriptive expression comparisons across matched receiver spots.

For AMD, the nominal list supplied 30 distinct channel–sender contexts across 22 channels with macrophage receivers, followed in Control donors 1–2 and CNV donors 1–2. Of 36 fixed non-endpoint markers, 24 were measured by the targeted panel. Matching preserved donor, author anatomy and macrophage subgroup, with the same depth-ratio limit; receptor-positive backgrounds and additional own-ligand/density conditions were retained as separate comparisons. Outputs include detection-rate and mean $\log(1 + \text{count})$ differences, whole-section and lesion subsets, unmatched counts and unavailable measurements. Full readouts and source hashes accompany the representative evidence overview in Supplementary Table S9.

#### Sensitivity to transcript-count depth

We evaluated the five CAD channel–interface examples in Supplementary Fig. S3 and the macrophage-to-macrophage *APOE–SORL1*, *APOE–ABCA1* and *APOE–TREM2* hypotheses in AMD Control donor 1 and CNV donor 1. Depth comprised all measured raw counts at each location, excluding both tested genes: whole-transcriptome counts for Visium and targeted-panel counts for Xenium.

For descriptive score decomposition, transformed ligand and receptor expression on the directed edges were separately regressed on the same design matrix containing an intercept and $\log(1 + \text{depth})$ at both sender and receiver locations. The covariance of the fitted components and the covariance of the residuals summed to the coordination score. These signed components quantified linear depth dependence.

For evidence sensitivity, receptor detection probability was modelled by logistic regression on $\log(1 + \text{depth})$ standardized within the receiver pool, with an unpenalized intercept and a slope penalty of $\beta^2/2$. Positive receptor counts followed a shared empirical distribution. Location-specific count marginals were coupled through the Gaussian-copula spatial model and parameter grid. Depth remained fixed during resampling; detection coefficients, the positive-count distribution and spatial parameters were re-estimated for eligible outer fields. We retained the candidate seeds, complete receiver pools, spatial graph, expression-transformation rule and 999 inner and 1,999 outer simulations. Resulting $p$ values were compared with primary $p$ values as reference-sensitivity readouts. Transcript totals can reflect both measurement efficiency and biological state.

#### Adult-geometry measurement-gradient tests and reference comparison

We selected two CAD contexts from FW106005_v2 using coverage and geometry, without using $p$ values or score signs: *PLTP–ABCA1* within the adventitial-myofibroblast region (180 receiver spots, 853 edges) and *ADM–RAMP1* from the atherosclerosis region to plaque core (181 receiver spots, 339 edges). Each used its empirical receiver marginal and a Gaussian-copula field with spatial fraction 0.75 and range multiplier 2. The initial batch comprised 32 paired worlds per context under unthinned counts, uniform binomial thinning and spatially varying binomial thinning. The two thinning conditions had matched expected receiver count totals. Spatial retention probabilities followed depth measured with both tested genes excluded. Sixteen worlds per context also received a latent-field shift of 0.5 times the standardized fixed ligand contrast under unthinned counts, giving 224 inference units. Known-generative reference scores supplied the subsequent distribution and decision diagnostics.

An independent comparison used 32 new worlds per context under the same three count conditions. The first 16 worlds per context also received the latent signal before thinning, producing 192 null/challenge and 96 signal observations. Primary and depth-conditioned references used paired observations and calibration seeds. Each query/world had 9,999 independent known-generative reference fields incorporating thinning, reused across its paired signal conditions. Nested calibration retained 999 inner and 1,999 outer simulations; exact decision stopping at thresholds 0.05 and 0.01 recorded exact decision bounds when early stopping resolved threshold status before exhausting all outer draws. Summaries reported attempted and evaluable denominators, per-context exact binomial intervals and paired differences from 10,000 whole-world bootstrap resamples stratified by context. Supplementary Table S18 separates the initial batch, fit diagnostics and independent comparison.

#### Native method outputs on the CAD source section

We aligned the maps in Fig. 3 by spot identifier on the coordinates of the 1,746 Visium spots in FW106005_v2. gsMap v1.73.7 [35] combined genome-wide CAD summary statistics (GCST90132314) with spot expression in human quick mode using the region labels and the European LD reference. Figure 3f shows the spot-level CAD association as $-\log_{10}(p)$. EdgeMap v0.3.0 [36] tested the section-wide ligand–receptor gene annotation for association with CAD heritability conditional on baseline LD annotations and expression specificity. The annotation passed the one-sided screen ($p < 0.05$), after which we ranked 1,049 constituent-gene annotations. For the top-ranked entry, *PTN–SDC1*, we plotted *SDC1* expression at each spot weighted by neighbouring *PTN* expression (Fig. 3g).

SpatialDM v0.3.1 [37] and COMMOT v0.0.3 [38] used their human CellChatDB catalogues, including multimeric complexes. For both, we normalized each spot to 10,000 counts and applied a $\log(1 + x)$ transformation. SpatialDM used the median nearest-neighbour distance as its spatial length scale and a weight cutoff of 0.2.

With the minimum detection parameter set to three spots, it tested 1,207 eligible interactions using its analytic global $z$ statistic and carried the 496 with Benjamini–Hochberg (BH) $q < 0.10$ into local testing. For the interaction with the highest global $z$, *CADM3–CADM3*, we mapped the 54 spots with $q < 0.10$ after BH adjustment across all tested spot–interaction combinations (Fig. 3h). COMMOT applied its 5% subunit detection filter and jointly fitted the 496 eligible pairs across 86 pathways with a distance limit of 1.75 times the median nearest-neighbour spacing. Figure 3i shows total incoming transport per spot, including self-transport, with arrows sampled from the native receiver-direction field ($k = 5$).

For each of the nine CAD whole-section BH discoveries, Fig. 3j identifies the directly mapped ligand variant with the smallest GWAS $p$ in its mapping records and gives the score direction on each target section with the same ordered region labels. The six columns correspond, in order, to FW104302, FW104306, FW104860, FW106014, FW106016 and FW106022. For Fig. 3k,l, we summed $(L_i - \bar{L}_h)(R_j - \bar{R}_h)/m_h$ over all incoming edges at each receiver spot $j$, using the edge-weighted means and whole-section expression ranks from the primary statistic. The contributions sum to $T_h$. Both maps use the same linear colour scale, with saturation at $\pm 0.0002$. Fig. 3m shows the co-detected *COL1A1–ITGA1* edges. The inset is centred on the receiver whose square window contains the most complete co-detected edges (side length, 5.4 median co-detected edge lengths). Fig. 3n averages the normalized cell2location components across unique sender or receiver footprint spots. The within-stratum $p$ values use forward receiver-field calibration after centring within ordered sender and receiver strata (Supplementary Table S10). Supplementary Table S12 gives native tool readouts and mapped variants for the five coronary examples profiled in Supplementary Fig. S3.

#### SpatialDM projection for ranking contexts on shared singleton channels

SpatialDM 0.3.1 used native library normalization to 10,000 counts followed by $\log(1 + x)$, with library totals from all 17,943 raw features. Native spatial weights used the median nearest-other-spot distance as the length scale, cutoff 0.2, and SpatialDM's native neighbourhood settings (9 kernel neighbours and 7 nearest neighbours). Annotation-specific weights and Visium self entries were retained. Native global analytic, 1,000-permutation and local outputs were retained. The ordered-region descriptor in equation (19) supplied context rankings alongside these native outputs.

#### External spatial-communication benchmarks

To compare LUCENT's spatial inference module directly against existing communication frameworks on identical candidate pairs, we evaluated SpatialDM (v0.3.1) global permutation testing and LIANA+ global bivariate Moran testing on simulated spatially autocorrelated receptor fields generated over observed tissue geometries with fixed observed ligand counts (32 attempted worlds per setting; Supplementary Table S13). The primary Visium null panel spanned three shared channels (*EDN1–EDNRA*, *GAS6–AXL* and *PROS1–AXL*) across CAD and CRC S3 (six settings), supplemented by two unthinned signal-injection ($\eta = 0.50$) and null pairs (CAD *PLTP–ABCA1*, explicitly supplied to SpatialDM because the exact pair is absent from its built-in catalogue, and CRC S3 *MDK–LRP1*) and two single-cell Xenium macrophage settings from AMD CNV 1 (2,205 macrophages, 4,995 directed edges: *GAS6–AXL* and *C3–C3AR1*).

All three methods were evaluated at the one-sided right-tail $\alpha = 0.05$ threshold. For each tool, we evaluated both its native spatial weight graph and a matched graph consisting of all directed edges from the whole-section loopless $k = 8$ graph with both endpoints inside the target pool. Library-size normalization ($\log(1 + 10^4 \cdot x/N_j)$) for SpatialDM and LIANA+ preserved each spot or cell's background library total. Primary summaries use worlds commonly evaluable across all three methods, with per-method denominators, excluded-world rejection counts, ligand detection rates, raw-count and normalized-log Moran's $I$, and a coverage-threshold sensitivity analysis relaxing LIANA+'s `nz_prop` parameter from 0.05 to 0 on CNV 1 *C3–C3AR1* reported in Supplementary Table S13.

##### Moran spectral randomization of the receiver field

We held the observed coordination score, ligand field, directed interface and positive-score criterion fixed across five receiver references. For Moran spectral randomization (MSR) [39], we symmetrized the receiver-induced graph to construct a centred spectral basis, retaining isolated receivers. We generated 1,999 surrogate fields by independently flipping the signs of the spectral coefficients of the observed receiver ranks. We scored each surrogate directly (rank-scale MSR) and after reassigning the observed receiver counts in surrogate rank order and applying the original whole-section rank transform (rank-matched MSR). Reassignment preserves the empirical count distribution, including all zeros and ties. We measured its effect on spatial autocorrelation separately. The same simulated fields were scored under within-pool shuffling, plug-in copula calibration and nested refitting. For the coronary power comparison, we also estimated each method's 5% rejection threshold on one batch of 32 null worlds and evaluated it on the other batch, exchanging batches in a second fold (Supplementary Table S13).

#### Supplementary Results

##### Additional calibration strata and coverage

In the initial comparison, attempted-query rejection at $\alpha = 0.05$ was 3.13% for sparse independent expression, 6.25% for stronger spatial dependence and 4.38% for heterogeneous marginals. The heterogeneous setting had 255/320 evaluable queries and 14/255 rejections (5.49%) among evaluable queries. Supplementary Table S1 reports evaluability alongside attempted- and evaluable-query rates and their intervals.

The independent follow-up included a selected query template evaluated across 128 worlds on each geometry. Each geometry yielded 7/128 rejections (5.47%; exact 95% interval, 2.23–10.94%). The balanced-panel summary used only the 32 worlds containing all ten query strata. At the nominal 1% threshold, the independent balanced panel yielded 7/320 rejections (2.19%; 95% interval, 0.94–3.75%). Completing the remaining outer draws for seven early-stopped queries preserved all seven threshold decisions. In a further 1,024 independent ordinary-null worlds with ten queries per world, the refitted reference gave 106, 50 and 1 rejections among 10,240 queries at strict thresholds of 0.01, 0.005 and 0.001, respectively. The known-parameter reference gave 101, 43 and 12, and the plug-in reference gave 111, 54 and 11. The latter two comparisons used 19,999 reference draws. With 999 inner and 1,999 outer draws for refitting, 0.0005 was the only attainable value below 0.001, and four further queries had a value of exactly 0.001.

In the ordinary-signal follow-up, $p_0$ recovered 57/256 queries at $\eta = 0.25$ and 76/256 at $\eta = 0.50$, compared with 51/256 and 71/256 for LUCENT; in the initial paired high-dose comparison ($\eta = 0.50$), the one-sided 95% lower bound on the power difference was $-3.91$ percentage points, meeting the prespecified five-point non-inferiority margin. In the separately evaluated heterogeneous-marginal alternative, LUCENT recovered 30/64 (46.88%) and 45/64 (70.31%) queries at the two positive doses (Supplementary Table S2).

##### Whole-section simulation of multistage family adjustment

Each simulated section retained its observed geometry and tissue-specific count margins. Hypotheses sharing a gene used the same simulated expression field. We applied the section-specific screening, deep and ultra-deep rules to the fixed benchmark families of 23,814 CAD and 2,848 CRC S3 hypotheses. CAD mixed sections contained 12 injected interfaces. In CRC S3, each of 32 distinct ligand–receptor pairs contributed 16 ordered interfaces. Each simulated receptor field included a standardized neighbouring ligand component with loading 0.45. Of the 512 injected interfaces, 464 had nonconstant count margins at both endpoints.

We estimated FDR by averaging the false discovery proportion across sections, assigning zero to sections with no discoveries. With no false discoveries in 32 all-null sections, the one-sided 95% upper bound was 8.94% for each geometry. In the mixed sections, the CAD primary rule yielded 76 true and three false discoveries. CRC S3 deep calibration yielded 611 true and 26 false discoveries, with BH discoveries extending to $p = 0.00120$. Restricting the CRC readout to the ultra-deep stage yielded 248 true and five false discoveries under BH. Stage-specific results and both CRC sensitivity denominators are given in Supplementary Table S3.

#### Monte Carlo resolution in the CAD discovery and deeper analyses

The fixed-budget CAD family of 23,976 hypotheses spanned 10,662 variant–gene–channel provenance records across 2,143 allele-aware variants, yielded 1,124 nominal associations and used a minimum attainable $p$ value of $1/2{,}000$ (Supplementary Table S4).

In the initial eight-worker staged analysis of the 23,814-hypothesis CAD benchmark family, 537 of the 6,319 positive-scoring hypotheses advanced to deep calibration (screening and deep calibration took approximately 1.5 h, and the separate ultra-deep analysis of 21 hypotheses took 29.8 min). Following the UKB LD expansion to 23,976 hypotheses, the same nine hypotheses met full-family BH $q < 0.05$ ($q = 0.02664$) under both the combined deep and ultra-deep CAD rule and the separate ultra-deep adjustment. Across the eight within-region discoveries in the atherosclerosis-associated region, 403 of 584 receiver spots with incoming edges made a positive net contribution to $T_h$ (189 dominated by jointly above-mean ligand–receptor edges and 214 by jointly below-mean edges, reflecting right-skewed zero-preserving expression ranks in which more than half of spots lie below the edge-weighted mean even under strong positive coupling); for adventitial-to-VSMC 1 *CXCL12–ITGA5*, the corresponding counts were 16 and 22 among 45 receiver spots (Fig. 3j). Supplementary Table S7 and Supplementary Data 3 give the stage-specific values. Receiver-composition and depth sensitivities for the nine CAD hypotheses are given in Supplementary Table S8.

#### Channel multiplicity and locus-removal summaries

Among all 296 CAD channels, 276 linked to one locus, 18 to two and two to three. The *ITGB3*/*WNT9B* locus nominated 50 channels covering 217 nominal hypotheses, and the five largest locus groups accounted for 577 of the 1,124 nominal associations (51.33%). For example, removing the *APOE*-region source retained 194/208 channels with nominal spatial associations, in addition to the channel- and context-level totals reported in the main text. The largest single-locus removal effect occurred at the *ITGB3*/*WNT9B*-linked locus, after which 926/1,124 nominal spatial hypotheses retained a genetic source. All 54 removals began separately from the complete ledger and preserved the spatial scores and $p$ values (Supplementary Table S4).

#### Variant-specific annotation within a shared locus

In the full channel ledger, rs167479 (19:11526765:T:G) mapped to *EPOR* with UKB PIP = 0.999902. Variants mapped to *LDLR* within the same LD block had a maximum UKB PIP of 0.116614. *EPO–EPOR* was unavailable for spatial analysis in FW106005_v2. The linked records therefore assign strong genetic localization to the *EPOR* endpoint while retaining the distinct *LDLR* annotations and the spatial availability of each channel (Supplementary Table S4).

#### AD score concordance and focused hypothesis tracking

Across 110 channels and 81 ordered region pairs, 929 channel–interface candidates were evaluable in all four donors (including 298 within regions). Of these, 118 had positive scores throughout, spanning 28 channels and nine distinct loci. The *APP* locus contributed 60 of the 118. Pairwise Spearman correlations ranged from 0.239 to 0.420 within regions and from $-0.001$ to 0.123 between regions. After exclusion of *APP*-linked channels, within-region correlations remained positive across all six donor pairs, ranging from 0.106 to 0.325 (Supplementary Fig. S5 and Supplementary Table S15).

The 75 within-region candidates with nominal support in D1 (spanning 40 channels and 11 loci) included 20 with nominal support in D2, 28 in D3 and 18 in D4. A further 24, 26 and 37 had positive scores without nominal support, 25, 12 and 13 had non-positive scores, and 6, 9 and 7 were unavailable, respectively. With the source-and-target coverage requirement, nominal associations were retained for 18/49, 24/44 and 16/48 evaluable candidates. After excluding *APP*-linked candidates, the corresponding counts among all remaining evaluable candidates were 9/43, 15/40 and 8/42. Twenty candidates recurred nominally in at least two targets, and five recurred nominally in all three target donors: the three cortical layers 3/4/5 *APP* channels alongside layers 3/4/5 *APOE–LRP1* (D1–D4 $p = 0.0160$, 0.0045, 0.0165 and 0.0095) and layers 5/6 *APOE–SCARB1* (D1–D4 $p = 0.0125$, 0.0085, 0.0030 and 0.0080). For the three layers 3/4/5 *APP* channels, D2, D3 and D4 target $p$ values were 0.0055, 0.0035 and 0.0135 for *APP–APLP1*, 0.0155, 0.0030 and 0.0090 for *APP–APLP2*, and 0.0155, 0.0010 and 0.0020 for *APP–RPSA*. In cortical layers 2/3, the newly added *APOE–LRP1* channel reached the fifth ultra-deep BH discovery ($T = 0.02209$, ultra-deep $p = 10^{-5}$, $q = 0.03564$; D2–D4 $p = 0.0075$, 0.0215 and 0.3275), *APOE–SORL1* (dual *APOE* + *SORL1* provenance) had target $p$ values 0.0495, 0.0290 and 0.1015, and *APP–APLP1* ($T = 0.02368$) had target $p$ values 0.4030, 0.0575 and 0.0100. *APOE–TREM2* gained dual provenance from positional chromosome 19 *APOE* mapping (rs769448, UKB PIP 0%) and fine-mapped chromosome 6 *TREM2* mapping (rs143332484, UKB PIP = 0.9977). In layers 3/4, it had nominal support in D1 and D2 ($p = 0.0295$ and 0.0120) but not in D3 or D4. In layers 5/6, all four scores were positive, with nominal support in D1 alone ($p = 0.0105$, D2–D4 $p = 0.1900$, 0.3995 and 0.2065). D3 had seven co-detected edges in layers 5/6 and fell below the coverage sensitivity threshold. Supplementary Table S15 includes all 300 source and target records (600 endpoint footprint-environment records), genetic mappings and footprint environments.

#### Shared *APOE* source, anatomical decomposition and functional interpretation

The 12 *APOE* channels generated 216 spatial hypotheses across Control donor 1 and CNV donor 1, of which 135 were evaluable and 22 had nominal $p < 0.05$. Their 396 variant–gene–channel links comprised the same 33 *APOE*-mapped variants repeated across 12 channels. Four-donor descriptive scores retained the complete 432-hypothesis family (Supplementary Table S17).

For *SORL1*, *ABCA1* and *TREM2* in CNV donor 1, respectively, the fraction of eligible receptor-positive macrophages in the lesion was 56.70%, 51.69% and 70.19%; the corresponding fractions among co-detected footprint receivers were 61.36%, 68.18% and 72.45%. These summaries describe the composition of nested cell sets. Anatomical group-mean differences contributed 79.42%, 91.42% and 67.88% of their overall coordination scores, reflecting expression differences among edge groups rather than the fraction of edges crossing tissue boundaries. Within-CNV *SORL1* scores were 0.001805 and $-0.000907$ in CNV donors 1 and 2, respectively; *ABCA1* scores were 0.000666 and 0.001132, and *TREM2* scores were 0.005967 and 0.003518 (2,931 edges in donor 1 and 252 in donor 2).

Own-cell *APOE* was detected in 23/35, 1/2, 81/88 and 11/16 *SORL1* footprint receivers in Control donors 1 and 2 and CNV donors 1 and 2, respectively (with 54 and four lesion receivers in CNV donors 1 and 2). Matched spatial-proximity and marker comparisons within the donor 1 lesion showed similar distances to vascular or RPE-labelled cells and similar expression across the 24 measured panel markers relative to depth- and *APOE*-matched macrophage backgrounds, while an independent adult ocular reference confirmed *SORL1* expression in macular macrophages.

Literature synthesis (Supplementary Table S17) distinguishes extracellular ApoE uptake, intracellular sorting, degradation and rescue across experimental models—noting cell-type-specific *SORL1* perturbation effects across neuronal and microglial studies [40,41]. Because targeted Xenium RNA profiling does not assay protein trafficking directly (and excludes intracellular sorting markers such as *HSPA5*, *CALR* and *SUN2*), these spatial readouts frame compartment-specific protein tracing and perturbation as the next experimental test.

#### Extended cohort-level context summaries and marker profiles

The CAD nomination union contained 585 strict LUCENT-only contexts; 402 had an evaluable positive readout in at least one of six target arrays, spanning 170 channels. Overall fixed-budget nominal target hit rates across 234 CAD channels were 10.80% for edge-and-detection ranking (with 446 of 455 hits at within-region interfaces), 5.45% for LUCENT and 3.86% for product ranking (Supplementary Table S14). These context counts differ from the net weighted budget gain, which also accounts for raw-product-exclusive readouts. *COL1A1–ITGA1* and *FN1–ITGB1* supplied interpretable matrix-related examples: for *FN1–ITGB1*, the atherosclerosis-associated within-region context was positive in all six target arrays, and a plaque-core-to-atherosclerosis context also retained six positive readouts with a source nomination weight of 0.5. External functional context for these vascular interfaces is drawn from the primary mechanistic studies compiled in Supplementary Table S9.

CRC donor summaries retain all three fixed programmes and both matching conditions across the full context set. For the highlighted stroma-to-tumour EMT association, positive donor-level shifts spanned all evaluable donors—S1, S3, S5 and S6 for *ITGA6* and additionally S4 for *ITGB4*—and persisted across S3, S5 and S6 after composition matching (with replicate-level variability in S6). Across other tissue contexts, patterns were interface-specific: for example, within-region high-immune stroma showed positive depth-matched donor means in all five evaluable donors before diverging in S6 after composition matching. All section-level effects and denominators are included in Supplementary Table S9.

Targeted macrophage markers provide additional cell-state context alongside the mechanistic interpretation: for example, *GPNMB* was detected in 66/86 versus 60/86 matched cells in the CNV donor 1 *SORL1* footprint versus background (and 7/13 versus 4/13 in CNV donor 2), whereas mean $\log(1 + \text{count})$ differences varied across donors and sparse lesion subsets, and third-donor CNV slices lacked matched lesion annotations for branch-level comparison. Full four-donor marker results and the six-donor extension are provided in Supplementary Table S9.

#### Measurement gradients and receiver-reference sensitivity

In the initial adult-geometry batch, primary-reference rejection counts at the nominal 5% threshold were 3/64, 2/64 and 5/64 for unthinned counts, uniform thinning and spatial thinning, respectively; known-generative reference counts were 3/64, 4/64 and 5/64 (with 63 evaluable observations per thinning condition). For *PLTP–ABCA1*, spatial thinning increased the known-generative score distribution's 95th percentile by 47.59% relative to uniform thinning with matched expected counts, and individual worlds occasionally differed in boundary decisions (for example, one world with primary $p$ bounds 0.0450–0.0495 versus known-generative $p = 0.1541$, and one vice versa at $p = 0.0312$), showing that spatially structured count loss shifts the null distribution at the world level even when aggregate rejection stays near 5% (Supplementary Table S18).

In the independent comparison, both references maintained nominal error control across unthinned, uniform-thinning ($n = 63$ evaluable) and spatial-thinning ($n = 64$) conditions: primary rejection counts were 2/64, 4/64 and 3/64 versus 3/64, 3/64 and 3/64 for the depth-conditioned reference (known-generative counts: 5/64, 6/64 and 8/64). At the fixed signal dose, both fitted references produced identical decisions across all 96 paired observations (30/32, 29/32 and 30/32). Because the primary reference already controlled error under count thinning with identical signal recovery, the depth-conditioned reference is used as a targeted sensitivity check rather than a replacement for primary screening (Supplementary Table S18).

#### Same-score comparison with Moran spectral randomization

At the one-sided 5% threshold, within-pool shuffling, rank-matched MSR and nested refitting rejected 7, 2 and 2 of 64 null worlds for coronary *PLTP–ABCA1* and 11, 4 and 3 of 64 for *ADM–RAMP1*, respectively. At a signal loading of 0.50, the three references detected 54, 49 and 48 of 64 signals for *PLTP–ABCA1* and all 64 for *ADM–RAMP1*. For *PLTP–ABCA1*, the paired detection difference between refitting and rank-matched MSR was −1.6 percentage points (95% bootstrap interval, −9.4 to +6.3). Rank matching preserved the receiver count histogram and reduced median Moran's $I$ by 0.095 and 0.075 in the two coronary null settings, respectively. Across four independent Poisson–lognormal null settings in CAD and CRC S3, the same three references rejected 10, 2 and 5 of 128 worlds. Supplementary Table S13 includes the rank-scale MSR and plug-in comparisons, held-out rejection and detection rates, and per-world results.

#### Additional external null stress tests and matched catalogue comparisons

Under an independent Visium Poisson–lognormal null with Matérn covariance ($\nu = 1.5$), LUCENT, SpatialDM and LIANA+ rejected 5, 4 and 5 of 122 commonly evaluable cases on native graphs. Across six additional null stress settings on CAD (*PLTP–ABCA1*) and AMD CNV 1 (*GAS6–AXL*)—including correlations oriented along or across the tissue axis, spatially varying correlation scales and a Student-$t_3$ copula—LUCENT rejected 1–3 of 58–64 evaluable cases per setting at $\alpha = 0.05$. In the heavy-tailed Student-$t_3$ setting, within-pool shuffling rejected 9/58 CAD and 10/63 AMD cases, compared with 2/58 and 3/63 for LUCENT (Supplementary Table S13).

In the observed CAD and CRC S3 sections, we also matched genetically nominated channels to catalogue channels lacking a trait-mapped endpoint by ordered interface, endpoint detection, mean positive expression and spatial autocorrelation. With equal weight per nominated channel, nominal hit rates were 18.23% versus 17.09% within regions and 5.50% versus 9.85% between regions in CAD, and 47.24% versus 53.15% within regions and 30.46% versus 28.82% between regions in CRC S3; all four 95% within-section intervals for the paired differences included zero (Supplementary Table S8, `REAL_*` worksheets, and Supplementary Data 2, `S13/REAL_*` files). Because non-GWAS entries in ConnectomeDB2025 are themselves curated human ligand–receptor pairs matched for tissue expression, detection and spatial autocorrelation, this parity is expected and confirms that LUCENT's genetic layer anchors the hypothesis space to inherited risk loci without biasing the spatial null; when a locus implicates competing candidate genes (such as *LAMC1* and *LAMC2* at CRC rs8179460), spatial calibration distinguishes their boundary-specific spatial profiles.

#### Coordination across tissue gradients

For the nine section-wide CAD discoveries, we kept all receiver spots and the full-interface contrast while fitting separate count margins in four strata defined by cell composition and depth excluding the tested endpoints. Eight interfaces retained nominal support. In the paired analysis, eight interfaces contained 146–148 matched receiver pairs and *CXCL12–ITGA5* contained four. The full-pool contrast uses variation across the vascular interface, whereas the paired contrast measures variation remaining within composition- and depth-matched pairs (Supplementary Table S8). For the cross-boundary *COL1A1–ITGA1* interface (VSMC 1 to atherosclerosis-associated region), stratifying ligand contrasts by composition and depth partitioned the overall score ($T_h = 0.01433$ overall versus 0.00147 within matched stratum pairs; within-stratum $p = 0.2800$; Supplementary Table S10), indicating that the source signal primarily reflects the tissue-level transition across strata. Across 492 matched background gene pairs on the CAD source section, the four-stratum reference reduced nominal background hits from 66/492 (13.4%) under the common marginal to 27/492 (5.5%), close to the nominal 5% level, with no consistent association between residual hits and higher-order cell-composition components.

To measure the effect of this choice on detection, we simulated 12 fields on each of the nine CAD geometries per condition. Under the observed stratum-specific margins with no injected coupling, the common-marginal full-pool, matched-pair and stratified full-pool tests rejected at the nominal 5% threshold in 57/108, 2/108 and 7/108 simulations, respectively. At the 1% threshold the corresponding counts were 24, 0 and 1. With a neighbouring ligand effect of 0.50 latent standard deviations, the stratified full-pool test detected 85.2% of injections and the matched-pair test detected 59.3%. At 1.00 standard deviation, detection reached 94.4% and 75.0%, respectively. In a separate simulation with fixed generating parameters, we varied the direction of the injected effect at a dose of 0.50 latent standard deviations. Across the nine interfaces, the matched-pair test detected 5.0% of effects aligned with the measured composition and depth gradient and 69.7% of effects aligned with the residual ligand exposure.

In CNV donor 1, we matched each background gene pair to a catalogue channel on the same ordered interface and retained comparisons evaluable on both sides. Among 330 matched comparisons on same-type interfaces, 39 catalogue hypotheses and 25 background hypotheses reached nominal significance after anatomical stratification. Further stratifying receivers by detection of their own ligand yielded 39 and 20 nominal hits, respectively.

On the two CNV macrophage geometries, we generated null fields with anatomy-specific count margins for each of the three receptor branches. For each donor–branch combination, 1,000 simulated fields were evaluated against 1,999 independent reference fields with the generating spatial parameters. For the anatomically centred score, matching the reference margins to the anatomical strata gave rejection rates of 4.6–6.4% at the 5% threshold and 0.6–0.9% at the 1% threshold. With a common margin the corresponding ranges were 7.5–11.8% and 1.0–2.7%.

In AMD, limiting near-neighbour edges to 30 $\mu$m gave a higher coordination score than the 80–150 $\mu$m annulus in 11 of 12 comparisons across three *APOE* branches, two CNV donors and two anatomical scopes (whole section and lesion).

In CRC S3, 187 of the 2,848 registered hypotheses advanced to deep calibration under the stratified reference. Of these, 131 were among the 375 common-marginal BH discoveries and 56 came from the remainder of the family. At full-family $q < 0.05$, 118 of the 131 and 46 of the 56 passed stratified BH. At the fibroblastic-stroma-to-tumour boundaries in S3, none of the six *LAMC1* channels linked to the same chromosome 1 locus (rs8179460; Table S6) passed whole-section deep BH adjustment (all *LAMC1*-to-tumour deep BH discoveries fell within homotypic tumour or mixed tumour–stroma compartments), whereas three *LAMC2* channels did (*LAMC2–ITGA6* at the medium-immune boundary, $q = 0.0045$, and *LAMC2–ITGA3* and *LAMC2–ITGB4* at the immune-rich boundary, $q = 0.0156$ and $q = 0.0216$). At the immune-rich fibroblastic-stroma-to-tumour boundary in S3, *LAMC2–ITGB4* passed common-marginal whole-section BH adjustment ($p = 0.00251$, $q = 0.0216$), whereas *LAMC2–ITGA6* showed nominal source support ($p = 0.0050$); under the stratified reference, both screening values ($p = 0.02317$ and 0.06536, respectively) exceeded the advancement threshold of 0.005. Both therefore entered the deep-stage BH adjustment with an assigned value of 1 and received $q = 1$. Separate deep stratified tests estimated $p = 0.02045$ for *LAMC2–ITGB4* and $p = 0.05917$ for *LAMC2–ITGA6*. At the same stromal–tumour interface in S5, nominal $p$ values were 0.0630 for *LAMC2–ITGB4* and 0.2195 for *LAMC2–ITGA6* (Supplementary Tables S7 and S9 and Supplementary Data 3). For observed pairs, we excluded the two tested endpoints from library depth before defining strata. The simulations excluded all 166 registered endpoint genes to give each simulated section a shared partition. Agreement with the observed pair-specific partitions had a median adjusted Rand index of 1.000 (minimum 0.978).

#### Additional CAD vascular examples in Supplementary Fig. S3

The coding variant rs116843064 nominated two *ANGPTL4* receptor branches (Supplementary Fig. S3 and Supplementary Table S11). From the atherosclerosis-associated region to the adventitia, *ANGPTL4–CLDN5* scored higher than *ANGPTL4–CDH5* ($T = 0.03754$ versus 0.02197). From VSMC 2 to VSMC 1, *CDH5* scored higher (0.01431 versus 0.00284). The respective focal branches had nominal $p = 0.0010$ and 0.0015. The endothelial markers *PECAM1* and *VWF* were detected in 6/7 and 7/7 *CLDN5*-positive receiver spots and in 14/16 *CDH5*-positive receiver spots. At 300–500 $\mu$m the *CLDN5* and *CDH5* interfaces retained 79% and

21% of their near-neighbour score, respectively (near-minus-annular nominal $p = 0.3774$ and 0.0040). These observations provide anatomical context for prior evidence linking ANGPTL4 to endothelial junction integrity and plaque macrophages [42,43].

Two further CAD examples in Supplementary Fig. S3 showed distinct cellular settings. In plaque core, *APOE–SCARB1* linked 142 sender and 68 receiver spots across 429 co-detected edges (nominal $p = 0.0015$). Both endpoints carried fine-mapped variants, rs7412 in *APOE* (PIP $\approx 1.0$) and rs7296737 in *SCARB1* (UKB PIP $= 0.755$, within a 95% credible set). Macrophages accounted for 42.9% and 45.8% of the mean sender and receiver compositions. The *SCARB1* variant overlapped a macrophage-accessible coronary peak [6]. In adventitia, *COL4A1–ITGA1* linked 74 sender and 48 receiver spots across 142 co-detected edges (nominal $p = 0.0015$), with *ITGB1* detected in 44/48 receiver spots (Supplementary Tables S11 and S12).

#### Dual symmetry of conditional endpoint calibration

Because the centred coordination statistic $T_h$ is symmetric in ligand and receptor ranks, we tested whether fixing the receptor field and resampling the ligand field over the sender pool $P_a$ reproduced the primary forward calibration across 24 nominal focal associations spanning all four diseases (plus both CRC S5 stromal–tumour observations evaluated separately; 26 section-level records in Supplementary Table S10). Under the primary common-marginal reference, 23 of the 24 focal associations retained nominal support ($p < 0.05$) in both calibration directions, including all nine CAD whole-section BH discoveries, both CRC S3 *LAMC2* interfaces, all four AD cortical channels and all four AMD CNV 1 macrophage channels. The sole single-direction exception was the exploratory plaque-core example *APOE–SCARB1* (forward $p = 0.0015$, reverse $p = 0.0945$), where *APOE* displayed strong plaque-core spatial autocorrelation ($\hat{f} = 0.90$) compared with *SCARB1* ($\hat{f} = 0.25$). Under within-stratum calibration, directional nominal decisions agreed on 23 of the 26 section-level observations (Supplementary Table S10).

#### Receiver-side ligand expression on same-type interfaces

We used the observed CAD spot geometry and CNV donor 1 macrophage geometry to separate the contribution of *APOE* expression at the receiving site from that of *APOE* expression in neighbouring senders. Simulated receptor counts reflected the receiving site's own ligand expression, a spatially correlated residual field and, in the signal scenarios, mean ligand expression among its neighbouring senders. Within each anatomical or composition–depth stratum, we grouped receivers by their own ligand detection, then split the detected group at the median positive count in the receiver pool. This gave three expression levels: zero, positive counts up to the median, and counts above the median. Each reference used the corresponding strata for both centring and estimation of the count margins. The software groups receivers by detection alone if either positive-count group would contain fewer than two locations in the full receiver pool.

With strong own-ligand dependence and no injected neighbour effect, the three-level reference reduced rejection at the nominal 5% threshold from 47.9–48.6% to 10.4–11.7% across the two CAD channels and from 26.5–30.9% to 6.9–7.4% across the three AMD channels (1,024 simulated fields per setting with known spatial parameters). In the nested-refit check for *APOE–ABCA1*, the corresponding counts fell from 33 to 7 of 64 fields in CAD and from 30 to 10 of 64 in AMD (with 9/64 rejections in AMD when both effects were zero, reflecting Monte Carlo variance in small stratified pools). With moderate own-ligand dependence and a strong injected neighbour effect, the three-level reference detected the signal in 58 of 64 CAD and 45 of 64 AMD fields (199 inner and 199 outer draws; Supplementary Table S10).

For the eight same-region CAD discoveries and three layer 3/4/5 *APP* channels in AD D1, we held edges, whole-section ranks and composition–depth strata fixed and added receiver-spot ligand strata (999 inner and 1,999 outer draws for positive scores). In 64 paired shared-state worlds per channel, adding receiver-side ligand expression to the anatomical or composition–depth strata reduced zero-neighbour rejections from 33 to

10 for AMD *APOE–SORL1*, 37 to 10 for AMD *APOE–TREM2* and 39 to 11 for CAD *APOE–TREM2* (with injected-signal detections moving from 49 to 40, 49 to 44 and 63 to 55, respectively). For CAD *FN1–ITGB1*, zero-neighbour rejections moved from 58 to 44 (versus 3/64 under the known generating mechanism), with both fitted references detecting all 64 injected signals.

In the observed coronary plaque, six of eight same-region BH discoveries retained nominal support after conditioning on receiver-spot ligand expression: notably, while *FN1–ITGB1* and *TIMP2–ITGB1* shared the same 3,403 atherosclerosis-region edges, the same whole-section BH $q = 0.02664$ and positive coordination in all six target sections, ubiquitous *FN1* expression across all 597 receiver spots attenuated *FN1–ITGB1* to 30.5% of its within-stratum score ($p = 0.0070$ to $0.1515$), whereas *TIMP2–ITGB1* slightly increased its within-stratum score (104.4% of baseline, $p = 0.0035$ to $0.0005$; *APOE–TREM2* retained 60.0%, $p = 0.0175$). In AD cortical layers 3/4/5, although *APP–RPSA* had the largest overall coordination score in D1 ($T = 0.01218$, ahead of 0.01102 for *APP–APLP1* and 0.01078 for *APP–APLP2*), its within-stratum score became negative ($T = -0.00154$) and remained negative after receiver-spot *APP* conditioning ($T = -0.00133$, $p = 1.0000$), whereas *APP–APLP1* and *APP–APLP2* retained 97.3% ($p = 0.0010$) and 95.6% ($p = 0.0710$) of their within-stratum scores, respectively (Supplementary Table S10).

In whole-section AMD Xenium macrophages, where 81 of 88 *SORL1* footprint receivers in CNV donor 1 also expressed *APOE*, further conditioning on anatomy and own-*APOE* level yielded $p = 0.4878$ in CNV donor 1 and $p = 0.1835$ in CNV donor 2 (each using that donor's anatomical annotations, edge set and median positive *APOE* count). This attenuation reflects strong co-expression between receiver-side and neighbour-side *APOE* at the RNA level and directly motivates testing autocrine versus paracrine ApoE sources at the protein level (Fig. 6j).

#### Sensitivity to variation within receiver-side ligand strata

In the extreme gradient with no neighbour effect, three-level stratification rejected in 61 of 64 pilot replicates at the 5% level, compared with 3 of 64 after continuous adjustment, where only 19.5% of the contrast norm remained. In the independent validation, the continuous analysis rejected in 52, 14 and 6 of 1,024 replicates at 5%, 1% and 0.5%, respectively. The highest 5% rejection rate occurred with the nonlinear logistic response and spatially correlated noise (64/1,024, 6.25%, 95% CI 4.93–7.90%). The smallest Holm-adjusted $p$ was 0.636 across the 15 tests. Given 1,024 replicates per setting, tail error rates below 1% retain finite-sample interval width (for example, $6/1{,}024 = 0.59\%$ at $\alpha = 0.5\%$, 95% CI 0.27–1.27%).

Continuous adjustment reduced sensitivity to a measured gradient but could not remove unmeasured shared state. For CAD *FN1–ITGB1* with a hidden macrophage state and no neighbour effect, rejections fell from 44 to 19 of 64, compared with 3 of 64 under the known generating model. Across the 14 observed geometries, rejection at 5% fell from 34 to 27 of 448 at $\eta = 0$, from 242 to 202 at $\eta = 0.25$ (difference $-8.93$ percentage points, paired 95% CI $-11.83$ to $-6.25$) and from 387 to 371 at $\eta = 0.50$. These comparisons use a common nominal threshold and differ in empirical null rejection. The loss of weak signals motivates retaining continuous adjustment as a sensitivity analysis.

In a fresh paired run of the observed data, five of eight same-region CAD discoveries retained nominal support under continuous adjustment, compared with six under three-level stratification; only *COL4A1–ITGB1* crossed the 5% threshold ($p = 0.0295$ to $0.0755$; fresh paired Monte Carlo seeds differed from the primary S10 run). *TIMP2–ITGB1* retained support ($p = 0.0025$; *APOE–TREM2*, $p = 0.0355$), whereas *FN1–ITGB1* did not ($p = 1$). In AD donor D1, the corresponding continuous-adjustment $p$ values were 0.0020, 0.0625 and 1 for *APP–APLP1*, *APP–APLP2* and *APP–RPSA*. In AMD CNV donor 1, the macrophage *APOE* channels with *SORL1*, *TREM2* and *ABCA1* all remained non-significant with non-positive adjusted scores (consistent with their attenuation under three-level stratification). Persistence under this analysis indicates robustness to continuous within-stratum expression gradients, framing causal neighbour effects for targeted experimental perturbation (Supplementary Table S10).

#### Depth-conditioned sensitivity of CAD and AMD candidates

All 11 examples were evaluated under the depth-conditioned receiver reference. The five CAD contexts and four of the six AMD contexts retained nominal $p < 0.05$. The complete comparison is given below and in Supplementary Table S18. Supplementary Table S8 extends the depth-conditioned analysis to the nine BH-selected CAD interfaces and to both *LAMC2* branches at the stromal–tumour interface in CRC sections S3 and S5.

| Application / sample | Channel | Sender → receiver | Primary $p$ | Depth-conditioned $p$ |
| --- | --- | --- | --- | --- |
| CAD / source array | *APOE–SCARB1* | Plaque core → Plaque core | 0.0015 | 0.0335 |
| CAD / source array | *COL4A1–ITGA1* | Adventitia → Adventitia | 0.0015 | 0.0065 |
| CAD / source array | *COL1A1–ITGA1* | VSMC 1 → VMSC - Atherosclerosis [sic] | 0.0030 | 0.0030 |
| CAD / source array | *ANGPTL4–CLDN5* | VMSC - Atherosclerosis [sic] → Adventitia | 0.0010 | 0.0010 |
| CAD / source array | *ANGPTL4–CDH5* | VSMC 2 → VSMC 1 | 0.0015 | 0.0020 |
| AMD / Control donor 1 | *APOE–SORL1* | Macrophage → Macrophage | 0.0055 | 0.0040 |
| AMD / Control donor 1 | *APOE–ABCA1* | Macrophage → Macrophage | 0.0135 | 0.7705 |
| AMD / Control donor 1 | *APOE–TREM2* | Macrophage → Macrophage | 0.0075 | 0.0360 |
| AMD / CNV donor 1 | *APOE–SORL1* | Macrophage → Macrophage | 0.0015 | 0.0025 |
| AMD / CNV donor 1 | *APOE–ABCA1* | Macrophage → Macrophage | 0.0060 | 0.1135 |
| AMD / CNV donor 1 | *APOE–TREM2* | Macrophage → Macrophage | 0.0020 | 0.0010 |

The separate two-endpoint linear depth decomposition left positive residual coordination in 10 of 11 cases. *APOE–SORL1* residuals were 0.002406 in Control donor 1 and 0.003852 in CNV donor 1; *APOE–TREM2* residuals were also positive in both. For *APOE–ABCA1*, the residual was negative in Control donor 1 ($-0.001489$) and positive in CNV donor 1 (0.001282). These signed components quantify linear score dependence on depth, while the depth-conditioned $p$ values serve as reference-sensitivity checks alongside the primary $p$ and $q$ values. AMD results cover complete macrophage contexts, with within-lesion scores reported separately in Supplementary Table S17i and receptor detection in depth-matched retinal and choroidal macrophages from four donors in Fig. 6i.

#### Computational cost, scalable NNGP64 calibration and sparse-field boundary

Across the four empirical applications, initial recorded staged-calibration sessions using the default exact sampler on the baseline 1000 Genomes families completed in 12.5 min for AD D1 (8,181 hypotheses, measured to the last required calibration checkpoint, including overlap with fixed-budget work), 46.1 min for AMD CNV 1 and 66.3 min for AMD Control 1 (603 hypotheses each on 32,459- and 28,854-cell Xenium sections), 85.1 min for eight-worker screening and deep calibration of CAD FW106005_v2 (23,814 hypotheses, plus 29.8 min for ultra-deep follow-up; $\approx$ 2 h total), and 6.1 h (364.5 min) for the joint two-section CRC S3 and S5 session (11,570 hypotheses; Supplementary Table S20b,c). These timings exclude 909 additional hypotheses evaluated with the same random streams under UKB LD (162 in CAD, 729 in AD and nine in each AMD section). CRC family sizes were unchanged.

To support large receiver populations without dense $O(n^3)$ factorization or $O(n^2)$ covariance-matrix storage, the public LUCENT package includes an optional nearest-neighbour Gaussian process sampler (`nngp64`) [44] alongside the default exact eigendecomposition/Cholesky backend (full benchmark tables in Supplementary

Table S20d–f). Unique receiver locations are ordered under a fixed deterministic permutation (seed 7171), each site is conditioned on up to 64 preceding spatial neighbours, conditional weights are shared across worker threads, and original coordinates are restored before scoring. A dynamic multi-threaded scheduler decouples random streams from thread completion order so that slow extreme-tail draws do not block idle workers while preserving deterministic outer stopping indices, with full checkpoint resumption across screening, deep and ultra-deep stages.

**Full-family concordance on the AMD CNV 1 benchmark (603 hypotheses).** We compared exact Cholesky sampling against `nngp64` across all 603 registered hypotheses of the fixed AMD CNV 1 benchmark family under matched location ordering (seed 7171) and matched random keys, rerunning all qualifying deep and ultra-deep stages under the formal budgets and applying BH adjustment over all 603 hypotheses at each stage ($p = 1$ assigned to non-entering tests).

| Stage | Inner draws / max outer draws | Tested hypotheses | Identical $p$ values (exact vs NNGP64) | Max absolute BH $q$ difference (603 tests) | BH discoveries ($q \leq 0.05$), exact / NNGP64 |
| --- | --- | --- | --- | --- | --- |
| Screen | 999 / 1,999 | 96 | 91/96 | 0.02491 | 0 / 0 |
| Deep | 39,999 / 19,999 | 6 | 6/6 | 0 | 3 / 3 |
| Ultra | 249,999 / 99,999 | 3 | 3/3 | 0 | 3 / 3 |

All 96 screening advancement decisions ($p \leq 0.005$) and all 6 deep advancement decisions ($p \leq 0.0001$) agreed exactly between exact Cholesky and `nngp64`, recovering the same three final BH discoveries as the archived primary analysis (indices 656, 665 and 710; archived analysis advanced one additional candidate, index 701, with archived screen $p = 0.003$ and deep $q = 0.1845$, which obtained $p = 0.0055$ in both matched-order runs). Across deep and ultra-deep tasks, cumulative per-task compute dropped from 6,452.8 s (exact) to 4,507.7 s (`nngp64`, $-30.1\%$), driven by a 58.0% reduction in spatial projection time (3,252.6 s to 1,364.9 s).

**Large real receiver pools and 100,000-cell CPU stress test.** We evaluated end-to-end staged calibration on real single-cell pools spanning 8,527 to 100,000 distinct receiver locations on an Intel Core i9-10980XE workstation (WSL2 Ubuntu, CPython 3.11, single-thread BLAS). On the author-annotated 14,281-cell macular retina pool (GSM9485163, fitted spatial fraction $\hat{f} = 0.999$, 100% spatial fields), single-thread exact CPU reached its 2,200 s timeout during screening, 8-thread exact CPU required 656.5 s (8,168 MiB peak RSS), and exact RTX 3090 CUDA required 132.7 s ($\approx$ 4,169 MiB host RSS plus $\approx$ 9,336 MiB GPU memory pool). Single-thread `nngp64` completed the identical screening task in 74.8 s and 217 MiB peak RSS ($8.78\times$ faster than 8-thread exact CPU at 2.66% of its memory; $1.77\times$ faster than CUDA) with identical screening hit index (#298, $p = 0.001$). In full deep calibration ($R = 39,999$, $B_{\max} = 19,999$), exact double-precision CUDA Cholesky and `nngp64` matched on all four observed inner hits and both outer hit indices (#10,240 and #14,806; deep $p = 0.00015$). With the production dynamic multi-threaded backend on the same 14,281-cell screening query, scaling from 1 to 12 threads reduced end-to-end time from 60.92 s to 23.18 s ($2.63\times$, identical 21,229 fields, hit index and $p$). Pooling all 32,459 cells of AMD CNV 1 (GSM9485166) as a single engineering stress pool completed full screen-to-ultra calibration (1,885,294 fields, 12.27% spatial) in 869.9 s ($p = 0.0025 \rightarrow 0.00005 \rightarrow 0.00001$).

To test 100,000 distinct receiver locations without duplicate coordinates, we constructed a pooled engineering stress test from the two largest duplicate-free SEA-AD middle temporal gyrus MERFISH sections [45] (64,448 and 62,045 distinct cells; 126,493 total), translating the second section by 20,000 coordinate units, constructing separate within-section $k = 8$ directed graphs (1,011,944 total edges, zero cross-section edges), and sampling 50,000 cells per section without replacement (100,000 receiver cells; 632,316 Test-to-Test directed edges). Selecting a benchmark engineering query (`SOX6-RBFOX3`; 43,955 receptor-positive cells, $\hat{f} = 0.90$, scale multiplier 1, $T = 0.00748410$), 16 CPU worker threads (no GPU) completed a cold-start `screen → deep → ultra` run in 17,585.59 s monotonic Python time (4 h 53 min 06 s; host wall clock $\approx$ 4 h 36 min owing to WSL2 clock drift) with peak process RSS of 4,752.43 MiB (4.64 GiB), versus $\approx$ 74.5 GiB required merely to store a single dense double-precision $100{,}000 \times 100{,}000$ covariance matrix.

| Stage (100,000-cell MERFISH stress test) | Inner $R$ / max outer $B$ | Outer hits / draws | Stage $p$ | Spatial fields generated | Outer refits | Monotonic time (s) |
|---|---|---|---|---|---|---|
| Screen | 999 / 1,999 | 7 / 1,999 | 0.004 | 34,047 | 1,002 | 110.90 |
| Deep | 39,999 / 19,999 | 1 / 19,999 | 0.0001 | 455,749 | 10,068 | 1,690.13 |
| Ultra | 249,999 / 99,999 | 6 / 99,999 | 0.00007 | 4,767,672 | 49,872 | 15,749.93 |
| **Total (cold start, 16 CPU threads, 4.64 GiB RSS)** | — | — | — | **5,257,468** | **60,942** | **17,585.59** |

All 5,257,468 generated fields were spatially correlated (100%), and both stage promotions triggered naturally under the formal thresholds without reducing simulation budgets. Production verification passed 60/60 repository regression tests and 7/7 packaged wheel tests; across 4,999,950,000 unordered candidate distance pairs at $n = 100{,}000$, all 2,048 selected pairs (including 310 pair indices exceeding the 32-bit unsigned integer range), all preceding-neighbour lists and 15 spatial projection arrays matched prototype references byte-for-byte, and resuming the 16-thread checkpoints with 8 threads reproduced all three stage hit indices, stopping boundaries and $p$ values with zero additional draws. Three engineering notes define the current NNGP64 benchmark scope: the 100,000-cell run profiles a single pooled query, establishing per-query scalability ahead of multi-receptor whole-atlas sweeps; composite-likelihood pair selection performs a one-time $O(n^2)$ scan during cached geometry setup; and `nngp64` provides a scalable nearest-neighbour Gaussian-process approximation to dense Cholesky sampling across large geometries.

**Calibration boundary in ultra-sparse correlated receptor fields.** Separate diagnostic simulations under exact Cholesky sampling (1,024 independent null fields over 275 sites, 8 contrasts per field = 8,192 tests; true detection rate 2%, $f = 0.75$, $\lambda = 2$) revealed that re-estimating the empirical receptor detection fraction inside inner bootstrap refits increased nominal 5% rejection by +0.525 percentage points relative to holding the observed detection fraction fixed (paired 95% CI +0.293 to +0.769; 5.41% standard versus 4.88% fixed-detection), concentrated in fields containing only 1–2 positive receivers (7.54% versus 5.82%). By contrast, paired differences were negligible for 2% independent fields (+0.110 percentage points, CI −0.037 to +0.269) and 20% spatially correlated fields (+0.037 percentage points, CI −0.134 to +0.208). Because this sensitivity arises under exact sampling itself rather than from NNGP approximation, formal testing rules were left unchanged and users should note receiver positive-cell counts when interpreting nominal screening hits. Auditing all 237 evaluable hypotheses in the fixed 603-hypothesis AMD CNV 1 benchmark family confirmed that while 5/35 nominal screening hits and 1/6 deep-entering candidates (index 691, 2/275 positive cells, deep $q = 0.3993$) had 1–2 positive receivers, none of the three final ultra-deep BH discoveries fell in this sparse regime (137, 112 and 454 positive receivers out of 2,205 macrophages).

### Figure S1

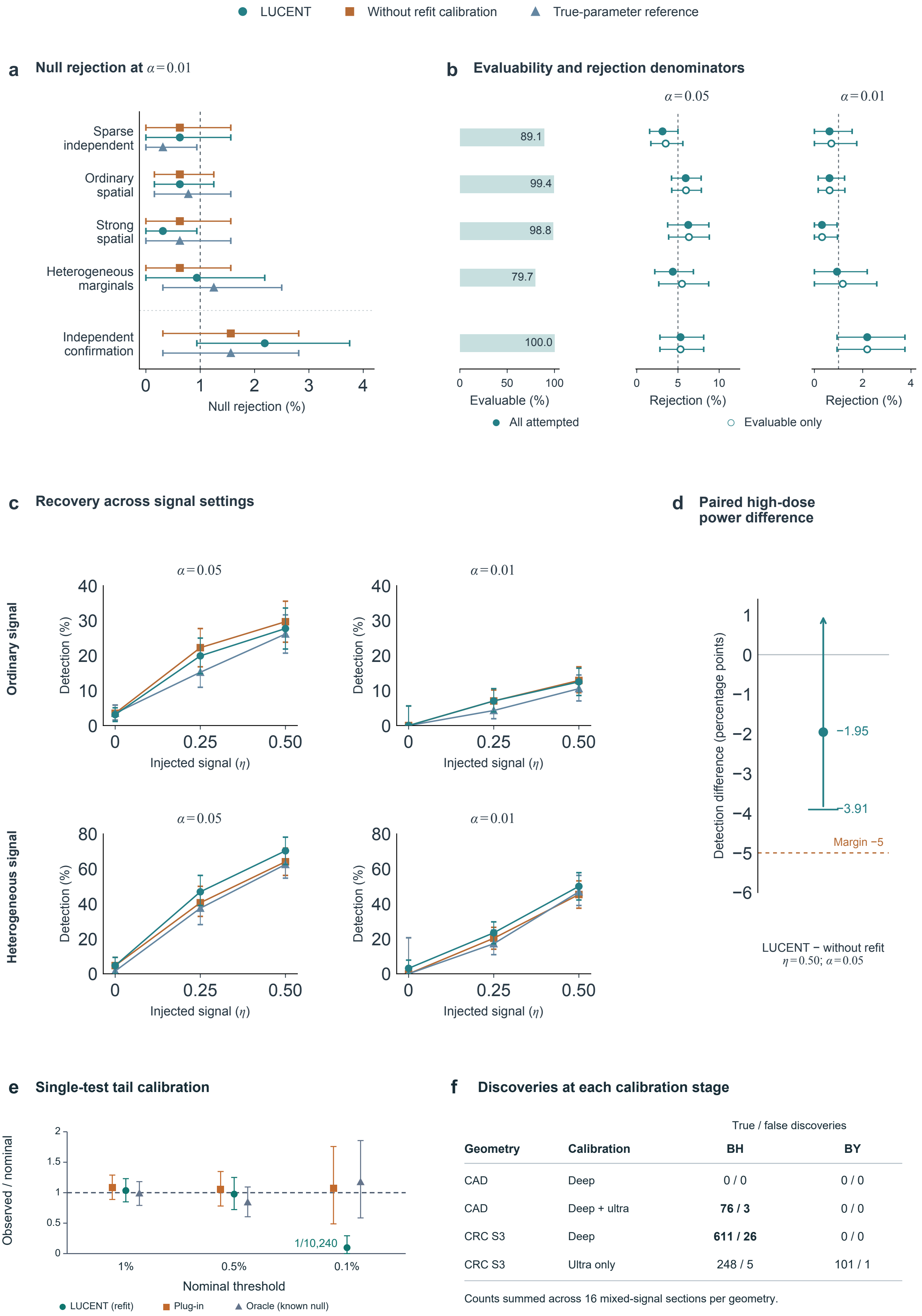



**f Discoveries at each calibration stage**

| | | True / false discoveries | |
| --- | --- | --- | --- |
| **Geometry** | **Calibration** | **BH** | **BY** |
| CAD | Deep | 0 / 0 | 0 / 0 |
| CAD | Deep + ultra | **76 / 3** | 0 / 0 |
| CRC S3 | Deep | **611 / 26** | 0 / 0 |
| CRC S3 | Ultra only | 248 / 5 | 101 / 1 |

Counts summed across 16 mixed-signal sections per geometry.

#### Supplementary Figure S1. Extended calibration and signal recovery.

**a**, Null rejection at $\alpha = 0.01$ in four simulation scenarios and a separate balanced confirmation batch. **b**, Evaluable coverage and LUCENT rejection rates using attempted (filled) or evaluable (open) denominators. Rows match **a**. **c**, Recovery across ordinary and heterogeneous signal settings at two thresholds; ordinary signals retain the detection mask, whereas heterogeneous signals can change detection. Research null panels contain 32 worlds (64 for ordinary dependence); confirmation contains 32, with ten queries per world. Power panels contain 64 ordinary or 16 heterogeneous worlds, with four queries per world. Error bars show pointwise 95% world-block bootstrap intervals; zero-hit attempted-rate intervals use conservative world-level upper bounds. **d**, Paired high-dose difference with its one-sided 95% lower bound and prespecified margin; the arrow indicates the unbounded side. The true-parameter reference uses simulation truth. Source data for **a–d** are provided in Supplementary Tables S1 and S2. **e**, Observed divided by nominal rejection for the three references in 10,240 tests from 1,024 independent null worlds. Whiskers give pointwise 95% world-block bootstrap intervals. With 999 inner and 1,999 outer draws, one refitted $p$ value fell below 0.001 and four equalled 0.001. **f**, True and false discoveries at full-family $q < 0.05$ across 16 mixed-signal sections per geometry, with 192 injected signals in CAD and 8,192 in CRC S3. Bold entries give the primary BH results in Fig. 2c. In CAD, the combined rule replaces deep $p$ values for promoted tests with their ultra-deep values. The CRC S3 ultra-only rule assigns $p = 1$ to tests outside that stage. In 32 all-null sections per geometry, 0/32 with any primary BH discovery gives a one-sided 95% upper bound of 8.94% for each geometry. Source data for **e,f** are provided with this paper.

**Figure S2 (1/9)**

#### S2a CAD regional association and fine mapping

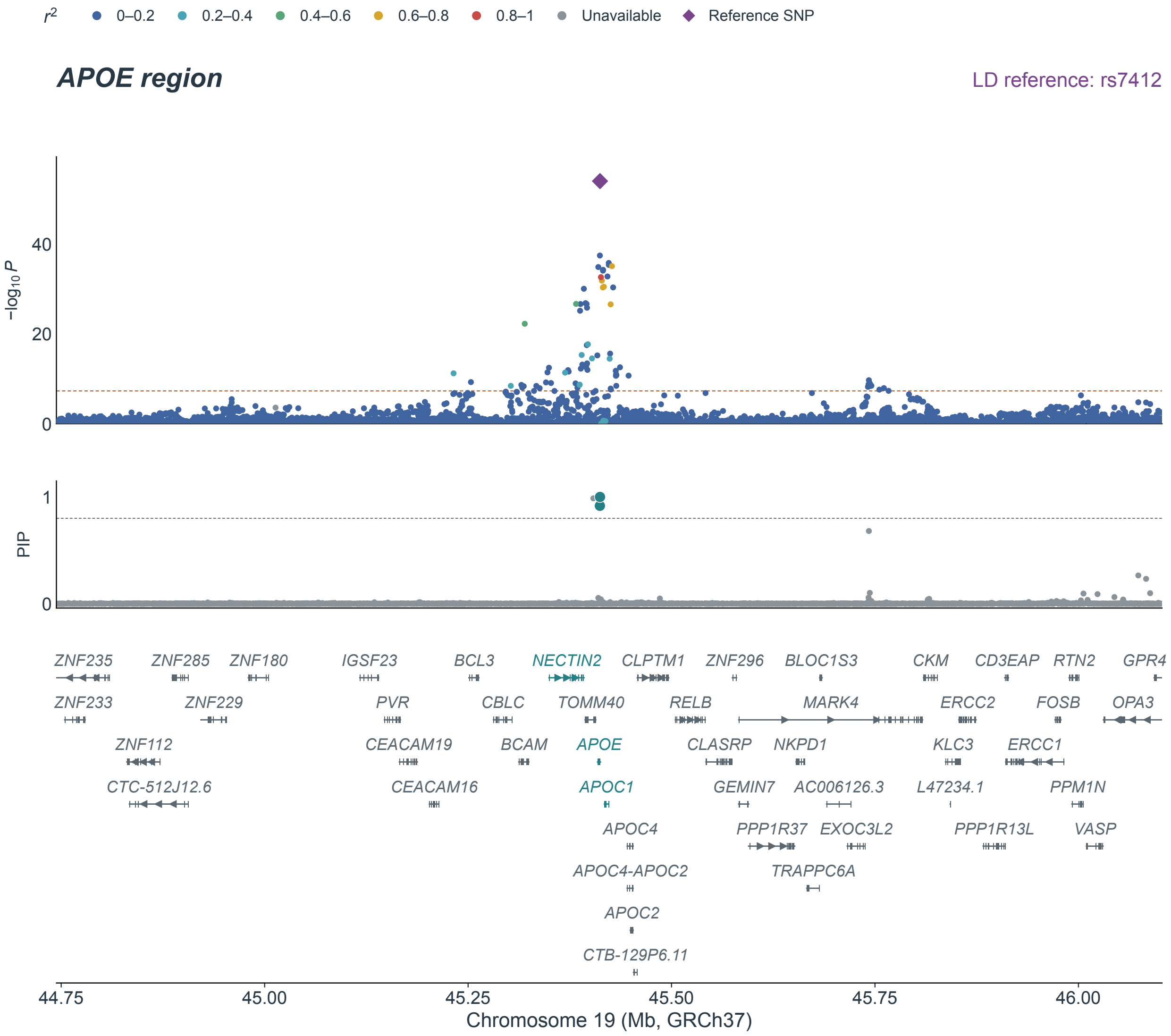

**Figure S2 (2/9)**

**S2b CAD regional association and fine mapping**

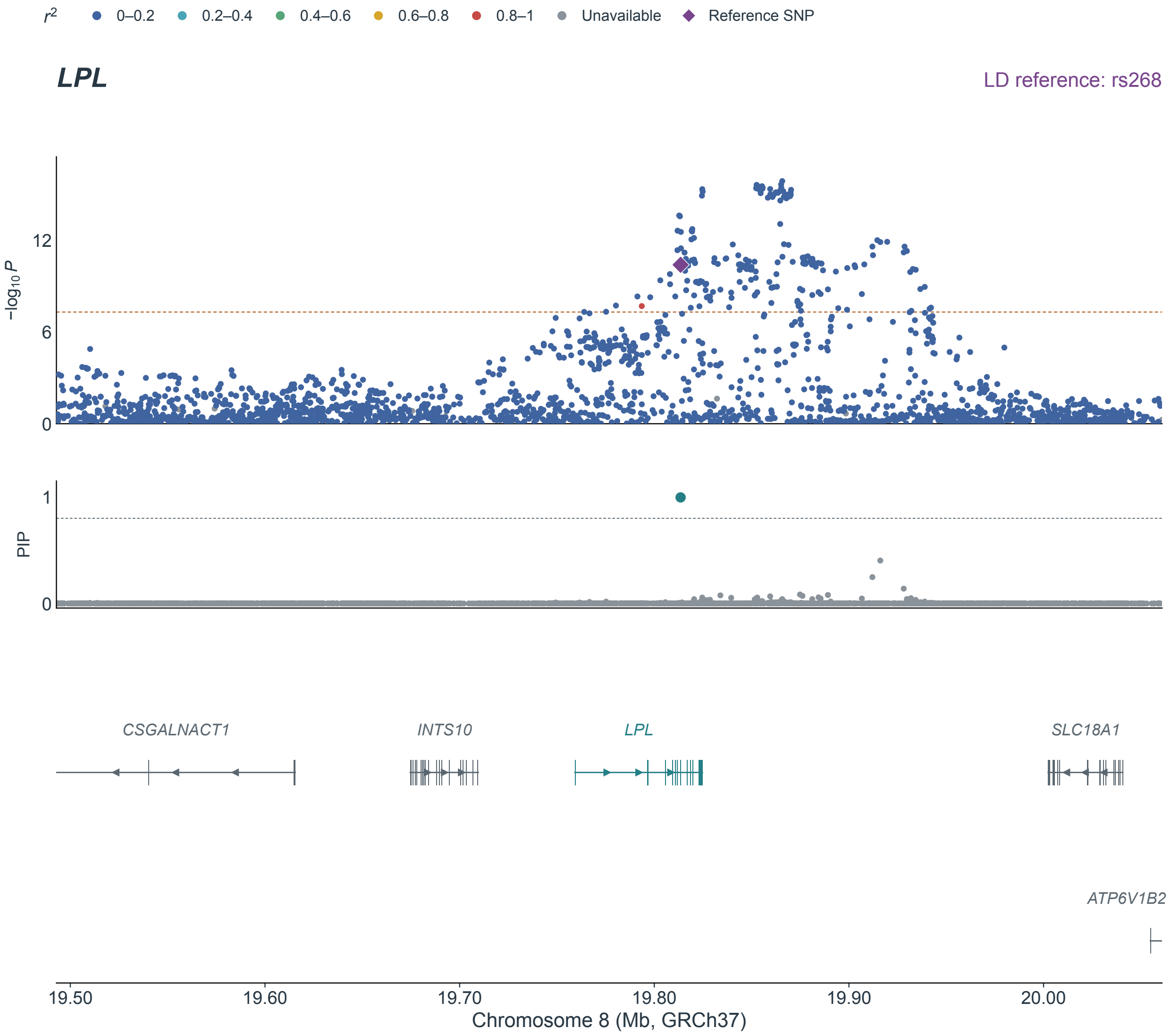

**Figure S2 (3/9)**

#### S2c CAD regional association and fine mapping

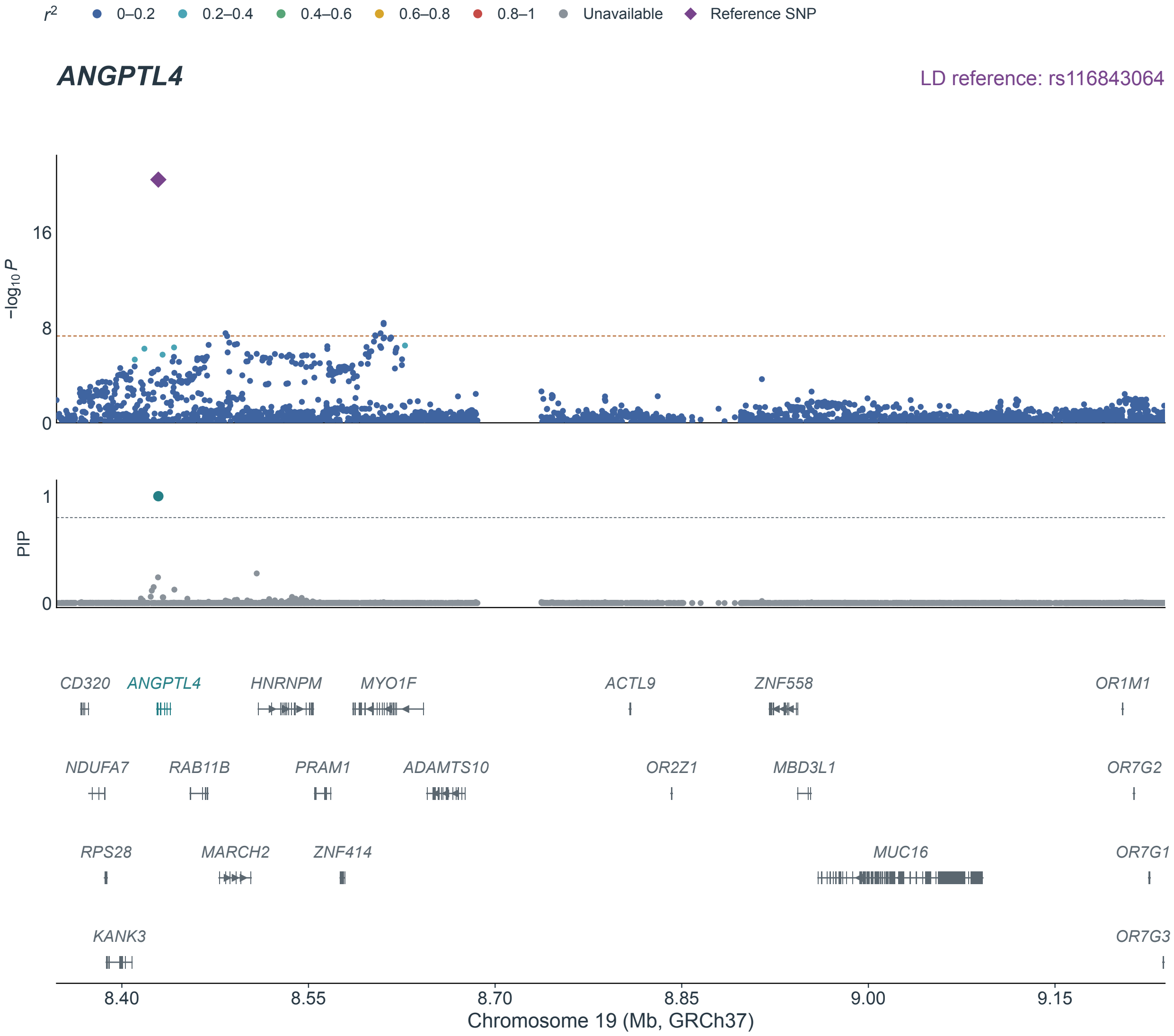

**Figure S2 (4/9)**

#### S2d CAD regional association and fine mapping

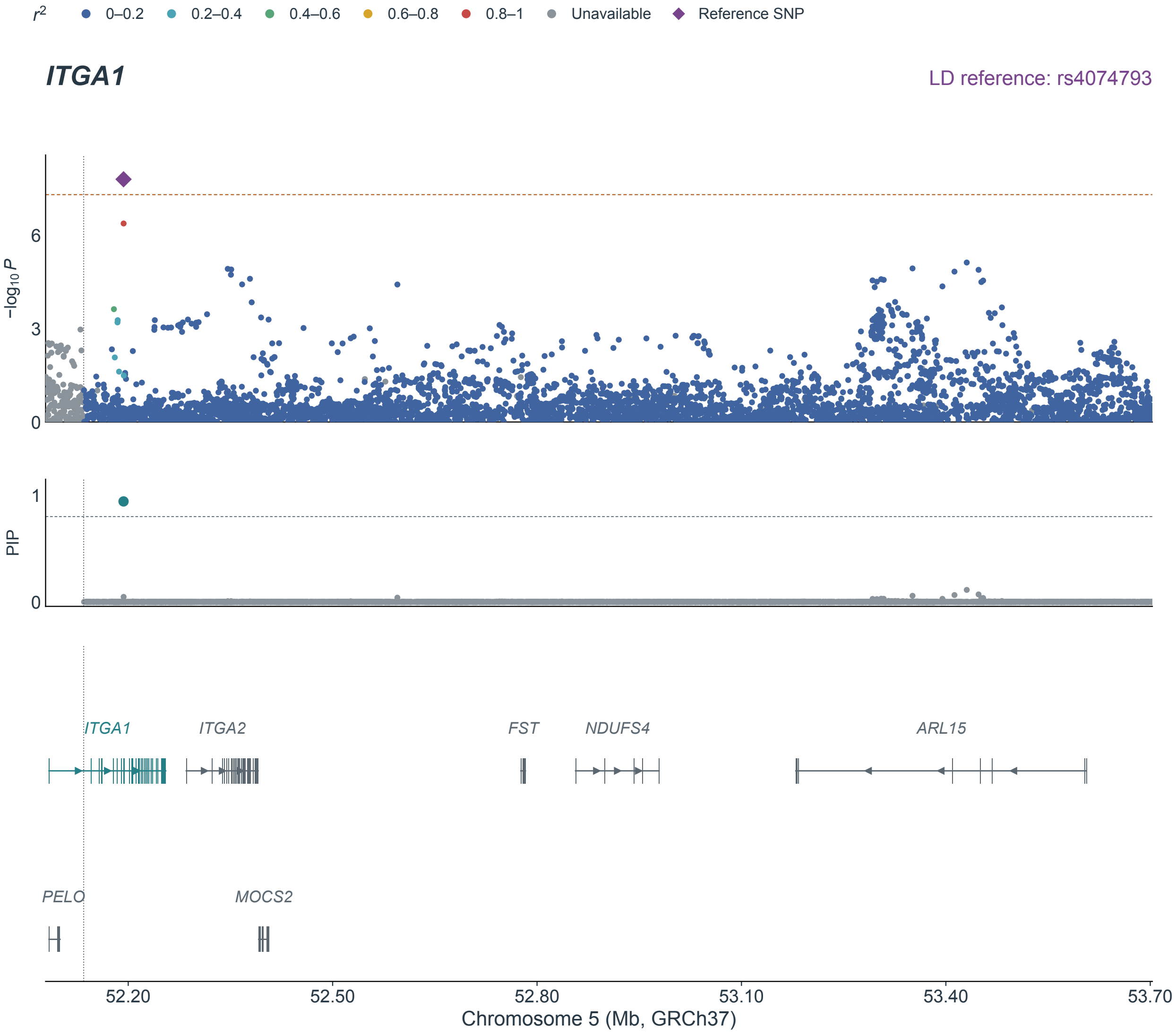

**Figure S2 (5/9)**

#### S2e CAD regional association and fine mapping

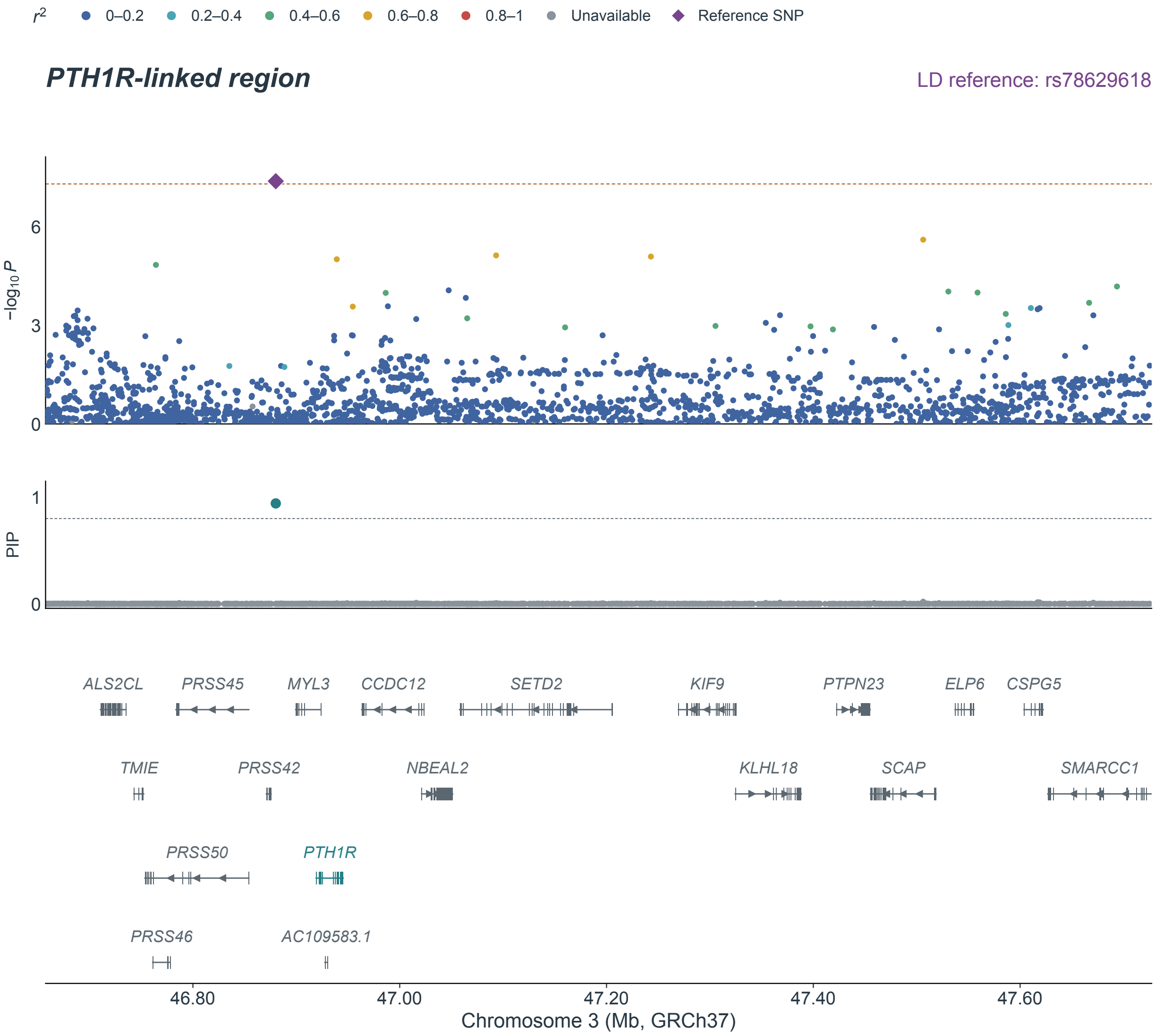

**Figure S2 (6/9)**

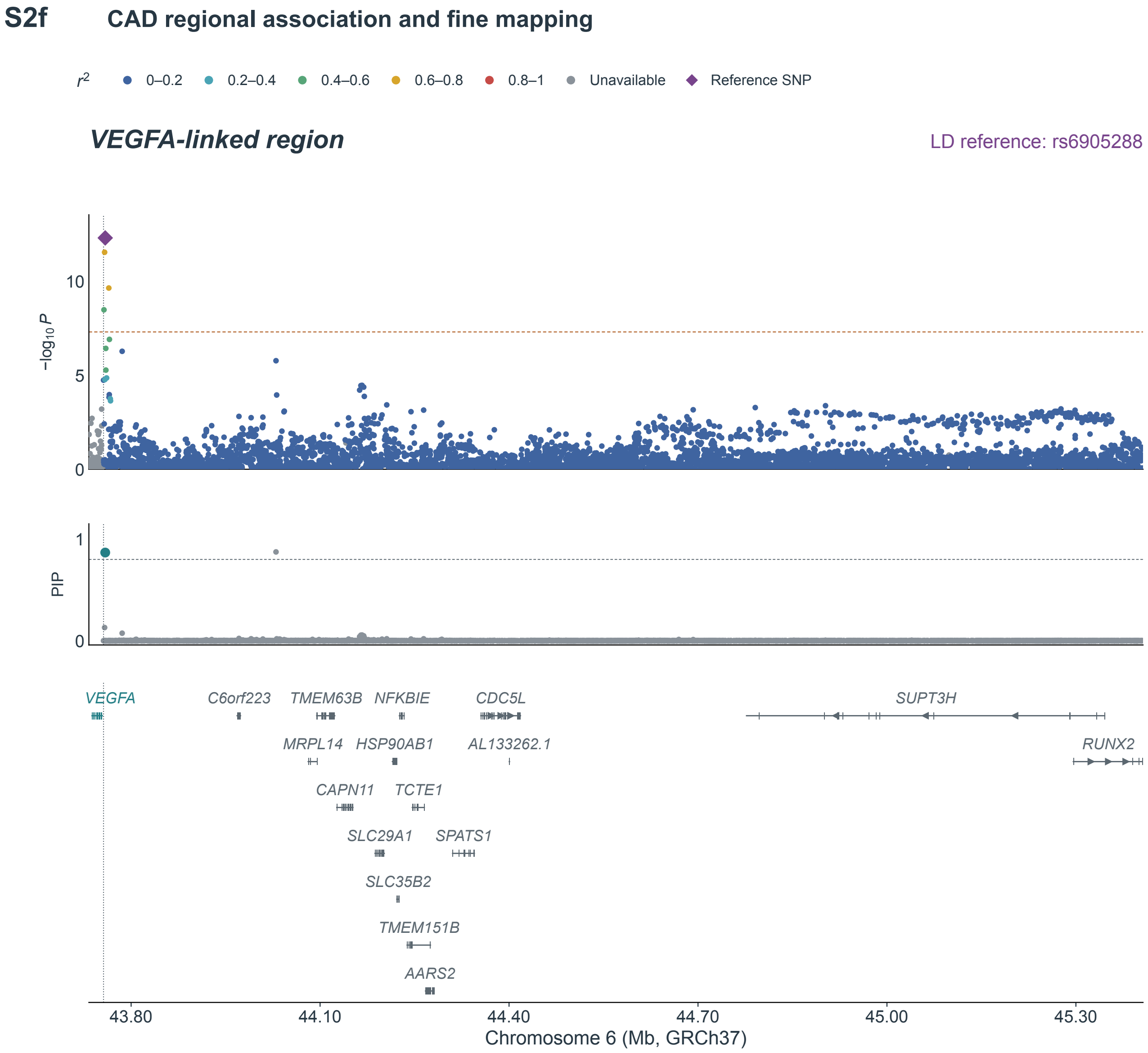

S2f
CAD regional association and fine mapping
$r^2$
0–0.2
0.2–0.4
0.4–0.6
0.6–0.8
0.8–1
Unavailable
Reference SNP
*VEGFA-linked region*
LD reference: rs6905288
$-\log_{10} P$
10
5
0
PIP
1
0
*VEGFA*
*C6orf223*
*TMEM63B*
*NFKBIE*
*CDC5L*
*SUPT3H*
*MRPL14*
*HSP90AB1*
*AL133262.1*
*RUNX2*
*CAPN11*
*TCTE1*
*SLC29A1*
*SPATS1*
*SLC35B2*
*TMEM151B*
*AARS2*
43.80
44.10
44.40
44.70
45.00
45.30
Chromosome 6 (Mb, GRCh37)

**Figure S2 (7/9)**

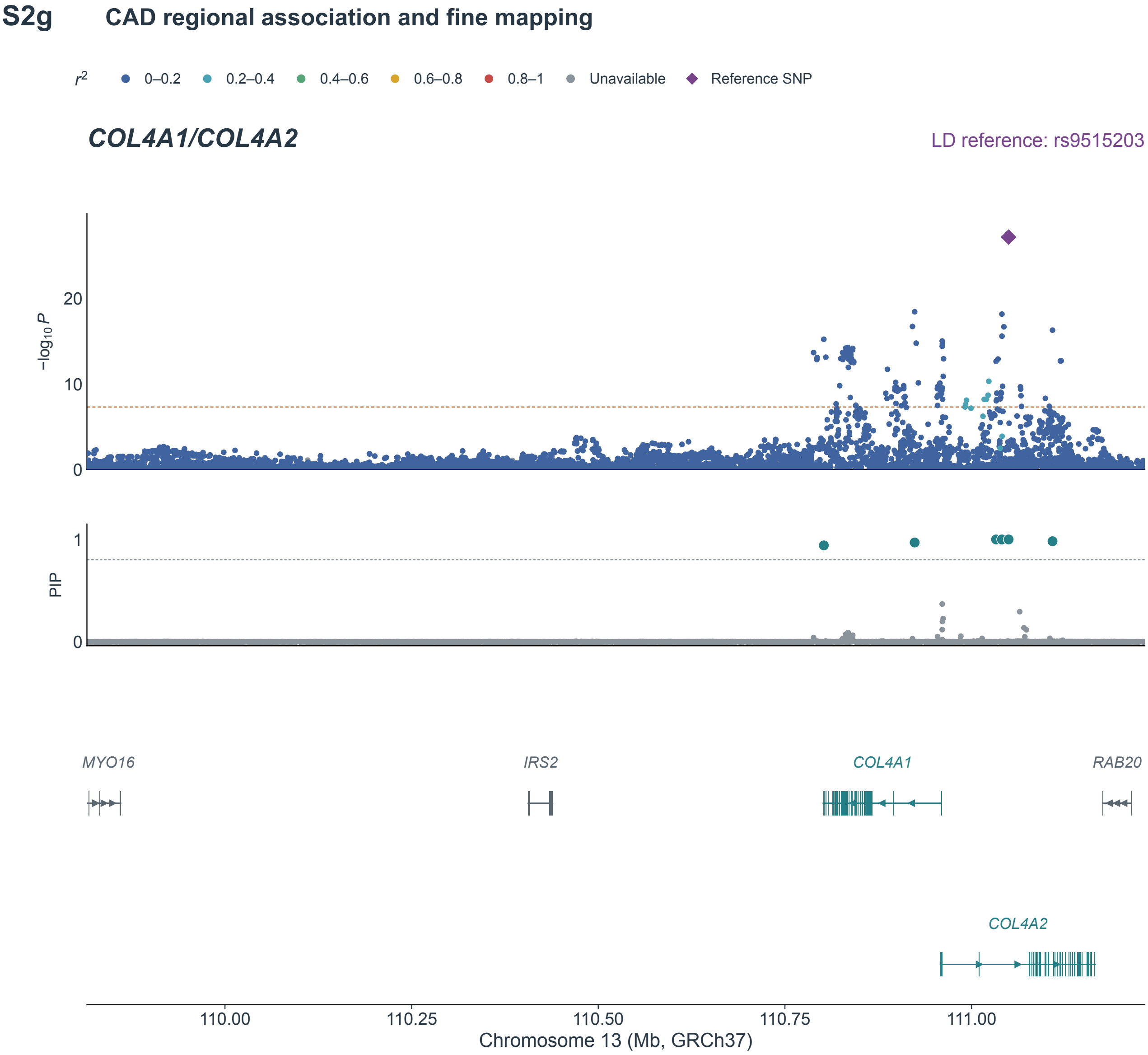

S2g
CAD regional association and fine mapping
$r^2$
0–0.2
0.2–0.4
0.4–0.6
0.6–0.8
0.8–1
Unavailable
Reference SNP
*COL4A1/COL4A2*
LD reference: rs9515203
$-\log_{10} P$
20
10
0
PIP
1
0
*MYO16*
*IRS2*
*COL4A1*
*RAB20*
*COL4A2*
110.00
110.25
110.50
110.75
111.00
Chromosome 13 (Mb, GRCh37)

**Figure S2 (8/9)**

#### S2h CAD regional association and fine mapping

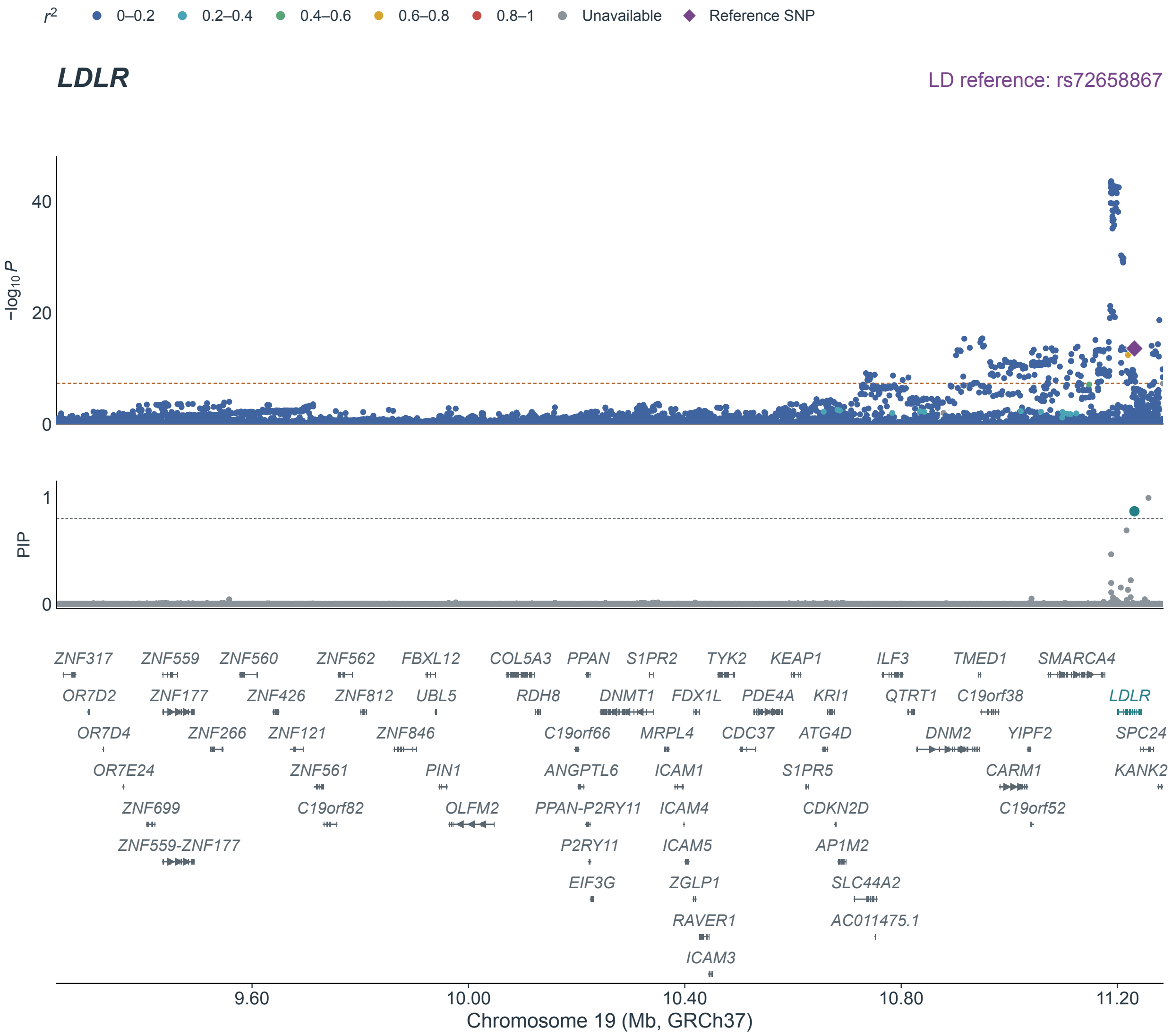

**Figure S2 (9/9)**

#### S2i CAD regional association and fine mapping

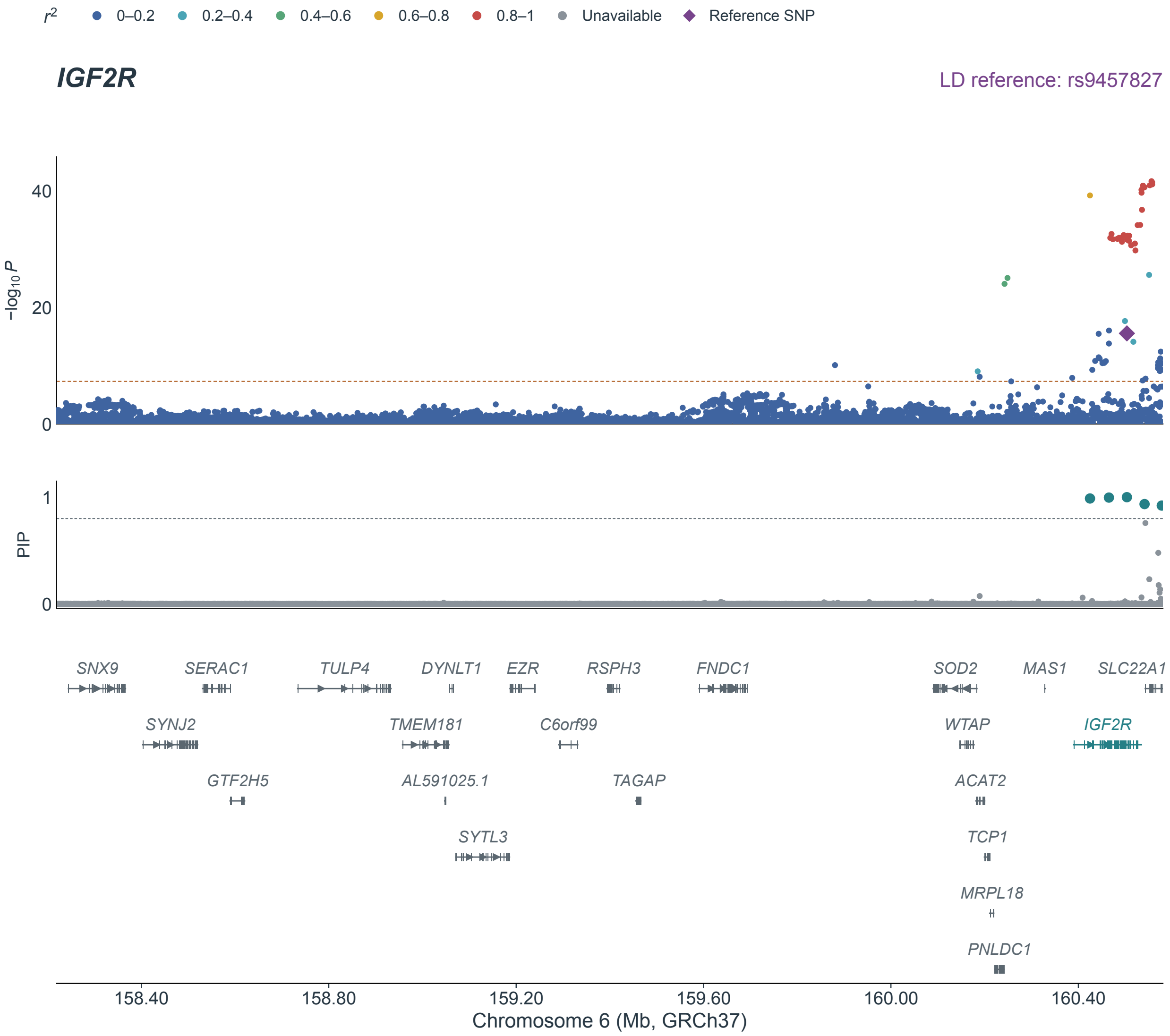

#### Supplementary Figure S2. Complete regional association and fine-mapping views of the nine CAD loci with directly mapped high-posterior variants.

**a–i**, *APOE* region (reference rs7412), *LPL* (reference rs268), *ANGPTL4* (rs116843064), *ITGA1* (rs4074793), *PTH1R*-linked region (rs78629618), *VEGFA*-linked region (rs6905288), *COL4A1*/*COL4A2* (rs9515203), *LDLR* (rs72658867) and *IGF2R* (rs9457827), covering the nine CAD loci with directly mapped variants reaching UKB PIP $\geq 0.8$ on channels with nominal spatial support (*SCARB1* rs7296737 had PIP $= 0.755$ under UKB LD and is shown separately in Supplementary Fig. S3 and Supplementary Tables S11 and S12). Each page shows the complete defined LD block; intervals are extended where needed to include the mapped gene body plus 5 kb outside the block. Dotted vertical lines mark the fitted-window boundary in these extended views. GWAS and PIP tracks share their horizontal axis with all overlapping protein-coding gene models.

GWAS points are QC-passed nonpalindromic SNVs from GCST90132314 in the displayed interval (with the 188 fitted non-integer case-count background variants flagged separately in the regional source tables). Colours encode LD $r^2$ to the reference SNP named above the plot, calculated from the same UKB British reference LD matrices released through PolyFun used for fine-mapping. The highest-PIP directly mapped variant defines the reference; purple diamonds locate it, and grey points denote unavailable LD. The horizontal dashed association line denotes $p_{\mathrm{GWAS}} = 5 \times 10^{-8}$. PIP tracks display the primary UKB SuSiE estimates for fitted variants; teal points identify the 19 directly mapped variants with PIP $\geq 0.8$ across the nine loci, with the same threshold shown as a dashed line. Missing PIP estimates are omitted. Genomic extensions provide association and gene context without refitting outside the LD block.

Gene tracks use gene spans and protein-coding transcript exons from Ensembl GRCh37 release 75 [46]. Exons are shown as their union across protein-coding transcripts. Arrows indicate strand. Teal genes are the endpoints mapped from the 19 high-PIP variants; neighbouring coding genes are grey. *PVRL2* is displayed as *NECTIN2*. Complete coordinates, exact allele-aware identities, GWAS $p$ values, LD values, PIPs and gene models are provided with the source data. All nine displayed primary UKB fits converged (*COL4A1*/*COL4A2* converged within the 1,000-iteration extended run); ridge sensitivity-fit status is recorded in the fine-mapping ledger.

### Figure S3

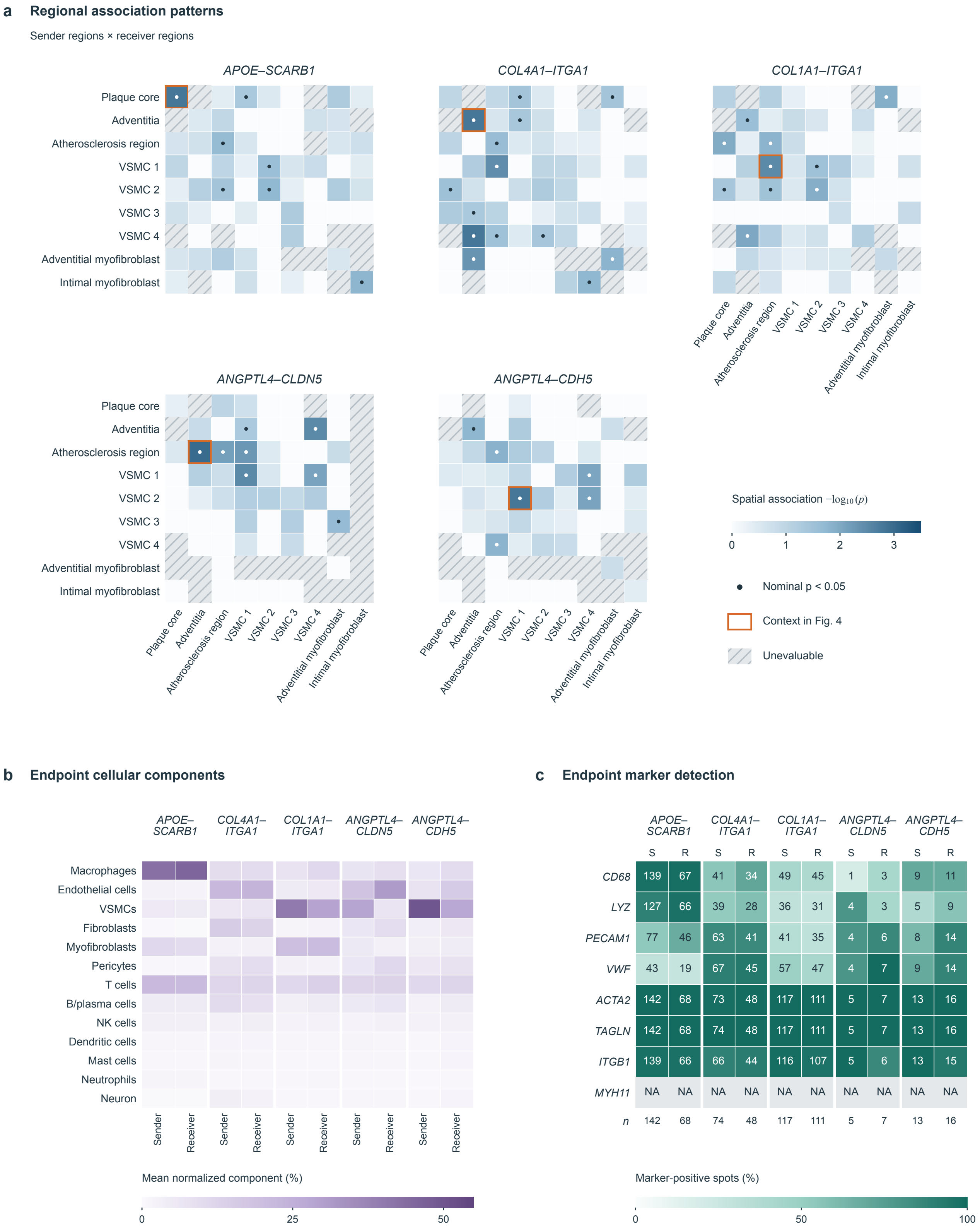

a Regional association patterns
Sender regions × receiver regions
APOE–SCARB1
COL4A1–ITGA1
COL1A1–ITGA1
Plaque core
Adventitia
Atherosclerosis region
VSMC 1
VSMC 2
VSMC 3
VSMC 4
Adventitial myofibroblast
Intimal myofibroblast
Plaque core
Adventitia
Atherosclerosis region
VSMC 1
VSMC 2
VSMC 3
VSMC 4
Adventitial myofibroblast
Intimal myofibroblast
ANGPTL4–CLDN5
ANGPTL4–CDH5
Plaque core
Adventitia
Atherosclerosis region
VSMC 1
VSMC 2
VSMC 3
VSMC 4
Adventitial myofibroblast
Intimal myofibroblast
Plaque core
Adventitia
Atherosclerosis region
VSMC 1
VSMC 2
VSMC 3
VSMC 4
Adventitial myofibroblast
Intimal myofibroblast
Plaque core
Adventitia
Atherosclerosis region
VSMC 1
VSMC 2
VSMC 3
VSMC 4
Adventitial myofibroblast
Intimal myofibroblast
Spatial association $-\log_{10}(p)$
0 1 2 3
Nominal p < 0.05
Context in Fig. 4
Unevaluable

b Endpoint cellular components
APOE–SCARB1
COL4A1–ITGA1
COL1A1–ITGA1
ANGPTL4–CLDN5
ANGPTL4–CDH5
Macrophages
Endothelial cells
VSMCs
Fibroblasts
Myofibroblasts
Pericytes
T cells
B/plasma cells
NK cells
Dendritic cells
Mast cells
Neutrophils
Neuron
Sender Receiver Sender Receiver Sender Receiver Sender Receiver Sender Receiver
Mean normalized component (%)
0 25 50

c Endpoint marker detection

| | APOE–SCARB1 | | COL4A1–ITGA1 | | COL1A1–ITGA1 | | ANGPTL4–CLDN5 | | ANGPTL4–CDH5 | |
|---|---|---|---|---|---|---|---|---|---|---|
| | S | R | S | R | S | R | S | R | S | R |
| *CD68* | 139 | 67 | 41 | 34 | 49 | 45 | 1 | 3 | 9 | 11 |
| *LYZ* | 127 | 66 | 39 | 28 | 36 | 31 | 4 | 3 | 5 | 9 |
| *PECAM1* | 77 | 46 | 63 | 41 | 41 | 35 | 4 | 6 | 8 | 14 |
| *VWF* | 43 | 19 | 67 | 45 | 57 | 47 | 4 | 7 | 9 | 14 |
| *ACTA2* | 142 | 68 | 73 | 48 | 117 | 111 | 5 | 7 | 13 | 16 |
| *TAGLN* | 142 | 68 | 74 | 48 | 117 | 111 | 5 | 7 | 13 | 16 |
| *ITGB1* | 139 | 66 | 66 | 44 | 116 | 107 | 5 | 6 | 13 | 15 |
| *MYH11* | NA | NA | NA | NA | NA | NA | NA | NA | NA | NA |
| *n* | 142 | 68 | 74 | 48 | 117 | 111 | 5 | 7 | 13 | 16 |

Marker-positive spots (%)
0 50 100

#### Supplementary Figure S3. Regional and cellular evidence for representative CAD candidates.

**a**, Association $p$ values across all 81 ordered region pairs for each of five channels in coronary array FW106005_v2. Rows denote senders and columns receivers, in the same order throughout. Dots mark nominal $p < 0.05$; outlined cells identify the five contexts profiled in panels b and c. Hatched cells are unevaluable. **b**, Mean normalized cellular components across unique sender and receiver spots of co-detected edges, retaining 13 broad groups from the author-derived cell2location annotations. **c**, Marker detection in the same endpoint sets: colour gives the percentage, numbers give detected spots, and $n$ gives endpoint-set size. S/R denote sender/receiver. NA indicates unavailable measurements. VSMC denotes vascular smooth muscle cell. These are mixed-cell Visium measurements. Supplementary Table S11 gives all 37 fine components, genetic mappings and assay-level external evidence.

### Figure S4

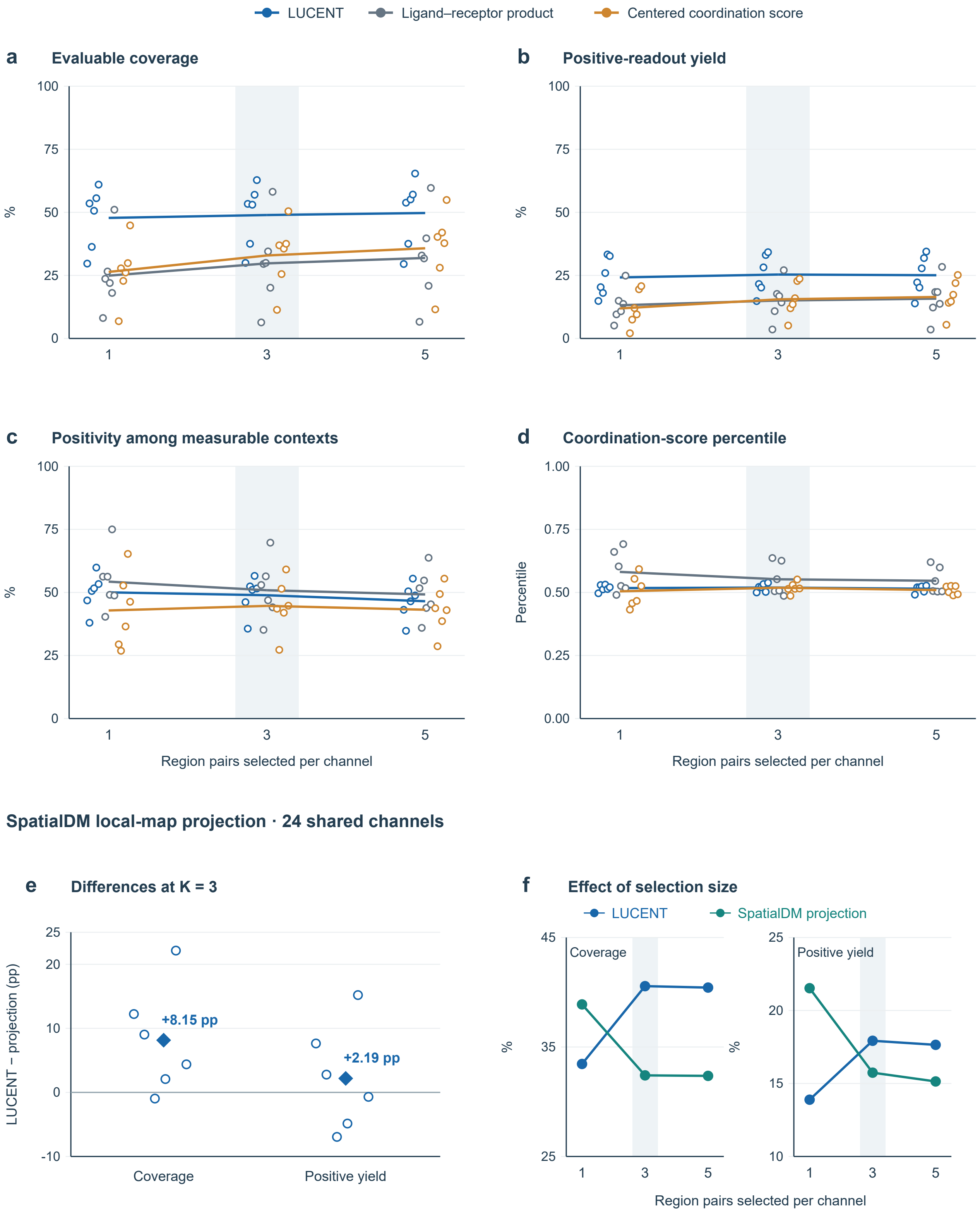

LUCENT
Ligand–receptor product
Centered coordination score
a Evaluable coverage
%
100
75
50
25
0
1
3
5
b Positive-readout yield
%
100
75
50
25
0
1
3
5
c Positivity among measurable contexts
%
100
75
50
25
0
1
3
5
Region pairs selected per channel
d Coordination-score percentile
Percentile
1.00
0.75
0.50
0.25
0.00
1
3
5
Region pairs selected per channel
SpatialDM local-map projection · 24 shared channels
e Differences at K = 3
LUCENT − projection (pp)
25
20
10
0
-10
+8.15 pp
+2.19 pp
Coverage
Positive yield
f Effect of selection size
LUCENT
SpatialDM projection
Coverage
%
45
35
25
1
3
5
Positive yield
%
25
20
15
10
1
3
5
Region pairs selected per channel

#### Supplementary Figure S4. Cross-sample readouts across nomination budgets.

**a–d**, Evaluable coverage, fixed-budget positive yield, positivity among measurable contexts and coordination-score percentile for three rankings. Nomination budgets of $K = 1$, 3 and 5 use 241, 234 and 225 eligible channels, respectively. Lines connect equal-array means; open circles show six target arrays. Unavailable nominations contribute zero to coverage and yield; conditional readouts average defined channel-level values. **e**, LUCENT-minus-SpatialDM-projection differences at $K = 3$ across 24 shared singleton channels: circles show arrays and diamonds their means. **f**, Coverage and positive yield across budgets for the same 24 channels. SpatialDM priorities are projected from native local maps. Shading marks $K = 3$. Positive readouts require evaluability and positive centred coordination; selection ties receive fractional weights. Source data, percentile definitions and complete denominators: Supplementary Table S14.

### Figure S5

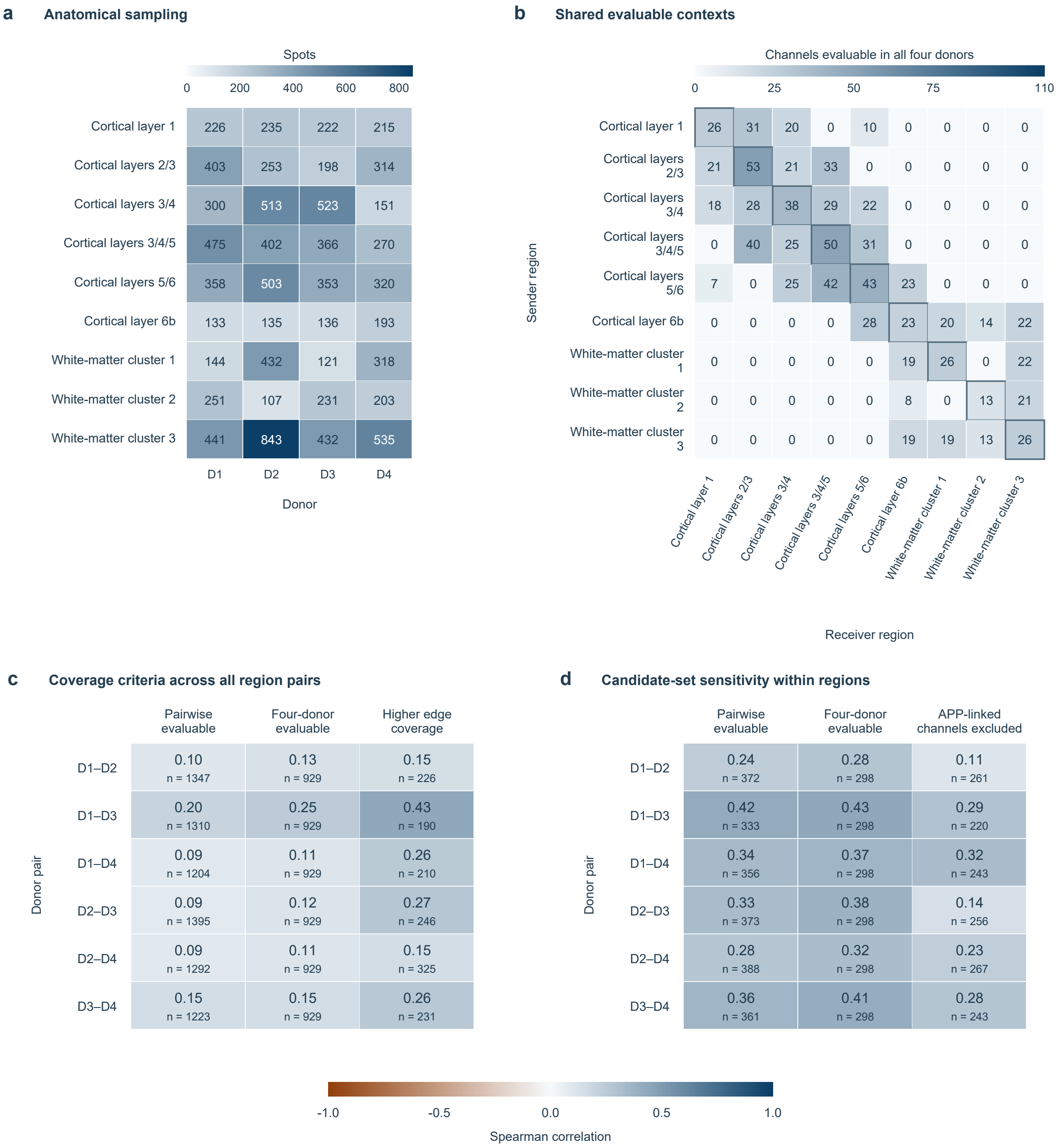


a Anatomical sampling
Spots
0 200 400 600 800
Cortical layer 1: 226 235 222 215
Cortical layers 2/3: 403 253 198 314
Cortical layers 3/4: 300 513 523 151
Cortical layers 3/4/5: 475 402 366 270
Cortical layers 5/6: 358 503 353 320
Cortical layer 6b: 133 135 136 193
White-matter cluster 1: 144 432 121 318
White-matter cluster 2: 251 107 231 203
White-matter cluster 3: 441 843 432 535
D1 D2 D3 D4
Donor

b Shared evaluable contexts
Channels evaluable in all four donors
0 25 50 75 110
Sender region
Cortical layer 1: 26 31 20 0 10 0 0 0 0
Cortical layers 2/3: 21 53 21 33 0 0 0 0 0
Cortical layers 3/4: 18 28 38 29 22 0 0 0 0
Cortical layers 3/4/5: 0 40 25 50 31 0 0 0 0
Cortical layers 5/6: 7 0 25 42 43 23 0 0 0
Cortical layer 6b: 0 0 0 0 28 23 20 14 22
White-matter cluster 1: 0 0 0 0 0 19 26 0 22
White-matter cluster 2: 0 0 0 0 0 8 0 13 21
White-matter cluster 3: 0 0 0 0 0 19 19 13 26
Cortical layer 1
Cortical layers 2/3
Cortical layers 3/4
Cortical layers 3/4/5
Cortical layers 5/6
Cortical layer 6b
White-matter cluster 1
White-matter cluster 2
White-matter cluster 3
Receiver region

c Coverage criteria across all region pairs
Pairwise evaluable
Four-donor evaluable
Higher edge coverage
Donor pair
D1–D2: 0.10 n = 1347; 0.13 n = 929; 0.15 n = 226
D1–D3: 0.20 n = 1310; 0.25 n = 929; 0.43 n = 190
D1–D4: 0.09 n = 1204; 0.11 n = 929; 0.26 n = 210
D2–D3: 0.09 n = 1395; 0.12 n = 929; 0.27 n = 246
D2–D4: 0.09 n = 1292; 0.11 n = 929; 0.15 n = 325
D3–D4: 0.15 n = 1223; 0.15 n = 929; 0.26 n = 231

d Candidate-set sensitivity within regions
Pairwise evaluable
Four-donor evaluable
APP-linked channels excluded
Donor pair
D1–D2: 0.24 n = 372; 0.28 n = 298; 0.11 n = 261
D1–D3: 0.42 n = 333; 0.43 n = 298; 0.29 n = 220
D1–D4: 0.34 n = 356; 0.37 n = 298; 0.32 n = 243
D2–D3: 0.33 n = 373; 0.38 n = 298; 0.14 n = 256
D2–D4: 0.28 n = 388; 0.32 n = 298; 0.23 n = 267
D3–D4: 0.36 n = 361; 0.41 n = 298; 0.28 n = 243

-1.0 -0.5 0.0 0.5 1.0
Spearman correlation

#### Supplementary Figure S5. Anatomical coverage and context-dependent score concordance in AD.

**a**, Visium spot counts across nine author-defined anatomical regions in four AD/early-AD donors. **b**, Channels evaluable in all four donors for each ordered region pair; outlined diagonal cells denote within-region contexts. Among 110 channels, the matrix contains 929 shared channel–interface candidates, including 298 within regions. **c**, Spearman score correlations across all region pairs using pairwise-evaluable candidates, the four-donor common set or higher edge coverage. Higher coverage requires at least 50 spatial edges and ten ligand-and-receptor-positive edges in each compared donor. **d**, Within-region correlations using pairwise-evaluable candidates, the four-donor common set or candidates remaining after exclusion of channels genetically linked to the *APP* locus. Cells in **c** and **d** show correlation and candidate count ($n$). Six donor pairs share four donors. Source data and complete coverage records: Supplementary Table S15.

### Figure S6

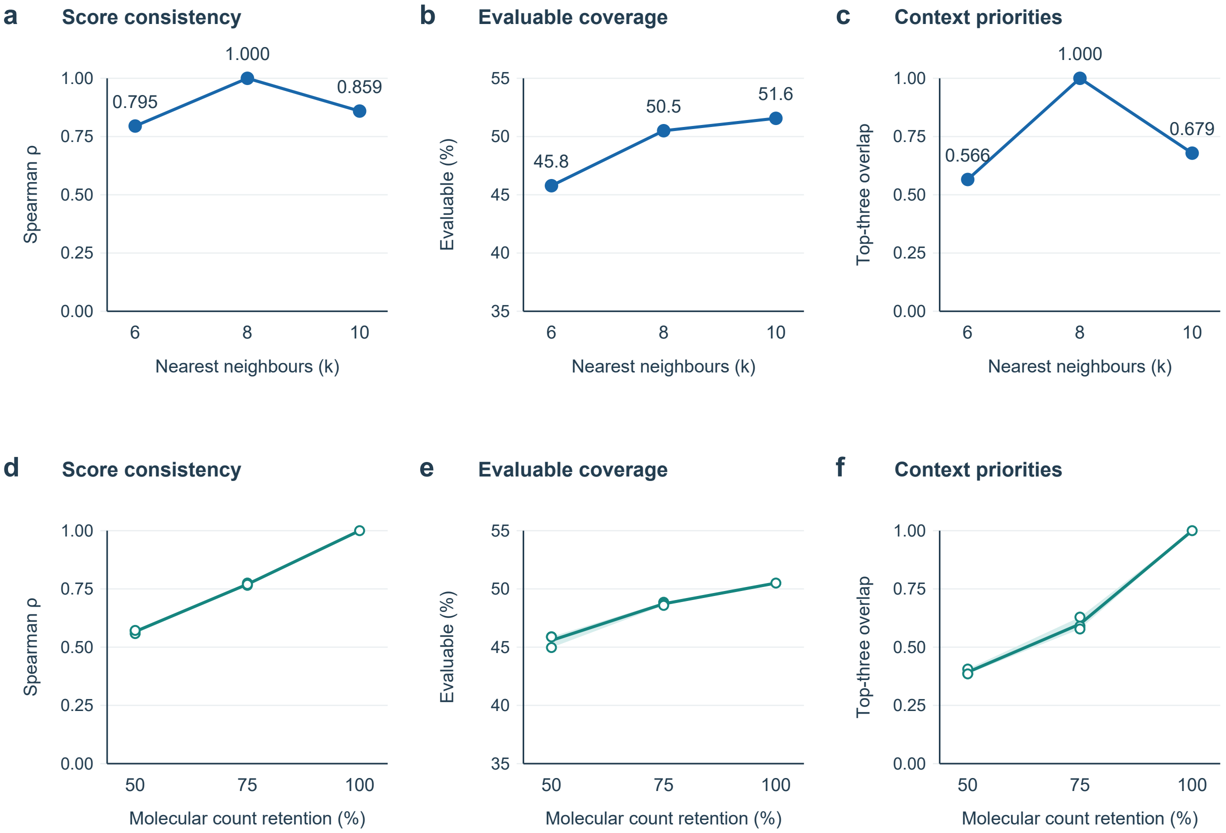


a Score consistency
Spearman ρ
1.00
0.75
0.50
0.25
0.00
0.795
1.000
0.859
6
8
10
Nearest neighbours (k)

b Evaluable coverage
Evaluable (%)
55
50
45
40
35
45.8
50.5
51.6
6
8
10
Nearest neighbours (k)

c Context priorities
Top-three overlap
1.00
0.75
0.50
0.25
0.00
0.566
1.000
0.679
6
8
10
Nearest neighbours (k)

d Score consistency
Spearman ρ
1.00
0.75
0.50
0.25
0.00
50
75
100
Molecular count retention (%)

e Evaluable coverage
Evaluable (%)
55
50
45
40
35
50
75
100
Molecular count retention (%)

f Context priorities
Top-three overlap
1.00
0.75
0.50
0.25
0.00
50
75
100
Molecular count retention (%)

#### Supplementary Figure S6. Neighbourhood and count-depth sensitivity.

**a–c**, Coordination-score consistency, evaluable coverage and top-three context overlap for directed neighbourhoods with $k = 6, 8$ (default) and 10. **d–f**, Corresponding readouts after retaining 50%, 75% or 100% of molecular counts. Thinning points show three fixed realizations; lines join their means and shading spans their ranges. The unthinned baseline contributes one observation. Spearman correlations compare signed scores across commonly evaluable contexts. Coverage uses all 23,976 registered CAD hypotheses in coronary array FW106005_v2. Fractional top-three overlap uses 234 baseline-eligible channels, with boundary ties shared and unavailable nominations consuming budget. Each configuration retains the regional labels and complete receiver pools; expression transformations are reconstructed after thinning. Source data: Supplementary Table S18.

### Figure S7

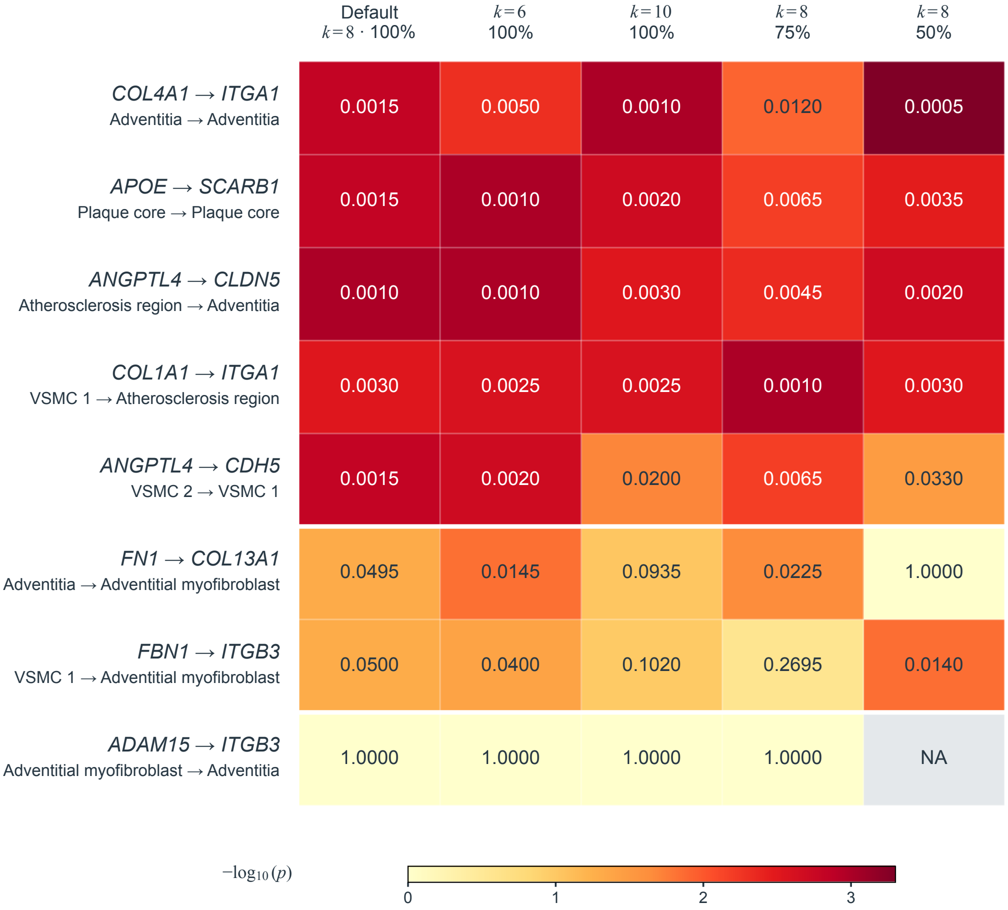

Default $k=8$ · 100%
$k=6$ 100%
$k=10$ 100%
$k=8$ 75%
$k=8$ 50%
*COL4A1 → ITGA1* Adventitia → Adventitia
0.0015 0.0050 0.0010 0.0120 0.0005
*APOE → SCARB1* Plaque core → Plaque core
0.0015 0.0010 0.0020 0.0065 0.0035
*ANGPTL4 → CLDN5* Atherosclerosis region → Adventitia
0.0010 0.0010 0.0030 0.0045 0.0020
*COL1A1 → ITGA1* VSMC 1 → Atherosclerosis region
0.0030 0.0025 0.0025 0.0010 0.0030
*ANGPTL4 → CDH5* VSMC 2 → VSMC 1
0.0015 0.0020 0.0200 0.0065 0.0330
*FN1 → COL13A1* Adventitia → Adventitial myofibroblast
0.0495 0.0145 0.0935 0.0225 1.0000
*FBN1 → ITGB3* VSMC 1 → Adventitial myofibroblast
0.0500 0.0400 0.1020 0.2695 0.0140
*ADAM15 → ITGB3* Adventitial myofibroblast → Adventitia
1.0000 1.0000 1.0000 1.0000 NA
$-\log_{10}(p)$
0 1 2 3

#### Supplementary Figure S7. Association evidence across fixed perturbations.

Calibrated association $p$ values for eight preselected CAD contexts: five biological examples, two threshold-adjacent controls (baseline $p = 0.0495$ and $0.0500$) and one non-positive control. Columns show the default neighbourhood ($k = 8$) and full counts, $k = 6$ or $10$, and 75% or 50% count retention with $k = 8$. Thinning uses the first fixed realization. Numbers are $p$ values; colour encodes $-\log_{10}(p)$, and grey denotes an unavailable estimate. Perturbed results use nested-calibration runs with 999 inner draws, 1,999 outer simulations and complete receiver pools. Sender and receiver labels identify ordered tissue contexts. VSMC denotes vascular smooth muscle cell; “Atherosclerosis region” displays the author label “VMSC - Atherosclerosis” [sic], and “Adventitial myofibroblast” displays “Advent. Myofibroblast”. Source data: Supplementary Table S18.

### Supplementary Tables

The numbered entries below summarize the accompanying supplementary workbooks and source tables. The combined workbook (`Supplementary_Tables.xlsx`) contains 14 tables (Supplementary Tables S1, S2, S4, S9, S11, S12, S14, S15, S16, S17, S18, S19, S20 and S21) alongside a worksheet directory, field dictionary and provenance index; the remaining seven tables (Supplementary Tables S3, S5, S6, S7, S8, S10 and S13) are provided as dedicated workbooks, accompanied by external benchmark TSVs for S13 and supporting source archives (Supplementary_Source_Tables.zip and table-specific archives). Section- and stage-specific spatial $q$ values use BH adjustment.

**Supplementary Table S1. Null rejection, evaluability and simulation applicability.** Simulation calibration summaries across null regimes, evaluability denominators and applicability records.

**Supplementary Table S2. Signal recovery and paired power comparisons.** Detection rates, paired power differences and non-inferiority intervals across latent signal loadings.

**Supplementary Table S3. Full-family BH adjustment in simulated CAD and CRC S3 sections.** Discovery counts, empirical FDR and its Monte Carlo standard error, and recovery of injected signals under each reporting rule, tabulated for all injected interfaces and for those with nonconstant endpoint margins.

**Supplementary Table S4. CAD spatial results, genetic provenance and fine-mapping annotations.** Complete candidate-level spatial readouts, variant-to-channel provenance, leave-one-locus-out checks and SuSiE-RSS fine-mapping annotations.

**Supplementary Table S5. Functional genetic support for CAD ligand and receptor candidates.** Follows 196 qualified loci through their endpoint genes and nominated channels, recording Open Targets signal-to-gene predictions, coronary peak–expression correlations and promoter contacts in coronary artery smooth muscle cells.

**Supplementary Table S6. Functional genetic support for CRC, AMD and AD ligand and receptor candidates.** Three trait-specific sheets record qualified loci, endpoint assignments, evidence sources and nominated channels, alongside overview and resource-coverage sheets.

**Supplementary Table S7. Staged-calibration results for BH-selected spatial hypotheses.** The 678 discoveries use the combined CAD rule, deep results for CRC and AMD and ultra-deep results for AD. Each entry identifies the section, channel and ordered interface. The locus index links to Supplementary Tables S5 and S6.

**Supplementary Table S8. Tissue-gradient calibration, matched-background comparisons and sensitivity analyses.** Provides four-stratum full-pool calibration, matched-pair contrasts and gradient-injection power simulations across the nine BH-selected CAD interfaces; matched background gene-pair evaluations in CAD and AMD; anatomical-stratum variance calibration simulations and own-*APOE* contrasts in AMD; near-minus-annular distance contrasts for coronary *ANGPTL4* branches; and depth-conditioned sensitivity readouts for CAD, AMD and CRC. The nine CAD rows report deep and ultra-deep $p$ values alongside the final family BH value. Supplementary Data 2 (`S8/validation/`) provides matched pairs, distance contrasts and simulation records.

**Supplementary Table S9. Genetic, spatial and functional evidence for CAD, CRC and AMD candidates.** Sheets a–e contain representative biological evidence, CAD target readouts, CRC donor-level functional summaries and AMD marker counts. Cellular annotations cover the representative CAD candidate set profiled in sheets a–b. Sheets f–i provide all 11,570 CRC discovery hypotheses, 8,811 variant-to-channel mapping records, 14-section sample/QC scope and discovery summaries; sheets j–k contain the donor and section inputs for Fig. 4d,e. Mapping records retain the GWAS preparation identifier alongside the CRC Visium sections described in Methods, and accompanying source records include all Fig. 4 panel data, CRC section-level functional effects and five-pair sensitivity, the complete CAD nomination union, and complete AMD marker-comparison coverage records.

**Supplementary Table S10. Conditional calibration at either endpoint and simulations of receiver-side ligand expression.** Paired directional $p$ values, endpoint-specific spatial parameters and Spearman rank correlations cover 24 focal hypotheses across 26 section-level observations, including both CRC source sections. Simulation sheets give rejection and detection rates under varying own-ligand and neighbour effects, alongside paired Visium own-ligand sensitivity readouts for eight CAD interfaces and three AD cortical channels, donor-specific Xenium values and paired shared-state simulations. The companion archive Supplementary_Table_S10_continuous.zip contains the optional continuous adjustment, paired observed results, simulation decisions and summaries.

**Supplementary Table S11. CAD molecular and cellular-context evidence.** Integrated cellular composition, marker detection, genetic mappings, assay-level external evidence and final calibration for the five Supplementary Fig. S3 cases.

**Supplementary Table S12. Native method readouts for the five CAD channels in Supplementary Fig. S3.** Exact ligand–receptor entries and collagen receptor complexes are identified separately for coronary section FW106005_v2, reporting EdgeMap annotation ranks, SpatialDM global $z$ ranks and local results, COMMOT transport ranks, gsMap spot-level CAD association and the eight directly mapped variants with PIP $\geq 0.5$.

**Supplementary Table S13. Paired simulated receiver fields and external tool benchmarks.** Paired summaries and 512 world–condition records underlie the coronary geometry simulations in Fig. 2e,f, and ten-setting Visium and Xenium benchmark records underlie the external comparisons with SpatialDM and LIANA+ in Fig. 2g,h, including native and matched $k = 8$ graphs, per-method evaluability denominators, ligand Moran's $I$ and coverage-threshold sensitivity. Additional worksheets and accompanying source archives provide four independent Poisson–lognormal settings, the CRC S3 *MDK–LRP1* same-score calibration check, spatial dependence stress tests and the same-score Moran spectral randomization benchmark; Supplementary Table S8 and Supplementary Data 2 report the CAD and CRC S3 comparison of genetically nominated channels with matched catalogue channels lacking a trait-mapped endpoint.

**Supplementary Table S14. Complete fixed-budget cross-array comparisons.** Sheets S14a–f report all-budget coverage, positive yield, per-array readouts, paired comparisons and the 24-channel SpatialDM comparison. Sheets S14g–j provide the *APOE*-endpoint exclusion comparisons, per-array readouts, budget summaries and channel membership. Sheets S14k–l report fixed-budget nominal target support overall and across anatomical boundaries for 234 channels on six CAD arrays, with fractional weights for tied source nominations.

**Supplementary Table S15. Anatomically matched AD coordination, sensitivity and hypothesis tracking.** Workbook sheets S15a–f retain the global score comparisons. Accompanying focused-tracking tables contain all 75 source candidates, 300 source/target records (600 endpoint footprint-environment records), D1 fixed-budget and stage-specific calibration, locus assignments, detection coverage and SPOTlight footprint environments.

**Supplementary Table S16. Adult macular AMD candidates, genetic provenance and anatomical footprints.** Complete candidate-level spatial readouts, genetic mappings and anatomical summaries across the adult macular Xenium sections.

**Supplementary Table S17. Shared *APOE* genetic source, four-donor cellular contexts and SorLA functional evidence.** Primary spatial comparisons across four donors, shared *APOE* variant provenance and literature-curated functional perturbation evidence. S17a lists each variant once with a representative channel. S16c and S17b report the receptor branches.

**Selected within-lesion coordination scores from Supplementary Table S17i.**

| Channel | CNV donor | Centred score $T_h$ | Spatial edges | Receiver cells |
|---|---|---|---|---|
| *APOE–SORL1* | 1 | 0.001805 | 2,931 | 678 |
| *APOE–SORL1* | 2 | −0.000907 | 252 | 131 |
| *APOE–ABCA1* | 1 | 0.000666 | 2,931 | 678 |
| *APOE–ABCA1* | 2 | 0.001132 | 252 | 131 |
| *APOE–TREM2* | 1 | 0.005967 | 2,931 | 678 |
| *APOE–TREM2* | 2 | 0.003518 | 252 | 131 |

Coordination scores are computed over all macrophages and within-lesion directed edges (including zero-expression endpoints); Supplementary Table S17i reports scores for each anatomical subset, and Supplementary Table S8 (“AMD references”, scope = lesion) reports corresponding within-lesion nominal $p$ values under both receiver references, keyed by sample and receptor.

**Supplementary Table S18. Neighbourhood, measurement-depth and receiver-reference sensitivity.** Complete perturbation summaries across $k \in \{6, 8, 10\}$, count thinning and the eleven-case reference-sensitivity comparison.

**Supplementary Table S19. Portable example and reproduction records.** Expected outputs, environment checks and file checksums for the isolated Linux/CPython 3.11 reproduction benchmark (B07_FINITE_PORTABLE_20261022_R2).

**Supplementary Table S20. Application versions, computational cost and scalable NNGP64 benchmarks.** Application-specific AD/CAD rules, UKB-versus-1000 Genomes reference-panel version comparisons, recorded staged-calibration runtimes for the original benchmark families and CRC scope are retained in sheets S20a–c; S20d reports exact-versus-NNGP64 large-pool benchmarks up to 100,000 cells, S20e reports concordance and compute savings on the fixed 603-hypothesis AMD CNV 1 benchmark, and S20f reports ultra-sparse correlated-field calibration diagnostics.

**Supplementary Table S21. Study samples and comparison chronology.** Application overview, original dataset accessions, sample crosswalks and the original chronology of target reuse before UKB reanalysis; CRC section-level scope and QC are retained in Supplementary Table S9h, and the SEA-AD middle temporal gyrus MERFISH dataset used solely for the 100,000-cell NNGP64 engineering stress test [45] is listed alongside the four empirical applications in sheet S21c (`APPLICATION_OVERVIEW.tsv`).

### Supplementary Data

An accompanying supplementary-table source index (`SUPPLEMENTARY_SOURCE_INDEX.tsv`) links supplementary tables to their source files and checksums. Spatial results include all candidate identities and evaluability states; genetic records retain the mapping witnesses and optional posteriors. Comparison data retain all tested budgets, source weights and target readouts.

**Supplementary Data 1. Tissue-context rankings within genetically nominated channels (Supplementary_Data_1_within_channel_rankings.zip).** Context-level scores for five source sections accompany the within-channel correlations, changes in the top three, comparisons by edge count and detection coverage, and CAD target-array readouts, together with a data dictionary and checksums.

**Supplementary Data 2. Source records for tissue-context sensitivity and Fig. 2 simulations (Supplementary_Data_2_context_sources.zip).** Matched comparisons, simulation worlds and plotting data underlying Supplementary Tables S8 and S13.

**Supplementary Data 3. Complete staged-calibration families (Supplementary_Data_3_deep_families.zip).** All 45,680 hypotheses across six source sections, with full-family results, checksums and numerical audits.

### Reproducibility Instructions

The portable example reconstructs the supplied CAD mapping, spatial graph and expression transformation, runs full nested calibration and exports an offline report in an isolated Linux x86_64/CPython 3.11 environment. Launch commands, dependency specifications and the portable input fixture are provided in the accompanying reproduction archive and the LUCENT GitHub repository; Supplementary Table S19 records expected outputs, environment checks and file checksums. LUCENT is distributed under the MIT License.
