## Supplementary Tables and Data for "Tracing genetic risk loci to spatially resolved ligand–receptor hypotheses": SupplementaryFigS1_Calibration_and_Power.pdf

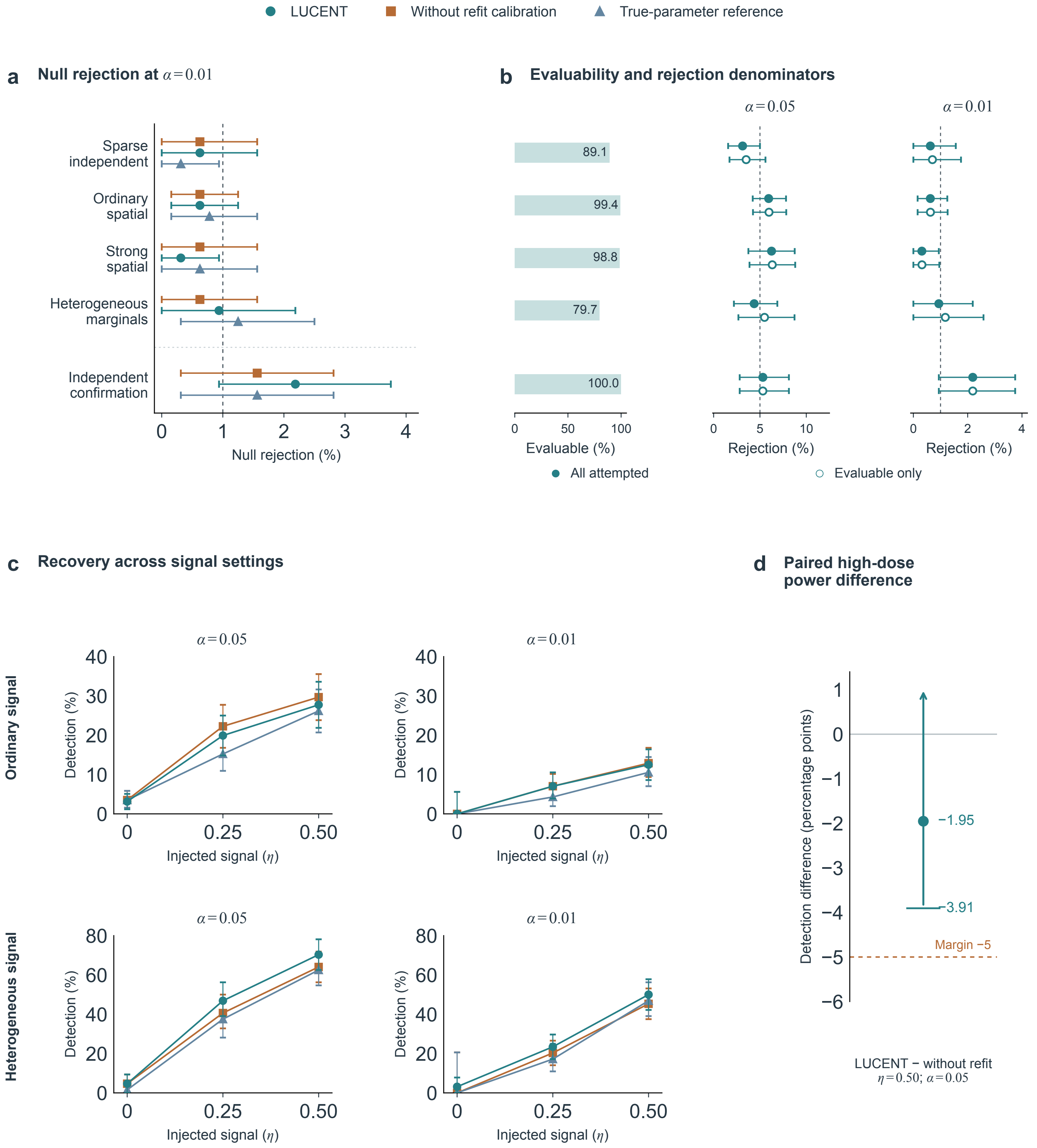



**e Single-test tail calibration**

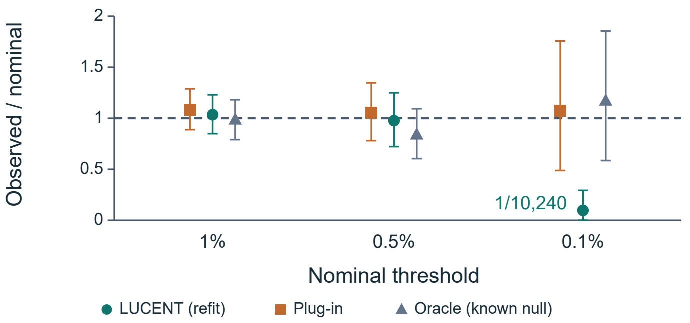



**f Discoveries at each calibration stage**

| | | True / false discoveries | |
| --- | --- | --- | --- |
| **Geometry** | **Calibration** | **BH** | **BY** |
| CAD | Deep | 0 / 0 | 0 / 0 |
| CAD | Deep + ultra | **76 / 3** | 0 / 0 |
| CRC S3 | Deep | **611 / 26** | 0 / 0 |
| CRC S3 | Ultra only | 248 / 5 | 101 / 1 |

Counts summed across 16 mixed-signal sections per geometry.
