## Supplementary Tables and Data for "Tracing genetic risk loci to spatially resolved ligand–receptor hypotheses": SupplementaryFigS2_CAD_Regional_Plots.pdf

### S2a CAD regional association and fine mapping

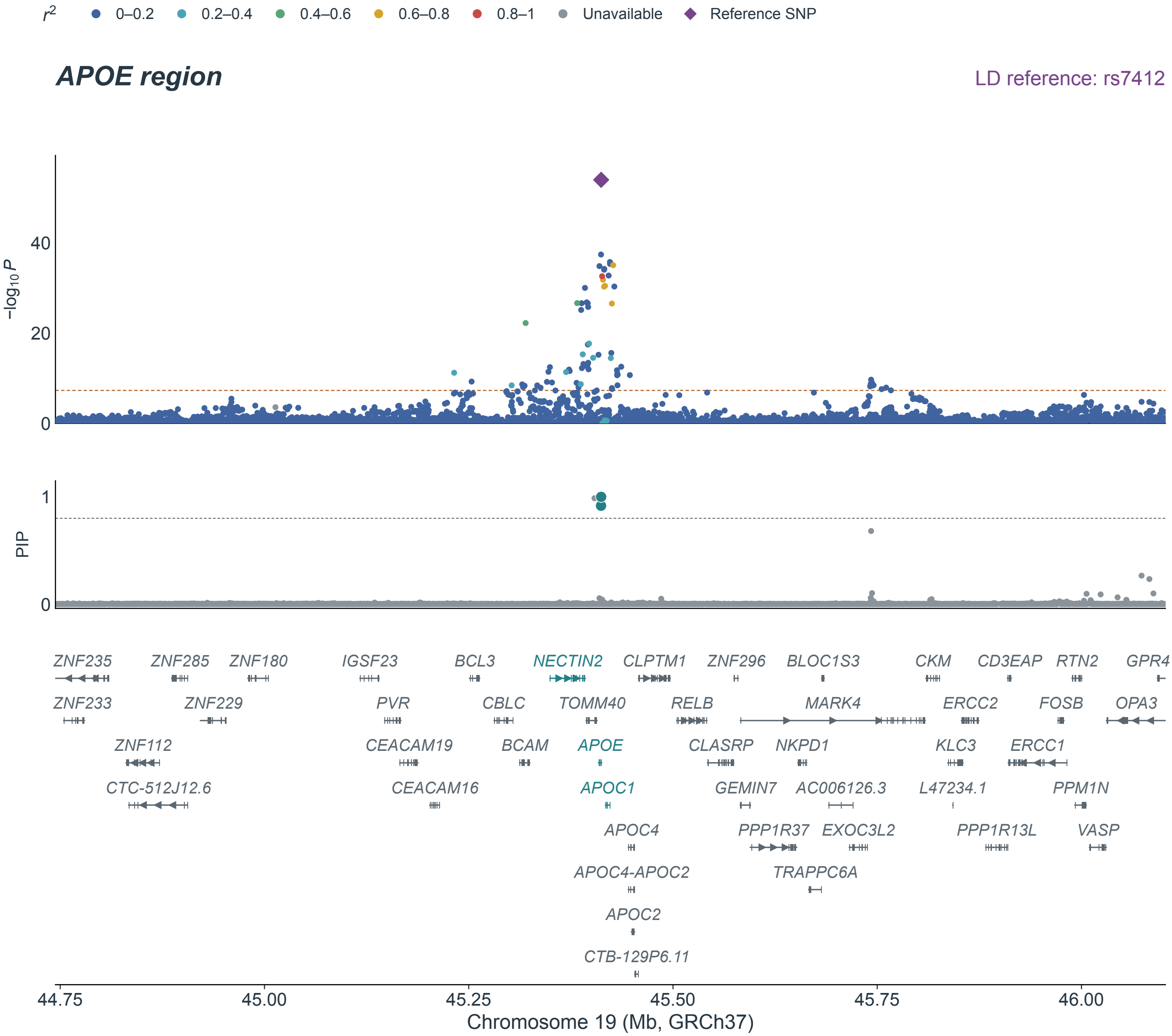

### S2b CAD regional association and fine mapping

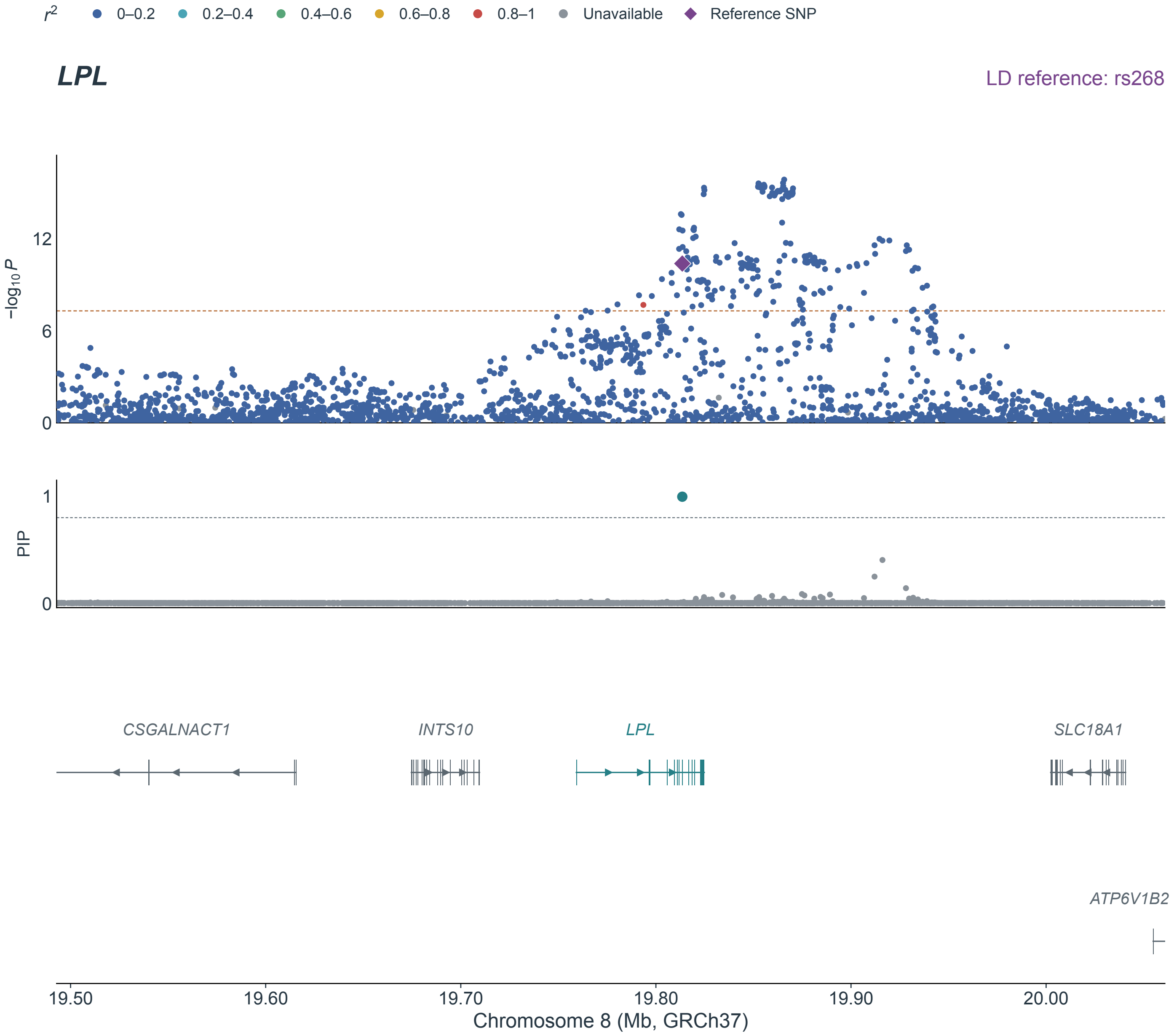

### S2c CAD regional association and fine mapping

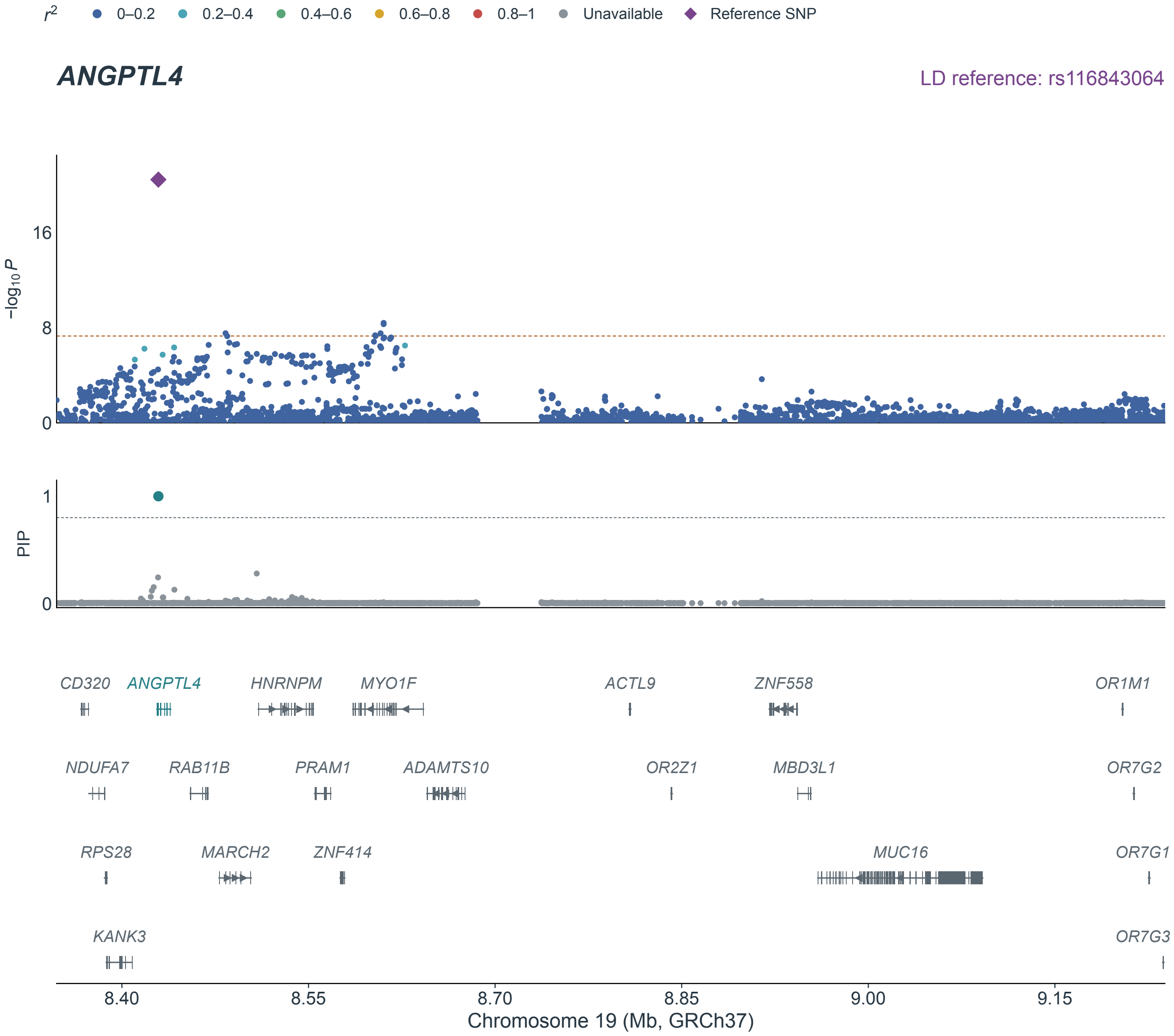

### S2d CAD regional association and fine mapping

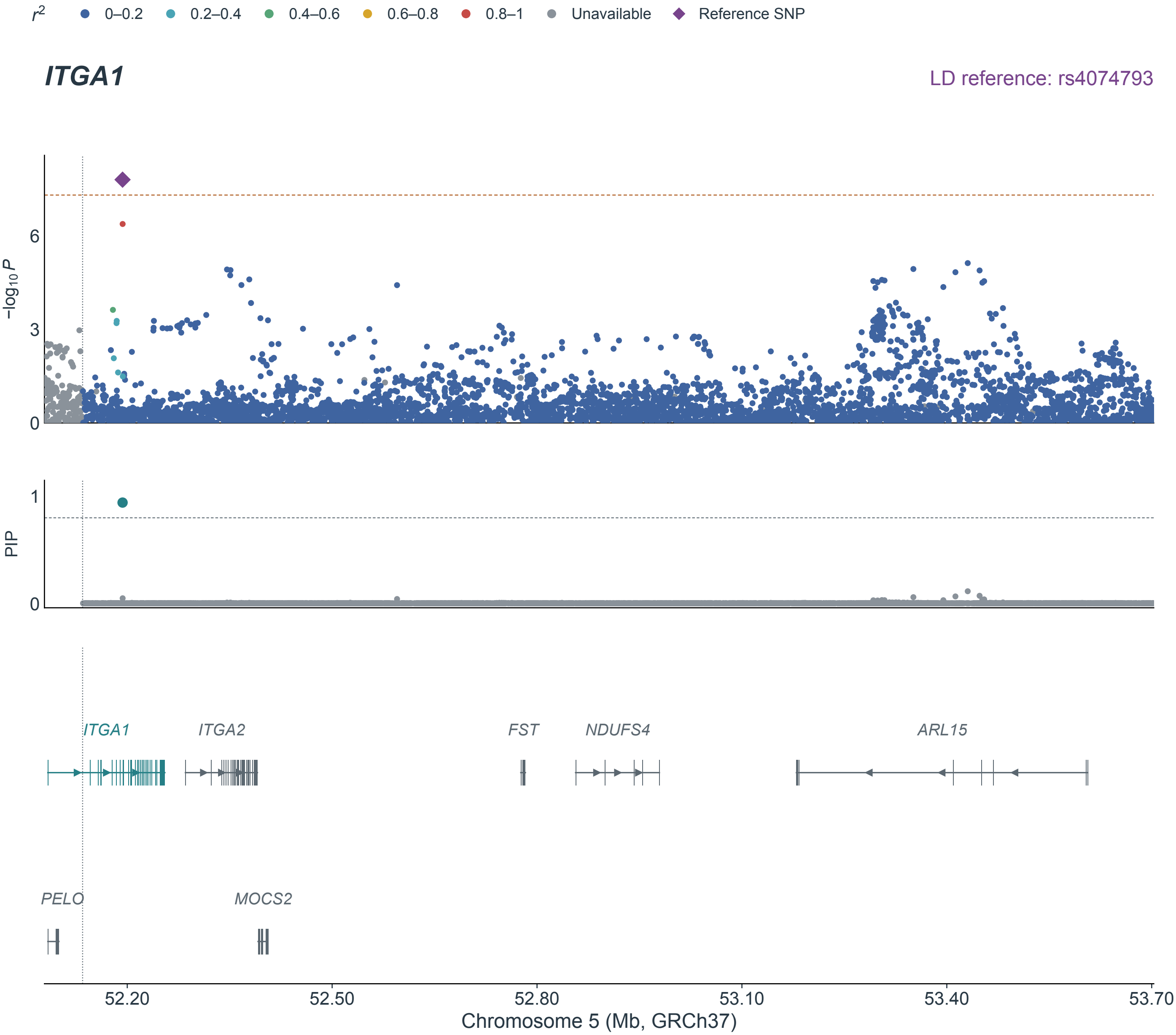

### S2e CAD regional association and fine mapping

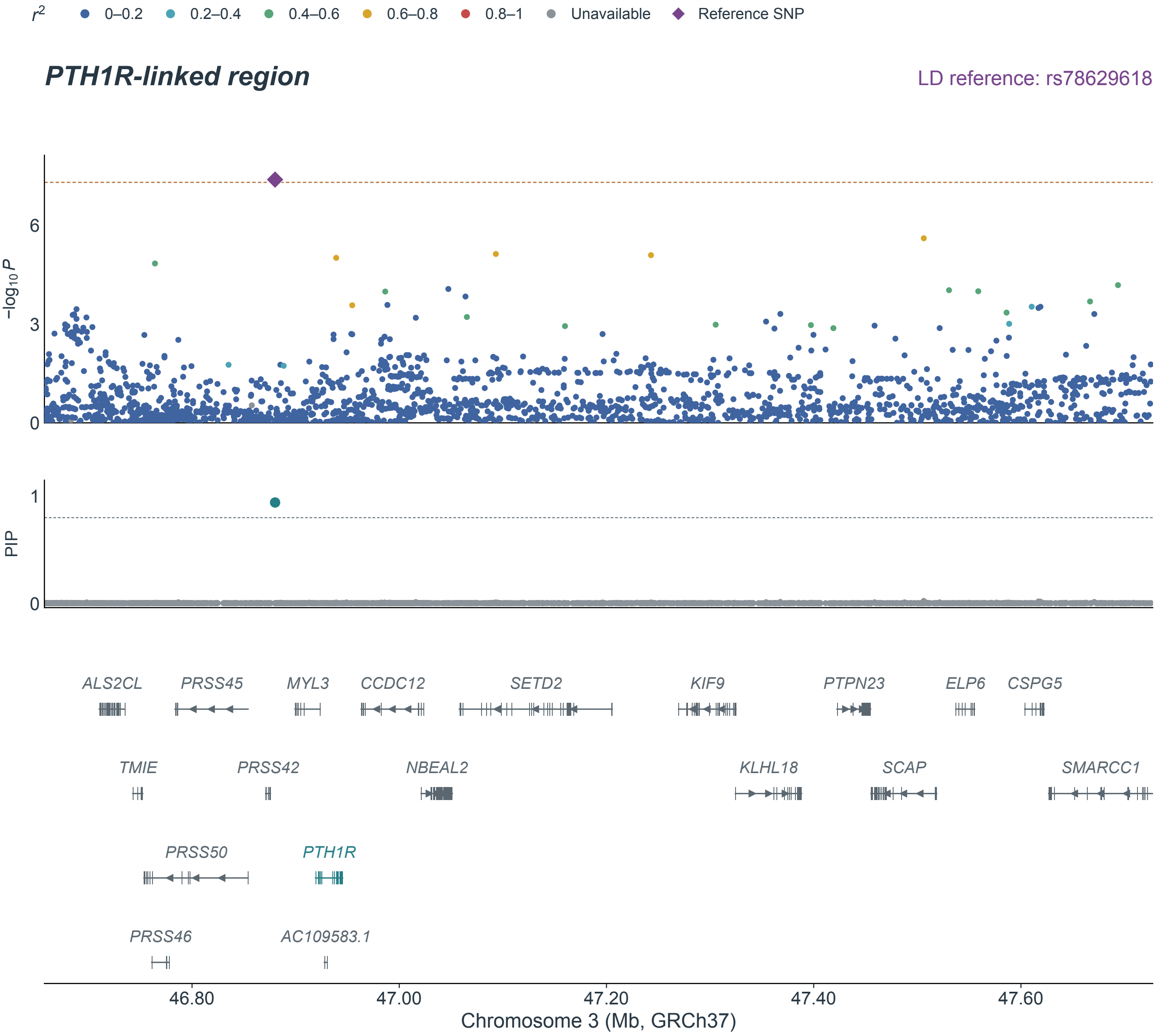

### S2f CAD regional association and fine mapping

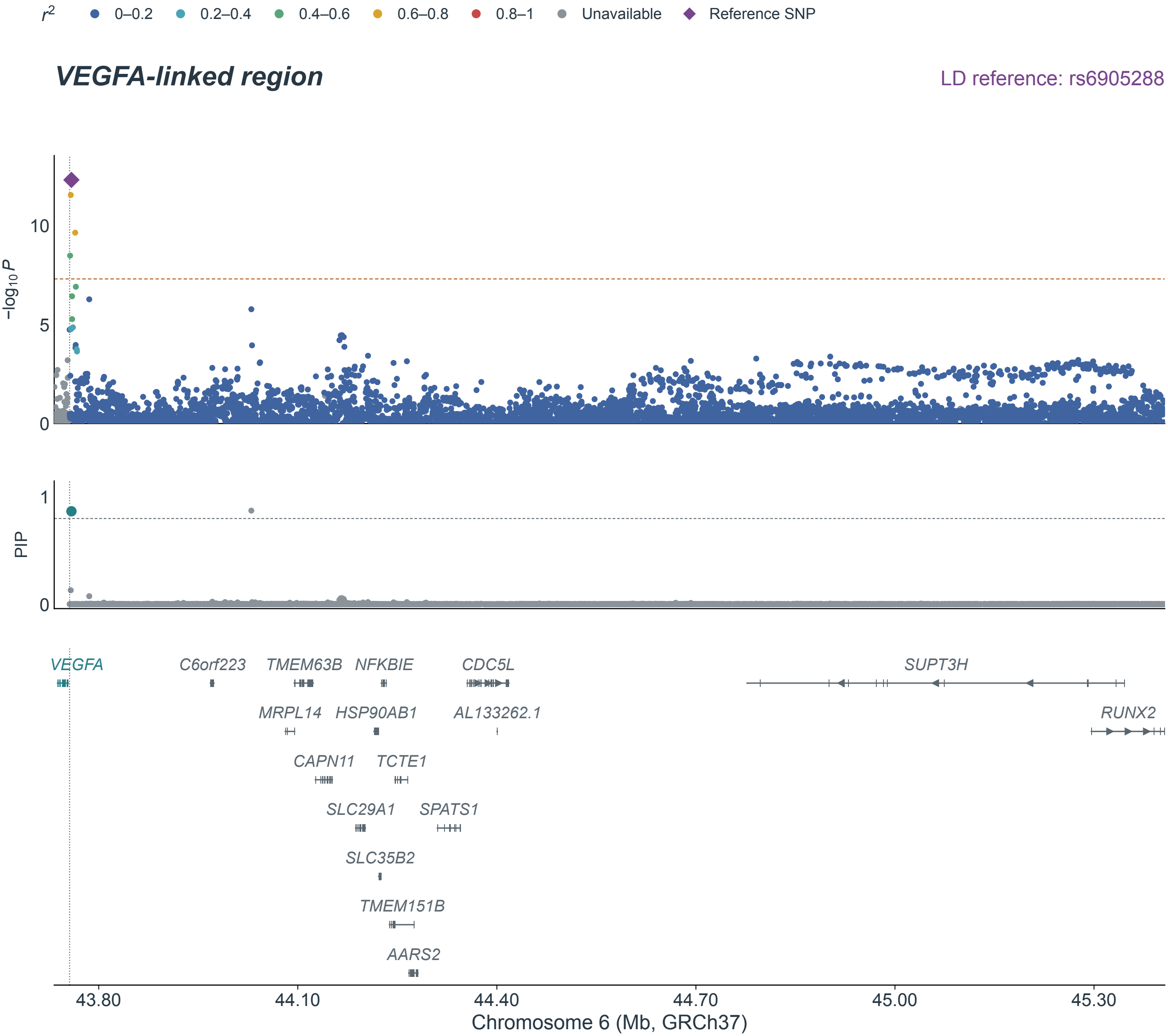

### S2g CAD regional association and fine mapping

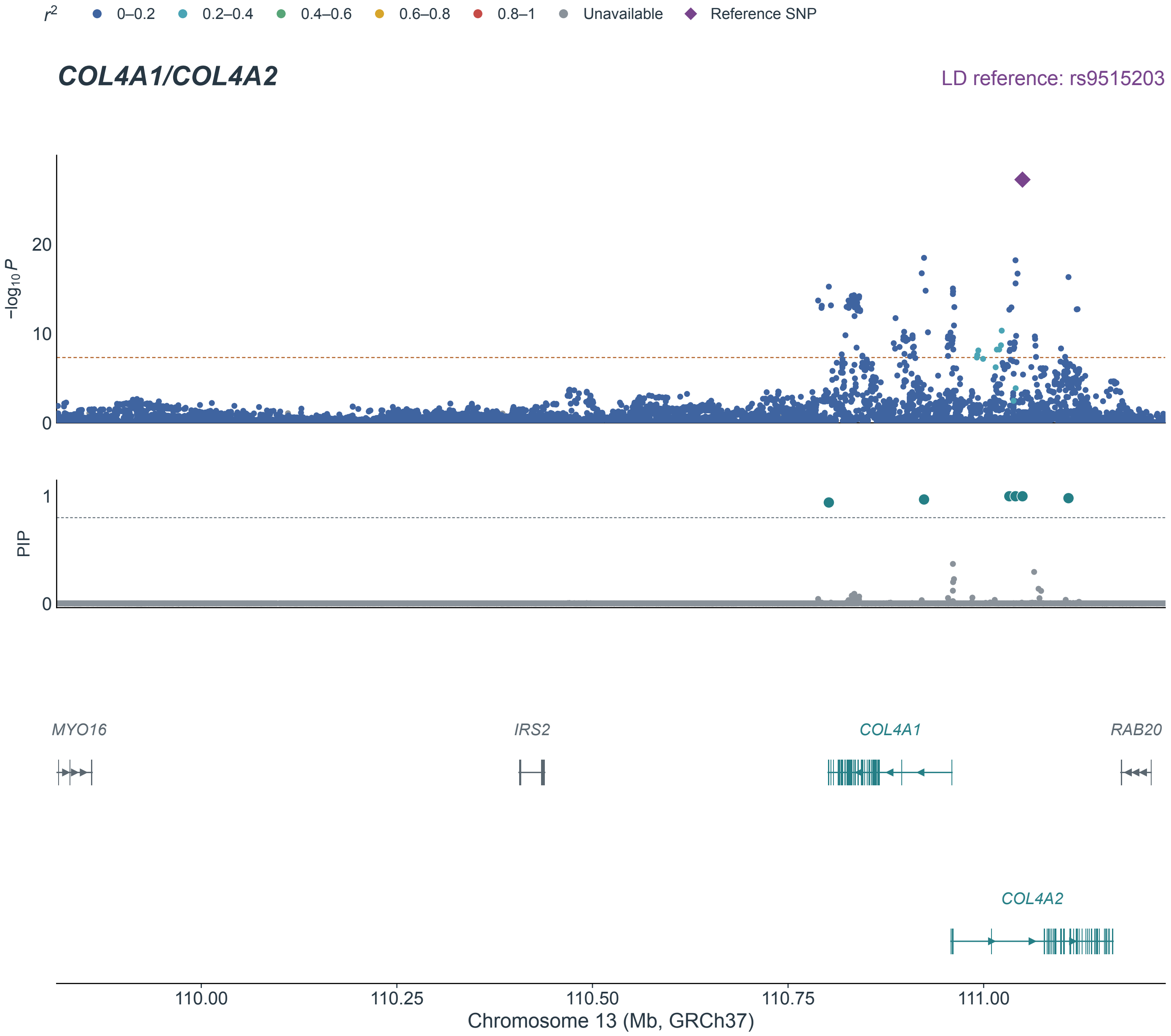

### S2h CAD regional association and fine mapping

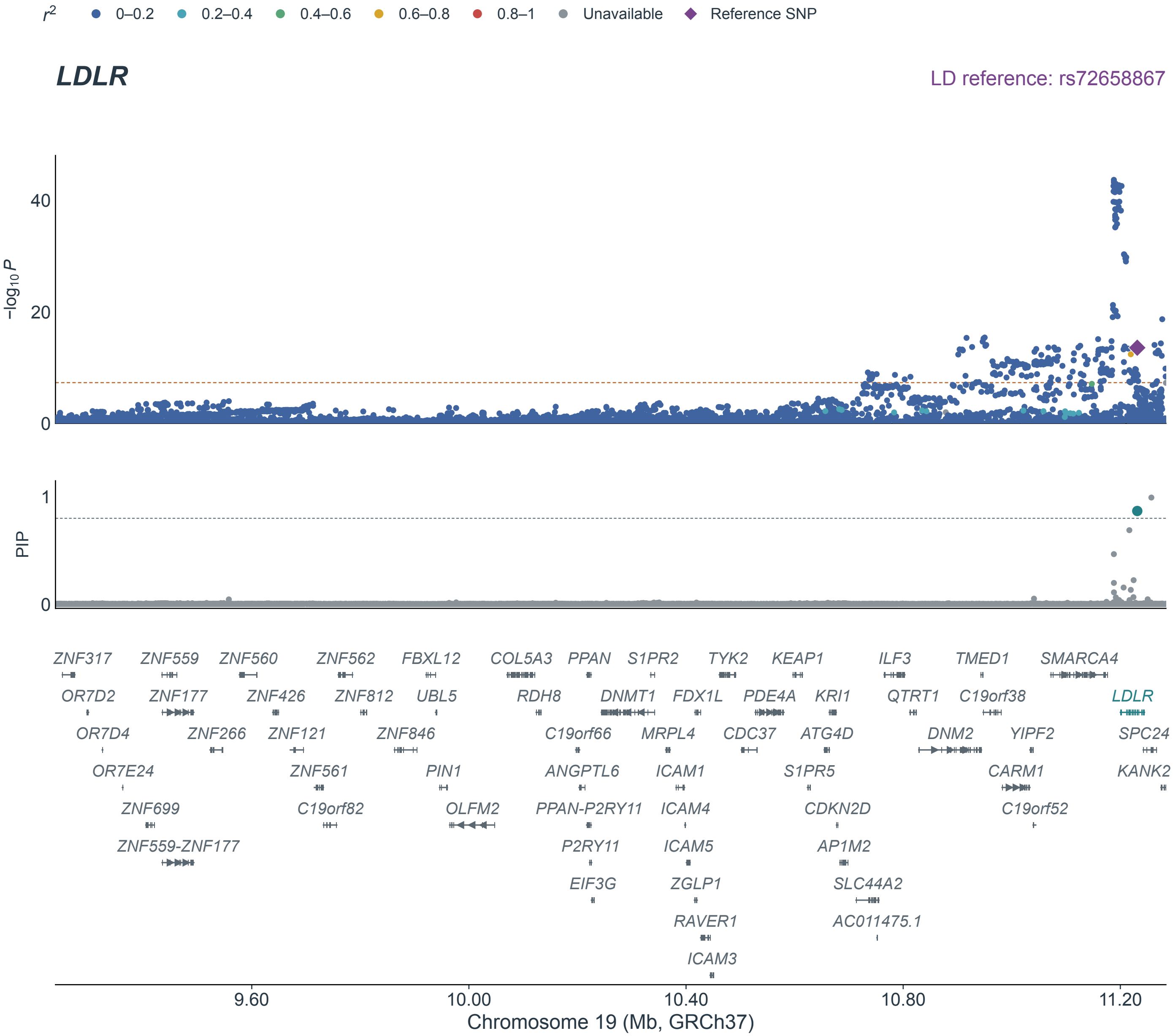

### S2i CAD regional association and fine mapping

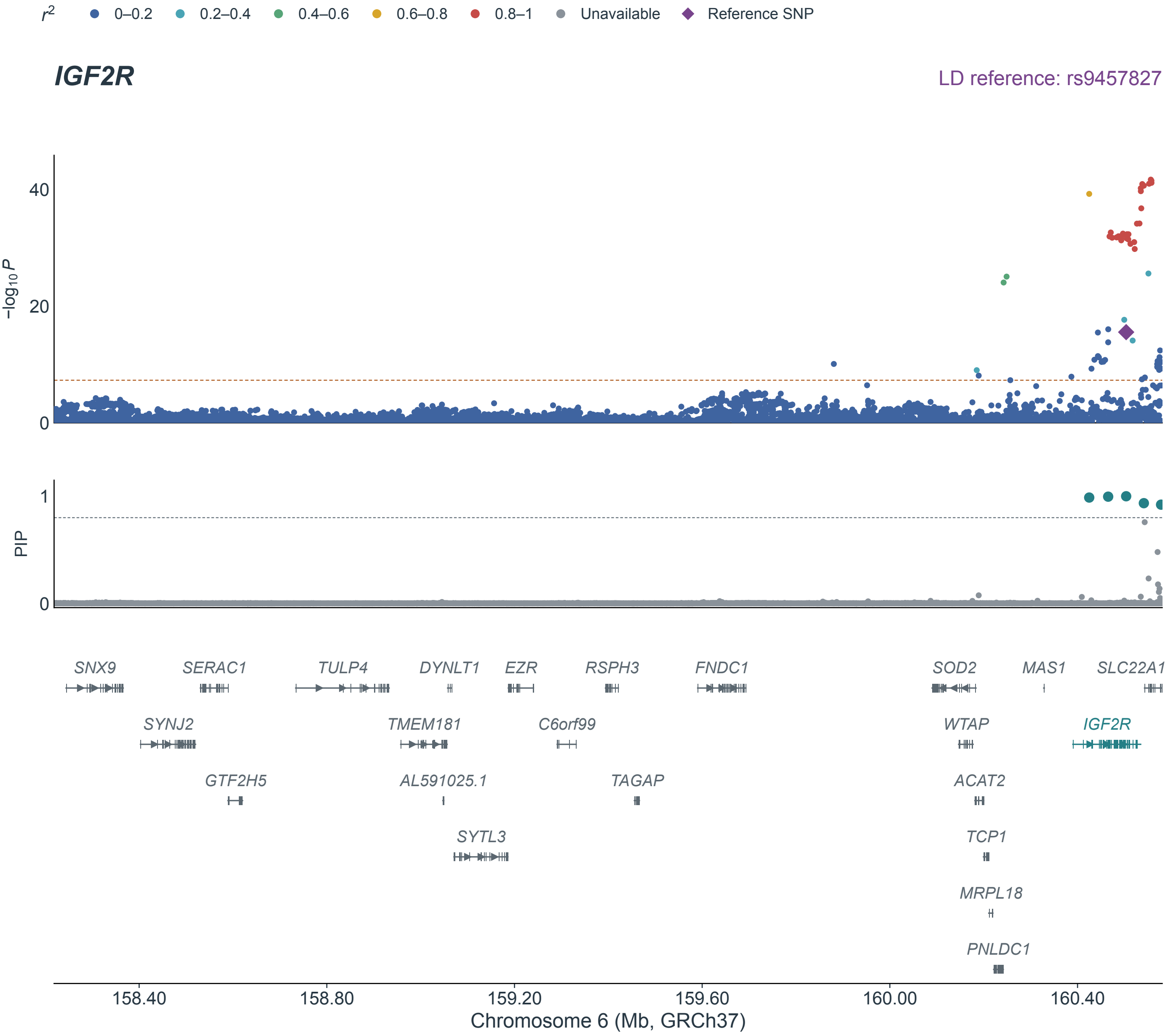
