## Supplementary Tables and Data for "Tracing genetic risk loci to spatially resolved ligand–receptor hypotheses": SupplementaryFigS3_CAD_Cellular_Evidence.pdf

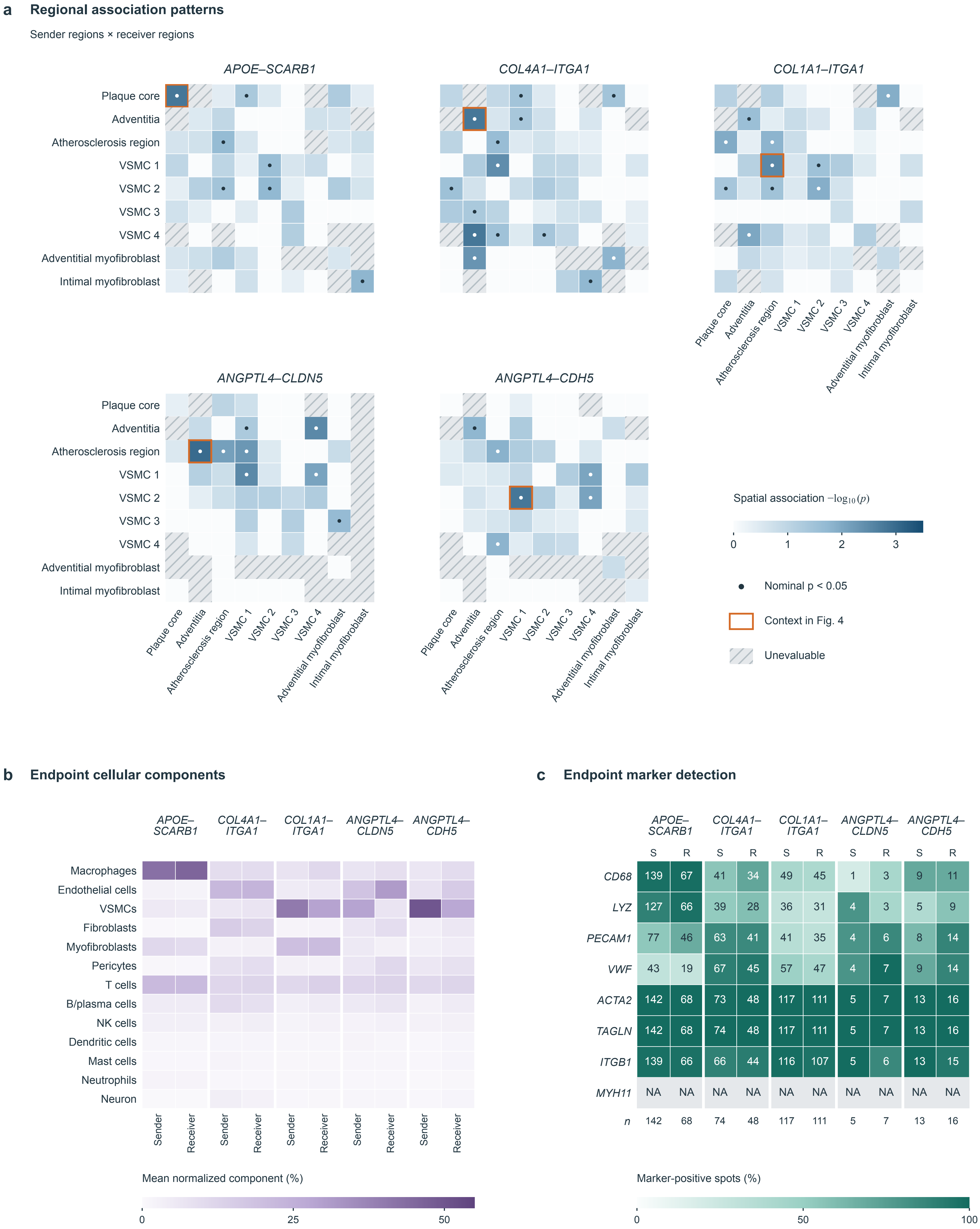



| | *APOE–SCARB1* | | *COL4A1–ITGA1* | | *COL1A1–ITGA1* | | *ANGPTL4–CLDN5* | | *ANGPTL4–CDH5* | |
|---|---|---|---|---|---|---|---|---|---|---|
| | S | R | S | R | S | R | S | R | S | R |
| *CD68* | 139 | 67 | 41 | 34 | 49 | 45 | 1 | 3 | 9 | 11 |
| *LYZ* | 127 | 66 | 39 | 28 | 36 | 31 | 4 | 3 | 5 | 9 |
| *PECAM1* | 77 | 46 | 63 | 41 | 41 | 35 | 4 | 6 | 8 | 14 |
| *VWF* | 43 | 19 | 67 | 45 | 57 | 47 | 4 | 7 | 9 | 14 |
| *ACTA2* | 142 | 68 | 73 | 48 | 117 | 111 | 5 | 7 | 13 | 16 |
| *TAGLN* | 142 | 68 | 74 | 48 | 117 | 111 | 5 | 7 | 13 | 16 |
| *ITGB1* | 139 | 66 | 66 | 44 | 116 | 107 | 5 | 6 | 13 | 15 |
| *MYH11* | NA | NA | NA | NA | NA | NA | NA | NA | NA | NA |
| *n* | 142 | 68 | 74 | 48 | 117 | 111 | 5 | 7 | 13 | 16 |
