## Supplementary Tables and Data for "Tracing genetic risk loci to spatially resolved ligand–receptor hypotheses": README_EN.md

# Source data for within-channel tissue-context rankings

The five source sections comprise the CAD coronary array FW106005_v2, CRC sections S3_Col_R_Rep1 and S5_Rec_Rep1, AD D1 with nine cortical and white-matter labels, and AMD CNV donor 1. INVENTORY gives the section-level denominators. CONTEXTS includes every evaluable channel and ordered label pair, with full-precision scores and both endpoint-excluded depth summaries. Nonpositive centered scores follow the original one-sided rule for final p. Initial plug-in probabilities are reported where the original calibration was performed. The spatial scores use whole-section, zero-preserving positive-count ranks. Xenium depth denotes detected panel transcripts per cell.

SECTION_SUMMARY gives the section-level values used in the manuscript. RANK_ASSOCIATIONS reports medians and interquartile ranges across channels. PAIRED_RHO compares methods on channels with both correlations defined. PAIRED_RHO_WITHIN_SIZE_TIERS uses within-channel ranks after removing their means in each occupied edge-count tier. Tiers use distinct ordered label pairs within each section, including each pair once. Spearman correlations use midranks, omit constant vectors and require at least four contexts. Priority increases with C, T and the SpatialDM projection, and with decreasing calibrated or plug-in p. The internal and shared_SpatialDM comparisons have their own denominators.

TOP3_SELECTED_ENVIRONMENTS contains the mean channel-relative percentile of nominations. TOP3_AGREEMENT reports the shared fraction of the three slots for a pair of rankings, computed as their common fractional weight divided by three. TOP3_EXCHANGE compares abundance, edge count, Q and depth among slots entering or leaving calibrated selection relative to product selection. For each channel with a change, positive and negative differences in selection weights are normalized separately, and channel means are given equal weight. Percentiles use the midrank minus one half, divided by the within-channel number of contexts. Score rankings use historical 12-decimal keys; p values retain their original grids. The analyses require more than three eligible contexts per channel. Q is edge count multiplied by the two endpoint detection fractions within their respective labels.

GEOMETRY_OVERLAP_CHANNELS compares the observed overlap with its exact expectation when the comparator weights are assigned at random to contexts within the same channel. The expectation preserves both sets of fractional weights and the number of available contexts. It equals the sum of the pairwise minimum weights over all context pairs divided by three times the number of contexts.

ABSOLUTE_ABUNDANCE_CORRELATIONS measures the strength of association regardless of sign. It gives median absolute Spearman correlations and the fraction of paired channels with lower absolute correlation under calibrated ranking. Differences below numerical precision (1e-12) are treated as ties.

The *_CHANNELS tables and TOP3_WEIGHTS retain channel and context-level values. REFIT_THRESHOLD_TRANSITIONS reports both directions of change at p < 0.05. The positive_with_plugin population comprises observed positive-score contexts with both probabilities. EXISTING_CASES_ALL_ELIGIBLE_CONTEXTS retains every eligible context for the indicated pre-existing examples. CASE_CONTEXT_RANKS gives the corresponding full range of tied ranks for each score. Plug-in ranks use only contexts with an observed plug-in probability.
