## Supplementary Tables and Data for "Tracing genetic risk loci to spatially resolved ligand–receptor hypotheses": README.txt

Fixed tissue and simulation controls with UKB matched backgrounds. S13/REAL_* provides the rematched controls for Table S8. S13/FIG2E_SOURCE.tsv and S13/FIG2F_SOURCE.tsv provide the null and signal readouts for Fig. 2e,f.
