## Supplementary Tables and Data for "Tracing genetic risk loci to spatially resolved ligand–receptor hypotheses": README.txt

Matched pairs are the same identities across the displayed arms within each sample. Use p for the background gene pair and anchor_p for the catalogue entry, with strict p < 0.05. Both must be evaluable. AMD is restricted to same-type interfaces. CAD 1_excluded is the endpoint-excluded depth sensitivity. The historical geometry controls are fixed and separate from S13/REAL_* (CAD and CRC genetic controls). ANGPTL4_DISTANCE uses far_T/near_T for retention at 300-500 micrometres. CAD_FULL_POOL uses the full contrast and four reference strata. For Fig. 2b use heterogeneous backgrounds, 108 attempted simulations per condition and the full stationary, paired_depth and strata_full rows. FIXED_PARAMETER_POWER is a separate known-parameter experiment. For AMD_VARIANCE use statistic=within and compare uniform with anatomy.
