## Supplementary Tables and Data for "Tracing genetic risk loci to spatially resolved ligand–receptor hypotheses": README.txt

The six UKB-qualified families use report_p and report_q. CRC and AMD report deep, AD ultra and CAD the combined stage. UKB_q denotes final stage (combined for CAD). Missing stage tests contribute 1 to the corresponding full-family adjustment. See SOURCE_NOMINAL_CONTEXTS for the separate nominal selection.
CAD: p is the fixed-budget readout. screen, deep and ultra record staged estimates. The initial run used a deep entry cutoff of 0.02 and the UKB additions used 0.005. Both contribute 1 unless screen <= 0.005. Those passing contribute deep unless deep <= 0.0001, in which case they contribute ultra. ultra_only_q adjusts only ultra values with the same full denominator. At each stage use 20/draws at 20 hits and (hits+1)/(draws+1) otherwise. Ultra counts are stage3_hits and stage3_draws. stage2_p is a legacy field restricted to the initial run. Use deep for both cohorts. Historical audit/ files support S20 timings only.
