## Supplementary Tables and Data for "Tracing genetic risk loci to spatially resolved ligand–receptor hypotheses": README.txt

LUCENT supplementary source tables. Folder numbers match the current manuscript. Each worksheet has a tab-separated source or an individual workbook. Detailed packages retain fixed benchmarks. See the separate Supplementary Data 1–3 archives for rankings, simulations and complete spatial families.
