## Supplementary Tables and Data for "Tracing genetic risk loci to spatially resolved ligand–receptor hypotheses": README.md

# Supplementary Table S1. Null rejection, evaluability and simulation applicability

This named-TSV package contains exact copies of frozen numerical tables. No inference, interval estimation or candidate selection was rerun. Rates are proportions (0–1); figure axes convert rates to percent and paired differences to percentage points. Original internal arm names are retained for record linkage: RC1 = LUCENT, SC = without refit calibration, ORACLE = true-parameter reference.

Use the complete summary first, then the original world/query records as needed. SOURCE_MANIFEST.tsv provides original paths and SHA256; COLUMN_DEFINITIONS.tsv explains every data column. Empty cells denote unavailable or inapplicable entries, not zero. Query-level p bounds and decisions are retained as recorded; do not treat incomplete point-p records as a complete continuous p-value sample.

The research_comparison batch is a frozen numerical predecessor, reported separately from main_closure. In the latter, ten template strata overlap the balanced first-32-world family; they are not additional independent replications. World-block intervals preserve query clustering. The interval-method column records exact and zero-event exceptions. Source counts, bounds and annotations are preserved verbatim.

Ordinary signal injection retains the detection mask; heterogeneous injection may change detection. Equal eta values do not imply equal biological effect sizes across generators. The eta = 0 rows are no-injection references. For high-dose paired comparisons, the one-sided lower bound and two-sided interval are separate fields.

## Included tables
- CURRENT_RC1_CALIBRATION.tsv (90 rows)
- PER_WORLD_DECISIONS.tsv (5952 rows)
- ALL_QUERY_DECISIONS.tsv (19584 rows)
- SCENARIO_SCOPE.tsv (6 rows)
- CAD_SIMULATION_DESCRIPTOR_COMPARISON.tsv (15 rows)
- CAD_CONTEXT_SCOPE_MAPPING.tsv (9 rows)

ALL_QUERY_DECISIONS.tsv retains the original shared null and power decision ledger. Supplementary Table S2 gives the full power summaries. CAD descriptor counts and their applicability classifications describe measurement overlap, as recorded in the frozen analysis.
