## Supplementary Tables and Data for "Tracing genetic risk loci to spatially resolved ligand–receptor hypotheses": README.txt

Current CRC positional witnesses and CAD nominations use UKB admission. See Supplementary_Table_S9/README.md for Fig. 4 sources. Fixed biological case readouts retain their original scope. Additional CAD nominations have no retrospective cell annotations. In AMD, BH_q refers to fixed-budget screening and report_q to deep calibration.
