## Supplementary Tables and Data for "Tracing genetic risk loci to spatially resolved ligand–receptor hypotheses": README.md

# Supplementary Table S9. Candidate biological evidence

The overview contains representative CAD, CRC and AMD candidate–context interpretations, not a ranked or exhaustive validation list. No composite score is assigned. AD anatomical consistency remains in Supplementary Table S15.

CAD priority readouts preserve actual target scores and fractional nomination weights. The companion sources include the entire K=3 nomination union and all 8,226 target records, including raw-product-only, shared, unsuccessful and unavailable contexts. Positive readouts are descriptive score directions, not target significance tests.

CRC donor states include all 1,740 available donor/context/programme/background/matching summaries at the ten-pair threshold, not only the highlighted EMT results. Complete section-level results, insufficient-pair records and the five-pair sensitivity are in the source archive. Differences are target minus matched background. Repeats are averaged within donor. A positive donor mean is not a new p value. Gene-pair labels describe catalogue components; LAMC2 is part of laminin-332, and ITGA6/ITGB4 can form alpha6beta4.

AMD marker counts are explicitly illustrative, with matched counts, mean-expression differences and lesion checks. The source archive preserves all 30 fixed macrophage-receiver contexts, 22 channels, four donors and all marker directions, including missing-panel and insufficient-background results. Detection-rate differences are in percentage points. They are distinct from log1p-expression differences and from functional activity. The six-donor extension is a separate descriptive cohort, not six-donor validation of these four-donor marker examples.

External studies are mapped to the specific molecular, cellular or tissue evidence they provide. Literature absence is not a negative result. The author-provided VMSC - Atherosclerosis label is retained verbatim in source tables. SHA256.tsv at the archive root lists packaged paths, hashes and sizes. See S11 for CAD case evidence, S18 for depth sensitivity and S17 for AMD molecular evidence.

## CRC source files

The CRC_* files at this level supply the CRC worksheets in S9. Fig4/ contains sources for panels a, c, d and e. For Fig. 4b use Fig4b/GRCh37_gene_tracks.tsv and Fig4b/S3_interfaces.tsv. Each channel is counted once if any listed interface passes the S3 deep BH threshold. Fig4b/Original_layout/ retains the original regional association data and historical display coordinates and links for the two highlighted LAMC2 channels. Use CRC_CHANNEL_VARIANT_PROVENANCE.tsv.gz for the current mapping records.

Only S3_Col_R_Rep1 and S5_Rec_Rep1 have full calibrated inference. The expanded seven-donor cache supports descriptive receiver-state analyses; tumour summaries use S1–S6, while S7 remains separate non-neoplastic background. S1 Rep2 is identified for low-depth sensitivity. Unavailable matched comparisons and discordant section directions are retained.

The `dataset_id` field in the inherited genetic ledger records its original GSE280315 nomination context. Those genetic channels were reused for the native Visium experiment (Zenodo 7760264); no GSE280315 spatial inference results are substituted here. Candidate seeds are exact integer text. No statistical analysis was rerun.

The matched_states directories additionally retain each section's fixed programme gene membership, external resource accessions, matched pairs and balance diagnostics, indexed by original path and SHA256. These granular audit files accompany the summarized workbook readouts.
