## Supplementary Tables and Data for "Tracing genetic risk loci to spatially resolved ligand–receptor hypotheses": continuous.py

```
import numpy as np,inspect,sys,json,time,os
from pathlib import Path
from lucent.spatial import directed_knn,positive_ranks,CPUBackend,CountGeometry,LazyGeometryModel,GRID_FRACTIONS,GRID_RANGES
from lucent.tier2 import within_contrast,own_ligand_levels
from lucent.calibration.stratified import StratifiedBackend
from lucent.calibration.refit import calibrate_count_reference_multi,CountCalibrationConfig,positive_ecdf
from scipy.special import ndtri,expit,logit,ndtr
from scipy.spatial.distance import cdist
from multiprocessing import Pool
def build(xy):
 return CPUBackend(CountGeometry(xy,LazyGeometryModel(xy,GRID_FRACTIONS,GRID_RANGES)),1)
from lucent.calibration.stratified import rectangle,fast_rectangle
def spatial(self,values,labels,cdf):
        i, j = self.base.geom.pairs.T
        lo, hi = cdf[self.groups, labels], cdf[self.groups, labels + 1]
        bounds = np.stack((lo[i], hi[i], lo[j], hi[j]))
        keys = np.vstack((self.base.distance_ids, bounds.view(np.int64)))
        # Stable lexicographic ordering preserves each directed rectangle's
        # first representative and the order of the weighted likelihood sum.
        order = np.lexsort(keys[::-1])
        ordered = keys[:, order]
        starts = np.r_[0, 1 + np.flatnonzero(np.any(ordered[:, 1:] != ordered[:, :-1], axis=0))]
        first = order[starts]
        weight = np.diff(np.r_[starts, len(order)])
        limits = bounds[:, None, first]
        rho = self.base.geom.rho[:, first]

        def likelihood(indices, high_order=False):
            kernel = rectangle if high_order else fast_rectangle
            probabilities = self.base.probability(kernel, *limits, rho[indices],
                                                  256 if high_order else None)
            return np.log(probabilities) @ weight

        scores = likelihood(slice(None))
        best = np.argsort(-scores, kind='stable')[:2]
        check = likelihood(best, True)
        if (np.max(np.abs(check - scores[best])) > .02 or np.argmax(check) != 0
                or scores[best[0]] - scores[best[1]] < 1e-7):
            winner = np.argmax(likelihood(slice(None), True))
        else:
            winner = best[0]
        return dict(shape=int(winner), values=values, cuts=ndtri(cdf[:, 1:-1]))

class Continuous(StratifiedBackend):
 def __init__(self,base,k,x):
  super().__init__(base,k)
  self.spec=[]
  self.groups=np.empty(len(x),int)
  self.members=[]
  for ids in self.rows:
   z=x[ids]-x[ids].mean()
   if len(ids)<20 or z@z<1.e-14:z[:]=0
   u,j=np.unique(z,return_inverse=True)
   self.groups[ids]=len(self.members)+j
   self.members.extend([ids[j==i] for i in range(len(u))])
   self.spec.append((ids,z,u))
 def fit(self,raw):
  values=np.union1d(0,raw); labels=np.searchsorted(values,raw)
  parts=[]
  for ids,z,u in self.spec:
   a=labels[ids]
   b=np.bincount(a,minlength=len(values))/len(ids)
   slope=np.bincount(a,weights=z,minlength=len(values))/max(z@z,1.e-14)
   v=np.cumsum(b[None,:]+u[:,None]*slope,axis=1)
   v=np.maximum.accumulate(np.clip(v,0,1),axis=1);v[:,-1]=1
   # Ensure small positive probability at observed categories with a 1% empirical mixture
   v=.99*v+.01*b.cumsum();v[:,-1]=1
   parts.append(np.column_stack([np.zeros(len(u)),v]))
  return spatial(self,values,labels,np.vstack(parts))
 def bootstrap(self,fit,innovations):
  field=self.base.project(fit,innovations)
  if len(fit['values'])==2:return fit['values'][(field>fit['cuts'][self.groups,0,None]).astype(int)]
  counts=np.empty(field.shape,dtype=fit['values'].dtype)
  for i,ids in enumerate(self.members):counts[ids]=fit['values'][np.searchsorted(fit['cuts'][i],field[ids])]
  return counts
def project(c,x,k):
 d=c.copy()
 for b in np.unique(k):
  u=k==b
  z=x[u]-x[u].mean()
  if z@z>1e-14:d[u]-=z*(z@c[u])/(z@z)
 assert abs(d.sum())<1e-9
 return d

def compare(xy,k,x,c,raw,values,outside,seed,inner=999,outer=1999):
    """Compare three-level and continuous analyses on one evaluable interface."""
    base=build(xy)
    try:
        d=project(c,x,k)
        cfg=CountCalibrationConfig(inner_draws=inner,outer_draws=outer,inner_batch=32)
        out=dict(ratio=float(np.linalg.norm(d)/np.linalg.norm(c)))
        for arm,weights,model in [('old',c,StratifiedBackend(base,k)),('BC',d,Continuous(base,k,x))]:
            a=calibrate_count_reference_multi(raw,[weights],values,outside,model,seed=seed,config=cfg)[0]
            out['T_'+arm]=a['score']
            out[arm]=a['p']
        return out
    finally:
        base.close()

if __name__=='__main__':
    xy=np.indices((14,14)).reshape(2,-1).T.astype(float)
    s,r=directed_knn(xy,8)
    X=xy[:,0]
    x=positive_ranks(X)
    k=own_ligand_levels(X)[0]
    c=within_contrast(x[s],r,np.zeros(len(r),int),k)
    y=(np.random.default_rng(85120541).random(len(x))<.05+.9*X/13).astype(int)
    print(compare(xy,k,x,c,y,np.array([0,1]),np.zeros(2,int),93100,19,19))
```
