## Supplementary Tables and Data for "Tracing genetic risk loci to spatially resolved ligand–receptor hypotheses": README.txt

Supplementary Table S10 | Continuous receiver-side ligand sensitivity

This optional analysis leaves primary p values and BH families unchanged.
Run continuous.py with the LUCENT source package installed. The grid example
uses only 19 draws per level for a smoke test. For one evaluable interface,
compare(xy,k,x,c,raw,values,outside,seed) uses 999 inner and 1,999 outer draws.
Supply receiver coordinates, joint stratum labels, whole-section ligand ranks
at receivers, equation (S1) weights and raw receptor counts in receiver order.
values is the sorted count support including zero. outside gives frequencies
on this support outside the receiver pool. Use floating-point ranks and weights.

real_full.tsv gives the paired observed runs. T denotes score, old and BC
denote nominal p values for three-level and continuous analyses, respectively.
ratio is the projected to original contrast norm ratio. Earlier S10 runs
used different seeds. These comparisons do not redefine discoveries.

grid_summary.tsv reports pilot rejection counts at 5% per 64 replicates.
C uses projection alone. BC also fits continuous margins. oracle uses 999
null draws from the generating model. dose adds a multiple of standardised
incoming ligand rank to the detection log odds. diff_pp is BC minus old.
calibration.tsv reports independent validation of BC only. extreme uses the
intact gradient. partial permutes half the positions. bins replaces the
partial probabilities by their category means. none permutes all positions
and sets detection probability to 0.4. spatial_nonlinear permutes half,
uses expit(7*(X/13-0.6)) and a Gaussian copula with covariance
0.5 I + 0.5 exp(-distance/2). Replicate indices are shared across settings.

shared.tsv reports paired shared-state tests (mix_CAD_ITGB1 is FN1-ITGB1,
other channels use APOE). oracle_old_n comes from the earlier known-model
runs. geometry.tsv includes all attempts. geometry_evaluable.tsv excludes
non-evaluable pairs. geometry_mean.tsv pools the fixed panel by shift.
original_n and BC_n are rejection counts. delta_pp is BC minus original in
percentage points. lost and gained count paired changes. lo and hi denote
95% interval endpoints. cases_loss_gt10pp counts losses exceeding ten points.

decisions.tsv gives validation replicate decisions. Within case, id and
dose identify the paired draw. Grid dose is zero. For mix_ cases codes 0/1
mean shifts 0/0.5. For observed geometries 0/1/2 mean 0/0.25/0.5. The BC
arm is continuous and old is three-level. Preserve seeds as integer strings.
inner, outer_budget, outer_done and hits give simulation budgets, completed
outer draws and exceedances. low and high bound the final Monte Carlo p value
at stopping. r05, r01 and r005 record rejection at 5%, 1% and 0.5%.
Blank decisions are unavailable. seconds records elapsed time.
