## Supplementary Tables and Data for "Tracing genetic risk loci to spatially resolved ligand–receptor hypotheses": PROTOCOL.md

# Shared receiver state and neighbour exposure

Primary comparison, fixed before generating counts. Use 64 paired worlds per branch. Run CNV 1 APOE–SORL1 and APOE–TREM2 first, followed by CAD APOE–TREM2 and FN1–ITGB1. Worlds are independent across world IDs. Reuse innovations across branches and doses within a section. A branch is not an independent biological replicate.

In both mixed conditions, multiply standardized receiver ligand, observable gradient and hidden state by 0.4 each. Neighbour exposure is the mean whole-section ligand rank on incoming same-label edges, standardized among reached sites, with zero injected shift at unreached sites. The paired neighbour doses are 0 and 0.5. The spatial residual has fraction 0.75 and range multiplier 2. Use full-pool mixture thresholds from the S6 solver to reproduce the empirical receiver count frequencies in expectation under the mixed null. Freeze thresholds for the paired signal. Retain outside counts for every rank transform.

In CNV 1, the observed gradient is lesion membership, and the state hidden from all fitted models is the author's Macrophage-7 label. CAD uses the standardized mean of standardized log endpoint-excluded depth and three standardized composition PCs, each signed to give its largest absolute loading a positive sign. The hidden state is the cell2location foamy macrophage fraction. The four observed composition/depth strata are the existing pair-specific ones. Cell labels and deconvolution estimates are fixed covariates in the generator. This is conditional on the observed ligand field.

Use common-marginal RC1, base-stratified RC1, and base plus three-level receiver-ligand RC1. Use corresponding within-group contrasts in both stratified arms. All nested tests use R=999, B=1999, strict p<0.05, exact decision stopping and positive-score gating. Compare pool permutation of product and centred scores using identical permutations. The oracle uses the common centred score and independently generated null reference counts retaining all three nuisance terms. Save a matched-statistic oracle for each stratified arm as well. Reference banks are shared only within a block of eight evaluation worlds. Use block-level uncertainty for oracle comparisons. Summarize by branch, condition and method, with attempted and evaluable denominators, mean scores and paired changes. Null rejection measures risk of attributing coordination to neighbours under this specified generator.

Use the original cell adjacency and fixed section ranks, positive-median ties in the lower group. Report decreasing scores or poor rejection properties as observed. Pilot runtime on the first world with the same inner budget. Do not select coefficients, branches, or worlds by rejection.
