## Supplementary Tables and Data for "Tracing genetic risk loci to spatially resolved ligand–receptor hypotheses": benchmark.py

```
"""Run from the archived LIANA environment under WSL. See protocol.md."""
import contextlib, hashlib, io, os, sys, time, zipfile
from pathlib import Path
for key in ('MKL_NUM_THREADS','OMP_NUM_THREADS','OPENBLAS_NUM_THREADS','NUMBA_NUM_THREADS'):
    os.environ[key]='1'
import numpy as np
import pandas as pd
from scipy import sparse
from scipy.spatial import cKDTree
from anndata import AnnData
import liana
root=Path('./manuscript')
sw=root/'experiments/cad_spatialdm_pilot_20261021/software'
sys.path[:0]=[str(sw/'source/spatialdm-0.3.1'),str(sw/'compat_setuptools80.9')]
import spatialdm as sd
base=Path('./experiments')
out=Path(__file__).resolve().parent
inputs=out/'inputs'
if inputs.is_dir():
    q=np.load(inputs/'Q1.npz')
    l=np.load(inputs/'ligand.npy')
    totals=np.load(inputs/'library.npy')
    cache=pd.read_csv(inputs/'confirmation.tsv',sep='\t')
    world_dir=inputs/'worlds'
else:
    q=np.load(base/'E_NS_20261030/inputs/Q1.npz')
    sec=np.load(base/'E_NS_20261030/inputs/FW106005_v2.npz')
    genes=sec['genes'].astype(str).tolist()
    l=sec['raw'][q['pool'],genes.index('ENSG00000100979')]
    totals=np.load(base/'E_NS_20261030/inputs/SECTION_TOTAL_RAW_UMI.npy')[q['pool']]
    with zipfile.ZipFile(root/'supplementary/submission/Supplementary_Data_2_context_sources.zip') as z:
        cache=pd.read_csv(z.open('S13/CONFIRMATION_WORLDS.tsv'),sep='\t')
    world_dir=base/'E_NS_depth_reference_candidate_20261030/confirmation/worlds'
pool=q['pool']
assert np.array_equal(q['depth']+l+q['raw'],totals)
cache=cache[cache['query'].eq('Q1')]
def ann(mat):
    a=AnnData(sparse.csr_matrix(mat))
    a.var_names=['PLTP','ABCA1']; a.obsm['spatial']=q['xy'].copy()
    return a
a=ann(np.ones((180,2))); bandwidth=np.median(cKDTree(q['xy']).query(q['xy'],k=2)[0][:,1])
graphs={}
for name,nodiag in [('SD-native',False),('SD-nodiag',True)]:
    sd.weight_matrix(a,l=bandwidth,cutoff=.2,n_neighbors=9,n_nearest_neighbors=7,single_cell=nodiag)
    graphs[name]=sparse.csr_matrix(a.obsp['weight']).copy()
liana.ut.spatial_neighbors(a,bandwidth=bandwidth)
graphs['LIANA-native']=sparse.csr_matrix(a.obsp['spatial_connectivities']).copy()
# Package kernels multiply W by ligand, so rows receive and columns send.
row=np.searchsorted(pool,q['receiver_indices']); col=np.searchsorted(pool,q['sender_indices'])
assert np.array_equal(pool[row],q['receiver_indices']) and np.array_equal(pool[col],q['sender_indices'])
graphs['matched']=sparse.csr_matrix((np.ones(len(row)),(row,col)),shape=(180,180))
assert graphs['matched'].nnz==853 and not graphs['matched'].diagonal().any()
for w in graphs.values():w.eliminate_zeros()
def calc(world,co,y,record):
    den=q['depth']+l+y
    assert (den>0).all()
    mat=np.log1p(10000*np.column_stack([l,y])/den[:,None])
    seed=int.from_bytes(hashlib.sha256(f'S19-Q1-{world}'.encode()).digest()[:4],'little')
    result=[]
    def put(method,track,score,p,native=None,hits=None,r5=None,r1=None,reason=''):
        result.append(dict(world=world,condition=co,method=method,track=track,evaluable=not bool(reason),reason=reason,
          n_R=int(np.count_nonzero(y)),statistic=score,p_right=p,native_p=native,perm_hits=hits,
          reject05=(r5 if r5 is not None else p<.05) if not reason else None,
          reject01=(r1 if r1 is not None else p<.01) if not reason else None,seed=seed,world_sha=record.world_sha))
    for m,key in [('Shuffling','permutation'),('Plugin','plugin'),('Refit',None)]:
        p=getattr(record,key) if key else None
        put(m,'reference',None,p,r5=bool(record.refit05) if not key else None,r1=bool(record.refit01) if not key else None,reason='' if record.evaluable else 'S19 unevaluable')
    for track in ('SD-native','SD-nodiag','matched'):
        if np.count_nonzero(y)<3:
            for method in ['SpatialDM-z','SpatialDM-perm']:put(method,track,None,None,reason='min_cell=3')
            continue
        a=ann(mat); w=graphs[track]; w=w*(180/w.sum()); a.obsp['weight']=w; a.obsp['nearest_neighbors']=w
        ix=['PLTP_ABCA1']; a.uns.update(mean='algebra',geneInter=pd.DataFrame({'annotation':['Secreted Signaling']},index=ix),
          ligand=pd.DataFrame({'Ligand0':['PLTP']},index=ix),receptor=pd.DataFrame({'Receptor0':['ABCA1']},index=ix))
        np.random.seed(seed)
        with contextlib.redirect_stderr(io.StringIO()):sd.spatialdm_global(a,n_perm=1000,method='both')
        res=a.uns['global_res'].iloc[0]; score=a.uns['global_I'][0]; perms=a.uns['global_stat']['perm']['global_perm'][0]
        hits=int((perms>=score).sum()); assert abs(res.perm_pval-hits/1000)<1e-8 and np.isfinite(score) and np.isfinite(res.z_pval)
        put('SpatialDM-perm',track,score,(hits+1)/1001,res.perm_pval,hits);put('SpatialDM-z',track,score,res.z_pval,res.z_pval)
    for track in ('LIANA-native','matched'):
        if np.count_nonzero(y)<9:
            for method in ['LIANA-morans','LIANA-lee']:put(method,track,None,None,reason='nz_prop=0.05')
            continue
        a=ann(mat);a.obsp['spatial_connectivities']=graphs[track]
        stats=liana.mt.bivariate(a,interactions=[('PLTP','ABCA1')],local_name=None,global_name=['morans','lee'],
          use_raw=False,n_perms=1000,mask_negatives=True,seed=seed,verbose=False).iloc[0]
        for name in ('morans','lee'):
            p=stats[name+'_pvals']; score=stats[name];hits=int(round(p*1000))
            assert abs(p-hits/1000)<1e-8 and np.isfinite(score)
            put('LIANA-'+name,track,score,(hits+1)/1001,p,hits)
    return result
def run(pilot):
    rows=[];start=time.monotonic()
    worlds=range(1) if pilot else range(32)
    for world in worlds:
        file=world_dir/f'Q1_{world:03}.npz'
        h=hashlib.sha256(file.read_bytes()).hexdigest()
        with np.load(file) as fields:
            for rec in cache[cache.world.eq(world)].itertuples():
                assert h==rec.world_sha
                rows+=calc(world,rec.condition,fields['obs_'+rec.condition],rec)
        if world%8==0: print('world',world,'seconds',round(time.monotonic()-start,1),flush=True)
    pd.DataFrame(rows).to_csv(out/('pilot.tsv' if pilot else 'worlds.tsv'),sep='\t',index=False)
    print('Finished',len(rows),round(time.monotonic()-start,1),flush=True)
if __name__=='__main__':
    print('graphs',[(s,w.nnz,int((w.diagonal()!=0).sum())) for s,w in graphs.items()],flush=True)
    run('--pilot' in sys.argv)
```
