## Supplementary Tables and Data for "Tracing genetic risk loci to spatially resolved ligand–receptor hypotheses": CURRENT_NUMBERING.txt

This archive accompanies Supplementary Table S13. Figure numbers in the original protocols refer to the drafts used when settings were selected. Identify settings by section, channel and graph. See Fig. 2 and Table S13 for current comparisons.
