## Supplementary Tables and Data for "Tracing genetic risk loci to spatially resolved ligand–receptor hypotheses": protocol.md

CAD FW106005_v2 Q1, PLTP to ABCA1 within adventitial myofibroblasts. Use the full independent confirmation batch. Primary methods are SpatialDM permutation (Visium graph), LIANA Moran permutation (native graph) and archived LUCENT refit. Primary threshold is strict p < 0.05 for unthinned null worlds on their common support. Signal detection uses the corresponding common-support signal worlds. Report coverage, uniform and heterogeneous receiver thinning, 1% decisions, and paired world-bootstrap percentile intervals (10,000 resamples). Report primary decisions on all method-specific evaluable worlds descriptively as well. Secondary analyses use the original 853 directed edges, SpatialDM analytic z and diagonal removal, LIANA native Lee implementation. Both permutation engines retain their joint location shuffle with 1,000 draws and a common +1 convention. PLTP is specified as secreted in SpatialDM; minimum three positive spots as in Fig. 4. LIANA uses 5% minimum. No external method outcomes used to choose settings. Full-library normalization reconstructs background + original ligand + current simulated receptor. Results summarize a single conditional spatial test.
