## Supplementary Tables and Data for "Tracing genetic risk loci to spatially resolved ligand–receptor hypotheses": README.md

# Supplementary Table S13. Same-region external comparison

The prespecified endpoint was the fraction of jointly evaluable, unthinned null worlds with a positive one-sided test at p < 0.05. Each world used PLTP and ABCA1 in the same 180 coronary adventitial myofibroblast spots. The signal endpoint used the same rule in worlds with an injected local effect of 0.5. The original directed graph contained 853 edges.

| Primary analysis | Evaluable null worlds | Rejects in shared null worlds | Evaluable signal worlds | Detects in shared signal worlds |
|---|---:|---:|---:|---:|
| LUCENT refit | 32/32 | 1/28 | 16/16 | 13/15 |
| SpatialDM global permutation | 32/32 | 6/28 | 16/16 | 12/15 |
| LIANA+ global Moran | 28/32 | 6/28 | 15/16 | 12/15 |

Each external method rejected five null worlds that the LUCENT refit retained. The reverse discordance count was zero for both comparisons (two-sided exact paired p = 0.0625 each). The 95% exact intervals for the three null rejection rates were 0.09–18.35%, 8.30–40.95% and 8.30–40.95%, respectively. This comparison estimates the operating characteristics of a single spatial test on one geometry with a fixed ligand. Whole-section BH simulations are reported separately in Fig. 2c.

## Inputs and tests

The 32 independently generated confirmation worlds share the measured ligand field. The first 16 worlds also contain signal injections. NS0 uses unthinned counts. NS3_UNIFORM and NS3_SPATIAL use the archived uniformly thinned and spatially thinned receptor counts. Comparisons within each condition are paired by world. Simulated conditions from the same world remain linked. These S13 experiments thin the receiver. Library normalization uses the original endpoint-excluded library plus the fixed ligand and simulated receiver in each spot. External tools receive the resulting log(1 + 10,000 × count / library) values for the two genes.

SpatialDM 0.3.1 used the specified PLTP–ABCA1 pair as a secreted interaction. The exact pair is absent from its bundled 1,939-entry human interaction database and present in the LIANA consensus resource. This design evaluates scoring for a supplied candidate. At least three positive spots per gene were required for SpatialDM and nine for LIANA+. The ligand satisfies both thresholds throughout. Native graph analyses use the median within-pool nearest-neighbour distance as the bandwidth. SpatialDM uses cutoff 0.2 and 9/7 neighbours as configured in the coronary analysis. Its Visium weight matrix has 1,083 entries including 180 self weights. The no-diagonal sensitivity has 903 entries. The LIANA+ native kernel contains 1,426 entries and has zero diagonal. The graph-matched sensitivity uses the original 853 oriented edges, with receivers in rows.

SpatialDM global permutation and LIANA+ global Moran use the packages’ joint location permutations (1,000 draws). Native permutation p values and the common right-tail count convention (k + 1)/1,001 are both archived. The native SpatialDM z test and LIANA+ global Lee implementation are secondary. LIANA+ 1.8.1 computes its Lee spatial product with W × W on sparse matrices, which can differ from a transpose product on a directed graph. Cached LUCENT refit decisions include exact threshold decisions from early stopping. A blank continuous refit p value means that this export records the decisions. Unavailable tests have blank decisions.

## Files and reproduction

- `summary.tsv` contains the 5% and 1% results for all conditions and graph choices. `evaluable` and `all_evaluable_rejects` use each method’s own eligibility. `common_n` uses the joint eligibility of the three primary methods and of the row under consideration. Fractions and exact two-sided binomial bounds are on a 0–1 scale. Paired differences and their 10,000-world-resample percentile bounds are in percentage points (row method minus refit). Exact paired tests use the discordant counts. Intervals for the 1% endpoint are especially wide at these sample sizes.
- `worlds.tsv` lists each world, condition, method, graph, eligibility, threshold decision, permutation seed and source digest. `inputs/` contains the geometry, counts, reference decisions and original hashed simulation files. The reference calculation comes from Supplementary Data 2, S13/CONFIRMATION_WORLDS.tsv.
- Run `python benchmark.py` and then `python summarize.py` beside the inputs. Use Python 3.12, SpatialDM 0.3.1, LIANA 1.8.1, anndata 0.13.2, NumPy 2.4.6, pandas 2.3.3 and SciPy 1.18.0. SpatialDM uses pkg_resources (setuptools 80.9). The optional `--pilot` reproduces world zero. The release includes SHA-256 digests in `checksums.tsv`.
