## Supplementary Tables and Data for "Tracing genetic risk loci to spatially resolved ligand–receptor hypotheses": summarize.py

```
"""World-level coverage, rates and matched differences, by count condition."""
from pathlib import Path
from math import comb
import numpy as np
import pandas as pd

here = Path(__file__).resolve().parent
rows = pd.read_csv(here / "worlds.tsv", sep="\t")
keys = ["world", "condition", "method", "track"]
assert len(rows) == 1872 and not rows.duplicated(keys).any()
assert not rows.loc[~rows.evaluable, ["reject05", "reject01"]].notna().any().any()

def binom_upper(k, n, p):
    return sum(comb(n, i)*p**i*(1-p)**(n-i) for i in range(k, n+1))

def lower_limit(k, n):
    if k == 0:
        return 0.0
    lo, hi = 0., 1.
    for _ in range(54):
        mid = (lo + hi) / 2
        if binom_upper(k, n, mid) < .025:
            lo = mid
        else:
            hi = mid
    return (lo + hi) / 2

methods = [('Refit','reference'), ('SpatialDM-perm','SD-native'), ('LIANA-morans','LIANA-native')]
results = []
for cond, group in rows.groupby("condition", sort=False):
    pivot = group.pivot(index="world", columns=["method","track"], values="evaluable")
    primary = pivot[methods].all(axis=1)
    total = len(pivot)
    assert total == (16 if "POSITIVE" in cond else 32)
    for alpha, flag in [(.05,"reject05"), (.01,"reject01")]:
        decision = group.pivot(index="world", columns=["method","track"], values=flag)
        for method, track in pivot:
            identifier = (method,track)
            eligible = pivot[identifier]
            joint = primary & eligible
            obs = decision.loc[joint,identifier].astype(int).to_numpy()
            ref = decision.loc[joint,methods[0]].astype(int).to_numpy()
            n = int(joint.sum())
            num = int(obs.sum())
            diff = obs - ref
            discordant = int(np.count_nonzero(diff))
            fewer = min(int((diff < 0).sum()),int((diff > 0).sum()))
            exact_p = min(1.,2*sum(comb(discordant,i) for i in range(fewer+1))/2**discordant)
            rng = np.random.default_rng(20261201)
            lo, hi = np.percentile(diff[rng.integers(n,size=(10000,n))].mean(axis=1), [2.5,97.5])
            results.append(dict(condition=cond,alpha=alpha,method=method,track=track,
                primary_method=identifier in methods,total_worlds=total,evaluable=int(eligible.sum()),
                all_evaluable_rejects=int(decision.loc[eligible,identifier].astype(int).sum()),
                common_n=n,common_rejects=num,common_rate=num/n,
                common_exact95_lo=lower_limit(num,n), common_exact95_hi=1-lower_limit(n-num,n),
                refit_common_rejects=int(ref.sum()),this_only=int((diff==1).sum()),
                refit_only=int((diff==-1).sum()),delta_pp=100*diff.mean(),
                paired_boot95_lo_pp=100*lo,paired_boot95_hi_pp=100*hi,
                exact_two_sided_paired_p=exact_p))

summary = pd.DataFrame(results)
summary.to_csv(here / 'summary.tsv',sep='\t',index=False,float_format='%.8g')
assert len(summary)==156
show = summary[summary.primary_method & summary.alpha.eq(.05)]
print(show[['condition','method','evaluable','all_evaluable_rejects','common_n',
            'common_rejects','this_only','refit_only','paired_boot95_lo_pp','paired_boot95_hi_pp']].to_string(index=False))
```
