## Supplementary Tables and Data for "Tracing genetic risk loci to spatially resolved ligand–receptor hypotheses": audit.py

```
"""Summarize the paired, unthinned null worlds from the four benchmark caches."""
from pathlib import Path
import numpy as np
import pandas as pd

out = Path(__file__).resolve().parent
work = out.parent
def read(filename):
    return pd.read_csv(filename, sep='\t', keep_default_na=False, na_values=[''])
methods = ['LUCENT', 'SpatialDM', 'LIANA+']
coverage, characteristics, records = [], [], []

def collect(site, channel, l, sender, receiver, normalized, decisions):
    n = len(l)
    assert np.all(sender != receiver) and normalized.shape == (32,n)
    assert len(set(zip(sender,receiver))) == len(sender)
    def moran(x):
        z = x.astype(float) - x.mean()
        return n * np.mean(z[sender] * z[receiver]) / np.dot(z,z)
    im = [moran(x) for x in normalized]
    characteristics.append(dict(site=site,channel=channel,pool=n,edges=len(sender),
        ligand_detected=int((l>0).sum()),ligand_detection=(l>0).mean(),moran_counts=moran(l),
        median_moran_normalized=np.median(im),min_moran_normalized=min(im),max_moran_normalized=max(im)))
    for graph,df in decisions.items():
        df=df.set_index('world').sort_index()[methods]
        assert df.index.tolist()==list(range(32))
        common=df.notna().all(axis=1)
        for method in methods:
            own=df[method].dropna().astype(bool)
            use=common.loc[own.index]
            coverage.append(dict(site=site,channel=channel,graph=graph,method=method,
                attempted=len(df),eligible=len(own),rejects_eligible=int(own.sum()),common_n=int(common.sum()),
                rejects_common=int(own[use].sum()),excluded_n=int((~common).sum()),
                eligible_in_excluded=int((~use).sum()),rejects_in_excluded=int(own[~use].sum())))
        export=df.reset_index().assign(site=site,channel=channel,graph=graph,common=common.to_numpy())
        records.append(export)

for folder in ['external_null_panel','cnv1_external_null']:
    base=work/folder
    worlds=read(base/'worlds.tsv').query("arm=='spatial'")
    for (site,channel),rows in worlds.groupby(['site','channel']):
        path=base/(site+'_'+channel.replace('–','_'))/'inputs.npz'
        d=np.load(path)
        assert np.all(d['ligand']==d['ligand'][0])
        tracks={g:rows[rows.graph.isin(['reference',g])].pivot(index='world',columns='method',values='reject05').reset_index()
                for g in ['native','matched']}
        collect(site,channel,d['ligand'][0],d['sender'],d['receiver'],np.log1p(1e4*d['ligand']/d['library']),tracks)

base=work/'crc_s3_fixed_20261201'
d=np.load(base/'inputs.npz')
mask=read(base/'source.tsv').arm.eq('null').to_numpy()
df=read(base/'paired_worlds.tsv').query("arm=='null'")
tracks={}
for g in ['native','matched']:
    frame=df[['world','reject05']].rename(columns={'reject05':'LUCENT'}).copy()
    for m in methods[1:]:
        p=df[m+'_'+g+'_p']
        frame[m]=p.lt(.05).where(p.notna())
    tracks[g]=frame
collect('S3','MDK–LRP1',d['ligand'][0],d['sender'],d['receiver'],np.log1p(1e4*d['ligand'][mask]/d['library'][mask]),tracks)

base=work/'s19_external_20261201'
inputs=base/'inputs'
l=np.load(inputs/'ligand.npy')
q=np.load(inputs/'Q1.npz')
s,r=[np.searchsorted(q['pool'],q[k+'_indices']) for k in ['sender','receiver']]
ys=np.stack([np.load(inputs/'worlds'/f'Q1_{w:03}.npz')['obs_NS0'] for w in range(32)])
df=read(base/'worlds.tsv').query("condition=='NS0'")
names={'Refit':'LUCENT','SpatialDM-perm':'SpatialDM','LIANA-morans':'LIANA+'}
tracks={}
for g in ['native','matched']:
    tags=['reference']+(['SD-native','LIANA-native'] if g=='native' else ['matched'])
    tracks[g]=df[df.method.isin(names)&df.track.isin(tags)].pivot(index='world',columns='method',values='reject05').rename(columns=names).reset_index()
collect('CAD','PLTP–ABCA1',l,s,r,np.log1p(1e4*l/(q['depth']+l+ys)),tracks)

features=pd.DataFrame(characteristics)
table=pd.DataFrame(coverage).merge(features,on=['site','channel'],validate='many_to_one')
common=table.assign(rate=table.rejects_common/table.common_n).pivot(index=['site','channel','graph'],columns='method',values='rate').reset_index()
common=common.merge(features,on=['site','channel'])
assert len(table)==60 and table.attempted.eq(32).all()
for method in methods[1:]:
    common[method+'_excess']=common[method]-common.LUCENT
worlds=pd.concat(records)
worlds.to_csv(out/'default_worlds.tsv',sep='\t',index=False)
table['liana_nz_prop']=0.05
relaxed=read(out/'cnv1_relaxed_worlds.tsv')
extra=[]
for graph,part in relaxed.groupby('graph'):
    baseline=worlds.query("site=='CNV1' and channel=='C3–C3AR1' and graph==@graph").set_index('world')
    replay=part.set_index('world').reindex(baseline.index)
    assert replay.relaxed_p.notna().all() and replay.default_p.notna().equals(baseline.common)
    np.testing.assert_array_equal(replay.loc[baseline.common,'relaxed_p']<.05,baseline.loc[baseline.common,'LIANA+'])
    for method in methods:
        mask=(replay.relaxed_p<.05) if method=='LIANA+' else baseline[method]
        assert mask.notna().all()
        row=table.query("site=='CNV1' and channel=='C3–C3AR1' and graph==@graph and method==@method").iloc[0].copy()
        row.update(dict(liana_nz_prop=0., eligible=32, rejects_eligible=int(mask.sum()), common_n=32,
                        rejects_common=int(mask.sum()), excluded_n=0, eligible_in_excluded=0,rejects_in_excluded=0))
        extra.append(row)
pd.concat([table,pd.DataFrame(extra)],ignore_index=True).to_csv(out/'Supplementary_Table_S13_external_ten_settings.tsv',sep='\t',index=False)
print(features.to_string(index=False))
for g,part in common.groupby('graph'):
    for m in methods[1:]:
        print(g,m,'Spearman raw / normalized median / detection vs excess',
              [round(part[k].rank().corr(part[m+'_excess'].rank()),3) for k in ['moran_counts','median_moran_normalized','ligand_detection']])
vis=common[common.channel.isin(['EDN1–EDNRA','GAS6–AXL','PROS1–AXL']) & common.site.isin(['CAD','S3'])]
print(vis.groupby('graph')[methods].mean())
print(table.query("graph=='native' and excluded_n>0")[['site','channel','method','eligible_in_excluded','rejects_in_excluded']])
```
