## Supplementary Tables and Data for "Tracing genetic risk loci to spatially resolved ligand–receptor hypotheses": cnv1_coverage.py

```
"""Paired sensitivity to LIANA+'s native expression filter in CNV 1."""
from pathlib import Path
import os
for variable in ('MKL_NUM_THREADS', 'OPENBLAS_NUM_THREADS', 'OMP_NUM_THREADS', 'NUMBA_NUM_THREADS'):
    os.environ[variable] = '1'
import numpy as np
import pandas as pd
from scipy import sparse
from scipy.spatial import cKDTree
from anndata import AnnData
import liana

out = Path(__file__).resolve().parent
source = out.parent / 'cnv1_external_null/CNV1_C3_C3AR1'
inputs = np.load(source / 'inputs.npz')
old = pd.read_csv(source / 'external.tsv', sep='\t').query("arm == 'spatial' and method == 'LIANA+'").set_index(['graph','world'])
xy = inputs['xy']
ad = AnnData(sparse.csr_matrix(np.ones((len(xy), 2))))
ad.obsm['spatial'] = xy
ad.var_names = ['C3', 'C3AR1']
bandwidth = np.median(cKDTree(xy).query(xy, k=2)[0][:, 1])
liana.ut.spatial_neighbors(ad, bandwidth=bandwidth)
r, s = inputs['receiver'], inputs['sender']
graphs = {'native': ad.obsp['spatial_connectivities'].copy(),
          'matched': sparse.csr_matrix((np.ones(len(s)), (r,s)), shape=(len(xy),len(xy)))}
rows = []
for graph, weights in graphs.items():
    for w, (lig, rec, lib) in enumerate(zip(inputs['ligand'], inputs['receptor'], inputs['library'])):
        previous = old.loc[graph,w]
        case = AnnData(sparse.csr_matrix(np.log1p(1e4*np.column_stack([lig,rec])/lib[:,None])))
        case.var_names = ad.var_names.copy()
        case.obsm['spatial'] = xy
        case.obsp['spatial_connectivities'] = weights
        result = liana.mt.bivariate(case, interactions=[('C3','C3AR1')], local_name=None,
            global_name=['morans'], use_raw=False, nz_prop=0., n_perms=1000, mask_negatives=True,
            seed=int(previous.seed), verbose=False).iloc[0]
        hits = int(round(1000 * result.morans_pvals))
        p = (1+hits)/1001
        if pd.notna(previous.p):
            assert hits == previous.hits and np.isclose(result.morans, previous.statistic)
        rows.append((graph,w,int((rec>0).sum()),previous.p,p,hits,result.morans))
df = pd.DataFrame(rows,columns=['graph','world','receiver_detected','default_p','relaxed_p','relaxed_hits','moran'])
assert len(df)==64 and df.relaxed_p.notna().all() and df.default_p.notna().sum()==32
df.to_csv(out/'cnv1_relaxed_worlds.tsv',sep='\t',index=False)
print(df.assign(previously_eligible=df.default_p.notna(),reject=df.relaxed_p<.05).groupby(['graph','previously_eligible']).reject.agg(['sum','count']))
```
