## Supplementary Tables and Data for "Tracing genetic risk loci to spatially resolved ligand–receptor hypotheses": README.md

# External single-test null comparisons on ten channel–section settings

Each setting comprises 32 unthinned null worlds with a fixed measured ligand and spatially correlated simulated receptor counts. A rejection is a positive one-sided test at p < 0.05. Native and matched identify the graphs supplied to SpatialDM and LIANA+. The matched graph retains the original directed, equally weighted, non-self edges within the pool. LUCENT uses the same reference decisions on both tracks.

The summary has one row per setting, graph, method and LIANA+ expression threshold. The 60 default rows use nz_prop = 0.05. Six additional rows use nz_prop = 0 for CNV 1 C3–C3AR1. All counts refer to null worlds. Eligible is method-specific. Common requires all three methods to yield a decision. Excluded refers to worlds outside that intersection. Read rejects_in_excluded together with eligible_in_excluded. A zero numerator with zero eligible worlds has an undefined rejection rate.

Ligand detection is the fraction of all pool members with a positive measured count. Moran’s I uses pool-wide centering, the raw ligand count and the matched adjacency W, with I = (n / sum W) (zᵀWz / zᵀz). The normalized sensitivity uses the ligand column actually supplied to the external tools after log1p library normalization and summarizes its Moran’s I across the 32 receiver-dependent library denominators. The unit for descriptive Spearman correlations is the channel–section setting. Shared tissues and receiver fields induce dependence among these ten settings.

The default_worlds file retains unavailable decisions as blanks. The cnv1_relaxed_worlds file records both graphs, the original p when available, the recomputed p, permutation exceedances and the relaxed global Moran statistic. For all initially eligible worlds, the 1,000-permutation exceedance counts agreed with the original outputs. The original CNV 1 input matrices, channel selection and baseline decisions are documented in the CNV 1 paired benchmark. The provided analysis scripts refer to the original project cache layout.
