## Supplementary Tables and Data for "Tracing genetic risk loci to spatially resolved ligand–receptor hypotheses": protocol.md

# Spatial Poisson–lognormal GLMM null, Matérn 3/2

Primary fixed-ligand single-test comparison. Two CAD/CRC S3 settings per section, 32 independent null worlds per setting. The first registered channel in the original balanced Fig. 5e panel, EDN1–EDNRA, is tested on both sections. CAD PLTP–ABCA1 and CRC S3 MDK–LRP1 retain the two existing Fig. 5f/independent patch settings. Null only. No post-selection of effects, world counts or channels.

Choose the Poisson–lognormal member of the proposed count-model alternatives. Set log rate = log(observed receiver mean) – v/2 + Gaussian spatial random intercept + iid Gaussian nugget. Fit total latent variance v = log(1 + max(0, (sample variance – mean)/mean²)) using observed raw receiver counts only. Keep the previous nominal spatial fraction 0.75 and range multiplier 2 × the median eighth-neighbour distance; use Matérn smoothness 1.5 with K(d) = (1 + sqrt(3)d/range) exp(-sqrt(3)d/range). Conditional on these random effects, draw independent Poisson counts. Neither the ligand nor its contrast enters this simulator. Distinct per-setting, per-world seeded streams. Check observed/simulated detection, mean, variance and graph autocorrelation. A shared nominal range or latent spatial fraction does not guarantee identical observed-count autocorrelation.

Same fixed geometry, exact directed edges, whole-section positive ranks and receptor outside counts. Keep each spot's measured library excluding the original receptor; add its new receptor count for external normalization. Each tool sees the same raw receptor realization. Main analysis uses native graphs, secondary matched k=8 weights. SpatialDM v0.3.1 and LIANA+ v1.8.1 run their native global tests with 1,000 right-tail permutations and the previously used eligibility and add-one conventions. LUCENT uses 999 inner and up to 1,999 outer draws with exact stopping for strict p < 0.05. Report attempted, eligible, common denominators, exact binomial confidence intervals and world-paired differences. Report each geometry separately; no full-family BH or power claim.
