## Supplementary Tables and Data for "Tracing genetic risk loci to spatially resolved ligand–receptor hypotheses": protocol.md

# CRC S3 MDK–LRP1 targeted null comparison

Compare the 32 archived spatial Poisson–lognormal baseline worlds with 32 independent-across-world targeted null realizations on the same 669 tumour spots and 3,004 directed edges. Keep measured MDK, complete-section ranking, outside histogram, graph, background library and all three testing pipelines fixed. Primary numerical endpoint is positive-tail rejection at 5% on common support using native graphs. Also report the matched graph and the same-rank receiver shuffle, plug-in and nested tests. Report denominators, agreement within world, and binomial uncertainty. No pooling of the two arms as independently sampled worlds.

Fit the targeted generator using observed LRP1 and geometry only. The two equally weighted targets are the mean edge cross-product of centered log1p counts divided by their within-pool variance on (1) the test graph and (2) distinct pool pairs more than 1.25 and at most 2.5 median first-neighbour spacings apart. Use the 2.5–5 spacing band as a held-out diagnostic. Check source and simulated mean, count variance and nonzero fraction.

First fit the same moment-matched Matérn 3/2 Poisson–lognormal model, searching spatial-variance fractions 0.75, 0.875, 0.95, 1 and range multipliers 0.75, 1, 1.5, 2, 3, 4, 6, 8 (in eighth-neighbour spacings). Use 128 training fields and minimize the sum of squared errors in both spatial targets. If the best training fit is within 0.025 of both targets, use it with the archived world seeds and identical Gaussian innovations. If it misses either target, use the pre-specified count-preserving spatial rearrangement below. Record the training errors under both mechanisms when fallback is invoked.

The rearrangement orders a world's existing counts using an independent field of randomly located, exponentially marked overlapping patches plus independent logistic noise. Fit a patch radius (2, 3, 4, 5, 6, 8, 10 or 12 nearest-neighbour spacings) and noise coefficient (0.15 to 0.95 in steps of 0.025) to the same two targets using 128 training fields and the sorted measured counts. Select once by training squared error. In the 32 evaluation worlds use fresh locations and marks, assigning the sorted counts from the corresponding baseline world to the resulting order. This keeps both arms' count histograms exactly paired. No actual MDK or LRP1 hotspot locations enter the placement. Do not select individual draws. Report deviations in the evaluation batch even if either exceeds 0.025. Lock parameters and input hashes before testing. All selection and evaluation seeds are disjoint except intentional baseline pairing.
