## Supplementary Tables and Data for "Tracing genetic risk loci to spatially resolved ligand–receptor hypotheses": README.md

GLMM contains 32 null count fields per setting on CAD and CRC S3. Native and matched graph rows reuse each count field. Blank decisions denote unavailable tests. The primary comparison uses the common denominator. MDK_targeted compares paired count histograms under two spatial arrangements. Its baseline reuses the CRC S3 MDK–LRP1 GLMM fields. Normalized_expression reports receiver and ligand autocorrelation on the log(1 + counts per 10,000) scale.
