## Supplementary Tables and Data for "Tracing genetic risk loci to spatially resolved ligand–receptor hypotheses": README.md

# Supplementary Table S13 companion

## Same-score comparison with Moran spectral randomization

Same_score_MSR.pdf shows two coronary interfaces (Q1, PLTP–ABCA1 within adventitial myofibroblasts, and Q2, ADM–RAMP1 from the atherosclerosis-associated region to plaque core). Bars show the percentage of 64 evaluable worlds rejected at a nominal one-sided 5% threshold. Numbers above bars give counts. The dashed line indicates 5% null rejection. Signal loading was 0.50.

paired_worlds.tsv contains 256 coronary world–condition records and 128 independent Poisson–lognormal null records. Site, batch, world and arm identify each row. The last group includes all 32 simulations for each setting under the five methods compared here. rank and matched denote rank-scale and rank-matched MSR, shuffle denotes within-pool randomization, and plugin is the fitted copula probability before refitting. lo and hi bound the nested probability under early stopping. sha identifies the input field.

nominal.tsv gives method-specific denominators, rejection counts and binomial intervals at 5% and 1%. paired_differences.tsv reports refitting minus comparator, on a proportion scale. heldout_calibration.tsv and heldout_paired_differences.tsv report two-fold threshold calibration and paired comparisons. spatial_diagnostics.tsv records spatial dependence before and after count reassignment. timings.tsv records coronary timings and xenium_timing.json contains a separate single-world timing check. The Xenium pilot does not contribute to rejection or detection estimates.
