## Supplementary Tables and Data for "Tracing genetic risk loci to spatially resolved ligand–receptor hypotheses": PROTOCOL.md

# Conditional-null covariance stress tests

Frozen before simulation. CAD FW106005_v2 PLTP–ABCA1 and AMD CNV1 macrophage GAS6–AXL, 64 independent evaluation IDs per setting. The observed ligand, within-label directed graph, whole-section ranks and outside-receiver histogram are fixed. No ligand information enters the generators. Doses are zero throughout. Each world ID shares Gaussian innovations across scenarios within a tissue. Use the same uniform for conditional Poisson quantile sampling in the four count-model scenarios.

1. Isotropic Matérn 3/2 Poisson–lognormal baseline, fraction .75, range 2 times the median eighth-neighbour distance s. Match the measured receiver mean and variance by moments as in S12. If not overdispersed, stop and report the degeneracy.
2. Stretch the correlation lengths by sqrt(3) and 1/sqrt(3) along the first and second coordinate PCs respectively. Reverse for the perpendicular arm. Fix the long tissue axis using coordinates alone, with the largest absolute coordinate loading positive. Measure the angle with the plane fitted to log1p ligand counts, including its R-squared.
3. Vary residual dependence smoothly along the first coordinate PC. At/below its 25th percentile use f=.30, range=.5s; at/above its 75th percentile use f=.95, range=4s. In between, use cosine and sine weights on independent unit-variance short and long fields (each includes its own nugget). One-point log-rate variance stays fixed; cross-boundary covariance follows from the mixture.
4. A second, isotropic Gaussian-copula baseline uses the same Matérn correlation matrix as arm 1 and the empirical discrete count quantile function. Compare with a t(3) copula from the same Gaussian innovations and one independent chi-square(3) divisor per field, using the matching t CDF. Its marginal histogram matches in distribution. This is a tail-dependence stress test, not a standard count GLMM.

Report count moments, detection, direction-/region-specific log-count semivariograms at near-matched distances and high-count co-occurrence at close and distant pairs. Direction and region contrasts should be interpreted with their isotropic comparator. Never tune parameters against rejection. Weak observed contrasts remain reportable.

Use the same centred score for within-pool permutation (1,999 draws), public common-marginal nested refitting (999 inner, 1,999 outer, exact decision bounds), and the known-generator oracle. Preserve positive-score gating, inclusive simulated ties, strict one-sided p<.05 and attempted/evaluable denominators. Independent oracle banks of 1,999 per block of eight worlds; seeds separate evaluation, oracle, permutation and calibration. Report discordances, paired rate differences, oracle score quantiles, exact binomial intervals for independent decisions and block-aware uncertainty for comparisons with the oracle. Do not infer power, spatially local biological signalling or section-wide FDR from this design.

Pilot the formal inner budget on positive-score and sign-gated worlds. Limit dense BLAS to a single thread per process and give Priority 1 precedence. Checkpoint decisions by geometry, scenario and world. Both geometries run the direction and range checks before the Student-t comparison.
