## Supplementary Tables and Data for "Tracing genetic risk loci to spatially resolved ligand–receptor hypotheses": README.txt

Fig. S4a–d uses A_RC1, C_raw_CCC and T_covariance in FIVE_ARRAYS and FIVE_MACRO. Fig. S4e,f uses the unchanged 24 shared channels in 04–06. Files 03 and 08 include five additional arrays. Primary analyses use six same-stage targets. Nominal support is a decision at 0.05, not an exact Monte Carlo p value.
