## Supplementary Tables and Data for "Tracing genetic risk loci to spatially resolved ligand–receptor hypotheses": README.txt

AD D1–D4 in source order. Panels A–D refer to Fig. S5. The Fig5 folder supplies the main figure. Focused tracking covers 75 within-region source hypotheses, including five whole-section BH discoveries. Source nomination and cross-donor recurrence are separate attributes.
