## Supplementary Tables and Data for "Tracing genetic risk loci to spatially resolved ligand–receptor hypotheses": EXECUTION_PLAN.md

# Reduced E-NS execution

User authorization: execute the reduced boundary check; store scripts, inputs derived for this task, intermediate files and results on F:.

## Fixed scientific scope

- Two CAD contexts selected from all evaluable FW106005_v2 contexts by receiver size, receptor detection and within/between-region status. Neither spatial p values nor observed score signs enter selection. Full selection candidates and ties are retained.
- Each query has 32 paired null/challenge worlds: original stationary reference NS0, uniform binomial thinning, and spatially heterogeneous binomial thinning. Under uniform and heterogeneous thinning the expected total receiver counts match. Expected detection and spatial dependence need not match; they are reported separately.
- The empirical original receiver marginal is held fixed as the simulation truth. All scenarios use the same full covariance with f=.75, lambda=2 before thinning. Extra thinning is a challenge applied to already observed count distributions, not a reconstruction of the platform's true capture model.
- The depth covariate uses all measured genes' raw UMI minus both genes in the tested channel. It can contain biological variation. Spatial-thinning results describe a library-size-associated measurement challenge.
- Sixteen paired positive-control worlds per query shift the NS0 latent field by eta=.5 times the fixed standardized contrast. This detection-changing alternative is reported separately; no power noninferiority claim is planned.
- 224 inference units in total: 2 x 32 x 3 plus 2 x 16. Inference calls unchanged production RC1, with 999 inner and 1999 outer events and its exact decision-stopping rule at alpha=.05/.01. Complete p values are retained only when actually completed; bounds are not used as point estimates.
- Independently generated known-DGP Oracle references have 9999 fields per query/world, paired across scenarios. They include the complete thinning mechanism and reconstructed ranks. The same world's Oracle is reused for its paired NS0 positive control. References are independent of observations; different worlds have independent streams.
- Full receiver pools, outside histograms, directed edges, zeros and ties are retained. Expanded count support accommodates possible thinned counts without changing ranks.

## Sequence and bounds

1. Freeze rules and queries, hash sources, reconstruct full-section counts and query statistics.
2. Check independent edge-covariance calculations, distribution construction, inverse-binomial sampling, Oracle batching, and original fitting. Replay the saved APOE-SCARB1 CAD example using full production budgets.
3. Run the same four paired-world tasks serially and in a bounded process pool. The initial resource review found 36 available logical CPUs and about 245 MiB per measured worker, with no other analysis jobs. Qualify four workers (four probability threads each; one BLAS thread) against serial execution, reusing the already qualified CAD execution backend. Verify identical observations, Oracle arrays and inference decisions, then reuse these results in the 224-unit batch. Use the faster qualified concurrency and record measured time/memory before launching the remainder.
4. Every completed inference unit and complete observed/Oracle world is saved. A single calibration exceeding 900 seconds raises an engineering error for inspection, with all earlier checkpoints retained. USER_STOP.json prevents new work. A process lock prevents duplicate executions.
5. Independently recompute scores, Oracle tails, finite-MC decision bounds and aggregate rates from saved arrays/records. Report per-query intervals, paired differences, evaluability, positive-control recovery and actual cost. A 32-world panel is a bounded diagnostic, not a precise universal calibration guarantee.
6. Reuse the saved four-donor AMD anatomical decomposition and verify its additive identity. Do not run new AMD RC1, NS1 kernels, residualized statistics, whole-family rankings, new BY correction, or an automatic confirmation batch.

## Interpretation

NS0 is the in-model calibration anchor. Uniform thinning remains spatially stationary but need not remain in the fitted Gaussian-copula family. Spatial thinning introduces location-specific marginals. Rejection under these two known challenges is compared with the correctly generated Oracle; its interpretation is kept separate from the in-model null. Matched uniform thinning isolates additional heterogeneity beyond an overall count reduction, but does not fix the entire detection distribution.

The manuscript, main figures, original p/q, and genetic evidence remain frozen. This directory contains the new test outputs; it is not automatically added to the manuscript evidence ledger.
