## Supplementary Tables and Data for "Tracing genetic risk loci to spatially resolved ligand–receptor hypotheses": EXECUTION_PLAN.md

# D1: a bounded depth-conditioned receiver-reference comparison

User authorization: implement one minimal correction candidate and compare calibration and power before deciding whether existing spatial conclusions need revision. All new work is on F:. Production code, prior evidence, manuscript and bills remain unchanged during development and confirmation.

## Frozen candidate

The current reference has a common receiver count marginal. D1 adds one depth slope to the probability of detecting the receptor, retaining the empirical positive-count distribution and the same spatial Gaussian copula, graph, complete receiver pool, score and full-section rank reconstruction.

Let x_j be standardized log(1 + D_j), where D_j is raw library size excluding BOTH tested genes. It is fixed for all observed/inner/outer fields. Fit logit(pi_j) = alpha + beta x_j by marginal Bernoulli likelihood with a fixed penalty beta^2/2 (intercept unpenalized). Re-estimate alpha and beta in every eligible outer field. The positive-count CDF G is the empirical CDF among all positive receiver counts, also refitted. The conditional count CDF is F_j(0)=1-pi_j and F_j(v)=1-pi_j+pi_j G(v) for v>0. Fit the existing spatial parameter grid using each pair's location-specific CDF cutpoints. Simulate full correlated Gaussian fields and invert the location-specific count CDFs.

This is a detection-depth correction candidate, not a complete model of nonstationary count intensity or covariance. The same score is tested against a depth-conditioned reference. D_j may contain biological variation; it is not identified as pure capture efficiency. No true q_j, true count marginal, true spatial parameters, score contrast, p values or Oracle result is supplied to the candidate fitter. The positive-score/evaluability gate is unchanged.

The design follows the previous cache finding that detection gains and losses account for 91.6% of the saved Q1 mean score shift. No alternative penalty, covariate or model will be tuned to the new comparison. Standardized x is computed from all fixed receiver positions; constant depth reduces to beta=0. All-positive varying responses use pi=1 and empirical positive counts. Constant responses keep the existing unavailable/outer-gate handling.

## Validation before inference

Check logistic gradient/Hessian and optimum against an independent optimizer; constant-depth reduction against the frozen backend; location-specific rectangle probabilities against adaptive quadrature; inverse CDF sampling and full covariance; exact score reconstruction; exact finite-budget decisions against full completion in a small engineering-only test. Numerical fixes may be made and versioned before confirmation, without tuning inference outcomes.

## Development and timing

Reuse the first four saved worlds (0,1,2,3) for each of Q1 and Q2 across NS0, uniform thinning, spatial thinning and the saved NS0 signal. All 32 saved old results and Oracle arrays are reusable. Candidate inference uses the unchanged 999-inner/1999-outer budget and exact decision stopping at alpha .05/.01. Preserve observed fitted parameters and fit summaries for outer refits. Time representative complete candidate calibrations and compare identical units serially and with four processes. At most four processes, four probability threads per process, one BLAS thread for these small pools. Per-calibration timeout 900 seconds; checkpoint completed units and resumable outer states. A runtime error is not a scientific negative.

## Independent confirmation

Use new, separate hashed random streams. Fixed cases: two original queries; three paired conditions (NS0, uniform thinning, spatial thinning); null dose 0 for every world and latent signal dose 0.5 for the first 16 worlds per query, applied before thinning to each condition. Original and D1 references use paired calibration seeds and the same observed fields. Independently generated known-DGP references contain the full thinning mechanism (9,999 fields per query/world), and are reused across the paired signal/no-signal observations. No confirmation parameter tuning.

The default bounded confirmation is 64 new worlds per query (768 null method-units plus 192 signal method-units = 960). The confirmation used 32 null worlds per query. This choice is based only on timing, not scientific outcomes. Both sizes are screening comparisons, not precise universal 5% calibration or power-noninferiority certification.

Primary readouts: per-query and per-condition null rejection at .05, paired D1-minus-original and D1-minus-Oracle differences, evaluability, signal recovery at dose .5 and runtime. Alpha .01 is secondary. Report attempted and evaluable denominators, exact binomial intervals and paired intervals using whole query/world units. Do not treat queries as biological replicates; pooled summaries retain query stratification and equal query weights. Saved two discordant worlds are illustrative development cases, not success criteria.

## Decision and scope

No automatic production promotion. A candidate that reduces selected false rejections by losing broad power or evaluability is not a successful repair. If no consistent calibration gain is established, retain the old reference and report D1's measured tradeoff. If benefit survives independent confirmation, report the limited scope and define the next real-candidate reassessment before any full-family p/q/ranking replacement. Genetic provenance, SuSiE and descriptive coordinates/scores remain valid inputs; calibration-dependent conclusions are revised only from validated new results.

Deliver source tables, complete observed fields/Oracle scores, fitted parameters, raw bounded p records, numerical and independent audits, timing, protected-source hashes, Chinese report and SHA256 manifest. An existing p bound is never converted into a point p or plotted as a completed p value. No changes to manuscript, main figures, bills or historical p/q are authorized as part of this comparison.
