## Supplementary Tables and Data for "Tracing genetic risk loci to spatially resolved ligand–receptor hypotheses": PLAN.md

# Fixed manuscript-candidate depth sensitivity

Scope frozen from existing manuscript examples before examining their depth diagnostics: all five CAD Fig.4 cases, plus APOE–SORL1, APOE–ABCA1 and APOE–TREM2 macrophage-to-macrophage contexts in Control donor1 and CNV donor1. Eleven contexts; no AD candidate or full-family rerun.

Use raw total transcript counts excluding BOTH tested genes. For AMD this is targeted-panel transcript burden, not an identified purely technical depth exposure. Keep full-section ranks, complete receiver pools, graph, labels and historical scores/p/q unchanged.

Descriptive readouts: receiver detection/counts versus depth; ligand/receptor edge ranks versus endpoint log-depth; exact orthogonal decomposition of the edge covariance into a linear depth-associated component and residual covariance, using intercept plus both endpoint log-depths. The residual covariance is a diagnostic statistic, not a replacement LUCENT score. No edge-independence p values. Export all endpoint observations and receiver depth-quartile summaries.

Evidence sensitivity: apply the already frozen D1 detection-depth reference without tuning, using the original candidate seed and 999-inner/1999-outer full-p budgets. Retain historical p separately. D1 is unvalidated as a correction; changes show reference sensitivity, not new truth or causal confounding. No new q or candidate selection. Time a CAD anchor and largest AMD receiver pool, then use at most four workers if measured cost permits. Preserve resumable checkpoints; per-case guard 1800 seconds. Verify at least one original-backend full replay against its historical p/tail before interpreting D1 comparisons.

Decision readouts: exact score reproduction, original versus D1 p and nominal status, descriptive depth component, and pattern across the eleven prespecified contexts. Report all cases, including failures/unavailable results. No posthoc subset, model tuning, production promotion or manuscript/bills changes. New artifacts only on F:; SHA256-protect source arrays/results/method code and manuscript.
