## Supplementary Tables and Data for "Tracing genetic risk loci to spatially resolved ligand–receptor hypotheses": README.md

# Supplementary Table S18

## Neighbourhood, measurement-depth and receiver-reference sensitivity

Start with **REAL_CASES_11.tsv** for the five CAD and six AMD examples. It lists primary and depth-conditioned p values, complete receiver-pool and edge counts, and the separate linear score decomposition. All 11 preselected examples are included. Primary p/q values are retained in the original analyses; no new family-wide q values were calculated here.

The package separates five evidence blocks:

1. **01_neighbourhood_count_thinning**: the original B06 full-ledger summaries and eight-context inference panel underlying Supplementary Figs. S6–S7. These perturb neighbourhood size or observed counts.
2. **02_adult_geometry_initial**: the initial two-context CAD simulation, with 32 paired worlds per context across original, uniform-thinning and spatial-thinning conditions, plus 16 signal worlds per context under original counts only (224 inference units). Selection used coverage and geometry, not p values or score signs.
3. **03_gradient_cache_diagnostics**: summaries of the same initial worlds and saved known-generative reference fields. These are reused data, not another replication batch. The PLTP–ABCA1 95th score quantile increased 47.59% under spatial versus uniform thinning; Q1_FOCUS_WORLDS.tsv retains the two discordant spatial-thinning worlds.
4. **04_independent_reference_comparison**: 32 new worlds per context, three paired count conditions and signal dose 0.5 in the first 16 worlds per context. The 192 null/challenge and 96 signal observations yield 576 paired-method result records. Original and depth-conditioned references were compared on the same observations and calibration seeds. Independent comparison did not establish a consistent calibration improvement.
5. **05_real_cases**: exact source tables, selection, binding and audits for the 11 real examples. Nine retained nominal p < 0.05 and ten had positive residual covariance. The only nonretained cases were APOE–ABCA1 in the two AMD samples. These selected-case proportions describe this panel, not overall error control or genome-wide robustness.

## Reading the measurements

- `primary_p` is the saved original LUCENT p value. `depth_conditioned_p` changes the receiver-detection reference while retaining the original observed statistic, full pool, graph, ECDF, seeds and 999/1,999 simulation budgets. It is not a p value for the residual covariance.
- `linear_depth_component` and `residual_covariance` come from projecting both edge-endpoint transformed expressions on an intercept and sender/receiver log(1 + depth). They sum to `coordination_score`. Signed component fractions in the source table may be negative or exceed one; they are not technical-artifact percentages.
- Depth excludes both tested genes. It is whole-transcriptome raw count total for CAD Visium and targeted-panel count total for AMD Xenium. It may reflect biological state as well as measurement efficiency.
- AMD inference covers complete macrophage-to-macrophage contexts. Within-lesion scores and four-donor tissue distributions remain separate descriptive analyses.
- Original author region labels are retained, including `VMSC - Atherosclerosis`. `SAMPLE_LABELS.tsv` supplies human-readable sample names without changing source identities.

## Source-code labels and denominators

`NS0` = original counts; `NS3_UNIFORM` = uniform binomial thinning; `NS3_SPATIAL` = spatially varying binomial thinning, with expected receiver count totals matched to uniform thinning. `Q1` = PLTP–ABCA1, Advent. Myofibroblast within-region; `Q2` = ADM–RAMP1, VMSC - Atherosclerosis to Plaque core. These are fixed contexts, not biological replicates.

`D1` denotes the depth-conditioned research reference; `ORIGINAL` denotes the primary refit reference. `ORACLE` denotes a known-generative reference including thinning (9,999 reference fields per query/world), not a fitted method. The raw `D1_RESEARCH_SENSITIVITY_NOT_VALIDATED_CORRECTION` label identifies the saved sensitivity run. No production replacement is implied.

Rate tables retain both attempted and evaluable denominators and alpha = 0.05/0.01. The independent uniform-thinning null condition has 63 evaluable observations out of 64 attempts for both methods. Finite-budget early-stopping bounds in simulated worlds are exact possible p-value ranges under the remaining 1,999-event budget, not confidence intervals or completed p values. All 11 real cases completed the full budget, with p = (outer hits + 1)/2,000. Per-context rate intervals are exact binomial intervals; paired comparison intervals resample whole worlds within context. Query/world pairing must be retained, and reused conditions must not be counted as independent observations.

## Provenance and reproducibility

See SHA256.tsv at the archive root for packaged paths and hashes. The original plan in 05_real_cases/PLAN.md retains the CAD figure number used when the scope was frozen. The five CAD cases are listed in REAL_CASES_11.tsv.
