## Supplementary figures and images for "Tracing genetic risk loci to spatially resolved ligand–receptor hypotheses"

### Same_score_MSR.pdf

#### Same-score calibration

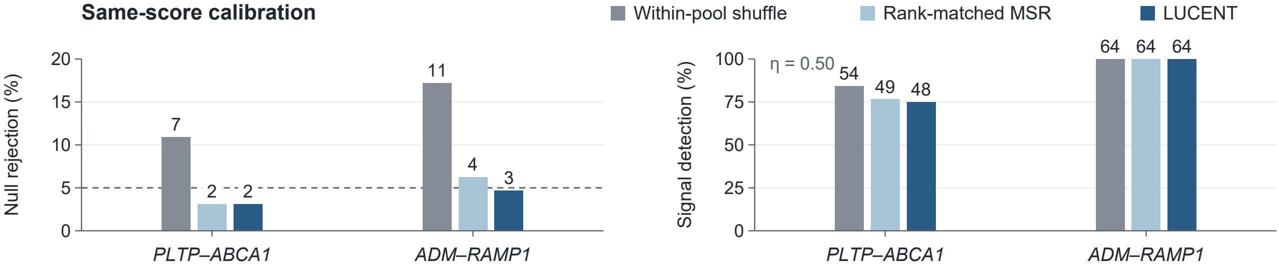



64 worlds per setting

### SupplementaryFigS4_Cross_Sample_Comparisons.pdf

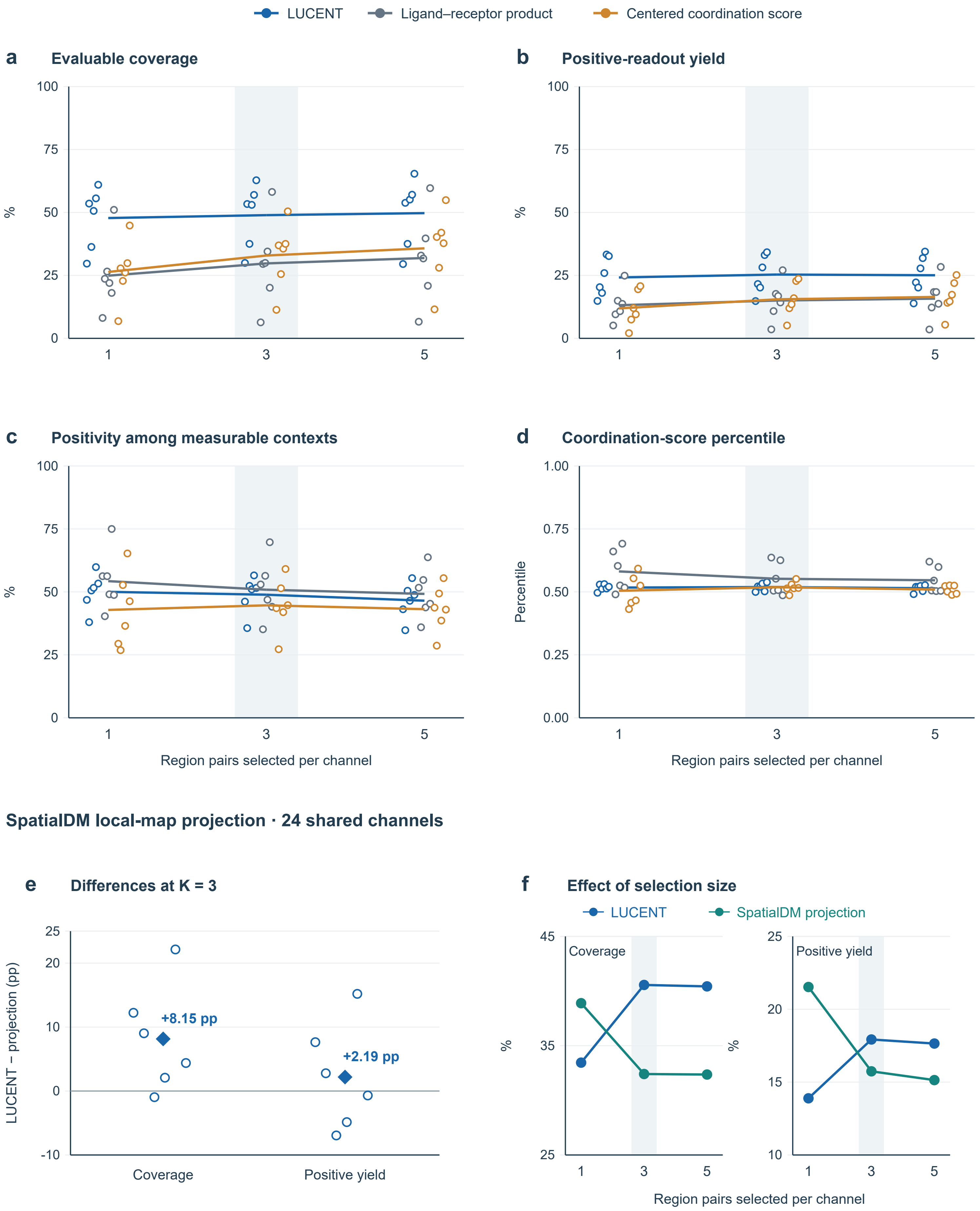

LUCENT
Ligand–receptor product
Centered coordination score
a
Evaluable coverage
%
100
75
50
25
0
1
3
5
b
Positive-readout yield
%
100
75
50
25
0
1
3
5
c
Positivity among measurable contexts
%
100
75
50
25
0
1
3
5
Region pairs selected per channel
d
Coordination-score percentile
Percentile
1.00
0.75
0.50
0.25
0.00
1
3
5
Region pairs selected per channel
SpatialDM local-map projection · 24 shared channels
e
Differences at K = 3
LUCENT − projection (pp)
25
20
10
0
-10
+8.15 pp
+2.19 pp
Coverage
Positive yield
f
Effect of selection size
LUCENT
SpatialDM projection
Coverage
%
45
35
25
1
3
5
Positive yield
%
25
20
15
10
1
3
5
Region pairs selected per channel

### SupplementaryFigS5_AD_Coverage_and_Concordance.pdf

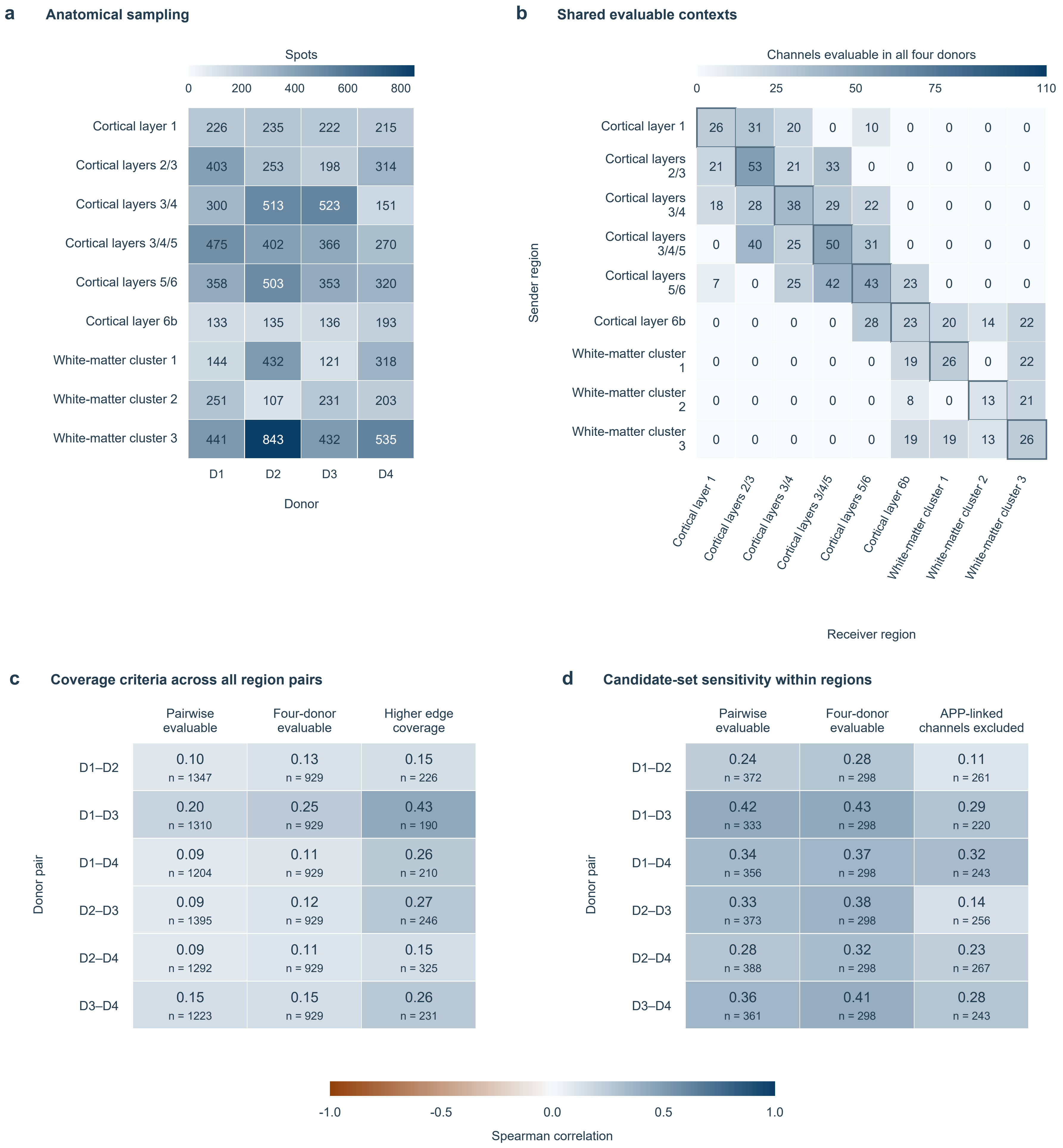

**a** **Anatomical sampling**

Spots
0 200 400 600 800

| | D1 | D2 | D3 | D4 |
|---|---|---|---|---|
| Cortical layer 1 | 226 | 235 | 222 | 215 |
| Cortical layers 2/3 | 403 | 253 | 198 | 314 |
| Cortical layers 3/4 | 300 | 513 | 523 | 151 |
| Cortical layers 3/4/5 | 475 | 402 | 366 | 270 |
| Cortical layers 5/6 | 358 | 503 | 353 | 320 |
| Cortical layer 6b | 133 | 135 | 136 | 193 |
| White-matter cluster 1 | 144 | 432 | 121 | 318 |
| White-matter cluster 2 | 251 | 107 | 231 | 203 |
| White-matter cluster 3 | 441 | 843 | 432 | 535 |

Donor

**b** **Shared evaluable contexts**

Channels evaluable in all four donors
0 25 50 75 110

Sender region

| | Cortical layer 1 | Cortical layers 2/3 | Cortical layers 3/4 | Cortical layers 3/4/5 | Cortical layers 5/6 | Cortical layer 6b | White-matter cluster 1 | White-matter cluster 2 | White-matter cluster 3 |
|---|---|---|---|---|---|---|---|---|---|
| Cortical layer 1 | 26 | 31 | 20 | 0 | 10 | 0 | 0 | 0 | 0 |
| Cortical layers 2/3 | 21 | 53 | 21 | 33 | 0 | 0 | 0 | 0 | 0 |
| Cortical layers 3/4 | 18 | 28 | 38 | 29 | 22 | 0 | 0 | 0 | 0 |
| Cortical layers 3/4/5 | 0 | 40 | 25 | 50 | 31 | 0 | 0 | 0 | 0 |
| Cortical layers 5/6 | 7 | 0 | 25 | 42 | 43 | 23 | 0 | 0 | 0 |
| Cortical layer 6b | 0 | 0 | 0 | 0 | 28 | 23 | 20 | 14 | 22 |
| White-matter cluster 1 | 0 | 0 | 0 | 0 | 0 | 19 | 26 | 0 | 22 |
| White-matter cluster 2 | 0 | 0 | 0 | 0 | 0 | 8 | 0 | 13 | 21 |
| White-matter cluster 3 | 0 | 0 | 0 | 0 | 0 | 19 | 19 | 13 | 26 |

Receiver region

**c** **Coverage criteria across all region pairs**

Donor pair

| | Pairwise evaluable | Four-donor evaluable | Higher edge coverage |
|---|---|---|---|
| D1–D2 | 0.10<br>n = 1347 | 0.13<br>n = 929 | 0.15<br>n = 226 |
| D1–D3 | 0.20<br>n = 1310 | 0.25<br>n = 929 | 0.43<br>n = 190 |
| D1–D4 | 0.09<br>n = 1204 | 0.11<br>n = 929 | 0.26<br>n = 210 |
| D2–D3 | 0.09<br>n = 1395 | 0.12<br>n = 929 | 0.27<br>n = 246 |
| D2–D4 | 0.09<br>n = 1292 | 0.11<br>n = 929 | 0.15<br>n = 325 |
| D3–D4 | 0.15<br>n = 1223 | 0.15<br>n = 929 | 0.26<br>n = 231 |

**d** **Candidate-set sensitivity within regions**

Donor pair

| | Pairwise evaluable | Four-donor evaluable | APP-linked channels excluded |
|---|---|---|---|
| D1–D2 | 0.24<br>n = 372 | 0.28<br>n = 298 | 0.11<br>n = 261 |
| D1–D3 | 0.42<br>n = 333 | 0.43<br>n = 298 | 0.29<br>n = 220 |
| D1–D4 | 0.34<br>n = 356 | 0.37<br>n = 298 | 0.32<br>n = 243 |
| D2–D3 | 0.33<br>n = 373 | 0.38<br>n = 298 | 0.14<br>n = 256 |
| D2–D4 | 0.28<br>n = 388 | 0.32<br>n = 298 | 0.23<br>n = 267 |
| D3–D4 | 0.36<br>n = 361 | 0.41<br>n = 298 | 0.28<br>n = 243 |

-1.0 -0.5 0.0 0.5 1.0
Spearman correlation

### SupplementaryFigS6_Neighbourhood_and_Depth.pdf

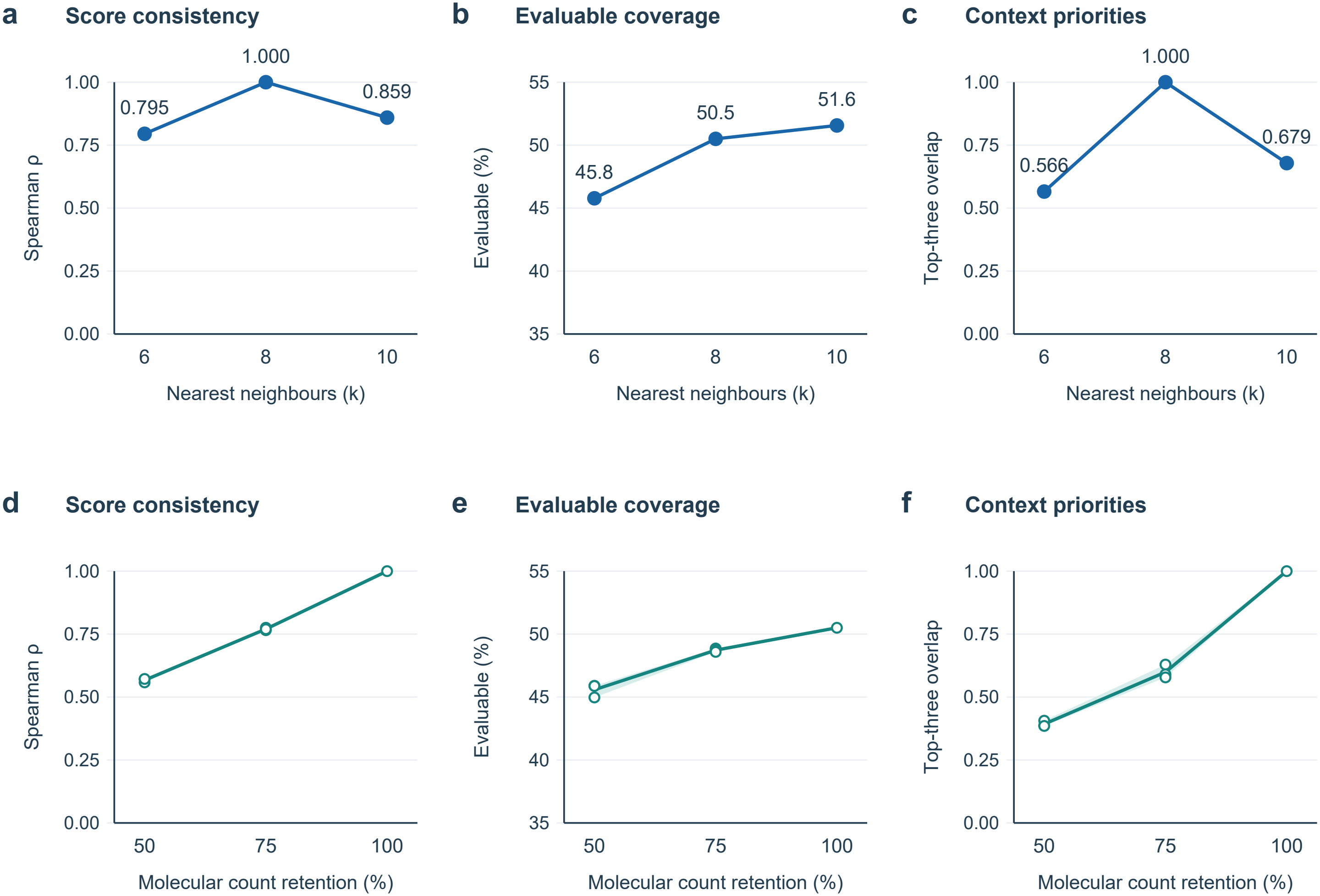

a
Score consistency
Spearman ρ
1.00
0.75
0.50
0.25
0.00
0.795
1.000
0.859
6
8
10
Nearest neighbours (k)
b
Evaluable coverage
Evaluable (%)
55
50
45
40
35
45.8
50.5
51.6
6
8
10
Nearest neighbours (k)
c
Context priorities
Top-three overlap
1.00
0.75
0.50
0.25
0.00
0.566
1.000
0.679
6
8
10
Nearest neighbours (k)
d
Score consistency
Spearman ρ
1.00
0.75
0.50
0.25
0.00
50
75
100
Molecular count retention (%)
e
Evaluable coverage
Evaluable (%)
55
50
45
40
35
50
75
100
Molecular count retention (%)
f
Context priorities
Top-three overlap
1.00
0.75
0.50
0.25
0.00
50
75
100
Molecular count retention (%)

### SupplementaryFigS7_Fixed_Context_Associations.pdf

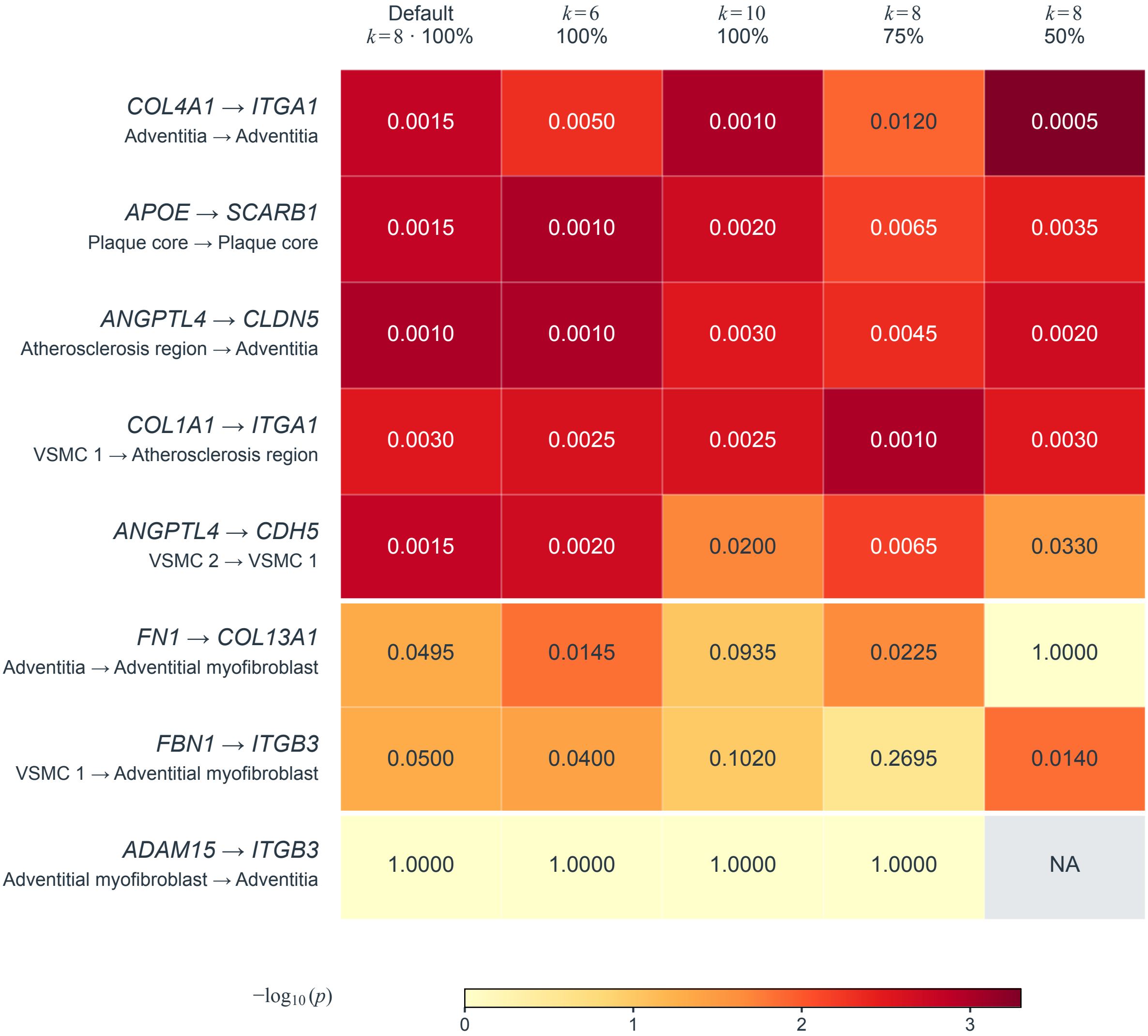

Default $k=8$ · 100%
$k=6$ 100%
$k=10$ 100%
$k=8$ 75%
$k=8$ 50%
*COL4A1 → ITGA1*
Adventitia → Adventitia
0.0015 0.0050 0.0010 0.0120 0.0005
*APOE → SCARB1*
Plaque core → Plaque core
0.0015 0.0010 0.0020 0.0065 0.0035
*ANGPTL4 → CLDN5*
Atherosclerosis region → Adventitia
0.0010 0.0010 0.0030 0.0045 0.0020
*COL1A1 → ITGA1*
VSMC 1 → Atherosclerosis region
0.0030 0.0025 0.0025 0.0010 0.0030
*ANGPTL4 → CDH5*
VSMC 2 → VSMC 1
0.0015 0.0020 0.0200 0.0065 0.0330
*FN1 → COL13A1*
Adventitia → Adventitial myofibroblast
0.0495 0.0145 0.0935 0.0225 1.0000
*FBN1 → ITGB3*
VSMC 1 → Adventitial myofibroblast
0.0500 0.0400 0.1020 0.2695 0.0140
*ADAM15 → ITGB3*
Adventitial myofibroblast → Adventitia
1.0000 1.0000 1.0000 1.0000 NA
$-\log_{10}(p)$
0 1 2 3
